# Instrument-dependent resolution limits the transferability of high-parameter spectral flow cytometry panels and can be predicted by instrument characterization

**DOI:** 10.64898/2026.12.08.772212

**Authors:** Sara Garcia-Garcia, Vera Dermesrobian, Susan M. Schlenner, Juan J. García-Vallejo

## Abstract

Pre-validated flow cytometry panels are increasingly transferred between laboratories and cytometers, yet their performance across spectrally distinct platforms remains poorly characterized. We investigated whether transferring a high-parameter panel preserves fluorochrome resolution and biological interpretation across instruments, and whether transfer performance can be predicted by CD4 single-stained controls.

OMIP-069 was evaluated on instrument A and instrument B using identical samples, staining protocols, and gating strategies including healthy donor and glioblastoma peripheral blood mononuclear cell samples in addition to panel single-stained controls and CD4s in cells and beads. Fluorochrome and panel performance were assessed using stain index, cosine similarity, condition number, spillover spreading matrix, spread quantification index, and variance-covariance analysis.

Instrument-specific optical characteristics produced substantial differences in fluorochrome resolution: instrument B showed reduced resolution for several markers, particularly in longer-wavelength regions, leading to altered frequencies or loss of biologically relevant immune subsets, while it outperformed instrument A on markers associated with shorter-wavelength emission fluorochromes. While population-level fold-changes comparing healthy vs GBM were strongly correlated and mostly concordant instrument B consistently reported smaller effect sizes than instrument A. Statistically, this resulted in only 4 of 12 significant populations between healthy and GBM being concordant between the two instruments, with a substantial impact on research interpretation.

Because resolution differences trace back to measurable, instrument-specific optical characteristics and performance, they can be anticipated. Using CD4 single-stained controls we were able to asses resolution and spread, forecasting the transfer performance and flagging at-risk fluorochromes which could have been replaced or excluded from the panel in advance.

## Introduction

Transferring flow cytometry panels between instruments is a common challenge in both collaborative and multi-center research environments. While much attention has been given to panel design and optimization, less is known about the specific requirements and limitations that arise when adapting a pre-validated panel across different cytometers with different optical configurations. Very few studies have addressed this comparison in the context of spectral flow cytometry, given differences in excitation wavelengths, laser power, detector type and number, bandwidth, and acquisition settings, as well as software functionality and unmixing algorithms across instruments which can ultimately affect data quality, consistency, and interpretation[1, 2].

The overall optical approach to light collection is distinct to each manufacturer, resulting in instrument-specific characteristics, including detector sensitivity, signal-to-noise ratio, and spectral resolution, directly influencing multicolor panel performance. While different instruments offer enhanced multiplexing capabilities, they also introduce technical complexities that necessitate careful adaptation of panels to each instrument configuration. A thorough understanding of instrument-specific strengths and limitations is essential to ensure consistent data quality and reproducibility. These differences highlight the need for clear guidelines and standardized metrics to predict and evaluate panel performance across instruments, thereby facilitating panel design and transferability. Failing to account for platform variability may introduce bias and compromise scientific conclusions[3]. Therefore, assessing the impact of instrument choice on assay performance is critical for advancing spectral flow cytometry as a robust and broadly applicable tool in biomedical research.

In response to the growing demand for reproducibility in multicolor flow cytometry, the flow cytometry community has made a significant effort in standardizing multicolor assays. For instance, Cytometry Part A Journal’s Optimized (OMIPs) collection provides pre-validated panels that researchers can implement or adapt[4]. This transition reflects the evolving landscape of cytometry technologies and the need to compare side-by-side whether the instrument of choice will have an impact on scientific conclusions. Researchers often move between institutions, collaborate with other laboratories, or use shared resource laboratories (SRLs) resources, making it essential to assess and verify transferability across platforms. Successful panel transfer depends on ensuring that the resolution achieved in one platform is maintained when transitioning to a different platform or laboratory.

Successful panel design and optimization require clear understanding of biological background such as sample type, cell populations of interest, and marker co-expression patterns, fluorochrome selection, combined with technical considerations including antibody titration, selection of reference controls and staining protocol optimization [5–11]. However, even when biological and staining variables are kept constant, the performance of a given fluorochrome-marker pairing may vary considerably depending on the instrument’s optical layout and acquisition settings. This variability is particularly relevant when using published or pre-optimized panels, such as those in the OMIP collection, which are designed for reproducibility but not necessarily for cross-platform transferability [12–14].

In this study, we evaluate the transferability of a published OMIP panel across two spectral flow cytometers: Cytek Aurora and SONY ID7000. Using the well-established 40-color panel OMIP-069 [15] as a case study, we assess whether biological conclusions remain consistent across platforms when comparing peripheral blood mononuclear cells (PBMC) samples from glioblastoma multiforme (GBM) patients and from healthy donors. By integrating both qualitative and quantitative performance metrics, we provide a practical and reproducible framework for understanding what is driving failure to perform identically across instruments to foresee and address prior to multi study start. Our results underscore the importance of instrument-specific optimization, even for established panels, emphasizing the need for careful validation when transferring high-parameter experiments across different spectral cytometers and exploring key technical metrics that explain differences in performance.

## Materials and Methods

### Instrumentation

Two spectral flow cytometers were used in this study: a 5 Laser Aurora (Cytek Biosciences), referred to as instrument A, and a 5 Laser ID7000 (SONY Biotechnology), referred to as instrument B. The Cytek Aurora was selected because OMIP-069 was originally developed and validated on this platform. To assess panel transferability, we compared the performance of the panel OMIP-069 on the SONY ID7000, another commonly used spectral cytometer. These two instruments differ substantially in their optical design and detection technologies. A full overview of the optical layout, laser configurations, and detector specifications for both instruments is provided in Supplementary Figure 1. Both instruments were stable in performance and quality-controlled according to the manufacturers’ recommendations.

We first compared the optical configurations of both instruments. Both systems have comparable laser lines at 355nm (Ultraviolet, UV), 405nm (Violet, V), 488nm (Blue, B), 561nm (Yellow Green, YG), and 640nm (Red, R) in instrument A, or 637nm (Red, R) in instrument B.

Instrument A is equipped with a detector array for each of the laser lines composed of Coarse Wavelength Division Multiplexing (CWDM) semiconductor detectors capable of capturing emitting photons in the range of 365-829nm. For a 5-laser system, 64 fluorescence avalanche photo-diode detectors (APDs) are used. These fluorescence channels are distributed as follows and as outlined in Supplementary Table 1: UV detector module with 16 channels with unevenly spaced bandwidth 365-829nm; V detector module with 16 channels, bandwidth 420-829nm; B detector module with 14 channels, bandwidth 498-829nm; YG detector module with 10 channels, bandwidth 567 –829nm; R detector module with 8 channels, bandwidth 652-829nm.

In contrast, instrument B uses a light diffraction grating system for each laser line, distributing light evenly across a 32-channel photomultiplier tubes (PMT) array. These PMTs capture photons within a range of 360.5nm to 844.7nm with a resolution of approximately 10 nm as shown in Supplementary Table 1. Additionally, this instrument uses six optical filters in its UV and V modules to collect shorter emission wavelengths. The detector arrays are as follows: UV detector array, 35 channels with a bandwidth from 360.5nm to 844.7nm (with gaps between 390nm–418.5nm and 472.5nm–493.9nm); V detector array, 35 channels with a bandwidth from 413.6nm to 844.7nm (with a gap between 480.2nm– 493.9nm); B detector array, 32 channels with a bandwidth from 493.9nm to 844.7nm; YG detector array, 26 channels with a bandwidth from 566.1nm to 844.7nm; R detector array, 19 channels with a bandwidth from 646.6nm to 844.7nm.

### 8 peak beads preparation and acquisition

SPHERO Rainbow Calibration Particles (Rainbow Calibration 8 peak, Cat. # RCP-30-5A; Spherotech, Inc. IL, USA) were used to assess resolution across all detectors in the two instruments used. The bead vial was vortexed thoroughly, and 100 µL of beads were diluted in 1 mL of 1x Phosphate-Buffered Saline (PBS).

To establish acquisition settings, the brightest peak was positioned at a target median fluorescence intensity (MFI) of 10⁵ for each detector, wherever possible, on both instruments.

On instrument A, detector gains were adjusted individually so that the brightest peak approached an MFI of 10⁵ per detector, when possible, and 10,000 events were recorded at medium flow rate (30 µL/min). On instrument B, normal acquisition mode was used, as standardization mode does not permit per-detector PMT voltage adjustment. Instead, detector amplification is grouped into fixed blocks, and voltages were adjusted per detector deck. For each deck, the voltage was set such that the right tail of the last detector’s brightest peak reached an MFI of 10⁵, and the remaining detectors within that block were adjusted so that the right tail of the brightest peak fell at or below an MFI of 10⁵. This approach was taken to preserve detector linearity. This contrasts with instrument A, where gains can be adjusted independently per detector to reach the target MFI of 10⁵ for the right tail of the brightest peak. Beads (10,000 events in total) were acquired at flow rate 1 (equivalent to 30 µL/min) for subsequent analysis. Histograms of bead resolution for each detector on both instruments analyzed on OMIQ (Dotmatics, Boston, MA, USA; www.omiq.ai), are shown in Supplementary Figure 2.

### CD4 staining

PBMCs and compensation beads (UltraComp eBeads™ Thermo Fisher, catalog #01-2222-41) were single-stained with a range of 33 fluorochrome-conjugated anti-human CD4 antibodies, as listed in Supplementary Table 2, following the protocol described in OMIP-069[15].

### Analysis of CD4 single-stained

#### 1. Normalized spectra

Spectral signatures were obtained by acquiring stained compensation beads and gating positive events on the peak emission wavelength for each fluorochrome. The MFI of the negative beads was subtracted from the positive to remove the contribution of autofluorescence, and then the signal was normalized relative to the intensity at the peak channel. For visual representation of the data, the center wavelength of each detector was selected to represent each normalized value.

#### 2. Stain index calculation

The Stain Index (SI) was used to calculate the relative brightness and resolution for each fluorochrome. Positive and negative populations were gated using raw data files of CD4 single-stained PBMCs by selecting the peak channel. MFIs of the positive and negative populations and robust standard deviation (rSD) for the negative population were calculated. SI was calculated using the formula previously published[16].

#### 3. Cosine similarity and condition number calculation

Cosine similarity (CS)[17] is a metric used to quantify the vectorial distance between two inputs. In flow cytometry, it is often used to assess the similarity between emission spectra, with a value of 0 indicating complete distinction and a value of 1 indicating identical spectra. This metric provides a quantitative measurement of the degree of similarity between two fluorochrome spectra, enabling the evaluation of fluorochrome compatibility in multicolor panels. The condition number (CN) is used to measure how difficult it is to proceed with unmixing a certain combination of fluorochromes to correctly tell them apart. A higher number means noisier data and poor distinction of similar fluorochromes. CS and CN were calculated using the CD4 data acquired on UltraComp beads and were calculated in R following previously published equations[17] .

#### 4. Interpolated spectra CS calculation

Because the detector arrays differ between the two instruments in number, spectral bandwidth, and center wavelength, the raw emission spectra are not sampled at the same wavelengths and cannot be compared directly quantitatively. CS requires vectors of equal length in which each element corresponds to the same variable. Therefore, we interpolated the emission spectra for each fluorochrome acquired on both instruments to a common 1 nm wavelength resolution using linear interpolation across the 360– 845 nm range, for each laser (UV, V, B, YG and R). Any missing values arising from wavelengths outside an instrument detection range were set to zero, to ensure both spectra spanned an identical wavelength– laser grid before comparison. Before the CS calculation, interpolated intensities below 0.01 were considered background and set to zero, so that the comparison reflected the overall shape of each fluorochrome’s spectral signature rather than very small, low-intensity fluctuations. Spectral emission signature similarity between the fluorochromes was calculated using the cosine similarity metric. Both calculations were done using R.

#### 5. Spillover spread assessment using SQI and SSM

The Spillover Spreading Matrix (SSM)[18] is a widely used metric that quantifies the increase in signal variance (spread) in a given detector caused by spillover from other fluorochromes in the panel. Each SSM value reflects the spreading error that one fluorochrome introduces into the detection of another, so higher values indicate greater loss of resolution. Because the SSM depends on detector type and setup (gain or voltage), values obtained on different instruments are not directly comparable. The Spread Quantification Index (SQI)[19] was developed to overcome this limitation. It quantifies spillover spread independently of detector sensitivity and dynamic range and therefore allows spread to be compared between instruments with different types of detectors. In this study, SQI was therefore used to compare spreading between the two instruments, with higher values indicating greater spread of a fluorochrome into a given detector.

Spread Quantification Index (SQI)[19] was calculated with CD4-stained single-color controls on cells with Flowlogic (Inivai Technologies, version 1.5). Matrices were plotted using R. Spillover Spreading Matrix (SSM )[20] was calculated using CD4-stained single-color controls on cells using FCSExpress software V7 (Dotmatics, De Novo Software).

#### 6. Variance-covariance (CRLB) matrix

In spectral unmixing, Cramér–Rao Lower Bound (CRLB)[17] shows how precisely the amount of each fluorochrome can be estimated from the measured spectra, given the signatures of all fluorochromes in the panel and the noise of the detectors. Fluorochromes with highly overlapping signatures have a higher CRLB, meaning less precise unmixing and poorer resolution. Lower CRLB values indicate more precise unmixing. CRLB matrix[21] was calculated with R.

### Multicolor panel staining and acquisition

Due to the lower number of detectors in the 400 - 500 nm region in the optical configuration of instrument B compared to instrument A (three versus four, detailed in Supplementary Table 1), the manufacturer’s representatives advised against using Super Bright 436 (SB436) and Brilliant Violet (BV421) together in instrument B, as their spectral signatures overlap substantially, resulting in a similarity value of 0.97 on instrument B compared to 0.95 on instrument A. Although the representatives considered these two dyes impossible to unmix on their instrument, we tested the combination and obtained a good unmixing. However, the spread between the two dyes was considerably higher on instrument B compared to instrument A. Visual comparison of unmixed results of BV421 and SB436 single-color controls can be found in Supplementary Figure 3. As a result, SB436-CD123, a fluorochrome-marker combination originally included in the OMIP-069 panel was omitted from the staining, and the panel used in this study will be referred to as OMIP-069-S throughout the manuscript and can be found in Supplementary Table 3.

#### 1. Sample description

Human PBMCs from healthy donors were isolated from buffy coats (Sanquin Blood Bank, Amsterdam, The Netherlands) following the protocol described[22]. Cells were resuspended to 10-20x10^6^/ml in 20% DMSO in Fetal Bovine Serum (FBS) and 1ml aliquots were cryopreserved in liquid nitrogen for future use. PBMCs were handled according to national and institutional medical ethical standards regarding the use of human tissue and collected at the Amsterdam UMC, location VU University Medical Center (Amsterdam, The Netherlands) after approval by The Medical Ethics Review Committee of the Amsterdam UMC (insert ethical approval number/clinical study number here) and written informed consent was given by all patients. PBMCs were isolated from whole blood samples using three 6 mL tubes of EDTA (Vacutainer, BD) as described before and cryopreserved in liquid nitrogen. We used a cohort of PBMCs from GBM patients (n = 6) and healthy individuals (n = 8).

#### 2. Staining protocol

PBMCs were thawed and stained according to the protocol described in OMIP-069[15]. Once stained, each sample was fixed with 1% PFA (Aurion, #43368.9M), split into two tubes and stored overnight at 4°C in the dark. The day after, both datasets were acquired in parallel on both instruments to ensure consistency and allow for direct comparison. The same stopping criteria for reference controls and multicolor samples were set for both instruments (listed in Supplementary Table 4).

#### 3. Cytek Aurora Acquisition

Sample acquisition was done as described in OMIP-069[15]. Briefly, FSC, SSC, and FSC threshold were optimized to fully resolve lymphocytes and monocytes. Optimized CytekAssaySetting, recommended by the manufacturer, was used for all fluorescent detectors and adjusted to the daily QC performed with QC beads (Cytek Biosciences, lot #2006).

#### 4. SONY ID7000 acquisition

For sample acquisition on the SONY ID7000, the standardization method recommended by the manufacturer was used[23]. This approach optimizes detector sensitivity and dynamic range using quality QC beads, Align Check beads (SONY Biotechnology, Catalog # AE700510), in accordance with manufacturer guidelines.

The One Max Standardization method with a 5.1 detector array photomultiplier tube voltage (PMTV) was selected based on an evaluation of the brightest dye-marker combination in the OMIP-069-S panel. The brightest dye-marker combination, cFluorYG584-CD4, was used to set up the PMTVs, ensuring optimal performance for all detector arrays based on the yellow-green laser detector array saturation.

### Multicolor panel analysis

#### 1. Data QC and unmixing

Reference control selection was made based on OMIP-069[15]. Samples were unmixed using single-stained reference controls prepared on PBMCs and extracting autofluorescence as an additional parameter. Data was unmixed using each instrument-specific software. Unmixing was carefully reviewed using Nx1 plots for each marker combination.

To resolve some unmixing inaccuracies, a compensation matrix was applied to instrument A data where all the values are below 1.5 (Supplementary Table 5).

To resolve an unmixing error involving BUV563-CCR5, BV421-CCR7, and BV605-IgG, for the instrument B dataset, adjustments were made to the BV605 spectral signature on the ID7000 software (Supplementary Table 6). Supplementary Figure 4 shows the adjusted spectral signature of BV605. Both datasets were imported into OMIQ. PeacoQC[24] was used to clean up and remove aberrant events; data was transformed using arcsinh transformation, using different cofactors per marker and dataset. Different cofactors were applied for each instrument’s dataset to achieve optimal visualization. Cofactors are listed in Supplementary Table 7.

#### 2. Data analysis

The gating strategy described in OMIP-069[15] was employed to identify the main cellular subsets except for innate lymphoid cells (ILCs) which were identified as CD3^−^CD19^−^CD20^−^HLADR^-^CD16^-^ CD56^-^CD127^+^ and further subsetted based on CD2 and CD4 expression. In the absence of bi-modal populations, negative cut-offs were defined using populations that are biologically negative for a given marker. The adapted gating strategy on sample B0202 from both instruments can be found in Supplementary Figure 5. Moreover, due to the absence of Super Bright 436–CD123, neither plasmacytoid dendritic cells (pDC) nor basophils could be identified. Samples were randomly subsampled to 125,000 live CD45^+^ cells for further analysis, except for two samples acquired on the ID7000 (VU988 and VU912) where the number of events was 117,200 and 109,319, respectively. Next, we obtained the percentages of all populations relative to their parent lineage subset. Plot visualizations were done with OMIQ. Paired Wilcoxon test for non-parametric data was used to compare differences between healthy-healthy samples, with a significance level of *p* value adj 0.05 and logFC 0.5 for percentages of the main population. Unpaired Mann-Whitney U test was used for healthy-GBM comparisons with a significance level of *p* value 0.05 and logFC 0.5. To compare instrument performance, Pearson and Lin CCC correlation were used. Statistical analysis was performed in R.

#### 3. Spread assessment using SQI and SSM

SQI was calculated in Flowlogic using single-stained cells. SSM was calculated using single-stained cells on FCSExpress. Matrices were plotted using R. For both metrics, the positive and negative signal of each file/fluorochrome were gated after gating on FSC and SSC.

#### 4. CRLB matrix

CRLB matrix[21] was calculated with R.

#### 5. Data availability statement

The R scripts used in this manuscript can be found at Github saraaagg/Instrument-characterization FCS files can be found at figShare.

## Results

### Manual gating analysis of healthy donor samples highlights how instrument choice affects identification of immune subsets

To evaluate agreement between instruments A and B, we compared the percentage of all gated identified immune cell populations (Supplementary Figure 5). For each donor, the stained sample was divided into two aliquots, with one aliquot acquired on each instrument. The resulting paired measurements were compared using paired Wilcoxon signed-rank test, applying significance thresholds of padj < 0.05 and |log2FC| ≥ 0.5 (Figure 1a). Most of the populations showed a good agreement between instruments. Nevertheless, several subsets showed statistically significant and quantitatively substantial differences between instruments. When these discordant populations were cross-referenced against fluorochrome combination and instrument performance, we found that the bias was linked to specific dye–detector combinations (Figure 1b). This suggests a technical rather than biological source of disagreement between platforms.

**Figure 1.**
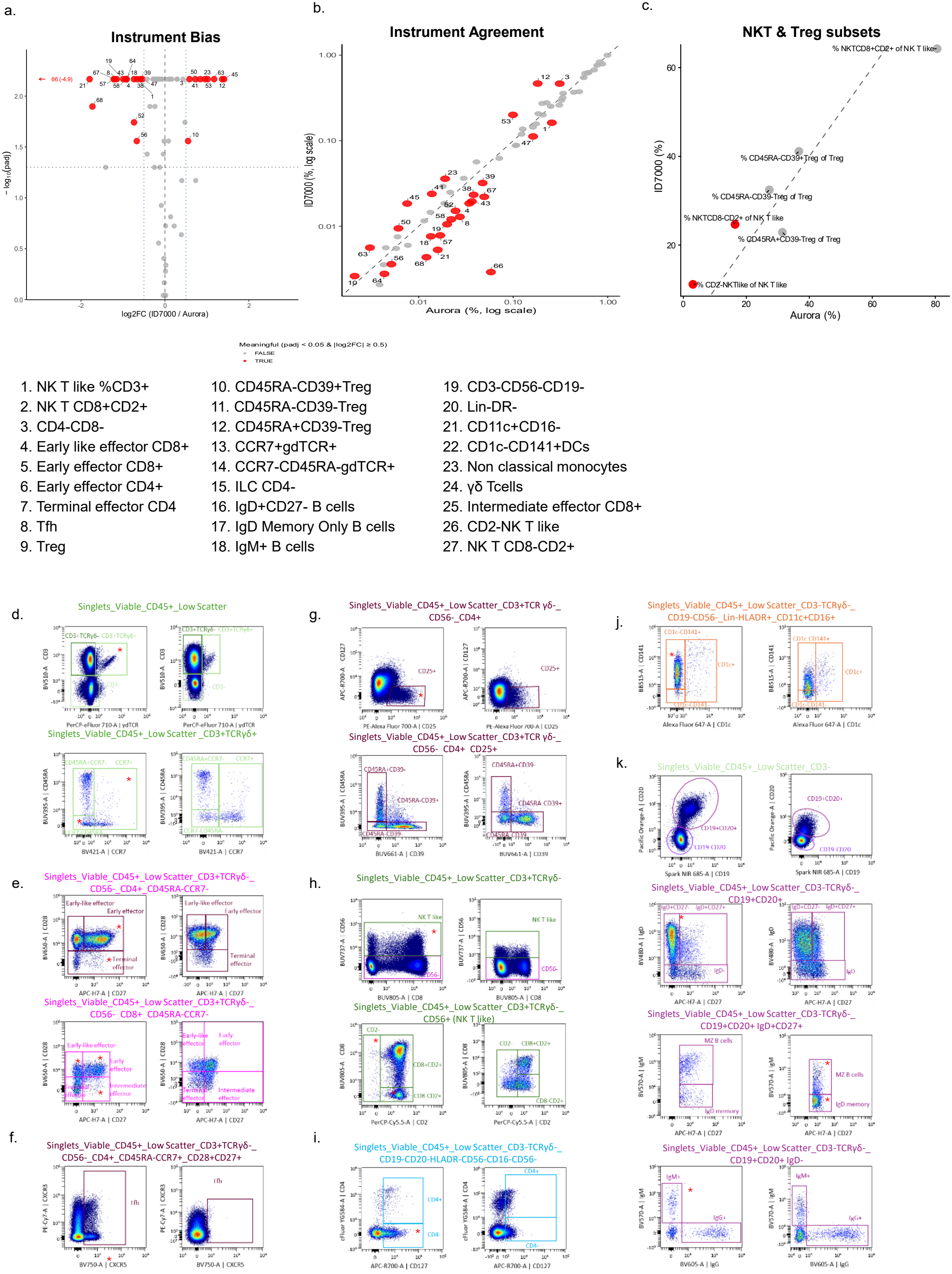
a) Volcano plot of instrument bias for immune cell populations, expressed as a percentage of their respective lineage gate, in matched healthy samples acquired on both Instrument A and Instrument B. For each population, percentages were compared between instruments using a paired Wilcoxon signed-rank test. The x-axis shows log2 fold-change (Instrument B/Instrument A); the y-axis shows - log10(adjusted p-value). Dashed lines indicate the significance threshold (padj = 0.05) and effect-size threshold (|log2FC| = 0.5). Populations exceeding both thresholds (red) were considered to show a statistically significant and quantitatively substantial difference between instruments (Table 1); the most extreme outlier, Tfh (%CD4+), is annotated separately (log2FC = -4.9). b) Log-log scatter plot of the same population percentages shown in (A), measured on Instrument A (x-axis) versus Instrument B (y-axis), with the dashed line indicating perfect agreement (y = x). Populations identified as significantly discordant in (A) are highlighted in red and numbered (Table 1); points falling below the diagonal are relatively underrepresented on Instrument B compared to Instrument A. Numbered populations in a) and b) correspond to the legend below. c) NKT-like and Treg subsets re-evaluated as a percentage of their immediate parent gate (NK T-like or Treg, respectively) rather than their broader lineage gate, comparing Instrument A (x-axis) and Instrument B (y-axis) on a linear scale, with the dashed line indicating perfect agreement (y = x). This normalization was performed to determine whether the instrument-dependent differences observed in (A, B) for NKT-like and Treg subsets reflected true differences in subset composition or were driven by differences in parent-gate detection sensitivity between instruments (Table 2). Only CD2−NKT-like and NKT CD8−CD2+ subsets (red) remained significantly discordant when normalized to the NK T-like parent gate; all Treg subsets, and the NKT CD8+CD2+ subset, no longer met significance thresholds once normalized to their respective parent gates, indicating that their apparent discordance in (A, B) primarily reflects differences in overall parent gate detection between instruments rather than genuine differences in subset proportions. Panels d-k represent gating steps from representative dot plots of the same healthy donor, illustrating differences in immune cell population identification between Instrument A (left) and Instrument B (right) using the same antibody panel and gating strategy (see Supplementary Figure 5). Each panel indicates the instrument and corresponding gating step. d) Poor resolution of TCRγδ (PerCP-eFluor 710) on Instrument B leads to underrepresentation of TCRγδ⁺ cells and affects downstream CCR7 (BV421) and CD45RA gating of γδ T cell subsets. e) Reduced resolution of CD27 (APC-H7) on Instrument B compromises definition of early and terminal effector memory subsets within the CD4⁺ and CD8⁺ compartments. f) Loss of CXCR5 (BV750) signal on Instrument B, driven by los resolution on peak detection channel and high cumulative spectral spread into this channel, prevents identification of Tfh cells. g) Suboptimal detection of CD25 (PE-Alexa Fluor 700) on Instrument B reduces overall Treg frequency and affects downstream CD45RA/CD39 Treg subset gating. h) Poor resolution of CD56 (BUV737), together with TCRγδ (PerCP-eFluor 710), alters gating of NKT-like subsets, including CD2⁺CD8⁺ and CD2⁻ populations, on Instrument B. i) Reduced resolution of CD127 (APC-R700) on Instrument B affects definition of the ILC CD4⁻ population, despite comparable single-color control performance on both instruments. j) Reduced resolution of CD1c (Alexa Fluor 647) and CD11c (eFluor 450) on Instrument B affects identification of CD1c⁻CD141⁺ conventional dendritic cells and CD11c⁺CD16⁻ populations. k) Poor resolution of CD20 (Pacific Orange) on Instrument B compromises identification of CD19⁺CD20⁺ B cells and, together with reduced CD27 (APC-H7) resolution, affects downstream gating of IgD⁺CD27⁻ memory, marginal zone, and IgD⁺ memory B cell subsets. All populations mentioned in the main text are depicted with a red asterix.

**Table 1.**
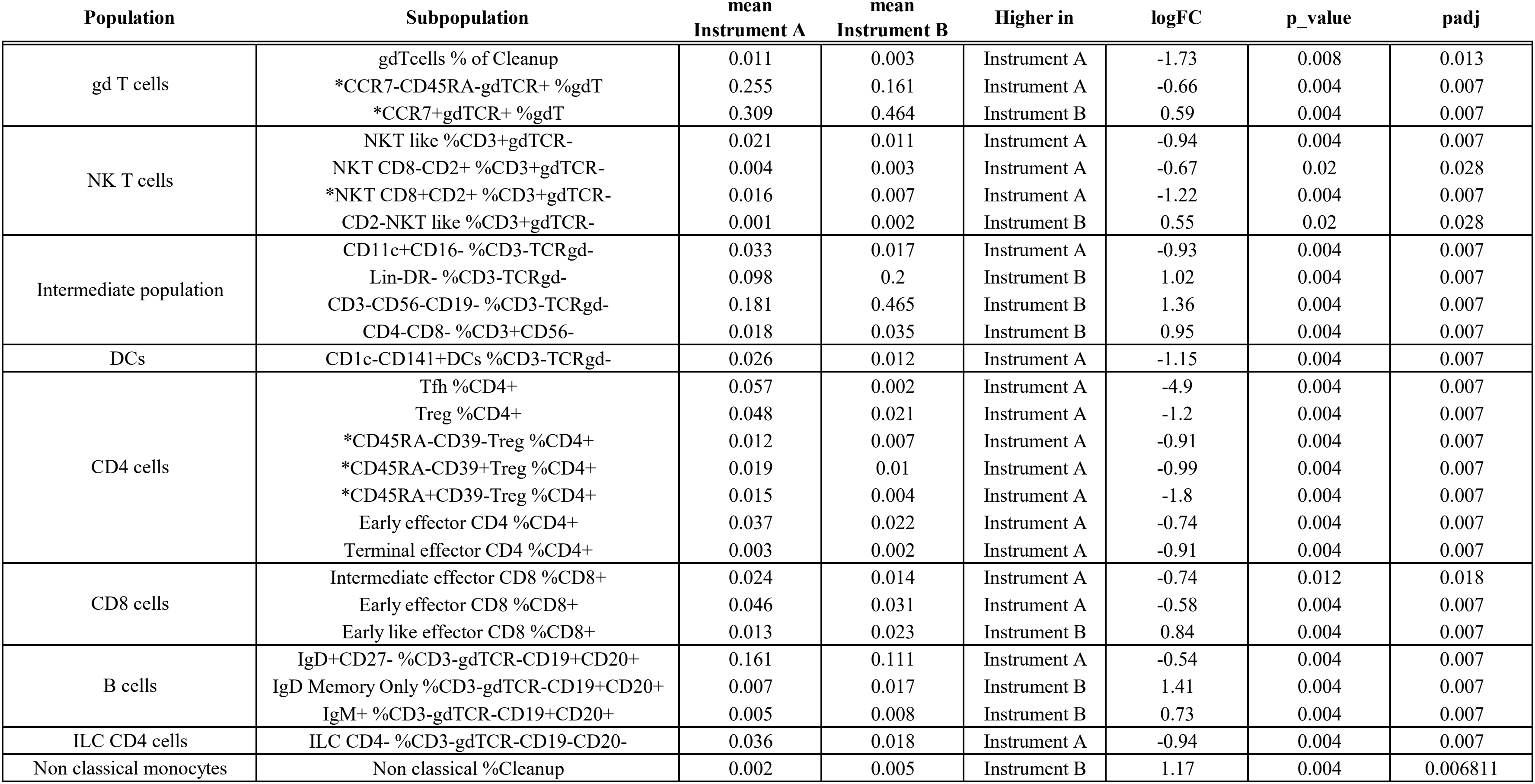
Immune cell populations showing significant instrument-dependent bias between Instrument A and B in matched healthy samples. Percentage of each immune cell population (relative to the indicated parent gate) was compared between Instrument A and Instrument B using paired Wilcoxon signed-rank tests across matched healthy donor samples. Populations reaching both statistical (padj < 0.05) and effect-size (|log2FC| ≥ 0.5) significance thresholds are listed, along with their mean percentage on each instrument, the instrument showing the higher value ("Higher_in"), log2 fold-change (Instrument B/Instrument A), unadjusted p-value, and adjusted p-value (padj). All populations listed met both significance criteria. Populations marked with an asterisk (*) denote Treg or NKT-like subsets whose parent-relative significance was re-evaluated separately (see Table 2) to distinguish gate-detection bias from true differences in subset proportions.

**Table 2.** Evaluation of NKT-like and Treg subset proportions relative to their parent gate. To determine whether the instrument-dependent differences observed for NKT-like and Treg subsets (Table 1, reported relative to CD3+γδTCR− and CD4+, respectively) reflected true differences in subset composition or were driven by differences in parent gate detection sensitivity between instruments, subset percentages were recalculated relative to their immediate parent population (NK T-like or Treg) and re-tested using paired Wilcoxon signed-rank tests. Mean percentages on Instrument A and Instrument B, the instrument showing the higher value ("Higher_in"), log2 fold-change (Instrument B/Instrument A), unadjusted p-value, and padj are shown. A population was considered significant only if it met both the statistical (padj < 0.05) and effect-size (|log2FC| ≥ 0.5) thresholds; several subsets reached padj < 0.05 but fell below the effect-size cutoff (|log2FC| < 0.5) and are therefore marked as not significant, reflecting a statistically detectable but practically negligible difference between instruments. Only the CD2−NKT-like and NKT CD8−CD2+ subsets met both criteria when normalized to the NK T-like parent gate; all Treg subsets, and the NKT CD8+CD2+ subset, no longer met significance thresholds when normalized to their respective parent gates, indicating that the discordance observed for these populations in Table 1 primarily reflects differences in overall parent gate detection between instruments rather than genuine differences in subset proportions.

| **Population** | **Subpopulation** | **mean Instrument A** | **mean Instrument B** | **Higher in** | **logFC** | **pvalue** | **padj** | **significant** |
|---|---|---|---|---|---|---|---|---|
| NK T cells | % CD2-NKTlike of NK T like | 3.049 | 11.131 | Instrument B | 1.868 | 0.008 | 0.009 | TRUE |
|  | % NKTCD8+CD2+ of NK T like | 80.575 | 64.275 | Instrument A | -0.326 | 0.008 | 0.009 | FALSE |
|  | % NKTCD8-CD2+ of NK T like | 16.424 | 24.650 | Instrument B | 0.586 | 0.008 | 0.009 | TRUE |
| T regs | % CD45RA-CD39-Treg of Treg | 27.300 | 32.443 | Instrument B | 0.249 | 0.008 | 0.009 | FALSE |
|  | % CD45RA+CD39-Treg of Treg | 31.438 | 22.875 | Instrument A | -0.459 | 0.008 | 0.009 | FALSE |
|  | % CD45RA-CD39+Treg of Treg | 36.678 | 41.125 | Instrument B | 0.165 | 0.014 | 0.014 | FALSE |
| DCs | % CD1c+DCs of Lin-DR- | 2.661 | 0.400 | Instrument A | -2.734 | 0.039 | 0.043 | TRUE |
|  | % CD1c-CD141-DCs of Lin-DR- | 3.067 | 2.042 | Instrument A | -0.587 | 0.250 | 0.250 | FALSE |

Figure 1a highlights 27 out of 68 populations (in red) that show a statistically significant difference (*p*adj < 0.05) and a measurable effect size (|logFC| > 0.5; indicative of the percentage change) within healthy samples run on both instruments. Points on the positive scale of Figure 1a mean that the percentage is higher in instrument B (9 populations), while points on the negative scale indicate a higher percentage in instrument A (18 populations). Figure 1b shows the instrument bias distribution of these populations. Populations falling under the diagonal are overrepresented in instrument A and those above the diagonal are overrepresented in instrument B. The full list of significant populations and associated statistics can be found in Table 1 and is described in the following paragraphs.

**γδ T cells** are defined by BV510-CD3^+^ and PerCP eFluor710-γδ TCR^+^. PerCP eFluor710-TCRγδ marker plotted in Figure 1d, shows a poor resolution on instrument B, leading to underrepresentation of TCRγδ⁺ cells and false negative TCRγδ cells within the CD3^+^TCRγδ^-^ T cell gate. Backgating on CD3 BV510 versus TCRγδ confirms this loss of resolution on Instrument B (Supplementary Figure 6). This affects downstream T and NKT cell subset definition, however since both cells type percentages were calculated relative to the total CD3^+^ population, this error should not influence the reported percentages for those populations. Moreover, the CCR7^+^ γδ T cells subset showed a higher percentage in instrument B (average of populations of 0.46 vs 0.31 on instrument A), while the co-dependent CCR7^-^CD45RA^-^ subset (gated in the same plot) showed decreased percentage in instrument B compared to instrument A. Both populations are defined by the expression of BV421-CCR7 marker. Instrument characterization (Supplementary Figure 7a) shows that BV421 has the highest stain index in instrument B, while it is a mid-intensity fluorochrome in instrument A. This explains the improved resolution of BV421 on instrument B. And more specifically a better resolved intermediate CCR7 population on instrument B compared to instrument A.

**T follicular helper cells (Tfh),** defined using BV750-CXCR5, were undetectable on instrument B, resulting in a Tfh frequency of only 0.2% compared to 5.7% average percentage on instrument A (Figure 1f). This issue of resolution was previously observed using 8 peak beads in channels V14 and V26 for instrument A and B which correspond to the peak channel of BV750 for each instrument (Supplementary Figure 2). Additionally, the high cumulative spread in the BV750 channel in instrument B (SSM 134.24) compared to in instrument A (SSM 39.05) shown in Supplementary Tables 8 and 9. Visual representations of this cumulative spread are provided in Supplementary Figure 8, where individual pairwise combinations of BV750 with other fluorochromes are shown; although none reach a high SSM value, it is consistently higher on instrument B across all combinations.

**T cell effector subsets,** defined by APC H7-CD27 (required to identify early effector memory cells in both CD4⁺ and CD8⁺ compartments, terminal effector CD4^+^, early like effector CD8^+^, and intermediate effector CD8^+^ T cell compartments) showed reduced resolution on instrument B, compromising comparability across instruments (Figure 1e). A comparison of single-color CD27 staining against multicolor sample for both instruments (Supplementary Figure 9a), shows that in the single-color control, CD27 is easily identified and well-resolved in both instruments, although showing a higher brightness on instrument A. Therefore, the lack of resolution shown in the multicolor sample originates from an increased spread into the APC H7 channel on instrument B.

**T regulatory cells (Tregs)** described originally in OMIP-069 as CD4^+^CD25^+^CD127^-^ cells could not be properly gated on instrument B due to the underperformance of PE-Alexa Fluor 700-CD25 on this instrument, showing about 1 log fluorescence intensity difference between the two platforms (Figure 1g). Consequently, the number of events and proportion of this population is altered between instruments, from an average of 4.8% in instrument A to 2.1% in instrument B. This affected downstream analysis of Tregs showing differences on the three subsequential subsets (CD45RA⁺CD39^-^ , CD45RA^-^CD39^-^ and CD45RA^-^CD39^+^), all of which are reported relative to the total CD4 population. To determine if this was a real difference between both datasets, we performed an additional statistical analysis of these subpopulations against the total of Tregs (Table 2) and found no significant difference within healthy samples in both instruments (Figure 1c). Indicating that the bias originates from the Treg gate and not from downstream gates.

**Natural killer cell (NK) T-like cells** gated as CD45^+^CD3^+^γδ TCR^-^CD56^+^ showed reduced resolution of BUV737-CD56 on instrument B which altered the frequency of CD8 and CD2 subsets of NK T cells (Figure 1h). Supplementary Figure 9b shows that for the single-**s**tained cells in both instruments, two populations of CD56 are visible and with similar intensities, whereas in the multicolor sample the intermediate population of CD56 is difficult to be distinguished from the background, highlighting resolution issues on BUV737-CD56 due to the difference in fluorochrome brightness (Supplementary Figure 7a) and the difference in resolution of both instruments in this emission region, as depicted in Supplementary Figure 2 where channel UV13 in instrument A shows a better resolution of the intermediary populations compared to channel UV24 in instrument B. Consequently, subpopulations of NK T cells are also significantly different between both instruments when reported against CD3^+^γδ TCR^-^ . To confirm if these differences are due to the gating strategy or real differences, we performed an additional test on the NK T subsets relative to the NK T parent gate (Table 2 and Figure 1c), which showed that NK T CD2^-^ frequency remained significantly higher in instrument B. Since this population is defined by PerCP Cy5.5-CD2 positive gate, we investigated the resolution of this dye and by comparing single-color controls with multicolor sample in Supplementary Figure 9c. We observed higher spread into PerCP Cy5.5 in the multicolor sample compared to the single-color controls leading to the lack of resolution This is also highlighted in the SSM of both instruments with a higher cumulative spread in the PerCP Cy5.5 channel in instrument B (338.09) compared to in instrument A (98.18). These values are shown in blue in Supplementary Tables 8 and 9. The NKT CD2^+^CD8^-^ subset is similarly affected by the same difference in resolution of PerCP Cy5.5-CD2, and additionally by BUV805-CD8, which shows a higher positive population and an intermediate population. In instrument B, only the highly expressed CD8 cells are detected (Figure 1h) leading to a higher number of events on the negative population. Similarly to what we observed with BV421, BUV805 is the brightest dye on instrument A (Supplementary Figure 7a), while for instrument B it is a mid-intensity fluorochrome, which led for this specific combination, to not be properly resolved in instrument B.

**B cells** gated as CD3^-^CD19^+^CD20^+^ were also compromised due to the Pacific Orange-CD20 marker that showed poor resolution on instrument B, making it impossible to accurately identify B cells in the CD19 vs CD20 plot (Figure 1k). This is the result of a combination of factors: reduced stain index on instrument B for CD20 and a notably increase of spread into Pacific Orange; mainly 145.99 (instrument A) vs 767.4 (instrument B) cumulative spread (Supplementary Tables 8 and 9; highlighted in green). A representation of single-color controls and CD19 vs CD20 population in the multicolor sample can be found in Supplementary Figure 10. In addition, reduced resolution of APC H7-CD27, as stated previously, severely impacted the gating of B cell subpopulations mainly the IgD⁺CD27^-^ memory B cells and IgD^-^ cell subsets, compromising the identification of marginal zone, IgD memory, IgM^+^, and IgG^+^ subsets (Figure 1k). This led to skewed B cell frequencies and contamination of the CD19⁻CD56⁻ double-negative population with B cells, which is then critical for defining lineage-negative and positive HLA-DR populations, resulting in significant differences in population frequencies between the two instruments (Supplementary Figure 5). The representative plots of the gating hierarchy are displayed in Supplementary Figure 11.

**Innate lymphoid cells (ILC) CD4- cells**, gated as CD3^-^γδTCR^-^CD19^-^CD20^-^HLA-DR^-^CD56^-^CD16^-^ CD4^-^CD127^+^ (Figure 1i), showed a similarly reduced resolution on both instruments. APC R700-CD127 is clearly resolved at the single-control level in both instruments (Supplementary Figure 8d), whereas in the multicolor sample, it is only properly resolved in instrument A. This is due to contamination of the ILC CD4s gate, with CD20^+^CD19^+^ and CD56^+^ (lack of resolution on instrument B), as shown in Supplementary Figure 12.

**Conventional Dendritic Cells (cDCs)** are gated as CD3⁻TCRγδ⁻CD19⁻CD56⁻Lin⁻HLA-DR⁺CD11c⁺CD16⁺, further resolved by CD1c and CD141, were reduced on instrument B (CD141^+^ CD1c^-^, padj 0.007) due to pan accumulation of negative cells on that population as a consequence of upstream lack of resolution, resulting in a significantly reduced percentage of CD1c^-^ cells (Figure 1f). Interestingly, CD11c^+^CD16^-^, shows differences in the intensity for eFluor 450-CD11c, showing a brighter signal on instrument A, and making this population different between both instruments, as can be identified in the back gating figure in Supplementary Figure 12.

**Non-classical monocytes,** gated as CD3⁻CD14⁺CD16⁺, showed a significantly reduced percentage on Instrument B compared to Instrument A. Although the SI for Spark Blue 550-CD14 appears similar between the two instruments, the positive signal is brighter on instrument A. Similar SI is driven by the negative spread in instrument A. Moreover, the reduced brightness in instrument B, can be due to its optical configuration that includes an obscuration bar (a notch filter) positioned in the blue detector deck to prevent interference from the YG laser, located in the same spectral region (detector) used for Spark Blue 550 detection. This design feature further reduces the effective signal collection for Spark Blue 550 on Instrument B, lowering its brightness relative to Instrument A and compromising resolution of the CD14⁺ population (Supplementary Figure 5).

These findings underscore the importance of panel-instrument compatibility. While the panel was originally optimized for instrument A, direct transfer to instrument B, with the omission of only a single conjugate (SB436) due to instrument capabilities led to inaccurate data interpretation, with poor definition of populations and frequencies, including missing biologically relevant populations. Notably, in this OMIP-069S panel out of the 15 significantly underperforming fluorochrome–marker combination on instrument B, 7 were dyes with emission peaks in the red, far-red to near-infrared range as follows: γδ TCR PerCP eFluor 710 (710 nm), CD27 APC H7 (785 nm), CD25 PE-Alexa Fluor 700 (721 nm), CXCR5 BV750 (750 nm), CD56 BUV737 (732 nm), and CD8 BUV805 (803 nm). On the other hand, better performance of BV421 (421 nm) was observed on instrument B, compared to instrument A in the context of OMIP-069S.

Therefore, technical variables, such as instrument-specific optics design and detector choice, can significantly impact the identification and quantification of immune cell subsets, even when using an identical panel and gating strategy.

While panel design recommendations have been extensively discussed[9, 25, 26], there is still a need for defining requirements and comparison criteria for successful transfer of a panel across spectral instruments, such as from different vendors panel, especially when instruments are equipped with different optical layouts. Biological factors, such as marker classification, expression level, and co-expression, as well as technical considerations such as optimal antibody titer, clone selection, staining protocols and control optimization should remain applicable regardless of the instrument selection. However, the optical configuration and performance of a cytometer can influence fluorochrome performance, resulting in variability across instruments. Therefore, optical configuration should also be considered when making marker-fluorochrome combinations to ensure data robustness, quality, and reproducibility across instruments.

### Resolution variability across spectral flow cytometers revealed by bead-based controls allows prediction of panel performance upon transfer

#### 8-peak beads reveal instrument-specific sensitivity limitations

To investigate potential causes for the resolution differences observed between instrument A and instrument B, we analyzed 8-peak beads spanning the full emission spectrum. Since bead resolution reflects the instrument’s inherent capacity to distinguish closely spaced signal intensities within a single channel, independent of biological staining or panel-specific spillover, this approach allowed us to directly compare the resolution and sensitivity of both instruments across the detection wavelengths (Supplementary Figure 2).

While the complete bead data across all detector channels are provided in Supplementary Figure 2, we focused this analysis on the specific channels corresponding to the fluorochromes associated with populations affected in Figure 1, in order to directly link the optical configuration differences impact on the resolution of critical markers within the OMIP-069-S panel (Supplementary Figure 13).

This comparison revealed that instrument A exhibits higher resolution than instrument B in channels corresponding to fluorochromes emitting at higher wavelengths, several of which were used to define affected populations in Figure 1 (e.g., BUV737, BUV805, APC H7, PerCP-eFluor710). Conversely, instrument B shows superior resolution in the lower to mid wavelength range of the spectrum, most notably for BV421, consistent with the improved CCR7 resolution described in the previous section. Together, these bead-based results indicate that the two instruments differ systematically in resolution capacity across the emission spectrum, and that this intrinsic, wavelength-dependent difference independent of the antibody panel used is a key contributor to the instrument-specific variation in population discrimination described above.

#### Fluorochrome performance varies across instruments

To investigate the source of resolution differences at the fluorochrome level in a cellular context, we evaluated the same anti-CD4 antibody conjugated to different fluorochromes across both instruments (Supplementary Table 2). This allowed us to assess how different fluorochromes behave independent of marker-dependent expression variability and under conditions mimicking actual panel usage. To compare the two instruments, we calculated several key resolution and spectral performance metrics (Figure 2 and Supplementary Tables 10, 11, 12, 13 and 14).

**Figure 2.**
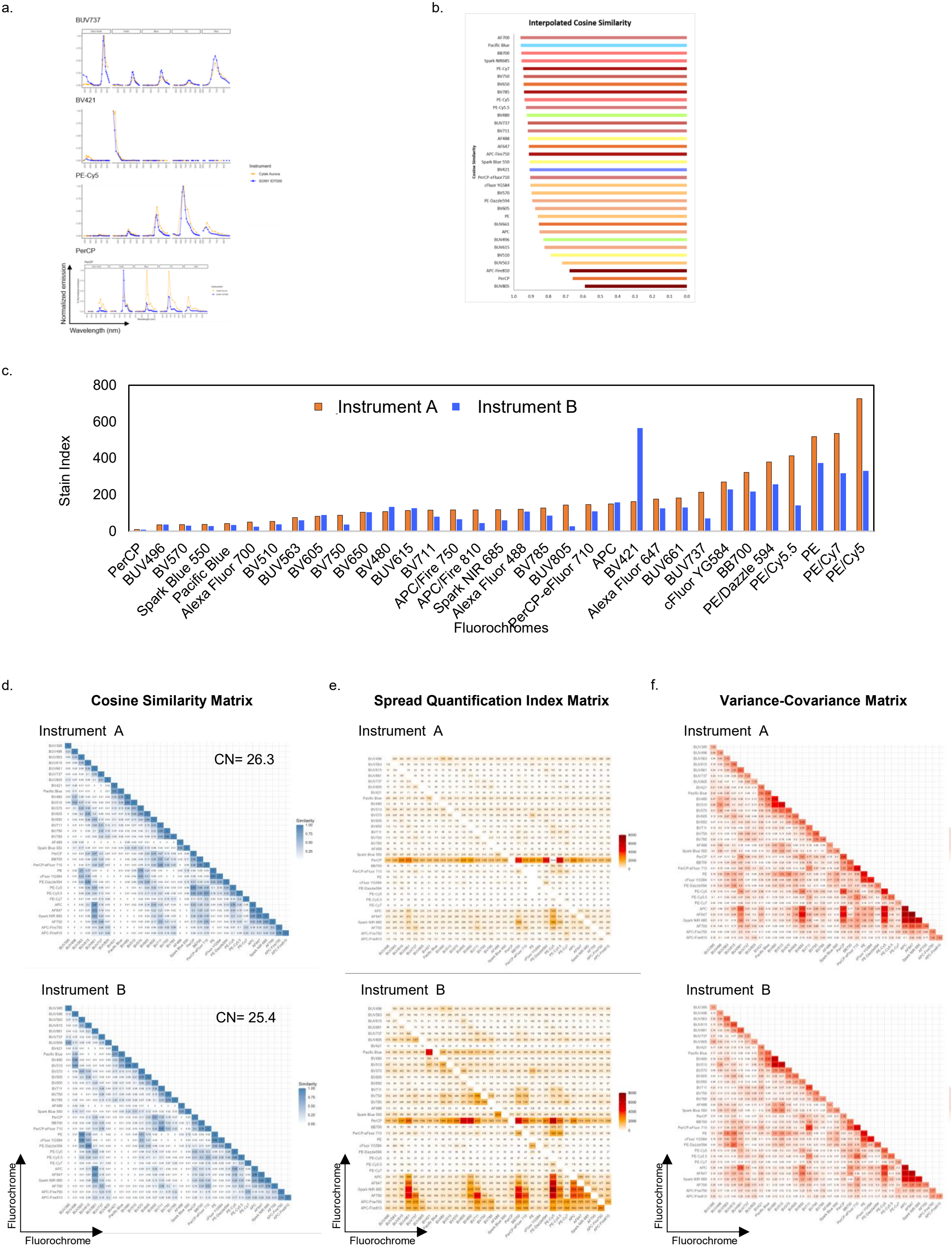
a. Representative normalized emission spectra overlay of Pacific Blue, PE-Cy5.5, and PerCp, selected to illustrate a high, an intermediate, and a low interpolated CS observed across the panel acquired from CD4-positive single-stained beads on Instrument A (orange) and Instrument B (blue), divided by excitation laser (Ultraviolet, Violet, Blue, Yellow-Green, Red). **b.** Full-spectrum cosine similarity (CS) between the interpolated emission spectra of Instrument A and B for each of the 33 CD4 panel fluorochromes, ranked from highest (top) to lowest (bottom) similarity. Bars are color-coded according to each fluorochrome’s characteristic emission color. **c.** Stain index calculated from raw single-stained CD4 data acquired on Instrument A (orange) and Instrument B (blue), shown for all 33 fluorochromes. **d.** Cosine similarity matrices between all pairwise fluorochrome combinations from CD4 single-stained bead controls, for Instrument A (top; CN = 26.3) and Instrument B (bottom; CN = 25.4). **e.** Spread quantification index matrices for the same fluorochrome pairs and instruments as in d, quantifying pairwise resolution between dyes independently of detector sensitivity and dynamic range. **f.** Variance-covariance matrices for the same fluorochrome pairs and instruments as in d and e.

### Stain indices and fluorochrome brightness ranking differs between the acquisition instruments

SI calculations revealed higher values on instrument A for 28 out of the 33 tested fluorochromes (Figure 2c), with the highest SI on instrument B observed for BV421, as observed in the OMIP-069-S single-color controls. Instrument A intentionally blocks part of the light in the range of 420 nm of the violet laser with an obscuration bar. Interestingly, although the mean fluorescence intensity of the CD4 positive populations was often higher on instrument B, the higher standard deviation (SD) of the negative populations resulted in lower SI values overall (data not shown). This suggests a higher level of background noise on instrument B, impacting population resolution.

Furthermore, as seen in Figure 2c, fluorochrome brightness rankings differed between both instruments, emphasizing that fluorochrome behavior is instrument-dependent and not only intrinsic to the fluorochrome. This variation in the SI underscores the importance of re-evaluating marker-fluorophore combinations when transferring panels between instruments.

### Cosine Similarity reveals comparable fluorescence emission profiles

The emission profile is a result of the combination of the emission spectra of each fluorochrome, instrument configuration, and the instrument settings used for acquisition. If any individual detector were showing an unbalanced gain or voltage, the signal would be either too weak (if the amplification was set too low) or excessively intense (due to excessive gain or voltage). Interestingly, despite the configuration and settings differences, the overall spectral shapes were highly comparable between instruments. This suggests consistent acquisition settings were used, and no detector-specific saturation or under-amplification was observed (Supplementary Figure 14a).

Overlaying the normalized emission spectra from single-stained CD4 of some fluorochromes like Pacific Blue, PE-Cy5.5 and PerCP chosen to illustrate the highest, an intermediate, and a low interpolated CS observed across the panel (Figure 2a), revealed a sharper spectral signature on the instrument B compared to the instrument A. This is attributed to instrument B’s higher number of detectors and the light diffraction grating-based design, which splits light evenly across 147 PMT detectors, each capturing photons emitting within the same +-10 nm narrow bandpass. In contrast, instrument A’s 64 detectors use wider bandpass filters, which results in more photons being captured by the same detector. This increased number of detectors lead to sharper delineation of the emission profiles of the different fluorochromes. Of the 33 fluorochromes spectra interpolated, 20 showed CS above 0.9, <u>9</u> between 0.7 and 0.9, and 4 below 0.7 (BUV805, PerCP, APC-Fire810, and BUV563), indicating that a high similarity value is achieved between instruments. A complete overview of the interpolated spectra CS can be found in Supplementary Table 10 and Supplementary Figure 14b.

Consistent with instrument B’s higher detector number and sharper spectral delineation described above, analysis of CS for both instruments revealed a relatively homogenous distribution of similarity values (Figure 2d), with slightly lower values on instrument B. Moreover, the sum of all similarity scores for instrument B is 88.64 while for instrument A is 95.83, as expected by the number of detectors and the sharper delineations of the signatures.

Minor differences in fluorochrome spectral signatures can significantly impact the unmixing process and data resolution, particularly in secondary emission peaks where higher or lower levels of spread may occur. This is the reason why SB436 was excluded from the analysis, with a similarity of 0.97 on the instrument B and high spread in the BV421 channel, while this pair in the instrument A shares a similarity value of 0.95 and can be resolved upon unmixing (Supplementary Figure 3).

Moreover, pairs of single-color controls unmixed with the 33-color matrix were concatenated to show the highest similarity pairs for both instruments in Figure 3a. All analyzed populations can be easily resolved in both instruments, suggesting that these differences cannot explain the differences shown in the tested panel. CN values, which reflect how fluorochromes behave at the multicolor level, slightly varied between instruments, being 28.12 for instrument A data and 26.22 for instrument B. Despite these minor differences, the unmixing is successful in both instruments. However, higher variance is observed in positive populations such PE or APC, when plotted against cFluor YG584 or Spark NIR 685 in instrument B, which could be one of the reasons for the lower resolution in some markers previously discussed (Figure 3a).

**Figure 3.**
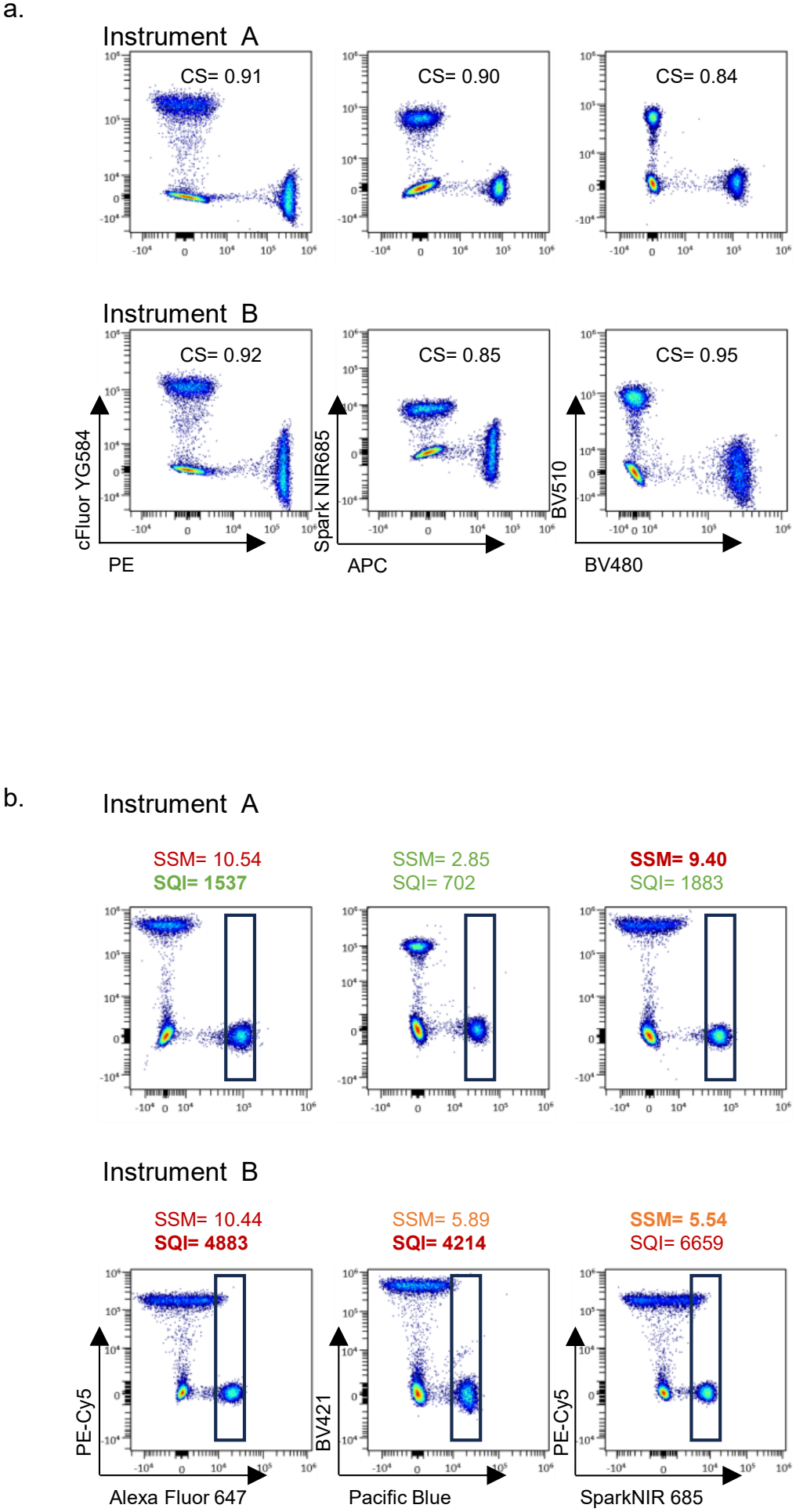
a. Biaxial plots of dye pairs with high cosine similarity (CS ≥ 0.90) in both instruments: PE vs cFluor YG584, APC vs Spark NIR685, and BV480 vs BV510. Instrument A is shown on top and instrument B on the bottom. Concatenated CD4-positive single stains are displayed with matched axes to allow direct visual comparison between instruments. To enable equivalent scaling, the arcsinh transformation cofactor was adjusted independently for each instrument so that the standard deviation of the double negative population was equal across instruments, ensuring the best visual representation. **b.** Biaxial plots of dye pairs with high SQI or SSM: AF647 vs PE-Cy5, Pacific Blue vs BV421, and Spark NIR685 vs PE-Cy5. SSM and SQI values are color-coded to indicate the extent of spreading: green indicates low spillover spreading, within the preferred range; orange indicates moderately increased spreading; and red indicates high spreading, which may compromise the resolution. Layout and scaling adoption are the same as in panel a.

### Spread is instrument dependent and should be evaluated while transferring panels and can be predicted using CD4 single-stained samples

Spread reflects the increase in measurement variance within a given detector because of spectral overlap and the unmixing process. To quantify spread, we compared three complementary metrics: the SSM (Supplementary Table 11 and 12), SQI (Figure 2e and Supplementary Tables 13 and 14) and variance-covariance matrix (Figure 2f).

SSM is the most widely used method for assessing spread and for identifying underperforming detectors and has therefore been used for panel design[18]. However, it is detector-type dependent and is best suited for comparisons between similarly configured instruments. Given the differences in type and number of detectors between instrument A and instrument B, we additionally calculated the SQI which quantifies the resolution between a pair of dyes independently of detector sensitivity and dynamic range[19].Because it normalizes these instrument-specific factors, SQI is better suited than SSM for direct cross-instrument comparison. Notably, since SQI depends on both brightness of a given fluorochrome and variability in the signal, SQI tables revealed a resolution deficit in the red detectors of instrument B relative to instrument A, a finding consistent with the multicolor panel comparison discussed above and now confirmed at the level of individual CD4 single stains.

As shown in Figure 3b, similar SSM values for both instruments can result in vastly different SQI values, highlighting why the two metrics cannot be interchanged. For instance, when representing a double-positive population for PE-Cy5 and Alexa Fluor 647, even though instrument A has an SSM value of 10.54, the SQI value of 1537 would allow to clearly resolve a double-positive population. However, for instrument B with an SSM value of 10.44 (very similar to instrument A’s SSM value) and an SQI value of 4883 for the same marker combination, it would be difficult to resolve a co-expressing population effectively, this also applies for BV421 vs Pacific Blue shown in the same Figure 3b. Lastly comparing PE-Cy5 and Spark NIR 685 show higher SSM value for instrument A than instrument B (9.40 vs 5.54) which alone might be an indication of improved resolution on instrument B. However, the corresponding SQI values (1883 for instrument A vs 6659 for instrument B), indicate that instrument B would likely have difficulties in defining a double-positive population for this pair of fluorochromes.

Together, these results demonstrate that spread behaves differently between instrument A and instrument B even for identical dye combinations, and that SQI, rather than SSM alone, is the more reliable indicator when comparing spread across different platforms. This highlights the need for adaptation when transferring an optimized panel designed for one instrument to another, mainly for markers assigned to dye pairs with high SQI values. The resolution of these markers will be most impacted during the transfer process.

Moreover, to predict which fluorochrome combinations might introduce unmixing-dependent spread (UDS) due to overlapping spectral signatures, we also calculated the CRLB. A metric that can guide users during panel design to assess high values between non-co-expressed markers (Figure 2f). Although CRLB is considered instrument independent as a metric, the specific fluorochrome combinations contributing to high values can differ between instruments because of differences in their spectral signatures, described before. Therefore, this metric is relevant when transferring panels, since a combination of fluorochromes with low UDS in the original instrument can have a higher UDS value on the other instrument which can be alarming, especially for co-expressed markers. For example, in Instrument A and B, high UDS values were depicted between AF647, SparkNIR685, and APC. However, for this specific set of fluorochromes, panel design can play a major role, assigning these overlapping dyes to markers that are not co-expressed aiming to address those spread concerns, as on both platforms, all three populations can be clearly resolved using single-color control CD4s. On the other hand, instrument B shows a new UDS problematic area between BV480 and BV510 that is not present on instrument A. BV480 and BV510 CS is 0.84 in instrument A vs 0.95 in instrument B, which can explain this difference. Representative plots of these fluorochrome pairs are shown in Figure 3a, where axes are arcsinh transformed with cofactors adjusted independently per instrument so that the standard deviation of the double-negative population is equal across instruments. Therefore, when transferring an original panel containing this set of fluorochromes from instrument A to instrument B, it is important to check the marker-fluorochrome combination to assess resolution of the double-positive population.

#### CD4s single stains can be used to predict loss of resolution in a multicolor sample

To further assess whether the observed fluorochrome-specific differences extend beyond individual stains and impact complex multicolor experiments, we next calculated the same set of metrics (SI, CS, CN, SSM, SQI and CRLB) with the single-stained controls from OMIP-069-S (Supplementary Figure 7 and Supplementary Tables 8, 9, 15 and 16).

The antigen-specific single-color controls of OMIP-069-S showed comparable results to CD4s. Therefore, to check whether antibody behavior can be predicted with CD4s, we used the results from the CD4s characterization to compare with the single-color controls which match the staining in the multicolor sample.

Fluorochrome pairs that exceeded an SQI of 4000 for the CD4 single-stain data on instrument B, but not on instrument A, are shown at the multicolor sample level in Figure 4a; no double-positive population could be reliably resolved for any of these pairs on instrument B. This highlights the value of characterizing instrument-specific performance ahead of time since this challenge could have been anticipated.

**Figure 4.**
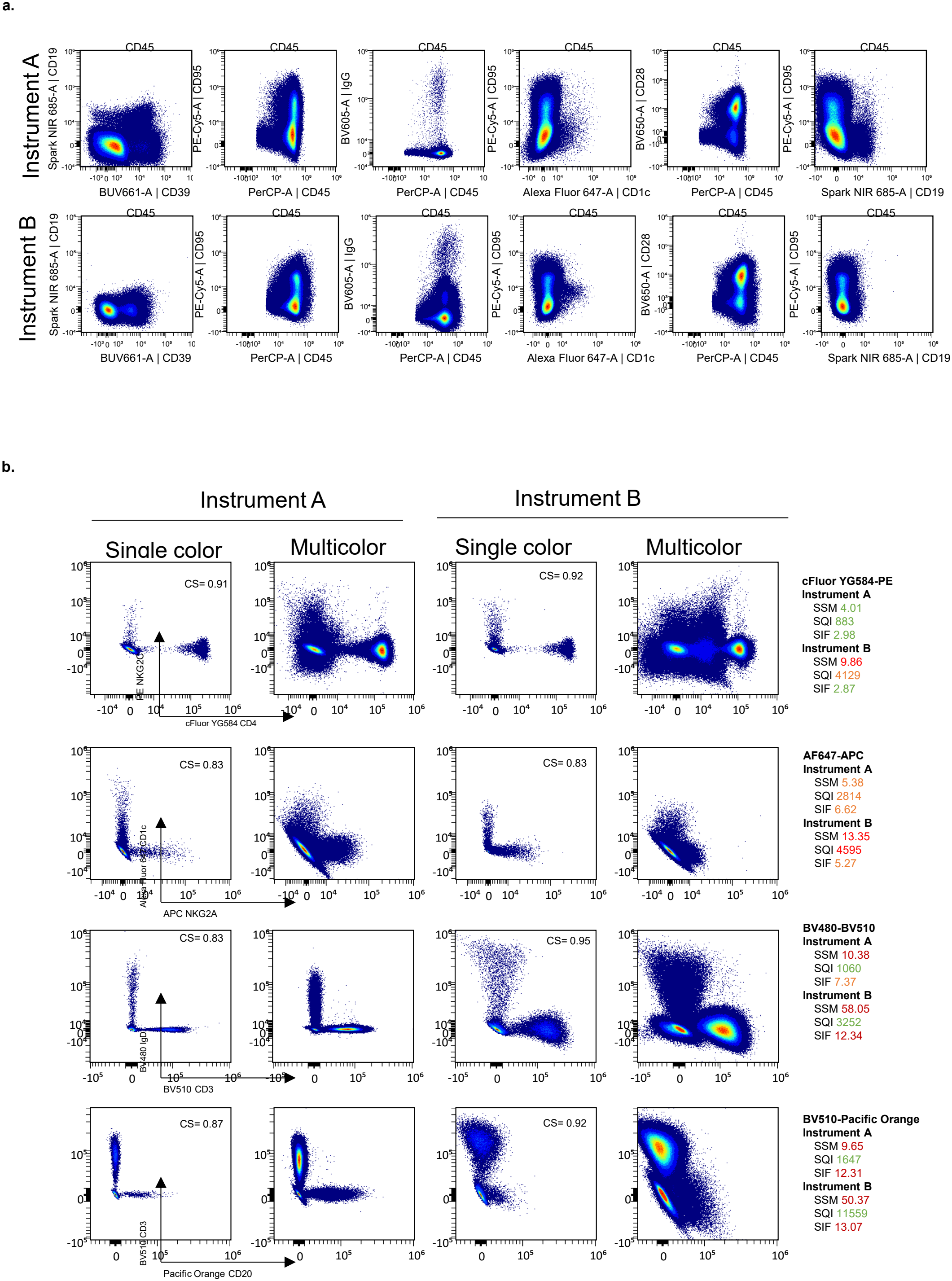
a. Biaxial plots of the six marker combinations predicted to show reduced resolution on instrument B (SQI > 4000 on instrument B, but not on instrument A, based on CD4 single-stain data), shown here at the 39-color multicolor panel level for instrument A (top row) and instrument B (bottom row). Bi-exponential scaling was set identically across both instruments for each plot to allow direct visual comparison. **b.** Integration of resolution metrics across single-color and multicolor acquisition for four representative dye pairs with high cosine similarity (CS > 0.9) on both instruments: cFluor YG584/PE, Alexa Fluor 647/APC, BV480/BV510, and BV510/Pacific Orange. For each pair, single-stained concatenated control files (left) gated in singletss-Live and the corresponding multicolor sample (right) gated on singlets-liveCd45+are shown side-by-side for instrument A and instrument B, with matched axis scaling. CS, SSM, SQI, and SIF values for each pair and instrument are reported alongside the corresponding plots. SSM, SQI and SIF values are color-coded to indicate the extent of spillover spreading: green indicates low spreading, within the preferred range; orange indicates moderately increased spreading; and red indicates high spreading, which may compromise the resolution.

Furthermore, in Figure 4b, we analyzed dye pairs with a high CS (above 0.9) in both instruments. We first checked the combination of cFluor YG584 and PE. On both instruments, all populations (single positives and double negatives) could be resolved well (SQI=883 on instrument A, 4129 on instrument B). Standard Error Inflation Factor (SIF) [21]reveals a low value, below 3 for both, while SSM is 4.01 for instrument A and 9.86 for instrument B.

The SIF predicts how much the spread of a fluorochrome’s unmixed signal increases because of the other fluorochromes in the panel, a phenomenon the authors call unmixing-dependent spreading (UDS)[21]. Each fluorochrome’s SIF indicates the factor by which its unmixed standard deviation is expected to increase, compared with being unmixed alone. A SIF of 1 indicates no inflation. As a rough guide, values below 3 are of minimal concern; values between 3 and 8 indicate moderate spreading, and values above 8 indicate severe spreading. Unlike CS, which compares two signatures at a time, and CN, which gives a single value for the whole panel, SIF gives a value for each fluorochrome that accounts for its collinearity with all the other dyes at once. SIF is a prediction based on the spectral signatures, and it closely tracks the spread measured in the negative population (unmixing spreading error), but it is not the measured spread itself.

We next analyzed the combination of Alexa Fluor 647 and APC, with a CS of 0.83 on both instruments. Spread was above 5 on both (SIF = 6.62 and 5.27, respectively), SSM was 5.38 and 13.35, while SQI was 2814 and 4595, for instrument A and instrument B, respectively. Here, the loss of resolution for these 3 populations could not be explained by SSM or resolution metrics for individual fluorochromes, but rather by high UDS between the two pairs.

We then analyzed the combination BV480 and BV510, with CS of 0.83 on instrument A and 0.95 on instrument B. Despite high UDS on both instruments and high values of SSM, SQI values remained relatively low (1060 on instrument A and 3252 on instrument B), and the double-negative population could be resolved from both single positive populations on both platforms.

Lastly, in Figure 4b, we compared the combination BV510 and Pacific Orange. Although the SIF value was above 12 on both instruments and SSM displayed high values as well (9.65 and 50.37), the combination could still be resolved on instrument A (SQI=1647), whereas the corresponding subsets were difficult to resolve on instrument B (SQI=11559).

Together, these results show that different spread metrics act in a complementary rather than redundant manner and should be considered jointly during panel design and specifically when transferring a panel between instruments. When used individually, they fail to predict the loss of resolution of certain fluorochromes, but their integrated assessment helps to better understand how spread will impact panel performance.

#### OMIP-069-S single-color controls can be used to predict loss of resolution in a multicolor sample

Results for SI, CS, and CN in antigen-specific single-color controls were consistent with the CD4 data. We found different rankings of SI (Supplementary Figure 7a), and similar but not identical CS values (Supplementary Figure 7b). CN values were 49.4 for instrument A and 46.5 for instrument B. Consistent with this, total cumulative spillover spreading summed across the SSM matrix was 2.4-fold higher on instrument B than on instrument A (7275.14 vs. 3041.17; Supplementary Tables 8, 9). Since the OMIP-069-S panel was transferred from instrument A to instrument B, similarity matrix and CN alone cannot explain the under-performance observed for some markers on instrument B; then we consequently evaluated the spread on the single-stained controls samples of OMIP-069-S.

To assess which dye combinations might be affected while transferring the OMIP-069-S panel from instrument A to instrument B, we calculated the spread metrics described above. Given that the panel was originally designed for instrument A, we selected dye pair combinations for which instrument A yielded SQI values below 4000, while instrument B yielded higher values. These pairs are likely to perform well on instrument A, where resolution was good, but may present challenges on instrument B, particularly if double-positive populations are expected. SQI and SSM matrices are shown for both instruments in Supplementary Figure 6 and Supplementary Tables 8 and 9, respectively.

While the panel on instrument A had few conflicting dye combinations, PECy5 and PECy5.5, instrument B’s SQI matrix showed several new conflicting pairs, clustering in four regions (Supplementary Figure 7c, boxed as well as Supplementary Tables 15 and 16). This pattern was evident among BUV661, BUV737, BUV805, BV605, BV711, PerCP-Cy5.5, PerCP-eFluor710, and APC-H7, all markers whose resolution was compromised in the multicolor sample: each shows an SQI value above 4000 on instrument B for at least one pairing, while remaining below 4000 for the same pairing on instrument A. Although using the original fluorochromes will give a more accurate prediction of the multicolor behavior, we have shown that widely available CD4 kits can anticipate most of the potential issues.

#### Platform-dependent sensitivity can alter biological conclusions at the population level

Having established that instrument A and instrument B differ in resolution for specific fluorochrome combinations, we next asked whether these differences translate into different scientific conclusions when comparing two biologically distinct cohorts. We performed a statistical analysis comparing healthy donors and GBM patients’ samples acquired on both instruments (Figure 5).

**Figure 5.**
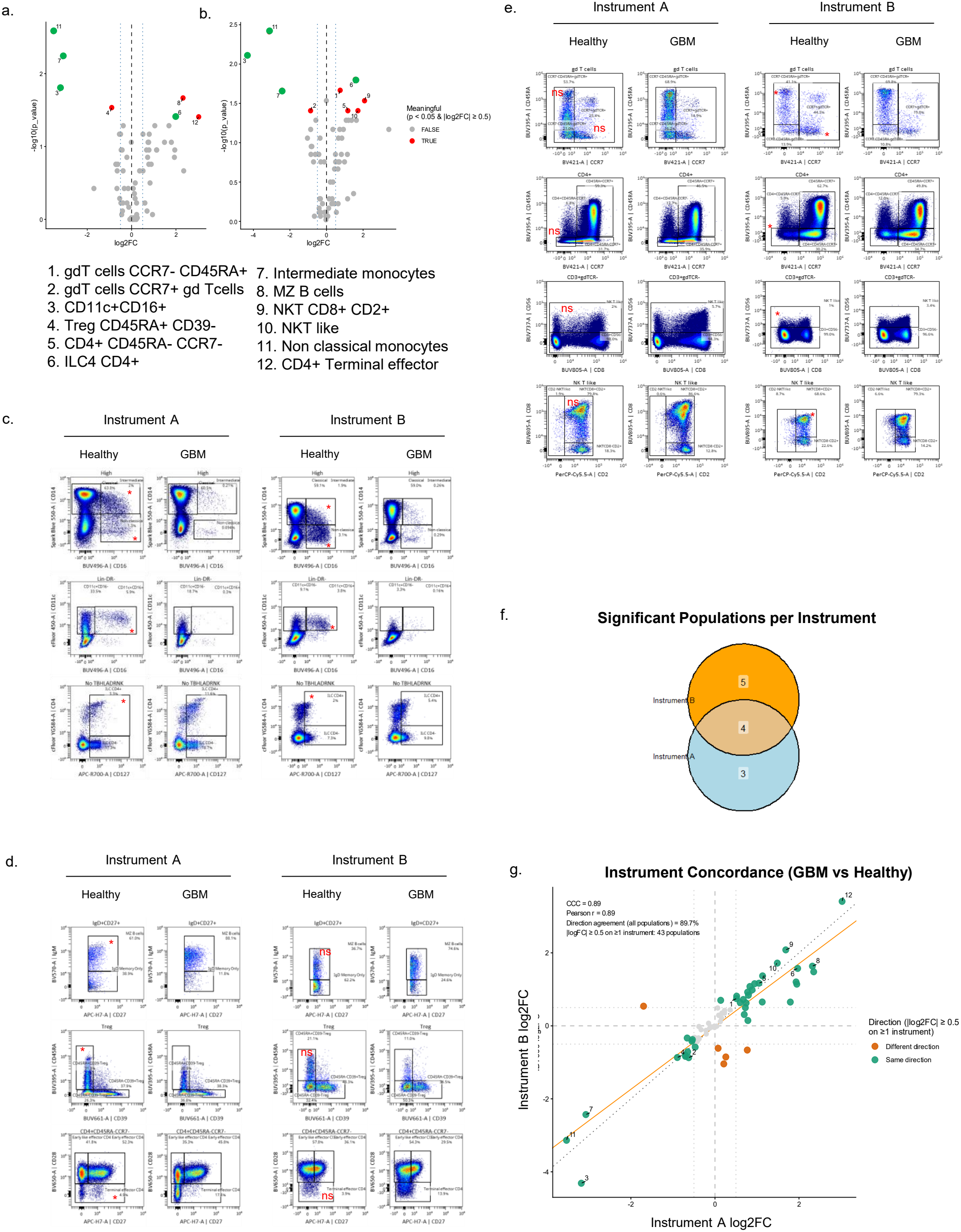
a–b. Volcano plots of healthy vs GBM comparisons for instrument A (a) and instrument B (b), plotting log2 fold-change against −log10(p-value) for all gated populations. Red and green points indicate populations meeting the significance threshold in one instrument and both instrument respectively (p < 0.05, |log2FC| ≥ 0.5); numbered populations correspond to the legend below. Instrument A identified 7 significant populations; instrument B identified 9. **c.** Representative gating plots for the four populations found significant on both instruments (concordant): non-classical and intermediate monocytes (top), CD11c+CD16+ (middle), and ILC4 CD4+ (bottom), shown for healthy and GBM samples on instrument A and instrument B. **d.** Representative gating plots for the three populations significant on instrument A only: MZ B cells (IgD+IgM+CD27+, top), CD45RA+CD39− Treg (middle), and Terminal effector CD4+ (bottom). **e.** Representative gating plots for the five populations significant on instrument B only: CCR7−CD45RA+ gd T cells and CCR7+ gd T cells (top row), CD45RA−CCR7− CD4+ T cells (second row) and NKT-like and NKT CD8+CD2+ (last two rows). **f.** Venn diagram summarizing the overlap in significant populations between instruments (p < 0.05, |log2FC| ≥ 0.5): 3 significant on instrument A only, 5 significant on instrument B only, and 4 concordant across both. **g.** Instrument concordance for GBM vs healthy log2 fold-changes across 43 populations with |log2FC| ≥ 0.5 on at least one instrument. Instrument A log2FC is plotted against instrument B log2FC for each population; the dotted grey line indicates perfect agreement (y = x), and the solid orange line represents the Lin’s concordance correlation coefficient (CCC)-derived best fit. Green points indicate populations with concordant direction of change between instruments; orange points indicate discordant direction; grey points indicate populations with |log2FC| < 0.5 on both instruments. Pearson correlation (r) and CCC were both 0.89; direction agreement across all 43 populations was 89.7%.

When we compared statistical significance and effect sizes, we observed that after Benjamini-Hochberg (BH) correction, no subpopulation was significantly different in our data set between healthy and GBM (padj for all 12 populations discussed below ranged, from 0.18 to 0.35). However, our aim here was to determine whether both instruments detect the same differences between GBM vs healthy, regardless of their biological relevance. For this reason, the results presented in this section correspond to significant non-corrected data for multiple testing. Figure 5 shows volcano plots for both instruments, with instrument A (Figure 5a) identifying 7 populations and instrument B (Figure 5b) identifying 9, all listed in Table 3. Four populations were found to differ significantly between healthy vs GBM in both instruments: non-classical and intermediate monocytes (Figure 5c, top row), CD11c^+^ CD16^+^ (Figure 5c, middle row), and ILC4s (Figure 5c, bottom row). Hence, we conclude that these populations are properly resolved in both instruments and represent biologically relevant findings worthy of further investigation. However, this becomes more challenging when only one of the instruments detects differences between both cohorts. In Figure 5d, a set of plots illustrate the three populations that differ significantly between healthy vs GBM on instrument A but not on instrument B: MZ B cells (IgD^+^IgM^+^CD27^+^ B cells, top row), CD45RA^+^CD39^-^ T reg (middle row) and terminal effector CD4^+^ (bottom row). MZ B cells require APC H7-CD27 to be resolved and, as previously discussed, this is not achieved on instrument B in this panel. Therefore, any difference between healthy vs GBM in this population is missed on this instrument. Moreover, the other 2 populations, terminal effector CD4^+^ (bottom) and CD45RA CD39^-^ T reg (middle), already showed instrument-related discordance in our comparison of healthy samples acquired separately on both instruments. Given that these populations are not consistently resolved even between two healthy-only acquisitions, it is not surprising that instrument B with poorer resolution also fails to detect a difference between healthy and GBM samples.

**Table 3.** Populations with significant differences (uncorrected p < 0.05, |log2FC| ≥ 0.5) between healthy donors and GBM patients on instrument A and/or instrument B. For each of the 12 populations identified as significant on at least one instrument, log2 fold-change (log2FC), raw p-value, and Benjamini-Hochberg-adjusted p-value (padj) are reported separately for instrument A and instrument B, along with the significance call (p < 0.05, |log2FC| ≥ 0.5) for each platform. Populations are categorized as concordant significant (significant on both instruments), instrument A-only significant, or instrument B-only significant.

| **Population** | **logFC<br>Instrument A** | **logFC<br>Instrument B** | **pvalue<br>Instrument A** | **pvalue<br>Instrument B** | **padj<br>Instrument A** | **padj<br>Instrument B** | **Category** |
|---|---|---|---|---|---|---|---|
| Non classical monocyes %Clean up | -3.532 | -3.135 | 0.003 | 0.004 | 0.179 | 0.230 | Concordant significant |
| Intermediate monocytes %Clean up | -3.072 | -2.431 | 0.006 | 0.022 | 0.191 | 0.230 | Concordant significant |
| CD11c+CD16+ %CD3-TCRgd- | -3.181 | -4.312 | 0.016 | 0.008 | 0.292 | 0.230 | Concordant significant |
| MZ B cells %CD3-gdTCR-CD19+CD20+ | 2.319 | 1.634 | 0.022 | 0.052 | 0.292 | 0.230 | Instrument A-only significant |
| CD45RA+CD39-Treg %CD4+ | -0.895 | -0.867 | 0.029 | 0.068 | 0.292 | 0.230 | Instrument A-only significant |
| Terminal effector CD4 %CD4+ | 3.025 | 3.410 | 0.039 | 0.068 | 0.292 | 0.230 | Instrument A-only significant |
| ILC CD4+ %CD3-gdTCR-CD19-CD20- | 1.968 | 1.573 | 0.039 | 0.016 | 0.292 | 0.230 | Concordant significant |
| NKT CD8+CD2+ %CD3+gdTCR- | 1.685 | 2.081 | 0.052 | 0.029 | 0.292 | 0.230 | Instrument B-only significant |
| CD4+CD45RA-CCR7- %CD4+ | 1.047 | 1.167 | 0.052 | 0.039 | 0.292 | 0.230 | Instrument B-only significant |
| CCR7-CD45RA+gdTCRpos %gdT | 0.513 | 0.747 | 0.068 | 0.022 | 0.292 | 0.230 | Instrument B-only significant |
| NKT like %CD3+gdTCR- | 1.484 | 1.719 | 0.087 | 0.039 | 0.292 | 0.230 | Instrument B-only significant |
| CCR7+gdTCR+ %gdT- | -0.625 | -0.872 | 0.175 | 0.039 | 0.351 | 0.230 | Instrument B-only significant |

Figure 5e shows the five populations differing with statistical significance on instrument B but not on instrument A. Three of these populations are defined by BV421-CCR7; CCR7^-^CD45RA^+^ and CCR7^+^CD45RA^+/-^ γδ T cells as well as CCR7^-^CD45RA^-^ CD4^+^ T cells (Figure 5e, top 2 rows). Interestingly, for defining all these 3 populations, BV421 is needed, which showed the highest SI in instrument B among all fluorochromes in the CD4 single-stained samples (Figure 2c), proving to be one of the best resolved marker for instrument B, while showing a reduced resolution on Instrument A. Poor resolution of CCR7 on instrument A likely causes CCR7-expressing events to be gated as negative events and therefore, underrepresenting the positive populations in both healthy and GBM samples on that platform for the above listed γδ T cell and CD4 T cell subsets, reducing statistical power to detect true differences. The remaining significant populations in instrument B, NKT-like and NKT CD8^+^CD2^+^ cells, follow a different pattern. Both populations depend on markers that we previously found to be poorly resolved specifically on instrument B rather than instrument A: BUV737-CD56, which showed reduced resolution on instrument B due to lower spectral resolution in that emission region (Supplementary Figure 10), and PerCP Cy5.5-CD2, for which instrument B showed substantially higher cumulative spread in the multicolor sample than instrument A (SSM sum 338.09 vs. 98.18; Supplementary Tables 8, 9). The NKT CD2^+^CD8^+^ subset is additionally affected by BUV805-CD8, which is the brightest dye on instrument A but only a mid-intensity fluorochrome on instrument B, limiting resolution of the CD8 intermediate population on that platform. Because instrument B and not A is the platform with reduced resolution for these markers, the significant GBM vs healthy difference detected for NKT like and NKT CD8^+^CD2^+^ cells on instrument B should be interpreted with caution, as it may reflect resolution- or spread-dependent differences in population definition rather than a robust, reproducible biological effect.

The analyses above address which cell populations differ between healthy donors and GBM patients and whether the two instruments identify the same biologically relevant populations. However, when statistical significance is defined by a fixed threshold, minor differences in p-values can lead to different classification across instruments. For example, a population with a p-value of 0.049 on instrument A and 0.052 on instrument B would be classified as significant on one instrument but not the other. This is the case for several of instrument B only-significant populations described above, which were only narrowly non-significant in instrument A: CCR7^-^CD45RA^+^ γδ T cells (instrument A p value=0.07), CD45RA^-^ CCR7^-^ CD4 T cells (instrument A p value=0.052), NK T like (instrument A p value=0.09) and NK T CD8^+^CD2^+^ (instrument A p value=0.052). Such threshold-based classification does not, however, directly address the reproducibility or transferability of the measured population frequencies themselves. We therefore next asked whether population frequencies measured on instrument A were reproducible on instrument B, independent of significance calls.

To address this, we performed two additional statistical analyses. These were carried out on all populations gated in this panel allowing us to assess general reproducibility across the panel. Pearson correlation showed a correlation of 0.89 between the population frequencies measured on the two instruments, indicating strong agreement in how populations vary across samples between instruments. Lin’s concordance correlation coefficient (CCC), which additionally penalizes systematic deviation from the line of perfect agreement rather than measuring correlation alone, was likewise 0.89. Figure 5g plots for each population, the fold-change between healthy and GBM samples on instrument A (x-axis) against the corresponding fold-change measured on instrument B (y-axis). If both instruments reported the same values, all populations points would fall on the dotted line, representing perfect agreement. For each population, the fold-change between GBM and healthy samples on instrument A (x-axis) is plotted against the corresponding fold-change on instrument B (y-axis); if both instruments reported identical values, all points would fall on the dotted line of perfect agreement. We observe that five populations change direction between instruments (orange points, Figure 5g), consistent with the reported 89.7% direction agreement.

A Pearson correlation and Lin’s CCC of 0.89 indicate that there is not a systematic bias favoring either instrument, but also, that the data obtained from the two instruments is not fully comparable and those differences, as described above, can significantly change biological interpretation. The orange line in Figure 5g represents the CCC-derived best fit and shows that instrument A tends to report bigger fold-changes for the same biological shift than instrument B for the same underlying biological shift. This compression was not universal: for CD11c^+^CD16^+^ cells, instrument B reported a larger fold-change than instrument A (−4.31 vs. −3.18), illustrating that the slope reflects an average trend across the panel rather than a rule that holds for every population. The intercept of that slop is –0.017 which means that there is no meaningful constant offset between instruments. Thus, neither instrument is systematically reporting bigger or smaller differences regardless of the magnitude. However, the slope is 0.86 meaning that for every unit of change reported by instrument A, instrument B reports about 0.86 units. This means that, for this panel, instrument B compresses the effect sizes slightly relative to instrument A.

Overall, instrument A and instrument B largely agree on the direction and general magnitude of GBM-associated changes (CCC/r ≈ 0.89, 89.7% direction agreement, no systematic instrument bias), but instrument B consistently reports smaller effect sizes (slope ≈ 0.86) than instrument A, a difference small enough not to favor either platform overall, yet large enough that borderline populations can cross the significance threshold on one instrument and not the other.

## Discussion

The increasing adoption of spectral flow cytometry has expanded the achievable dimensionality of immunophenotyping experiments, but it has also introduced challenges related to reproducibility and panel transferability across instruments. In this study, we critically evaluated the transfer of a published and validated OMIP panel; the OMIP-069 [8, 15] from its original instrument, the Cytek Aurora (instrument A), to a spectrally distinct instrument, the SONY ID7000 (instrument B). By combining biological readouts with a comprehensive suite of quantitative spectral performance metrics, we demonstrate that instrument choice alone can substantially alter both population resolution and downstream biological conclusions, even when identical samples, reagents, staining protocols, and gating strategies are used.

### Instrument-specific optical design drives differential fluorochrome performance

Our results demonstrate that differences in optical architecture and detector technology between spectral cytometers translate into non-trivial differences in fluorochrome resolution. Although both instruments used in this study use comparable excitation laser lines (355, 405, 488, 561 and 637 vs 640 nm), their approaches to light dispersion and detection differ fundamentally: Aurora uses 64 CWDM-based avalanche photodiode detectors with wider, unevenly spaced bandwidths per channel, whereas ID7000 uses a diffraction-grating design that distributes light evenly across 147 PMT detectors, each capturing a narrow ∼10 nm bandpass. These design choices affect sensitivity, background noise, dynamic range, and ultimately population resolution, particularly in the far-red and near-infrared regions of the spectrum. This was directly reflected in our 8-peak bead analysis, where instrument A showed higher resolution for channels corresponding to longer-wavelength fluorochromes like BUV737, BUV805, APC-H7, and PerCP-eFluor710, while instrument B showed superior resolution in the lower-to-mid wavelength range for BV421. This observation directly predicted which markers could underperform once these fluorochromes were used in a cellular multicolor context.

Consistent with prior reports comparing APD- and PMT-based systems[27, 28], we observed higher stain indices for most fluorochromes on the Aurora, despite comparable or even higher positive signal intensities on the ID7000. This discrepancy was largely driven by increased variability in the negative populations on the ID7000, underscoring that fluorochrome brightness alone is an insufficient predictor of resolution. Physical instrument features could also directly explain individual cases of underperformance: for example, ID7000’s notch filter in the blue laser path, positioned to prevent interference from the adjacent yellow-green laser, measurably reduced light collection for Spark Blue 550, lowering its effective brightness and compromising CD14^+^ population resolution, relative to Aurora’s performance. These findings reinforce the concept that fluorochrome behavior is not an intrinsic property of the dye alone, but rather a property of the dye–instrument combination, as previously suggested for both conventional and spectral cytometry[15, 29].

### Resolution, not detectability, determines biological interpretability

A key insight from this study is that while spectral cytometers may detect all fluorochromes, they do not necessarily resolve them equivalently. Several markers critical for immune subset identification in OMIP-069S, particularly those conjugated to long-wavelength emitting dyes, were detectable on the ID7000, but lacked sufficient resolution to support reliable gating. This distinction is crucial: detectability ensures signal presence, whereas resolution determines interpretability.

In our example of OMIP-069S, the loss of resolution for markers such as TCR γδ, CD27, CXCR5, CD25, CD56, and CD19 in instrument B, had cascading effects on downstream gating hierarchies, leading to altered frequencies or complete loss of biologically meaningful populations. These effects were not random but systematically associated with fluorochromes emitting in spectral regions where the ID7000 exhibited lower resolution in the 8-peak bead analysis. This observation supports earlier work emphasizing the value of bead-based resolution assessments as predictors of panel performance [30, 31] and extends their relevance to spectral instruments.

### Practical implications: instrument configuration knowledge and vendor/facility consultation are essential for panel transfer

These findings carry a direct practical consequence: successful panel transfer cannot rely on generic, panel-level compatibility checks alone, but requires users to understand the specific optical configuration of the instrument intended for use in detail. Including its laser lines, detector number and bandwidth per module, known obscuration features, and standardization/acquisition mode, as these directly determine which fluorochrome-marker pairings will retain adequate resolution.

Because this information is not always readily accessible or interpretable from instrument specification sheets alone, we recommend that researchers who plan to transfer a panel, consult directly with the instrument manufacturer and, where available, their institution’s flow cytometry SRL before finalizing marker-fluorochrome assignments. Core facility staff and vendor application specialists are often best positioned to advise on instrument-specifics, recommend appropriate standardization protocols, and help identify which conjugates in an existing panel are most likely to require substitution or re-optimization on a new platform. Since instrument variability exists even within vendors, it is recommended to make use of the specific instrument’s characterization. Proper characterization of the instrument with CD4-stained cells can be done before running single-color controls or multicolor samples of a given panel. Although using the original fluorochromes will give a more accurate prediction of the multicolor behavior, widely available conjugated anti-CD4 antibodies can anticipate most of the potential issues and reduce the need to buy panel-specific antibodies to assess panel transferability. Finally, vendor databases of CD4-stained reference signatures allow many of the metrics discussed here, such as signatures, CS, CN and SSM, to be obtained before any single-stain controls are run, providing a useful first screen without spending any reagents.

This is consistent with previous work on panel transfer between spectral instruments. Longhini, Fernández-Maestre [2] designed a 13-marker backbone panel, expandable with up to seven additional fluorochromes, and reported that it maintained its resolution on the Cytek Aurora, Sony ID7000 and BD FACSymphony S6 SE. Seo, Xue [1] implemented a 24-color panel for resolving innate lymphoid cells in mammary tumors on two spectral flow cytometers. Both panels have fewer colors than the 40-color OMIP-069 panel we studied. Fewer fluorochromes limit spectral overlaps which in turn potentially affects resolution. In a 40-color panel, however, it is unavoidable for several fluorochromes to produce measurable changes in similarity and spread, as shown here.

### Traditional spread metrics should be complemented by instrument-independent metrics and multiparametric evaluation

A strength of this study is the integrated use of multiple performance metrics such as SI, CS, CN, SSM, and CRLB analysis, to dissect the sources of panel failure according to the selected instrument. Importantly, no single metric sufficiently predicted performance across instruments, and several commonly used spread metrics proved misleading when applied across platforms with different detector architectures.

For example, while CS values were largely comparable between instruments, CN values were paradoxically lower on the ID7000 than on the Aurora at the CD4 single-color level (26.22 vs. 28.12) and at the OMIP-069-S panel level (46.5 vs. 49.4), despite poorer biological resolution observed on the multicolor panel on the ID7000. This highlights a limitation of CN when used in isolation for cross-instrument comparisons, particularly when single-color control normalized spectra are used.

Similarly, SSM which is the most widely used spread metric in the field, is detector type dependent, and therefore poorly suited to cross-platform comparison. Instead, total cumulative spillover spreading summed across the SSM matrix and the corresponding SQI values together can reliably identify dye pairs likely to fail upon transfer. For example, the total cumulative spillover spreading summed across the SSM matrix was 2.4-fold higher on instrument B than instrument A for the OMIP-069-S panel (7275.14 vs. 3041.17), and the corresponding SQI values differed more than three-fold inversely (1537 vs. 4883), together correctly predicting that this double-positive population would be resolvable on instrument A but not on instrument B. Because SQI incorporates both spread and fluorochrome brightness while remaining largely independent of detector type, it enables meaningful comparison between instruments with fundamentally different detection architectures. Our data demonstrates multiple cases in which similar SSM values masked major differences in SQI, leading to dramatically different gating outcomes. These findings support recent calls to move beyond traditional spillover matrices when designing or transferring high-dimensional panels [21, 29]

Taken together, these results strongly support multiparametric evaluation strategies when assessing panel transferability. Relying solely on multicolor sample performance risks conflating biological variation with technical artifacts, potentially leading to erroneous conclusions. No single metric evaluated here, including SQI as the most instrument-independent tested here, was sufficient on its own; each metric captures a different facet of resolution (brightness, spread, UDS, or spectral similarity), and only their joint interpretation reliably anticipated which markers would fail upon transfer.

### Instrument-dependent biological conclusions: implications for multi-center studies

Perhaps the most consequential finding of this study is that scientific conclusions can become instrument dependent. When comparing healthy donors and GBM patients, only 4 of 12 significantly different populations were shared between instruments. Several instrument-specific findings could be directly traced back to known resolution differences identified in healthy donor comparisons, suggesting that at least some seemingly disease-associated differences were technical rather than biological in origin.

This has important implications for multi-center studies, SRL, and longitudinal projects where instrument upgrades or changes are unavoidable. Without rigorous cross-instrument validation, differences attributed to disease state, treatment response, or biological heterogeneity may instead reflect instrument-specific biases. Similar concerns have been raised in conventional flow cytometry[32, 33], and our data show that these issues persist in spectral flow cytometry, and that resolution, not detectability remains a persistent key factor for flow cytometry.

Although the 0.86 slope is fit from only the populations in our dataset (n≈68, mostly modest effect sizes), it is a reasonable description of the relationship in this dataset which was optimized for the Aurora, but 0.86 cannot be a precise universal "conversion factor" between the two platforms without more data spanning a wider range of true effect sizes.

### Limitations of the study

This study has several limitations that should be acknowledged. First, only two spectral instruments were evaluated, and conclusions may not generalize to other instruments with different optical designs or unmixing algorithms, nor to other units of the same two instrument models, as inter-unit variability was not assessed. Second, OMIP-069 was not re-optimized for the ID7000 by design; while this allowed us to assess true transferability, it does not reflect best practices for deploying a panel on a new instrument, and researchers doing so are encouraged to consult their instrument manufacturer and flow cytometry core facility, as discussed above. For a future comparison, considering an optimized panel on the ID7000 and acquiring it in both instruments will help understand if the different effect size we described in our results are panel-dependent or instrument-dependent. Third, the exclusion of SB436-CD123 altered the panel composition and prevented evaluation of certain populations, such as plasmacytoid dendritic cells and basophils. Each instrument’s proprietary unmixing algorithm and instrument settings were also used for its respective dataset to adhere to each vendor’s specific recommendations. Therefore, differences attributed to optical performance could also reflect differences in unmixing algorithm behavior, which were not independently evaluated in this study.

We acknowledge that small sample sizes (healthy =8, GBM=6) can lead to inflated effect size estimates and reduced reproducibility and we relied on uncorrected p-values when comparing instrument difference in the GBM vs healthy analysis, and the populations reported as significant in that comparison should not be interpreted as validated disease-associated findings. All plots which refer to multicolor samples were made with the same healthy donor in both instruments and although,we believe that this is the fairest way to represent the data, we acknowledge that donor variability was observed in the staining patterns and specific dye combinations may look different between samples.

Finally, while we focused on one OMIP as a case study, other panels with different fluorochrome distributions or biological targets may behave differently, as shown previously[1, 2].

## Conclusions and Recommendations

In summary, our findings demonstrate that transferring a pre-validated OMIP between spectral flow cytometers requires careful assessment and should not be assumed to preserve biological conclusions. Differences in instrument-specific parameters, including optical configuration, detector technology, and unmixing model, have a substantial impact on fluorochrome resolution, brightness, spillover spread, and ultimately the accurate identification of cell populations. These effects were not confined to individual fluorochromes: when we compared healthy donors and GBM patients on both platforms, only 4 of 12 significantly different populations were shared between instruments, and several instrument-specific findings could be directly traced back to resolution issues already identified in single-color and healthy-only comparisons, indicating that some disease-associated differences can be detected depending on the technical specifications of the instrument. While spectral cytometry enables the detection of an expanded number of fluorochromes simultaneously, our results highlight that resolution, rather than detectability, remains the key limiting factor for robust immunophenotyping.

Considering these observations, panel transfer should be accompanied by systematic and quantitative evaluation of instrument performance. This includes the use of bead-based resolution assays and single-stained cellular controls, complemented by quantitative metrics such as SI, SQI, CN, and CRLB analysis. No single metric was sufficient on its own in our hands: SSM and CN, the most commonly used metrics, were each misleading in isolation. SSM values were frequently higher on SONY ID7000 compared to Cytek Aurora, which could be attributed to the difference in bit-resolution of each instrument, and CN was lower on the lower-resolution instrument. SQI proved the most reliable single indicator for cross-instrument comparison, but even SQI required integration with the other metrics to fully anticipate panel performance. Relying solely on the visual appearance of multicolor samples can be misleading, as it may mask subtle but biologically relevant losses in resolution.

Importantly, not all OMIPs are directly transferable across instruments without modification, underscoring the need for thorough instrument characterization prior to biological interpretation. Because instrument-specifics (such as obscuration bars, detector array groupings, or standardization/acquisition modes) are not always evident from specification sheets alone, we recommend that researchers consult directly with the instrument manufacturer and their institution’s flow cytometry SRL before finalizing marker-fluorochrome assignments on a new platform. To facilitate this process, we present a structured framework (Figure 6) that guides users to evaluate and anticipate panel performance across spectral instruments. Together, these findings provide practical guidance to improve reproducibility and reliability in high-dimensional flow cytometry, particularly in collaborative and multi-center research settings.

**Figure 6.**
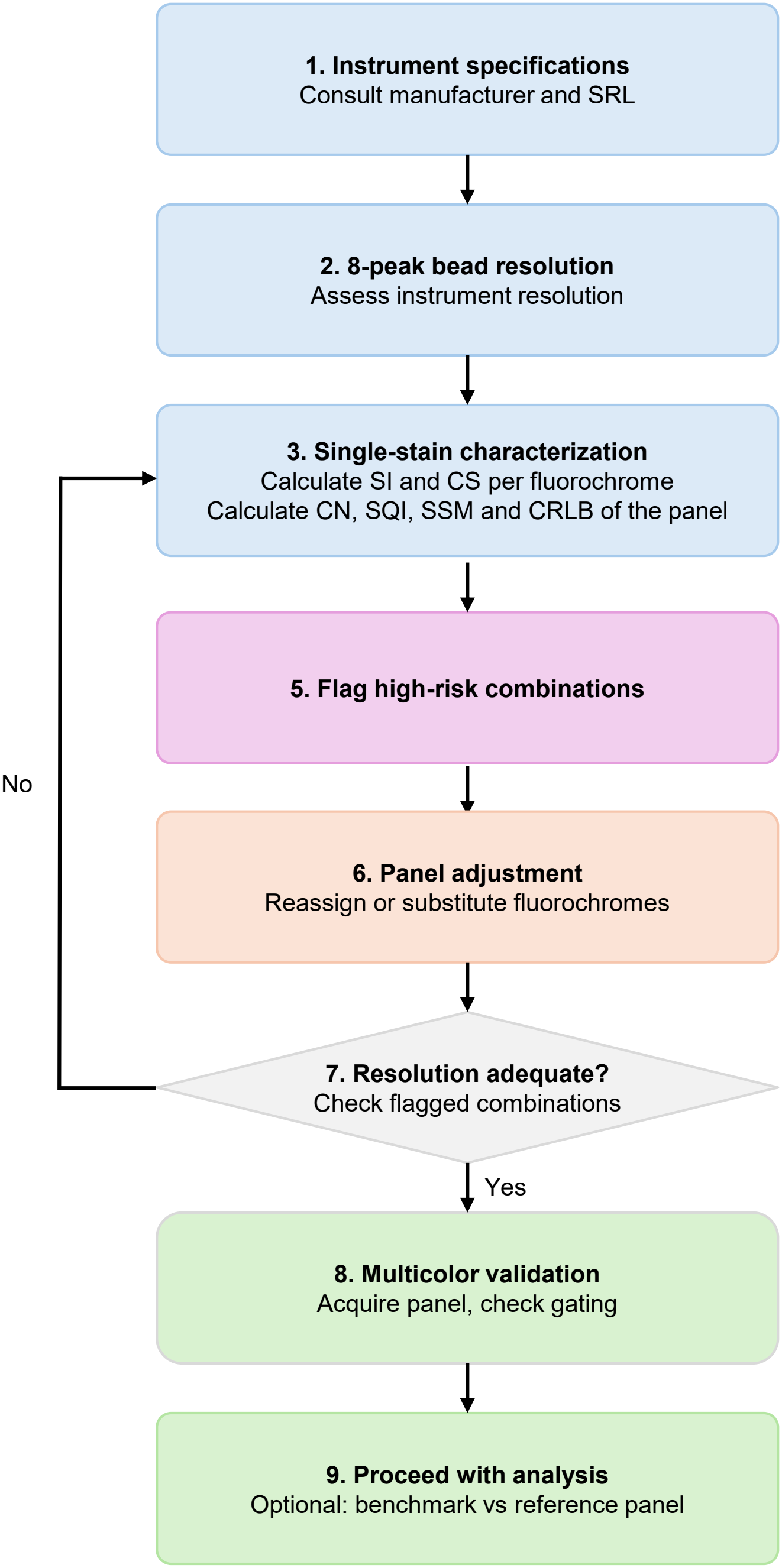
Proposed decision workflow for characterizing and transferring a spectral flow cytometry panel between instruments. Instrument specification (consultation with the manufacturer and institutional flow cytometry SRL) and 8-peak bead resolution assessment establish baseline, panel dependent detector performance. Single-stain characterization (SI and CS) and spread/unmixing assessment (SQI, SSM and CRLB) are then performed per fluorochrome to identify combinations at risk of reduced resolution upon transfer. Flagged high-risk combinations inform panel adjustment (reassignment to non-co-expressed markers or conjugate substitution), followed by multicolor validation of the adjusted panel. If resolution remains inadequate for any flagged marker combination, the panel returns to the adjustment step and single-stain characterization; once resolution is confirmed adequate, analysis proceeds, optionally benchmarked against the original, previously validated reference panel (e.g., an OMIP), whose existing characterization data can itself serve as a comparison point when applicable.

## Data availability statement

All generated data can be findable in figShare (10.6084/m9.figshare.35107489)

## Ethics approval statement and patient consent statement

PBMCs were handled according to national and institutional medical ethical standards regarding the use of human tissue and collected at the Amsterdam UMC, location VU University Medical Center (Amsterdam, The Netherlands) after approval by The Medical Ethics Review Committee of the Amsterdam UMC and written informed consent was given by all patients.

## Acknowledgments

The authors gratefully acknowledge Cytek Biosciences for providing the antibodies and supporting the development of this project. We are particularly thankful to Alberta Paul for sample staining and acquisition on the Cytek Aurora, and for her help with quality control, unmixing verification, and SSM calculations. We also thank Diana L. Bonilla for her help with conceptualization and data visualization, and for the many insightful discussions that shaped our data interpretation. Finally, we are grateful to Maria C. Jamies for conceptualizing the project and for her critical evaluation of the results.

The authors acknowledge the KU Leuven Flow and Mass Cytometry core facility for the use of the SONY ID7000 spectral flow cytometer.

We kindly acknowledge the Microscopy and Cytometry Core Facility (MCCF) of the Amsterdam University Medical Center.

The authors acknowledge the use of Claude AI to curate the R scripts and the proper use of English grammar. No argumentation, conclusions, or discussion has been derived from any AI platform.

Authors acknowledge KU Leuven Flow and Mass Cytometry core facility and Amsterdam UMC, location VUmc Microscopy and Cytometry Core facility which fund this research.

## Legend Supplementary Figures

**Supplementary Figure 1. a.** Instrument A and **b.** instrument B systems. Both instruments are equipped with five spatially separated lasers: 355 nm (ultraviolet; UV), 405 nm (violet), 488 nm (blue), 561 nm (yellow-green), and 640 nm (red) for instrument A, or 637 nm (red) for instrument B. Emission detection ranges from 365–829 nm for instrument A and 360.5–844.7 nm for instrument B. Instrument A uses 64 avalanche photodiodes (APD), distributed across the lasers as follows: 16 (UV, 365–829 nm), 16 (violet, 420–829 nm), 14 (blue, 498–829 nm), 10 (yellow-green, 567–829 nm), and 8 (red, 652–829 nm). Instrument B employs a total of 147 photomultiplier tubes (PMT), allocated as: 35 (UV, 360.5–844.7 nm, with gaps at 390–418.5 nm and 472.5–493.9 nm), 35 (violet, 413.6–844.7 nm, with a gap at 480.2– 493.9 nm), 32 (blue, 493.9–844.7 nm), 26 (yellow-green, 566.1–844.7 nm), and 19 (red, 646.6–844.7 nm). Instrument B additionally uses six optical filters in its UV and violet modules to collect shorter emission wavelengths not otherwise captured by the diffraction grating system. Forward scatter (FSC) and side scatter (SSC) detection are performed using the blue laser on both instruments; instrument A additionally uses the violet laser for enhanced SSC detection.

**Supplementary Figure 2.** Full spectral emission profiles of 8-peak calibration beads acquired on instrument A **(a)** and instrument B **(b)**, shown across all detection channels, with MFI on the x-axis. Each channel’s fluorescence intensity reflects the bead populations emitting within that specific spectral region, illustrating differences in spectral coverage and resolution between the two instruments. For both instruments, detector gains (instrument A) or deck voltages (instrument B) were adjusted so that the right tail of the brightest bead peak approached an MFI of 10⁵ per detector, where achievable, to preserve detector linearity while maximizing signal resolution. Beads were acquired at flow rate equivalent to 30 µL/min on both instruments. This detection profile highlights the capability of each cytometer to resolve multi-peak fluorescence signals across its full spectral detection range.

**Supplementary Figure 3.** Comparison of spectral unmixing resolution for SB436 and BV421 on instrument A (a, c) and instrument B (b, d). **a, b.** Spectral signatures of SB436 and BV421 with their CS shown for instrument A (a) and instrument B (b); spectral overlap between the two fluorochromes was higher on instrument B (0.97) than on instrument A (0.95), consistent with the lower number of detectors in the 400–500 nm region on instrument B compared to instrument A (3 versus 4 detectors; Supplementary Table 1). Unmixed data showing unstained, single stained (SS) SB436-CD4, single stained (SS) BV421-CD4, and a merged file of the SB436-CD4 and BV421-CD4 single stained, for instrument A **(c)** and instrument B **(d)**. CD4-SB436 and CD4-BV421 were stained on compensation beads following a protocol similar to that used for the CD4 antibodies. Instrument B shows markedly higher spread between SB436 and BV421 populations compared to instrument A, reflecting poorer resolution between the two fluorochromes. This increased spread was the basis for excluding the SB436-CD123 fluorochrome-marker combination from the panel, resulting in the modified panel referred to as OMIP-069-S (Supplementary Table 3).

**Supplementary Figure 4.** Normalized spectral signatures of BV605 before (blue) and after (orange) adjustment using the instrument B software. This adjustment was performed to resolve an unmixing error involving BUV563-CCR5, BV421-CCR7, and BV605-IgG (Supplementary Table 6), improving spectral resolution and unmixing accuracy for these fluorochrome-marker combinations.

**Supplementary Figure 5. a.** Instrument A and **b.** instrument B. Gating strategy shown for the same healthy sample, acquired on both instruments. The gating strategy described in OMIP-069 [15] was used to identify the main cellular subsets, with the following adaptations. ILCs were identified as CD3−CD19−CD20−HLA-DR−CD16−CD56−CD127+ and subsetted based on CD2 and CD4 expression. Due to the absence of Super Bright 436–CD123 in the panel used in this study (OMIP-069-S), pDC cells and basophils could not be identified. Samples were randomly subsampled to 125,000 live CD45+ cells for analysis. Different arcsinh transformation cofactors were applied per instrument for optimal data visualization (Supplementary Table 7).

**Supplementary Figure 6.** Comparison of γδ T cell resolution between Instrument A and Instrument B, shown by backgating on the CD3 (BV510) versus TCRγδ (PerCP-eFluor 710) plot from a representative healthy donor sample. Reduced resolution of TCRγδ on Instrument B leads to underrepresentation of the TCRγδ⁺ population relative to Instrument A.

**Supplementary Figure 7. a.** Stain index calculated from single-stained control data for each of the antibody-based OMIP-069-S fluorochromes, acquired on instrument A (orange) and instrument B (blue). **b.** Cosine similarity matrices between all antibody-based pairwise fluorochrome combinations from OMIP-069-S single-stained controls, for instrument A (top; condition number CN=49.4) and instrument B (bottom; CN=46.5). **c.** SQI matrices for the same fluorochrome pairs and instruments as in b. Boxed regions on the instrument B matrix (bottom) highlight dye-pair combinations with SQI values above 4000 that are not present at comparable values on instrument A, indicating a predicted loss of resolution upon panel transfer. **d.** Variance-covariance matrices for the same fluorochrome pairs and instruments as in b and c.

**Supplementary Figure 8.** Densitity plots of CD45⁺ PBMCs showing BV750-CXCR5 (x-axis) plotted against six representative fluorochrome-marker combinations (y-axis): BUV805-CD8, BV421-CCR7, BV510-CD3, BV650-CD28, cFluor YG584-CD4, and PerCP-CD45, acquired on Instrument A (left) and Instrument B (right). Axes are shown on the same scale for each pair to allow direct visual comparison of population spread between instruments. The SSM for each combination is indicated in the top right corner of each plot. Across all six combinations, SSM values are consistently higher on Instrument B, though none reach values considered high.

**Supplementary Figure 9,** Densitity plots comparing fluorescence resolution in single color control samples (top) versus the same multicolor PBMC sample (bottom) for four fluorochrome-marker combinations affected by reduced resolution on Instrument B, all gated on singlets: **(a)** CD27 APC-H7, **(b)** CD56 BUV737, **(c)** CD2 PerCP-Cy5.5, and **(d)** CD127 APC-R700, acquired on Instrument A (left) and Instrument B (right). In single-color controls, each marker is well resolved into distinct positive and negative populations on both instruments. In the multicolor context, however, resolution is reduced most notably on Instrument B due to increased spread from neighboring fluorochromes in the panel.

**Supplementary Figure 10.** Comparison of CD19 (Spark NIR 685) and CD20 (Pacific Orange) resolution between Instrument A and Instrument B, shown on the same plot scale for visual comparison. For each instrument, the CD19 versus CD20 dot plot (gated on CD3⁻ cells) is shown alongside the corresponding single-color control for each dye, with associated stain index (SI) and cumulative spillover (sum SSM) values. On Instrument A, CD20 shows a well-resolved single-color control (SI = 12.6) and low cumulative spillover from the Pacific Orange channel (sum SSM = 145), consistent with clear separation of CD19⁺CD20⁺ and CD19⁻CD20⁻ populations. On Instrument B, CD20 shows a markedly lower stain index (SI = 4.6) and substantially higher cumulative spillover from the Pacific Orange channel (sum SSM = 767), consistent with the reduced resolution of CD19⁺CD20⁺ B cells observed in the corresponding multicolor plot. CD19 (Spark NIR 685) resolution is comparatively preserved between instruments (SI = 3.7 on Instrument A, 4.1 on Instrument B; sum SSM = 125 and 150, respectively).

**Supplementary Figure 11.** Backgating analysis of the CD127⁻CD4⁻ (ILC CD4⁻) double-negative population onto each upstream gate in the lineage-negative gating hierarchy, for concatenated healthy donor samples on Instrument A (top) and Instrument B (bottom). At each step, the population defining that gate is shown in blue and the ILC CD4⁻ population is overlaid in orange, allowing visualization of where in the hierarchy ILC CD4⁻ events originate. On Instrument B, reduced resolution of CD20 Pacific Orange and CD56 BUV737 leads to increased contamination of the CD19⁻CD56⁻ double-negative gate with unresolved B cells and NK cells, which propagates downstream and results in a smaller, less well-defined ILC CD4⁻ population (7.3% vs. 17.2% on Instrument A).

**Supplementary Figure 12.** Sequential gating strategy for dendritic cells, from CD3⁻TCRγδ⁻ through CD3⁻CD56⁻CD19⁻, Lineage⁻HLA-DR⁺ (Lin-DR⁻), CD11c⁺CD16⁻, and final resolution into CD1c⁺ and CD141⁺ subsets, shown for Instrument A (top) and Instrument B (bottom) on concatenated healthy donor samples. CD11c eFluor 450 shows a brighter positive signal on Instrument A, resulting in better separation of the CD11c⁺CD16⁻ population between instruments. Downstream, this with reduced upstream resolution of CD19 and CD56 contributes to a shift in the CD1c/CD141 subset percentages on Instrument B, notably a reduced proportion of CD1c⁻CD141⁺ dendritic cells.

**Supplementary Figure 13.** Resolution of 8-peak reference bead populations across detection channels corresponding to the fluorochromes identified as drivers of instrument-dependent population bias in Figure 1 (BUV496, BUV737, BUV805, BV421, eFluor450, BV510, Pacific Orange, BV750, BB515, Spark Blue 550, PerCP-Cy5.5, PerCP-eFluor710, PE-Alexa Fluor 700, APC-R700, and APC-H7). Histograms show bead peak separation in the corresponding detector channel on Instrument A (top) and Instrument B (bottom), with fluorochromes color-coded by emission range (violet, blue, green and red). Reduced peak separation indicates lower resolution in that channel. Full bead data across all detector channels for both instruments are provided in Supplementary Figure 2.

**Supplementary Figure 14. a)** Overlay of the normalized emission spectra of the CD4 fluorochromes acquired on both instruments. **b)** Overlay of the interpolated emission spectra of the same CD4 fluorochromes from both instruments. Interpolation was performed to enable direct comparison between instruments with different spectral channel configurations.

## Legend Supplementary Tables

**Supplementary Table 1: Optical configuration of instruments A and B.** Laser lines, laser power, and detector specifications for instrument A (left) and instrument B (right). Instrument A is equipped with five lasers (355, 405, 488, 561, and 640 nm) and 64 APDs, distributed as 16 (UV), 16 (V), 14 (B), 10 (YG), and 8 (R) channels, capturing emission wavelengths from 365–829 nm. Instrument B is equipped with five lasers (355, 405, 488, 561, and 637 nm) and 147 PMTs, distributed as 35 (UV), 35 (V), 32 (B), 26 (YG), and 19 (R) channels, capturing emission wavelengths from 360.5–844.7 nm with a resolution of approximately 10 nm; six additional optical filters are used in the UV and V modules to collect shorter emission wavelengths. For each detector, the laser wavelength, laser power, detector name, center wavelength, and bandwidth are listed.

**Supplementary Table 2: Fluorochrome-conjugated anti-human CD4 antibodies used in this study, ordered by approximate emission wavelength and laser excitation.** List of the 33 fluorochrome-conjugated anti-human CD4 antibodies used to stain PBMCs and compensation beads following the staining protocol described in OMIP-069 [15]. Antibodies are listed according to their approximate emission wavelength and corresponding laser excitation line.

**Supplementary Table 3: OMIP-069-S fluorochrome-marker combination ordered by approximate emission wavelength and laser excitation.** 38 fluorochrome-conjugated anti-human antibodies used to stain PBMCs and compensation beads following the staining protocol described in OMIP-069 [15]. Antibodies are listed according to their approximate emission wavelength and corresponding laser excitation line.

**Supplementary Table 4:** Recording stopping criteria for reference controls and multicolor samples on instrument A and B. Acquisition stopping criteria used for reference controls, unstained and multicolor samples on instrument A and instrument B. For each sample, the table lists the sample type, the marker and fluorochrome, and the target gate to which the stopping criterion was applied.

**Supplementary Table 5: Compensation matrix applied to instrument A unmixed data.** Compensation matrix applied to resolve unmixing inaccuracies in instrument A unmixed data. Rows represent fluorochromes and columns represent virtual detectors, with each matrix value indicating the percentage of spillover compensation applied between the corresponding fluorochrome and detector.

**Supplementary Table 6: Original and adjusted unmixing matrices applied to instrument B raw data.** Comparison of the original and adjusted unmixing matrices on instrument B. Adjustments to the BV605 spectral signature were made using the ID7000 software to resolve an unmixing error involving these three fluorochrome-marker combinations (BUV563-CCR5, BV421-CCR7, and BV605-IgG).

**Supplementary Table 7: Arcsinh transformation cofactors and scaling parameters used per marker and dataset.** Arcsinh transformation parameters applied to each marker across datasets. For each parameter, the table lists the primary and secondary feature names, scaling type, cofactor used, and the minimum and maximum values applied during transformation. Different cofactors were selected per marker and per instrument dataset to optimize visualization of each dataset.

**Supplementary Table 8: SSM of the OMIP-069 panel on Instrument A.** Spectral spillover matrices for the OMIP-069 panel, calculated from single-stained controls acquired on Instrument A. Rows indicate the reference fluorochrome; columns indicate the detection channel into which spillover was measured. Values represent the percentage spillover of each reference fluorochrome into each channel, scaled from low (white) to high (red) spread. Row and column sums are provided at the right and bottom of each table, respectively, with the overall sum in the bottom-right cell reflecting total cumulative spillover across the panel for that instrument.

**Supplementary Table 9: SSM of the OMIP-069 panel on Instrument B.** Spectral spillover matrices for the OMIP-069 panel, calculated from single-stained controls acquired on Instrument B. Rows indicate the reference fluorochrome; columns indicate the detection channel into which spillover was measured. Values represent the percentage spillover of each reference fluorochrome into each channel, scaled from low (white) to high (red) spread. Row and column sums are provided at the right and bottom of each table, respectively, with the overall sum in the bottom-right cell reflecting total cumulative spillover across the panel for that instrument.

**Supplementary Table 10: Cosine similarity between instrument A and instrument B interpolated emission spectra, per excitation laser and full spectrum, for all 33 fluorochromes evaluated.** For each fluorochrome, CS was calculated between the interpolated, background-corrected emission intensity vectors of instrument A and instrument B, separately for each excitation laser (UV, V, B, YG and R) and for the concatenated vector across all five lasers (FULL_SPECTRUM). Values range from 0 (no similarity) to 1 (identical spectral shape).

**Supplementary Table 11: SSM of the CD4 single stained on Instrument A.** Spectral spillover matrices calculated from single-stained of CD4 acquired on Instrument A. Rows indicate the reference fluorochrome; columns indicate the detection channel into which spillover was measured. Values represent the percentage spillover of each reference fluorochrome into each channel, scaled from low (white) to high (red) spread. Row and column sums are provided at the right and bottom of each table, respectively, with the overall sum in the bottom-right cell reflecting total cumulative spillover across the panel for that instrument.

**Supplementary Table 12: SSM of the CD4 single stained on Instrument B.** Spectral spillover matrices calculated from single-stained of CD4 acquired on Instrument B. Rows indicate the reference fluorochrome; columns indicate the detection channel into which spillover was measured. Values represent the percentage spillover of each reference fluorochrome into each channel, scaled from low (white) to high (red) spread. Row and column sums are provided at the right and bottom of each table, respectively, with the overall sum in the bottom-right cell reflecting total cumulative spillover across the panel for that instrument.

**Supplementary Table 13: SQI of the CD4 single stained on Instrument A**. Spread quantification index matrix of all pairwise fluorochrome combinations from CD4 single-stained bead controls on instrument A, quantifying pairwise resolution between dyes independently of detector sensitivity and dynamic range.

**Supplementary Table 14: SQI of OMIP-069-S single stained on Instrument A**. Spread quantification index matrix of all antibody-based pairwise fluorochrome combinations from OMIP-069-S single-stained controls on instrument A, quantifying pairwise resolution between dyes independently of detector sensitivity and dynamic range.

**Supplementary Table 15: SQI of the CD4 single stained on Instrument B.** Spread quantification index matrix of all pairwise fluorochrome combinations from CD4 single-stained bead controls on instrument B, quantifying pairwise resolution between dyes independently of detector sensitivity and dynamic range.

**Supplementary Table 16: SQI of OMIP-069-S single stained on Instrument B. Spread** quantification index matrix of all antibody-based pairwise fluorochrome combinations from OMIP-069-S single-stained controls on instrument B, quantifying pairwise resolution between dyes independently of detector sensitivity and dynamic range.

