## supplementary material for "Instrument-dependent resolution limits the transferability of high-parameter spectral flow cytometry panels and can be predicted by instrument characterization"

### Supplementary Figure 1: Optical configurations of instrument A and instrument B spectral flow cytometers

a.

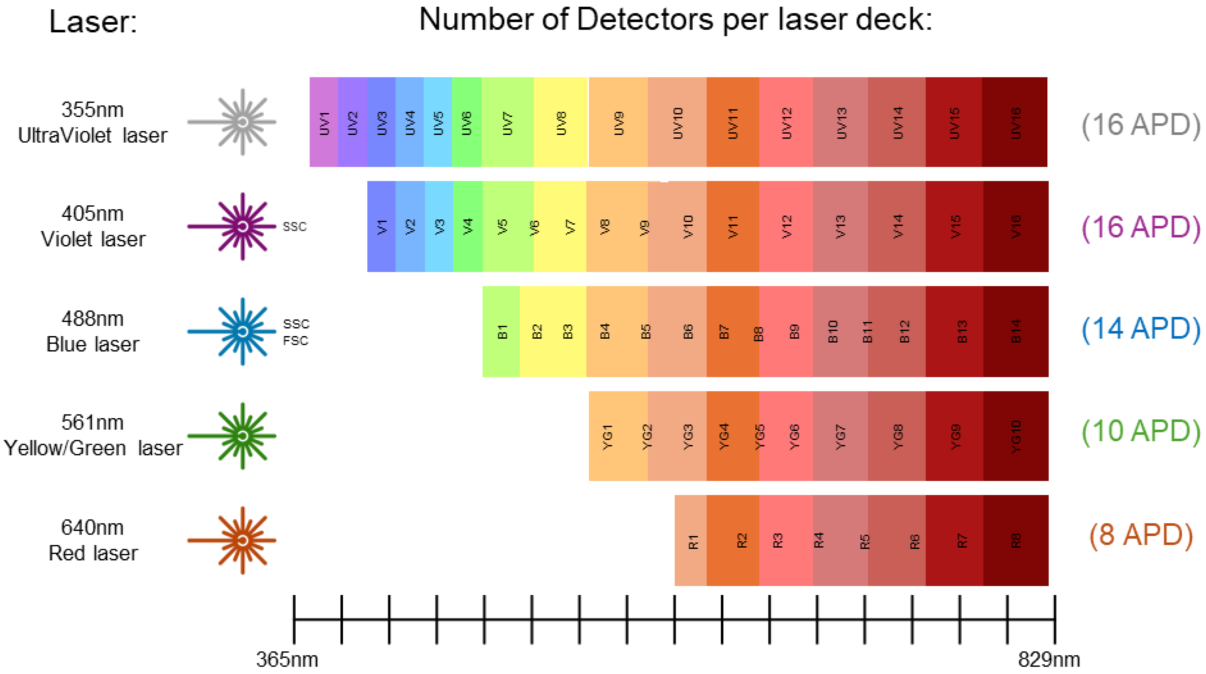

b.

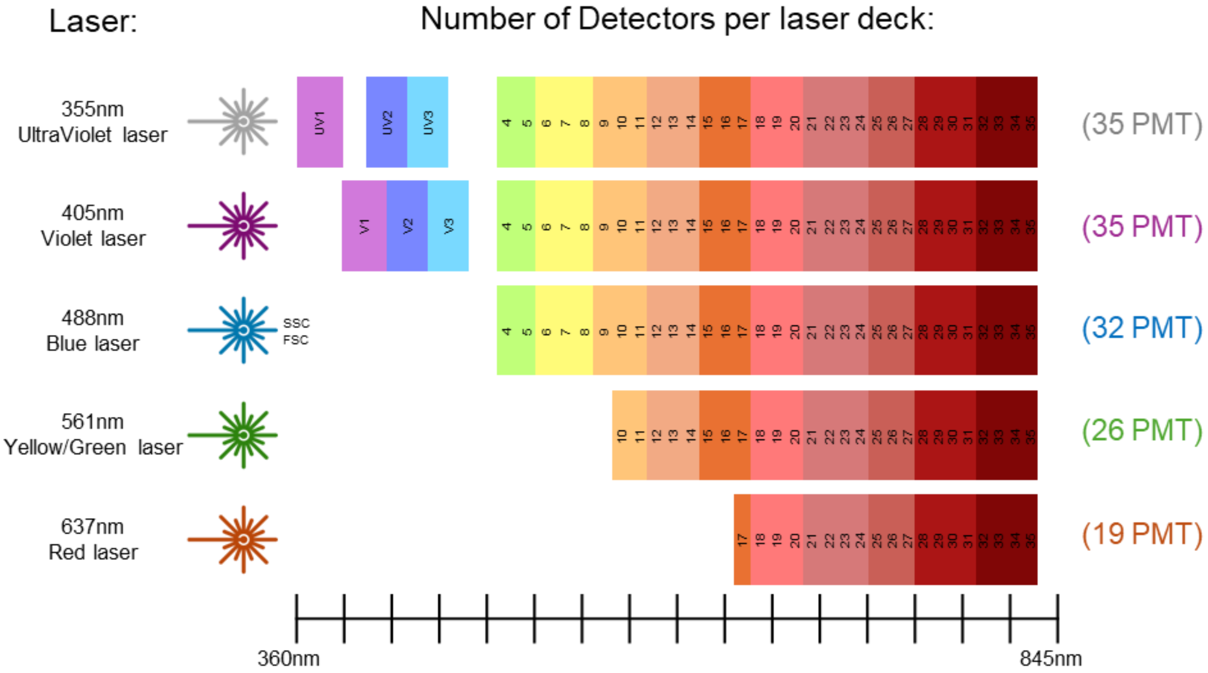

### Supplementary Figure 2: Full spectral detection of 8-peak calibration beads on Instrument A and instrument B spectral flow cytometers

a.

Instrument A

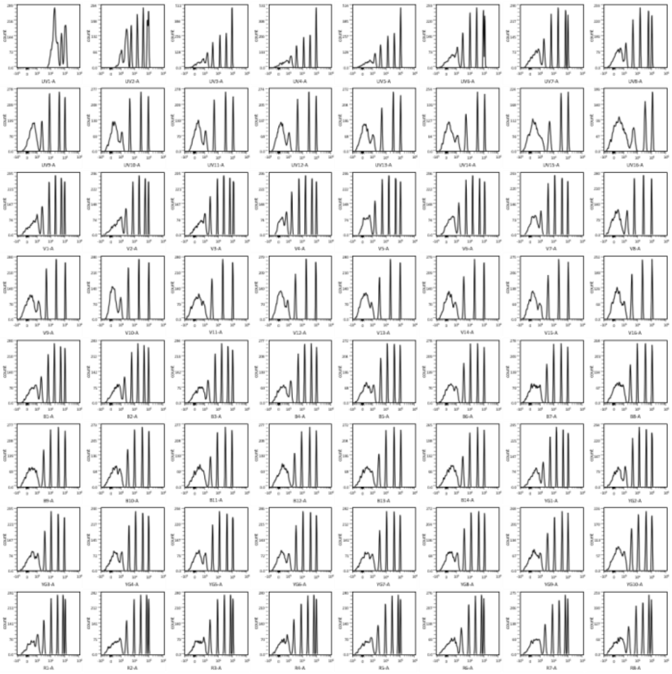

b.

Instrument B

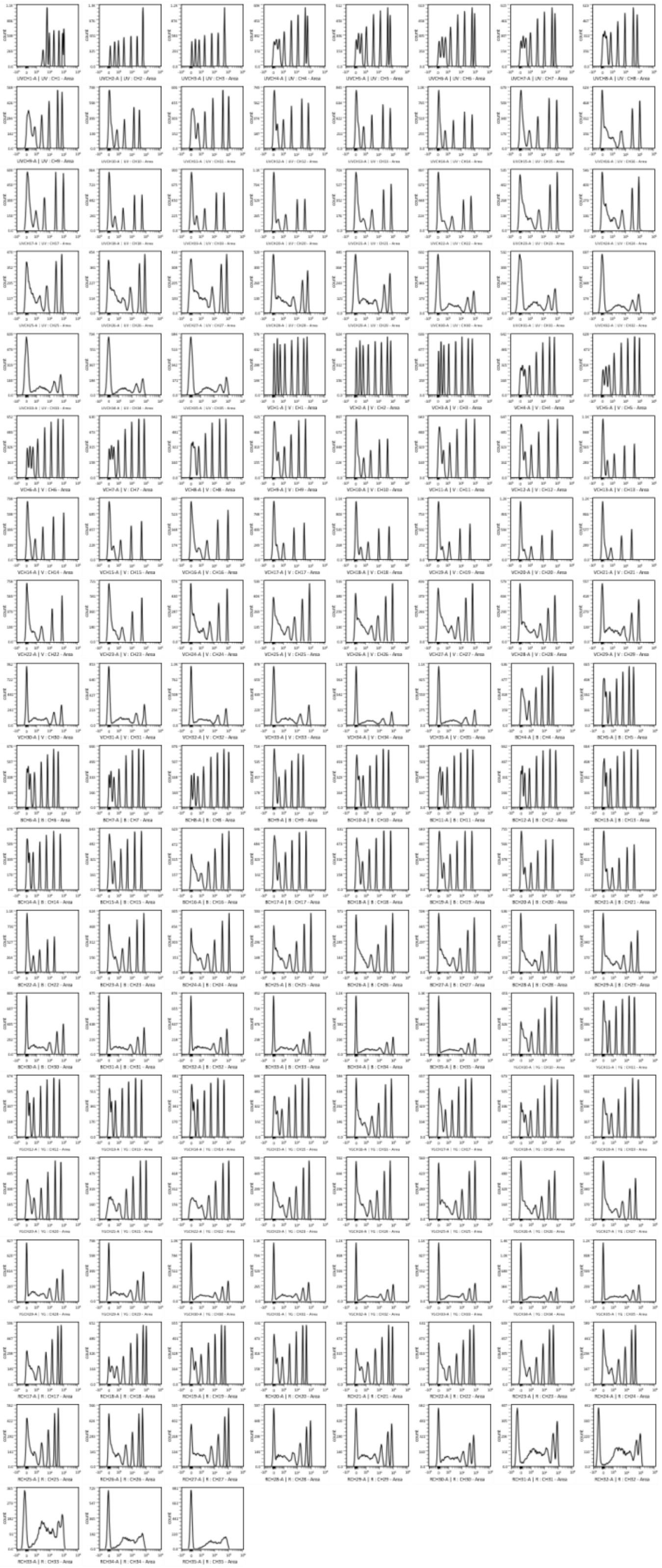

### Supplementary Figure 3: Resolution of SB436 and BV421 after unmixing in instrument A and instrument B spectral flow cytometers

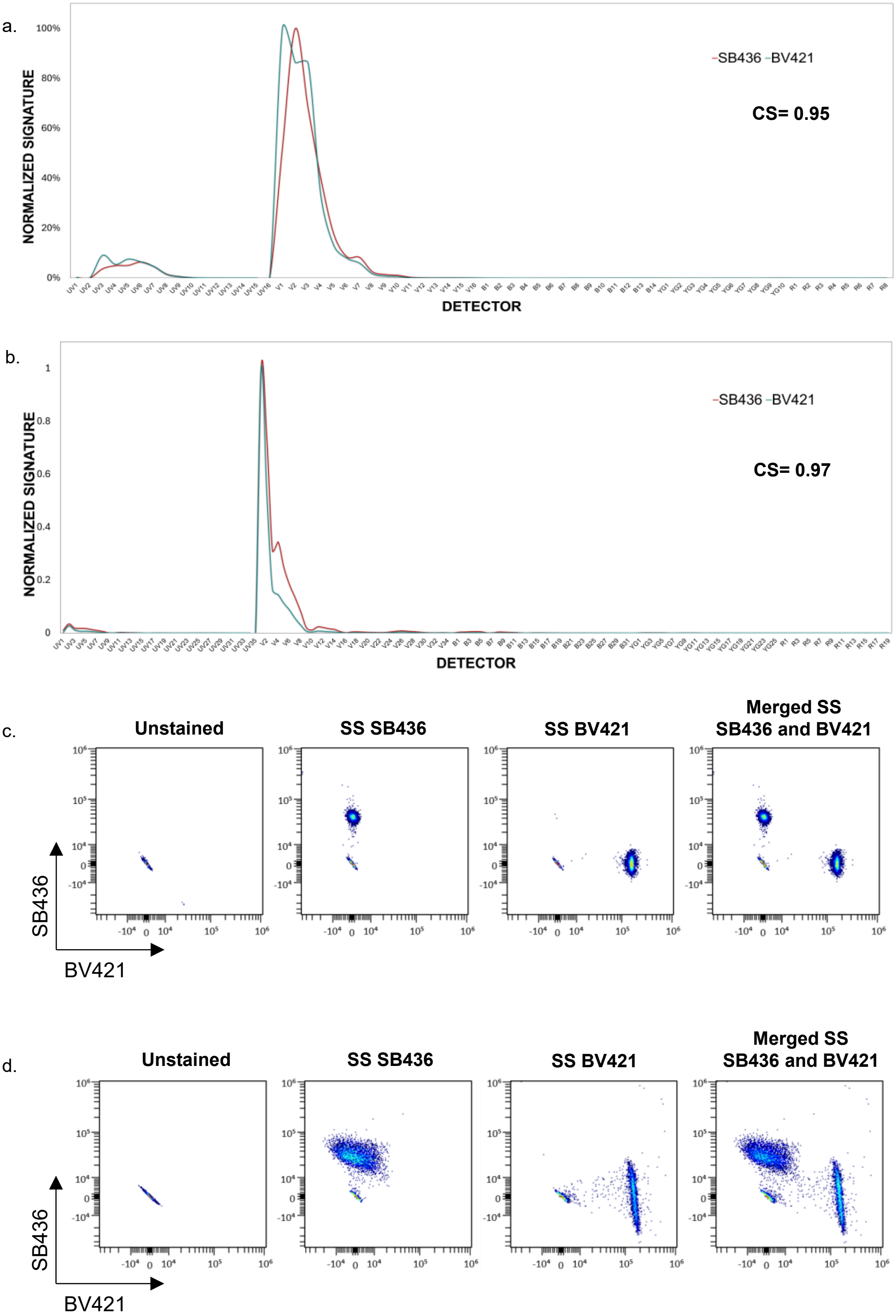

### Supplementary Figure 4: Adjustment of the BV605 spectral signature resolves unmixing errors on instrument B

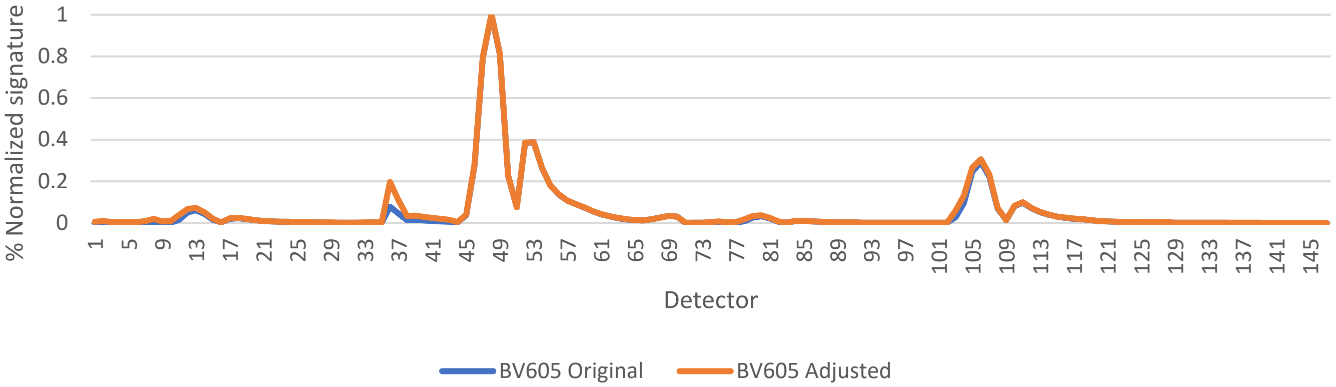

### Supplementary Figure 5: Manual gating strategy used to identify the main cellular subsets on instrument A and instrument B

a.

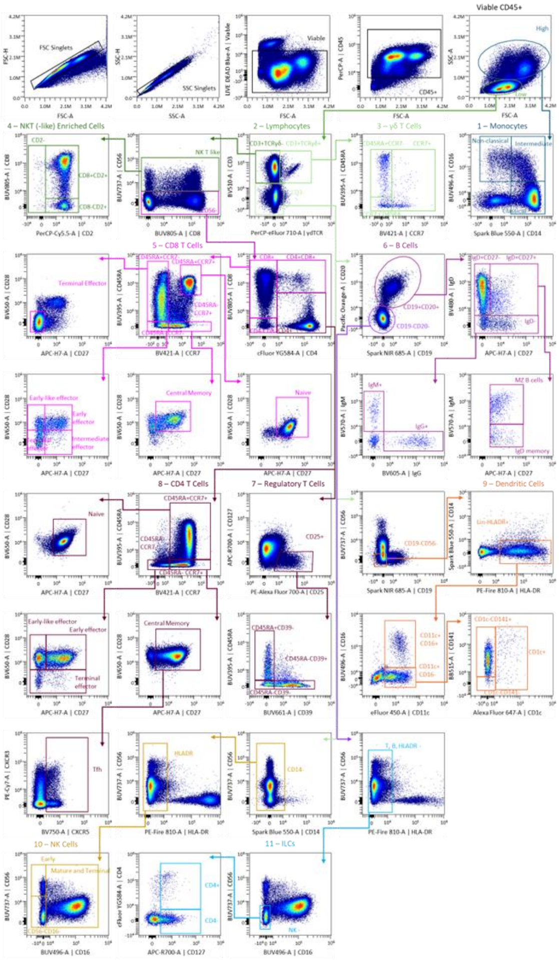

b.

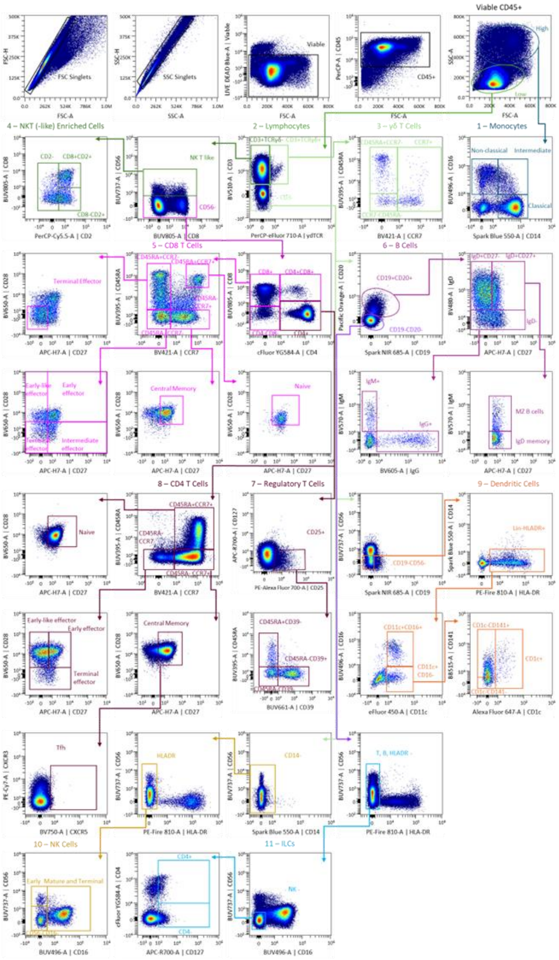

### Supplementary Figure 6: Instrument-dependent resolution of γδ T cells

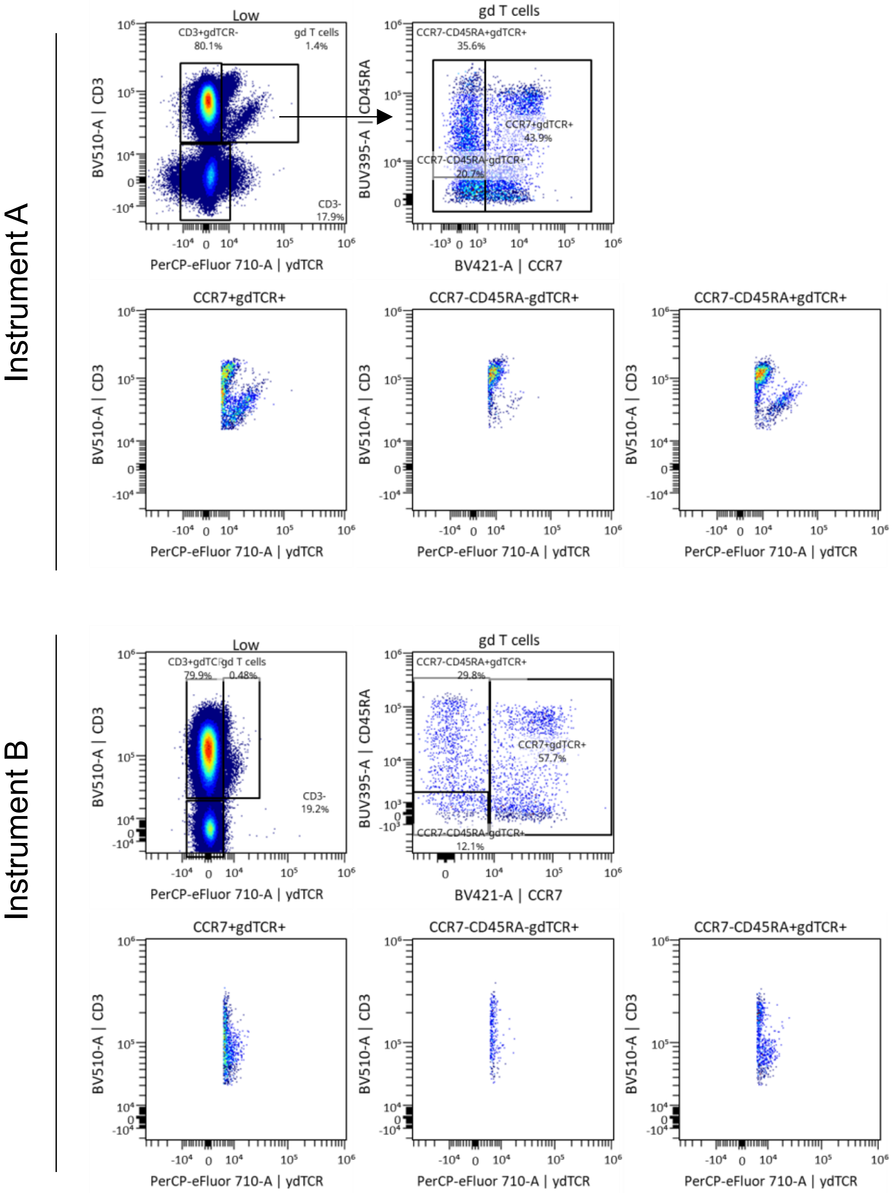

### Supplementary Figure 7: Resolution and spread metrics for the OMIP-069-S panel on instrument A and instrument B

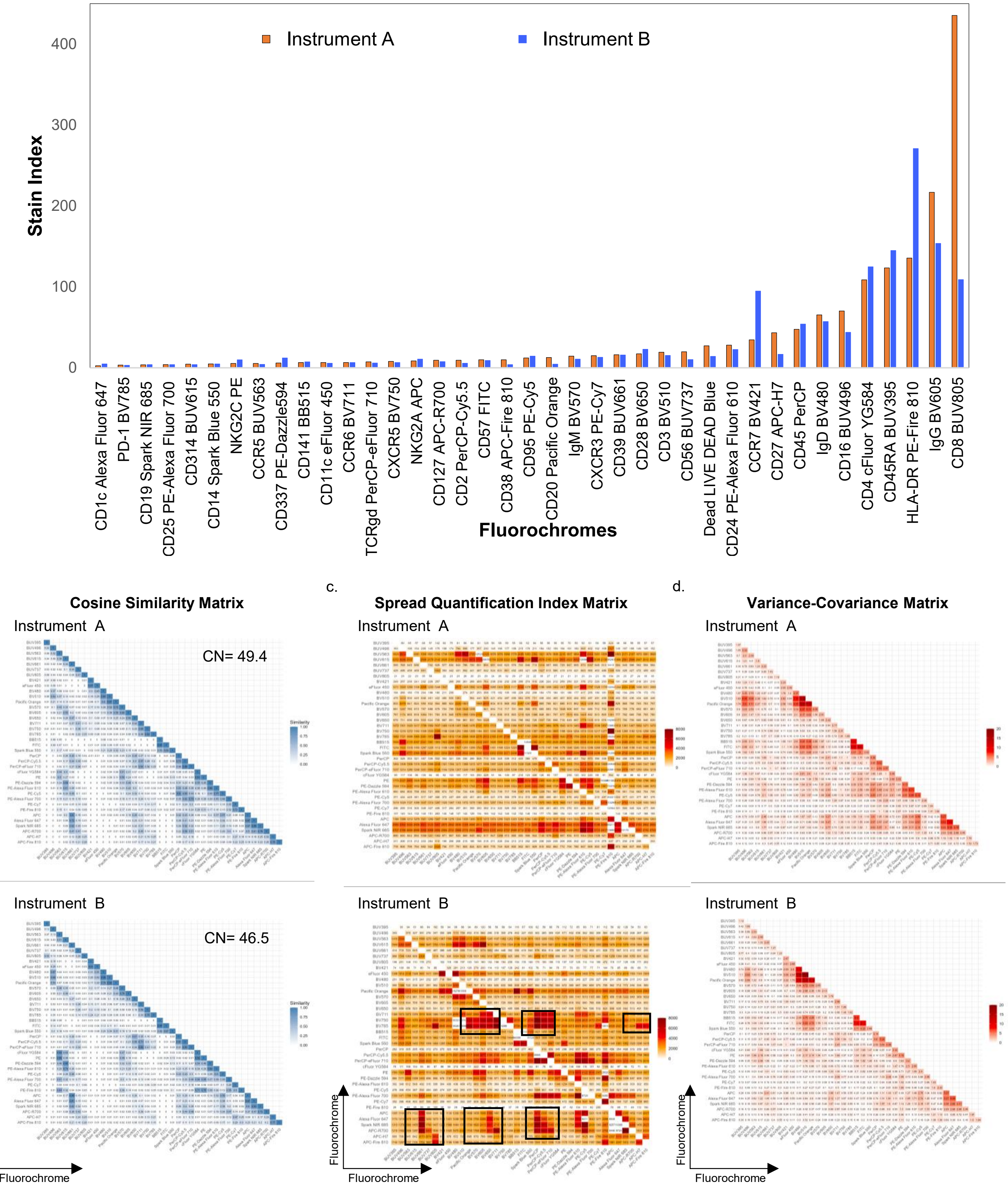

### Supplementary Figure 8: Pairwise spread of BV750 against other fluorochromes on instruments A and B

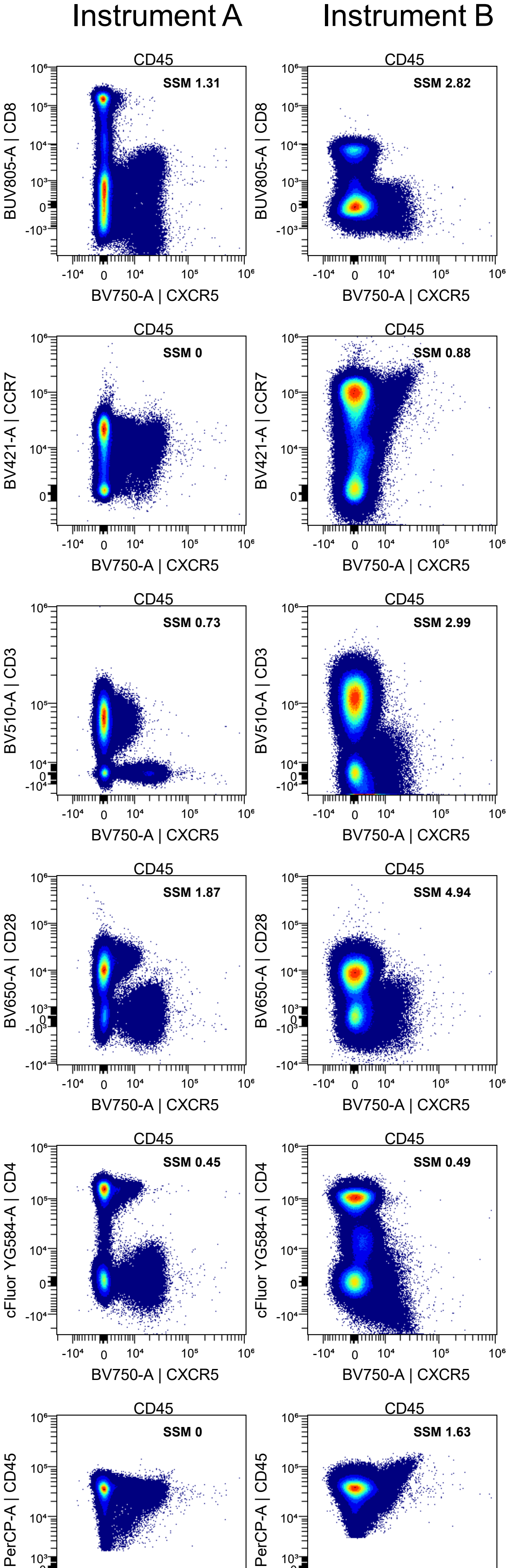

### Supplementary Figure 9: Resolution of CD27 APC-H7, CD56 BUV737, CD2 PerCP-Cy5.5, and CD127 APC-R700 in single color versus multicolor samples on instruments A and B.

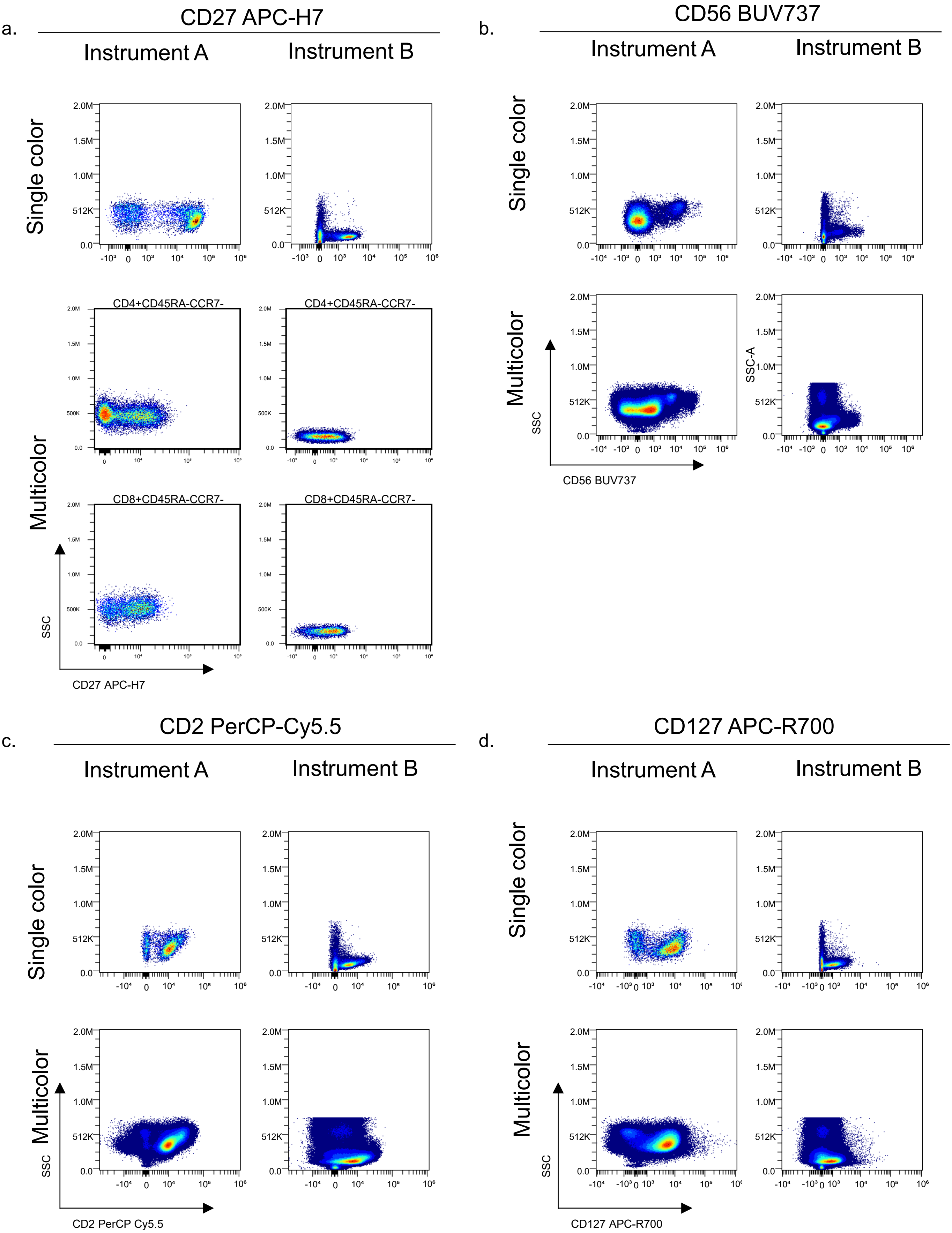

### Supplementary Figure 10: Effect of CD19 (Spark NIR 685) and CD20 (Pacific Orange) resolution on B cell population identification.

**Single color controls**

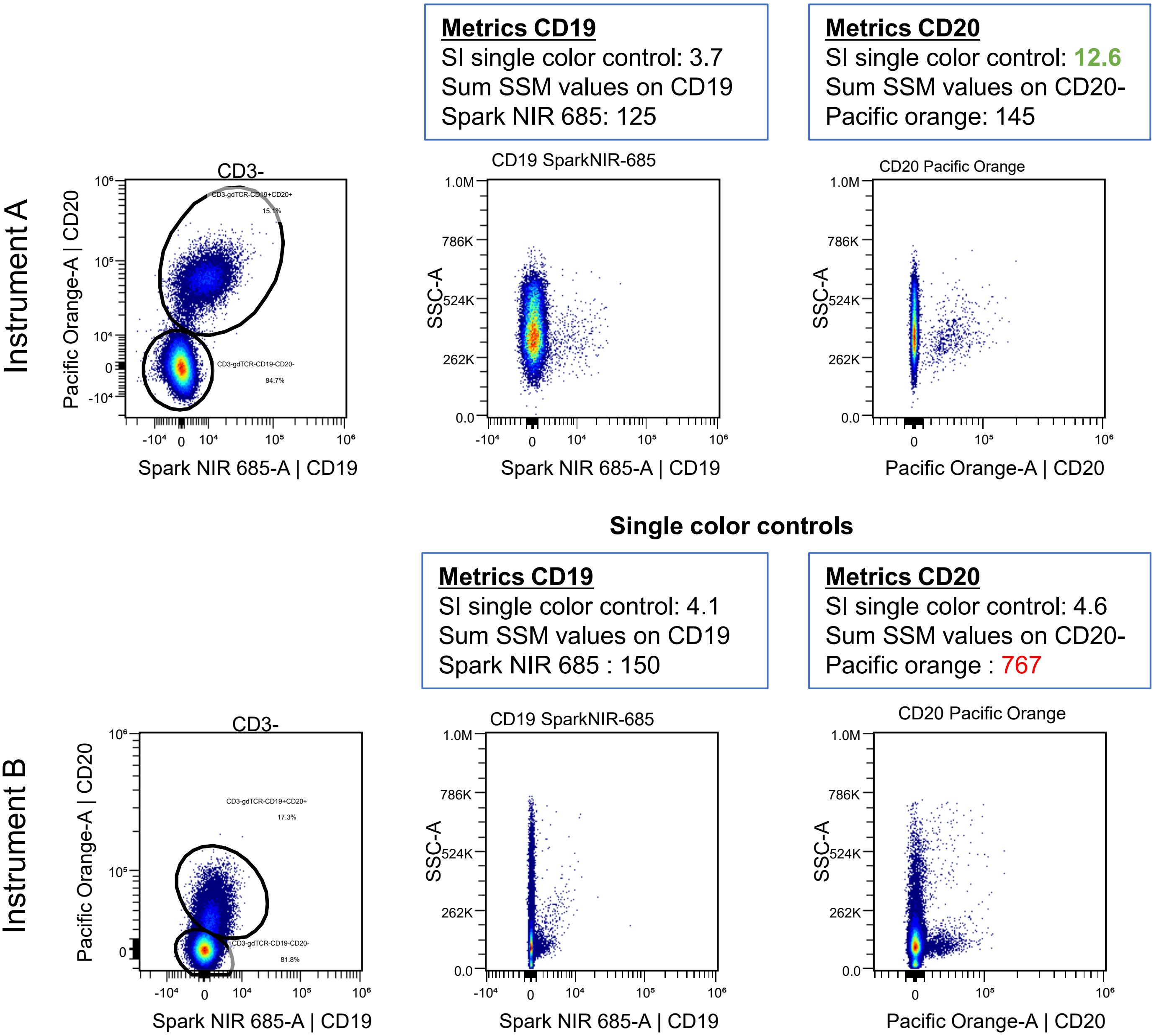

### Supplementary Figure 11: Backgating of the $CD127^{-}CD4^{-}$ double-negative ILC population reveals contamination from unresolved CD20 Pacific Orange and CD56 BUV737 gates

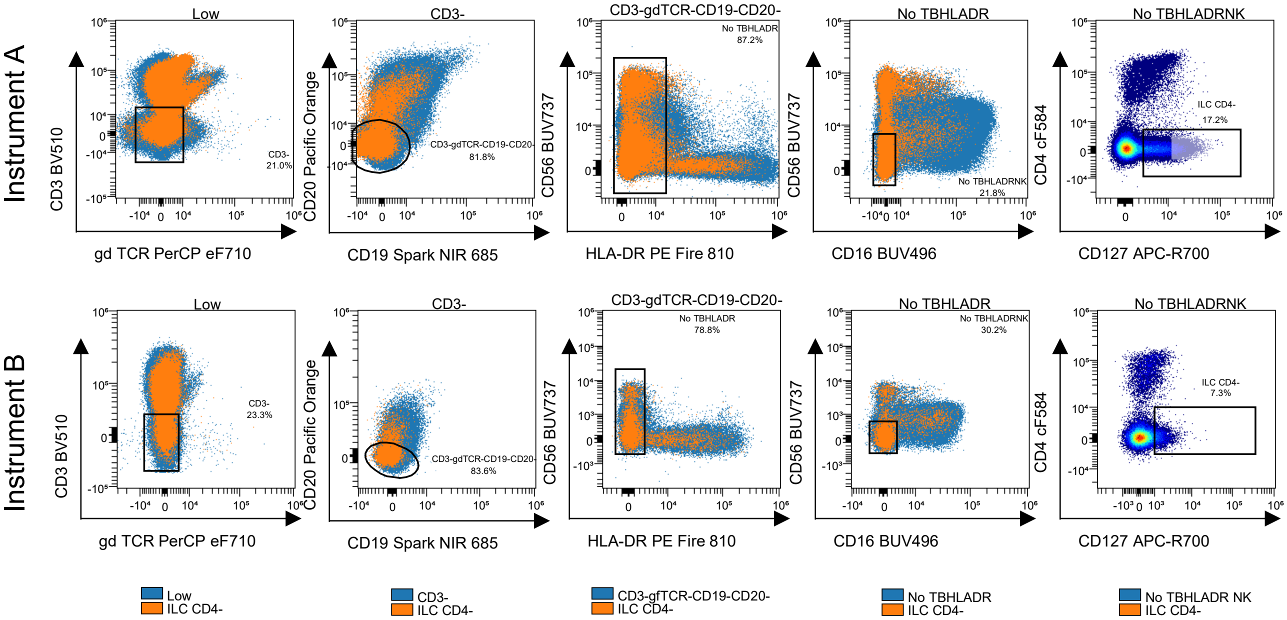

### Supplementary Figure 12: Sequential gating strategy for dendritic cells from the lineage$^{-}$HLA-DR$^{+}$ gate reveals reduced CD11c eFluor 450 intensity and CD1c/CD141 resolution on instrument B

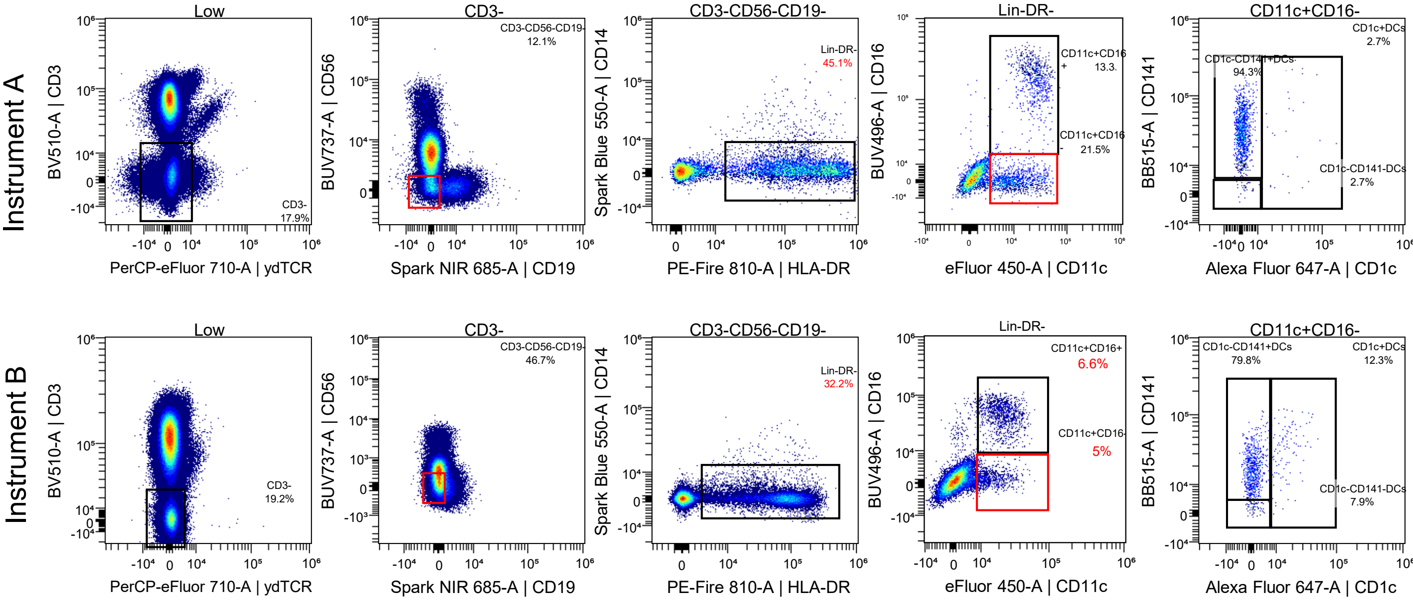

### Supplementary Figure 13: Resolution of 8-peak bead populations in detection channels corresponding to fluorochromes associated with discordant immune populations, on Instrument A and Instrument B.

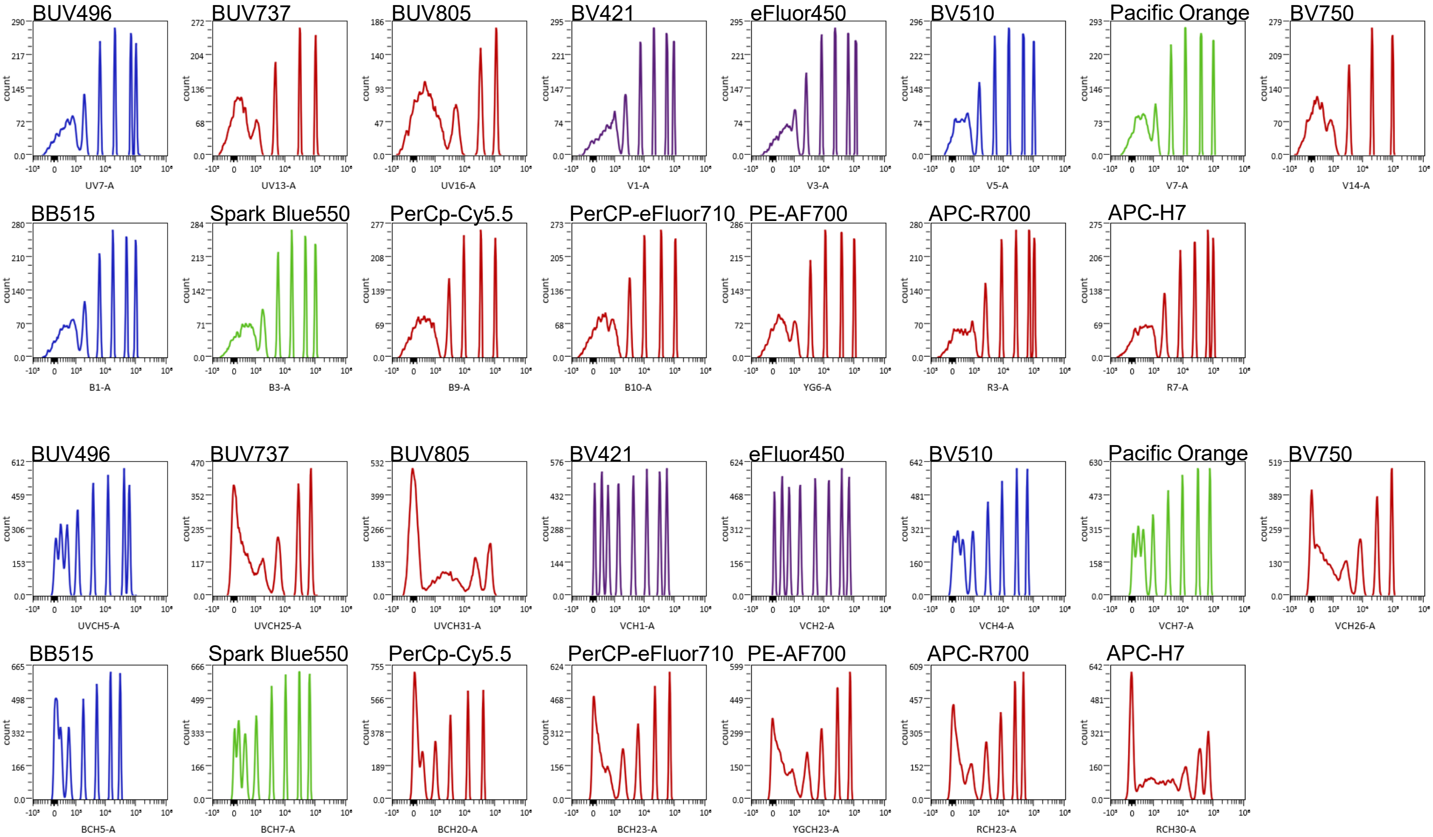

### Supplementary Figure 14: Fluorochrome spectra comparison of the CD4 antibodies

a.

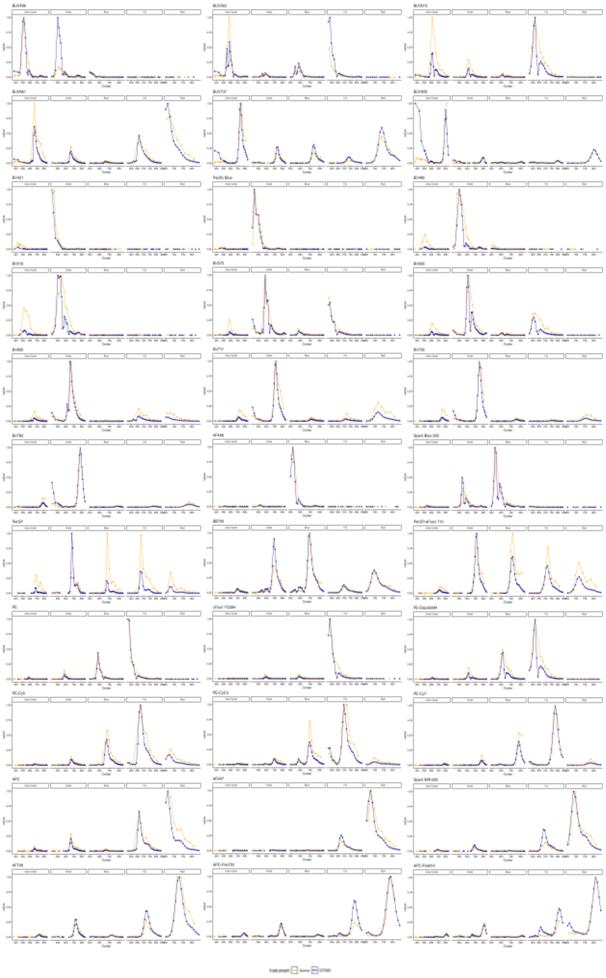

b.

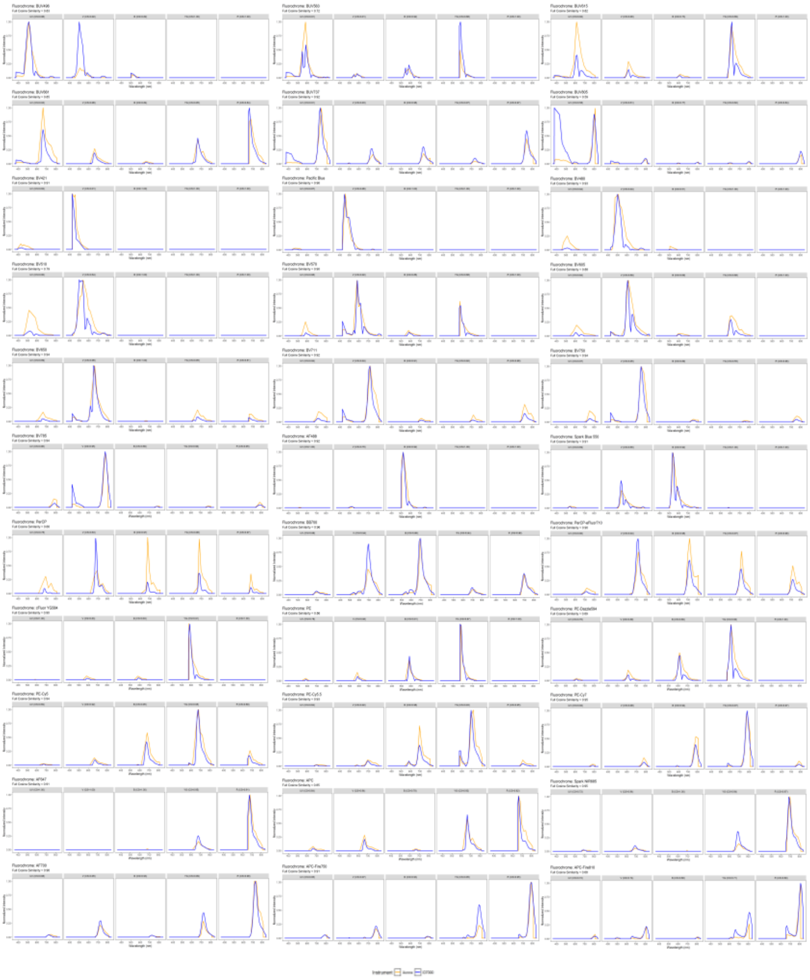

| Instrument A | | | | | |
|---|---|---|---|---|---|
| **Laser** | **Laser wavelenght (nm)** | **Laser power (mW)** | **Detector name** | **Center wavelenght (nm)** | **Bandwith (nm)** |
| Ultraviolet | 355 | 20 | UV1 | 372.5 | 15 |
| | | | UV2 | 387.5 | 15 |
| | | | UV3 | 427.5 | 15 |
| | | | UV4 | 443 | 15 |
| | | | UV5 | 458 | 15 |
| | | | UV6 | 473 | 15 |
| | | | UV7 | 514 | 28 |
| | | | UV8 | 542 | 28 |
| | | | UV9 | 581.5 | 31 |
| | | | UV10 | 612.5 | 31 |
| | | | UV11 | 664 | 27 |
| | | | UV12 | 691.5 | 28 |
| | | | UV13 | 720 | 29 |
| | | | UV14 | 749.5 | 30 |
| | | | UV15 | 779.5 | 30 |
| | | | UV16 | 811.5 | 34 |
| Violet | 405 | 100 | V1 | 427.5 | 15 |
| | | | V2 | 443 | 15 |
| | | | V3 | 458 | 15 |
| | | | V4 | 473 | 15 |
| | | | V5 | 508 | 20 |
| | | | V6 | 524.5 | 17 |
| | | | V7 | 541.5 | 17 |
| | | | V8 | 580.5 | 19 |
| | | | V9 | 598 | 20 |
| | | | V10 | 615 | 20 |
| | | | V11 | 664 | 27 |
| | | | V12 | 691.5 | 28 |
| | | | V13 | 720 | 29 |
| | | | V14 | 749.5 | 30 |
| | | | V15 | 779.5 | 30 |
| | | | V16 | 811.5 | 34 |
| Blue | 488 | 50 | B1 | 508 | 20 |
| | | | B2 | 524.5 | 17 |
| | | | B3 | 541.5 | 17 |
| | | | B4 | 580.5 | 19 |
| | | | B5 | 598 | 20 |
| | | | B6 | 615 | 20 |
| | | | B7 | 661 | 17 |
| | | | B8 | 679 | 18 |
| | | | B9 | 697 | 19 |
| | | | B10 | 717 | 20 |
| | | | B11 | 738 | 21 |
| | | | B12 | 760 | 23 |
| | | | B13 | 783 | 23 |
| | | | B14 | 811.5 | 34 |
| Yellow green | 561 | 50 | YG1 | 577 | 20 |
| | | | YG2 | 598 | 20 |
| | | | YG3 | 615 | 20 |
| | | | YG4 | 661 | 17 |
| | | | YG5 | 679 | 18 |
| | | | YG6 | 697 | 19 |
| | | | YG7 | 720 | 29 |
| | | | YG8 | 749.5 | 30 |
| | | | YG9 | 779.5 | 30 |
| | | | YG10 | 811.5 | 34 |
| Red | 640 | 80 | R1 | 661 | 17 |
| | | | R2 | 679 | 18 |
| | | | R3 | 697 | 19 |
| | | | R4 | 717 | 20 |
| | | | R5 | 738 | 31 |
| | | | R6 | 760 | 23 |
| | | | R7 | 783 | 23 |
| | | | R8 | 811.5 | 34 |

| Instrument B | | | | | |
|---|---|---|---|---|---|
| **Laser** | **Laser wavelenght (nm)** | **Laser power (mW)** | **Detector name** | **Center wavelenght (nm)** | **Bandwith (nm)** |
| Ultra Violet | 355 | 50 | 1U | 375.25 | 29.5 |
| | | | 2U | 432.25 | 27.5 |
| | | | 3U | 459.25 | 26.5 |
| | | | 4 | 500 | 12.2 |
| | | | 5 | 512.2 | 12.2 |
| | | | 6 | 524.3 | 12 |
| | | | 7 | 536.3 | 12 |
| | | | 8 | 548.25 | 11.9 |
| | | | 9 | 560.15 | 11.9 |
| | | | 10 | 571.95 | 11.7 |
| | | | 11 | 583.65 | 11.7 |
| | | | 12 | 595.3 | 11.6 |
| | | | 13 | 606.85 | 11.5 |
| | | | 14 | 618.3 | 11.4 |
| | | | 15 | 629.65 | 11.3 |
| | | | 16 | 640.95 | 11.3 |
| | | | 17 | 652.15 | 11.1 |
| | | | 18 | 663.25 | 11.1 |
| | | | 19 | 674.3 | 11 |
| | | | 20 | 685.3 | 11 |
| | | | 21 | 696.2 | 10.8 |
| | | | 22 | 707 | 10.8 |
| | | | 23 | 717.7 | 10.6 |
| | | | 24 | 728.3 | 10.6 |
| | | | 25 | 738.9 | 10.6 |
| | | | 26 | 749.4 | 10.4 |
| | | | 27 | 759.8 | 10.4 |
| | | | 28 | 770.1 | 10.2 |
| | | | 29 | 780.3 | 10.2 |
| | | | 30 | 790.45 | 10.1 |
| | | | 31 | 800.5 | 10 |
| | | | 32 | 810.5 | 10 |
| | | | 33 | 820.4 | 9.8 |
| | | | 34 | 830.2 | 9.8 |
| | | | 35 | 839.9 | 9.6 |
| Violet | 405 | 100 | 1V | 425.8 | 24.4 |
| | | | 2V | 448.5 | 21 |
| | | | 3V | 469.6 | 21.2 |
| | | | 4 | 500 | 12.2 |
| | | | 5 | 512.2 | 12.2 |
| | | | 6 | 524.3 | 12 |
| | | | 7 | 536.3 | 12 |
| | | | 8 | 548.25 | 11.9 |
| | | | 9 | 560.15 | 11.9 |
| | | | 10 | 571.95 | 11.7 |
| | | | 11 | 583.65 | 11.7 |
| | | | 12 | 595.3 | 11.6 |
| | | | 13 | 606.85 | 11.5 |
| | | | 14 | 618.3 | 11.4 |
| | | | 15 | 629.65 | 11.3 |
| | | | 16 | 640.95 | 11.3 |
| | | | 17 | 652.15 | 11.1 |
| | | | 18 | 663.25 | 11.1 |
| | | | 19 | 674.3 | 11 |
| | | | 20 | 685.3 | 11 |
| | | | 21 | 696.2 | 10.8 |
| | | | 22 | 707 | 10.8 |
| | | | 23 | 717.7 | 10.6 |
| | | | 24 | 728.3 | 10.6 |
| | | | 25 | 738.9 | 10.6 |
| | | | 26 | 749.4 | 10.4 |
| | | | 27 | 759.8 | 10.4 |
| | | | 28 | 770.1 | 10.2 |
| | | | 29 | 780.3 | 10.2 |
| | | | 30 | 790.45 | 10.1 |
| | | | 31 | 800.5 | 10 |
| | | | 32 | 810.5 | 10 |
| | | | 33 | 820.4 | 9.8 |
| | | | 34 | 830.2 | 9.8 |
| | | | 35 | 839.9 | 9.6 |
| Blue | 488 | 150 | 4 | 500 | 12.2 |
| | | | 5 | 512.2 | 12.2 |
| | | | 6 | 524.3 | 12 |
| | | | 7 | 536.3 | 12 |
| | | | 8 | 548.25 | 11.9 |
| | | | 9 | 560.15 | 11.9 |
| | | | 10 | 571.95 | 11.7 |
| | | | 11 | 583.65 | 11.7 |
| | | | 12 | 595.3 | 11.6 |
| | | | 13 | 606.85 | 11.5 |
| | | | 14 | 618.3 | 11.4 |
| | | | 15 | 629.65 | 11.3 |
| | | | 16 | 640.95 | 11.3 |
| | | | 17 | 652.15 | 11.1 |
| | | | 18 | 663.25 | 11.1 |
| | | | 19 | 674.3 | 11 |
| | | | 20 | 685.3 | 11 |
| | | | 21 | 696.2 | 10.8 |
| | | | 22 | 707 | 10.8 |
| | | | 23 | 717.7 | 10.6 |
| | | | 24 | 728.3 | 10.6 |
| | | | 25 | 738.9 | 10.6 |
| | | | 26 | 749.4 | 10.4 |
| | | | 27 | 759.8 | 10.4 |
| | | | 28 | 770.1 | 10.2 |
| | | | 29 | 780.3 | 10.2 |
| | | | 30 | 790.45 | 10.1 |
| | | | 31 | 800.5 | 10 |
| | | | 32 | 810.5 | 10 |
| | | | 33 | 820.4 | 9.8 |
| | | | 34 | 830.2 | 9.8 |
| | | | 35 | 839.9 | 9.6 |
| Yellow Green | 561 | 100 | 10 | 571.95 | 11.7 |
| | | | 11 | 583.65 | 11.7 |
| | | | 12 | 595.3 | 11.6 |
| | | | 13 | 606.85 | 11.5 |
| | | | 14 | 618.3 | 11.4 |
| | | | 15 | 629.65 | 11.3 |
| | | | 16 | 640.95 | 11.3 |
| | | | 17 | 652.15 | 11.1 |
| | | | 18 | 663.25 | 11.1 |
| | | | 19 | 674.3 | 11 |
| | | | 20 | 685.3 | 11 |
| | | | 21 | 696.2 | 10.8 |
| | | | 22 | 707 | 10.8 |
| | | | 23 | 717.7 | 10.6 |
| | | | 24 | 728.3 | 10.6 |
| | | | 25 | 738.9 | 10.6 |
| | | | 26 | 749.4 | 10.4 |
| | | | 27 | 759.8 | 10.4 |
| | | | 28 | 770.1 | 10.2 |
| | | | 29 | 780.3 | 10.2 |
| | | | 30 | 790.45 | 10.1 |
| | | | 31 | 800.5 | 10 |
| | | | 32 | 810.5 | 10 |
| | | | 33 | 820.4 | 9.8 |
| | | | 34 | 830.2 | 9.8 |
| | | | 35 | 839.9 | 9.6 |
| Red | 637 | 140 | 17 | 652.15 | 11.1 |
| | | | 18 | 663.25 | 11.1 |
| | | | 19 | 674.3 | 11 |
| | | | 20 | 685.3 | 11 |
| | | | 21 | 696.2 | 10.8 |
| | | | 22 | 707 | 10.8 |
| | | | 23 | 717.7 | 10.6 |
| | | | 24 | 728.3 | 10.6 |
| | | | 25 | 738.9 | 10.6 |
| | | | 26 | 749.4 | 10.4 |
| | | | 27 | 759.8 | 10.4 |
| | | | 28 | 770.1 | 10.2 |
| | | | 29 | 780.3 | 10.2 |
| | | | 30 | 790.45 | 10.1 |
| | | | 31 | 800.5 | 10 |
| | | | 32 | 810.5 | 10 |
| | | | 33 | 820.4 | 9.8 |
| | | | 34 | 830.2 | 9.8 |
| | | | 35 | 839.9 | 9.6 |

| Approximate Emission Wavelength (nm) | UV | Violet | Blue | Yellow Green | Red |
| --- | --- | --- | --- | --- | --- |
| 395 | | | | | |
| 420 | | BV421 | | | |
| 440 | | | | | |
| 450 | | Pacific Blue | | | |
| 480 | | BV480 | | | |
| 500 | BUV496 | | | | |
| 520 | | BV510 | Alexa Fluor 488 | | |
| 550 | | | Spark Blue 550 | | |
| 570 | BUV563 | BV570 | | PE | |
| 580 | | | | cFluor YG584 | |
| 600 | BUV615 | BV605 | | PE-Dazzle 594 | |
| 660 | BUV661 | BV650 | | | APC |
| 680 | | | PerCP | PE-Cy5 | Alexa Fluor 647 |
| 690 | | | BB700 | PE-Cy5.5 | Spark NIR 685 |
| 700 | | BV711 | PerCP-eFluor710 | | Alexa Fluor 700 |
| 730 | BUV737 | | | | |
| 750 | | BV750 | | | APC-Fire750 |
| 780 | | BV785 | | PE-Cy7 | APC-Fire810 |
| 800 | BUV805 | | | | |

| Approximate Emission Wavelength (nm) | UV | Violet | Blue | Yellow Green | Red |
|---|---|---|---|---|---|
| 395 | | | | | |
| 420 | | CCR7 BV421 | | | |
| 440 | | | | | |
| 450 | Viability Live/Dead Blue | CD11c eFluor 450 | | | |
| 480 | | IgD BV480 | | | |
| 500 | CD16 BUV496 | | CD141 BB515 | | |
| 520 | | CD3 BV510 | CD57 FITC | | |
| 550 | | CD20 Pacific Orange | CD14 Spark Blue 550 | | |
| 570 | CCR5 BUV563 | IgM BV570 | | CD159c (NKG2C) PE | |
| 580 | | | | CD4 cFluor YG584 | |
| 600 | CD314 BUV615 | IgG BV605 | | CD337 PE-Dazzle 594 | |
| 660 | CD39 BUV661 | CD28 BV650 | | CD24 PE-Alexa Fluor 610 | CD159a (NKG2A) APC |
| 680 | | | CD45 PerCP | CD95-PE-Cy5 | CD1c Alexa Fluor 647 |
| 690 | | | CD2 PerCP-Cy5.5 | | CD19 Spark NIR 685 |
| 700 | | CCR6 BV711 | TCRgd PerCP-eFluor710 | CD25 PE Alexa Fluor 700 | CD127 APC-R700 |
| 730 | CD56 BUV737 | | | | |
| 750 | | CXCR5 BV750 | | | |
| 780 | | PD-1 BV785 | | CXCR3 PE-Cy7 | CD27 APC H7 |
| 800 | CD8 BUV805 | | | HLA-DR PE-Fire810 | CD38 APC-Fire810 |

| Sample Type | | Marker | Fluorochrome | Stopping Criteria | Target Gate |
|---|---|---|---|---|---|
| PBMC | Unstained | NA | NA | 50000 | Low Scatter |
| PBMC | Reference Control | CD45RA | BUV395 | 10000 | Low Scatter |
| PBMC | Reference Control | Viability | Live Dead Blue | 40000 | Low Scatter |
| PBMC | Reference Control | CD16 | BUV496 | 20000 | Low Scatter |
| PBMC | Reference Control | CCR5 | BUV563 | 40000 | Low Scatter |
| PBMC | Reference Control | CD314 | BUV615 | 20000 | Low Scatter |
| PBMC | Reference Control | CD39 | BUV661 | 40000 | Low Scatter |
| PBMC | Reference Control | CD56 | BUV737 | 60000 | Low Scatter |
| PBMC | Reference Control | CD8 | BUV805 | 10000 | Low Scatter |
| PBMC | Reference Control | CCR7 | BV421 | 10000 | Low Scatter |
| PBMC | Reference Control | CD11c | eFluor 450 | 40000 | High Scatter |
| PBMC | Reference Control | IgD | BV480 | 20000 | Low Scatter |
| PBMC | Reference Control | CD3 | BV510 | 10000 | Low Scatter |
| PBMC | Reference Control | CD20 | Pacific Orange | 20000 | Low Scatter |
| PBMC | Reference Control | IgM | BV570 | 20000 | Low Scatter |
| PBMC | Reference Control | IgG | BV605 | 80000 | Low Scatter |
| PBMC | Reference Control | CD28 | BV650 | 10000 | Low Scatter |
| PBMC | Reference Control | CCR6 | BV711 | 20000 | Low Scatter |
| PBMC | Reference Control | CXCR5 | BV750 | 40000 | Low Scatter |
| PBMC | Reference Control | PD-1 | BV785 | 40000 | Low Scatter |
| PBMC | Reference Control | CD141 | BB515 | 80000 | High Scatter |
| PBMC | Reference Control | CD57 | FITC | 20000 | Low Scatter |
| PBMC | Reference Control | CD14 | Spark Blue 550 | 20000 | High Scatter |
| PBMC | Reference Control | CD45 | PerCP | 10000 | Low Scatter |
| PBMC | Reference Control | CD2 | PerCP-Cy5.5 | 10000 | Low Scatter |
| PBMC | Reference Control | TCRgd | PerCP-eFluor 710 | 80000 | Low Scatter |
| PBMC | Reference Control | CD159c | PE | 40000 | Low Scatter |
| PBMC | Reference Control | CD4 | cFluor YG584 | 10000 | Low Scatter |
| PBMC | Reference Control | CD337 | PE-Dazzle 594 | 20000 | Low Scatter |
| PBMC | Reference Control | CD24 | PE Alexa 610 | 20000 | Low Scatter |
| PBMC | Reference Control | CD95 | PE-Cy5 | 10000 | Low Scatter |
| PBMC | Reference Control | CD25 | PE-Fire 700 | 10000 | Low Scatter |
| PBMC | Reference Control | CXCR3 | PE-Cy7 | 40000 | Low Scatter |
| PBMC | Reference Control | HLA-DR | PE-Fire 810 | 20000 | Low Scatter |
| PBMC | Reference Control | CD159a | APC | 20000 | Low Scatter |
| PBMC | Reference Control | CD1c | Alexa Fluor 647 | 20000 | High Scatter |
| PBMC | Reference Control | CD19 | Spark NIR 685 | 20000 | Low Scatter |
| PBMC | Reference Control | CD127 | APC-R700 | 10000 | Low Scatter |
| PBMC | Reference Control | CD27 | APC-H7 | 10000 | Low Scatter |
| PBMC | Reference Control | CD38 | APC-Fire810 | 40000 | Low Scatter |
| PBMC | Multicolor | | Multicolor | 3000000 | Low Scatter |
| Beads | Unstained | NA | NA | 50000 | Singlets |
| Beads | Reference Control | CD45RA | BUV395 | 50000 | Singlets |
| Beads | Reference Control | Viability | Live Dead Blue | 50000 | Singlets |
| Beads | Reference Control | CD16 | BUV496 | 50000 | Singlets |
| Beads | Reference Control | CCR5 | BUV563 | 50000 | Singlets |
| Beads | Reference Control | CD314 | BUV615 | 50000 | Singlets |
| Beads | Reference Control | CD39 | BUV661 | 50000 | Singlets |
| Beads | Reference Control | CD56 | BUV737 | 50000 | Singlets |
| Beads | Reference Control | CD8 | BUV805 | 50000 | Singlets |
| Beads | Reference Control | CCR7 | BV421 | 50000 | Singlets |
| Beads | Reference Control | CD11c | eFluor 450 | 50000 | Singlets |
| Beads | Reference Control | IgD | BV480 | 50000 | Singlets |
| Beads | Reference Control | CD3 | BV510 | 50000 | Singlets |
| Beads | Reference Control | CD20 | Pacific Orange | 50000 | Singlets |
| Beads | Reference Control | IgM | BV570 | 50000 | Singlets |
| Beads | Reference Control | IgG | BV605 | 50000 | Singlets |
| Beads | Reference Control | CD28 | BV650 | 50000 | Singlets |
| Beads | Reference Control | CCR6 | BV711 | 50000 | Singlets |
| Beads | Reference Control | CXCR5 | BV750 | 50000 | Singlets |
| Beads | Reference Control | PD-1 | BV785 | 50000 | Singlets |
| Beads | Reference Control | CD141 | BB515 | 50000 | Singlets |
| Beads | Reference Control | CD57 | FITC | 50000 | Singlets |
| Beads | Reference Control | CD14 | Spark Blue 550 | 50000 | Singlets |
| Beads | Reference Control | CD45 | PerCP | 50000 | Singlets |
| Beads | Reference Control | CD2 | PerCP-Cy5.5 | 50000 | Singlets |
| Beads | Reference Control | TCRgd | PerCP-eFluor 710 | 50000 | Singlets |
| Beads | Reference Control | CD159c | PE | 50000 | Singlets |
| Beads | Reference Control | CD4 | cFluor YG584 | 50000 | Singlets |
| Beads | Reference Control | CD337 | PE-Dazzle 594 | 50000 | Singlets |
| Beads | Reference Control | CD24 | PE Alexa 610 | 50000 | Singlets |
| Beads | Reference Control | CD95 | PE-Cy5 | 50000 | Singlets |
| Beads | Reference Control | CD25 | PE-Fire 700 | 50000 | Singlets |
| Beads | Reference Control | CXCR3 | PE-Cy7 | 50000 | Singlets |
| Beads | Reference Control | HLA-DR | PE-Fire 810 | 50000 | Singlets |
| Beads | Reference Control | CD159a | APC | 50000 | Singlets |
| Beads | Reference Control | CD1c | Alexa Fluor 647 | 50000 | Singlets |
| Beads | Reference Control | CD19 | Spark NIR 685 | 50000 | Singlets |
| Beads | Reference Control | CD127 | APC-R700 | 50000 | Singlets |
| Beads | Reference Control | CD27 | APC-H7 | 50000 | Singlets |
| Beads | Reference Control | CD38 | APC-Fire810 | 50000 | Singlets |

| | BUV395 | LIVE DEAD Blue | BUV496 | BUV563 | BUV615 | BUV661 | BUV737 | BUV805 | BV421 | eFluor 450 |
|---|---|---|---|---|---|---|---|---|---|---|
| BUV395 | 100 | 0 | 0 | 0 | 0 | 0 | 0 | 0 | 0 | 0 |
| LIVE DEAD Blue | 0 | 100 | 0 | 0 | 0 | 0 | 0 | 0 | 0 | 0 |
| BUV496 | 0 | 0 | 100 | 0 | 0 | 0.51 | 0 | 0 | 0 | 0 |
| BUV563 | 0 | 0 | 0 | 100 | 0 | 0 | 0 | 0 | 0 | 0 |
| BUV615 | 0 | 0 | 0 | 0 | 100 | 0 | 0 | 0 | 0 | 0 |
| BUV661 | 0 | 0 | 0 | 0 | 0 | 100 | 0 | 0 | 0 | 0 |
| BUV737 | 0 | 0 | 0 | 0 | 0 | 0 | 100 | 0 | 0 | 0 |
| BUV805 | 0 | 0 | 0 | 0 | 0 | 0 | 0 | 100 | 0 | 0 |
| BV421 | 0 | 0 | 0 | 0 | 0 | 0 | 0 | 0 | 100 | 0 |
| eFluor 450 | 0 | 0 | 0 | 0 | 0 | 0 | 0 | 0 | 0 | 100 |
| BV480 | 0 | 0 | 0 | 0 | 0 | 0 | 0 | 0 | 0 | 0 |
| BV510 | 0 | 0 | 0 | 0 | 0 | 0 | 0 | 0 | 0 | 0 |
| Pacific Orange | 0 | 0 | 0 | 0 | 0 | 0 | 0 | 0 | 0 | 0 |
| BV570 | 0 | 0 | 0 | 0 | 0 | 0 | 0 | 0 | 0 | 0 |
| BV605 | 0 | 0 | 0 | 0 | 0 | 0 | 0 | 0 | 0 | -0.27 |
| BV650 | 0 | 0 | 0 | 0 | 0 | 0 | 0 | 0 | 0 | 0 |
| BV711 | 0 | 0 | 0 | 0 | 0 | 0 | 0 | 0 | 0 | 0 |
| BV750 | 0 | 0 | 0 | 0 | 0 | 0 | 0 | 0 | 0 | 0 |
| BV785 | 0 | 0 | 0 | 0 | 0 | 0 | 0 | 0 | 0 | 0 |
| BB515 | 0 | 0 | 0 | 0 | 0 | 0 | 0 | 0 | 0 | 0 |
| FITC | 0 | 0 | 0 | 0 | 0 | 0 | 0 | 0 | 0 | 0 |
| Spark Blue 550 | 0 | 0 | 0 | 0 | 0 | 0 | 0 | 0 | 0 | 0 |
| PE | 0 | 0 | 0 | 0 | 0 | 0 | 0 | 0 | 0 | 0 |
| PE-Dazzle594 | 0 | 0 | 0 | 0 | 0 | 0 | 0 | 0 | 0 | 0 |
| PE-Alexa Fluor 610 | 0 | 0 | 0 | 0 | 0 | 0 | 0 | 0 | 0 | 0 |
| PE-Cy5 | 0 | 0 | 0 | 0 | 0 | 0 | 0 | 0 | 0 | 0 |
| PerCP | 0 | 0 | 0 | 0 | 0 | 0 | 0 | 0 | 0 | 0 |
| PerCP-Cy5.5 | 0 | 0 | 0 | 0 | 0 | 0 | 0 | 0 | 0 | 0 |
| PerCP-eFluor 710 | 0 | 0 | 0 | 0 | 0 | 0 | 0 | 0 | 0 | 0 |
| PE-Alexa Fluor 700 | 0 | 0 | 0 | 0 | 0 | 0 | 0 | 0 | 0 | 0 |
| PE-Cy7 | 0 | 0 | 0 | 0 | 0 | 0 | 0 | 0 | 0 | 0 |
| cFluor YG584 | 0 | 0 | 0 | 0 | 0 | 0 | 0 | 0 | 0 | 0 |
| PE-Fire 810 | 0 | 0 | 0 | 0 | 0 | 0 | 0 | 0 | 0 | 0 |
| APC | 0 | 0 | 0 | 0 | 0 | 0 | 0 | 0 | 0 | 0 |
| Alexa Fluor 647 | 0 | 0 | 0 | 0 | 0 | 0 | 0 | 0 | 0 | 0 |
| Spark NIR 685 | 0 | 0 | 0 | 0 | 0 | 0 | 0 | 0 | 0 | 0 |
| APC-R700 | 0 | 0 | 0 | 0 | 0 | 0 | 0 | 0 | 0 | 0 |
| APC-H7 | 0 | 0 | 0 | 0 | 0 | 0 | 0 | 0 | 0 | 0 |
| APC-Fire810 | 0 | 0 | 0 | 0 | 0 | 0 | 0 | 0 | 0 | 0 |
| AF | 0 | 0 | 0 | 0 | 0 | 0 | 0 | 0 | 0 | 0 |

| | BV480 | BV510 | Pacific Orange | BV570 | BV605 | BV650 | BV711 | BV750 | BV785 | BB515 |
|---|---|---|---|---|---|---|---|---|---|---|
| BUV395 | 0 | 0 | 0 | 0 | 0 | 0 | 0 | 0 | 0 | 0 |
| LIVE DEAD Blue | 0 | 0 | 0 | 0 | 0 | 0 | 0 | 0 | 0 | 0 |
| BUV496 | 0 | 0 | 0 | 0 | 1.5 | 0 | 0 | 0 | 0 | 0 |
| BUV563 | 0 | 0 | 0 | 0 | 0 | 0 | 0 | 0 | 0 | 0 |
| BUV615 | 0 | 0 | 0 | 0 | 0 | 0 | 0 | 0 | 0 | 0 |
| BUV661 | 0 | 0 | 0 | 0 | 0 | 0 | 0 | 0 | 0 | 0 |
| BUV737 | 0 | 0 | 0 | 0 | 0 | 0 | 0 | 0 | 0 | 0 |
| BUV805 | 0 | 0 | 0 | 0 | 0 | 0 | 0 | 0 | 0 | 0 |
| BV421 | 0 | 0 | 0 | 0 | 0 | 0 | 0 | 0 | 0 | 0 |
| eFluor 450 | 0 | 0 | 0 | 0 | 0 | 0 | 0 | 0 | 0 | 0 |
| BV480 | 100 | 0 | 0 | 0 | 0 | 0 | 0 | 0 | 0 | 0 |
| BV510 | 0 | 100 | 0 | 0 | 0 | 0 | 0 | 0 | 0 | 0 |
| Pacific Orange | 0 | 0 | 100 | 0 | 0 | 0 | 0 | 0 | 0 | 0 |
| BV570 | 0 | 0 | 0 | 100 | 0 | 1.04 | 0 | 0 | 0 | 0 |
| BV605 | 0.79 | 0 | 0 | 0 | 100 | 0.83 | 0 | 0 | 0 | 0 |
| BV650 | 0 | 0 | 0 | 0 | 0 | 100 | 0 | 0 | 0 | 0 |
| BV711 | 0 | 0 | 0 | 0 | 0 | 0 | 100 | 0 | 0 | 0 |
| BV750 | 0 | 0 | 0 | 0 | 0 | 0 | 0 | 100 | 0 | 0 |
| BV785 | 0 | 0 | 0 | 0 | 0 | 0 | 0 | 0 | 100 | 0 |
| BB515 | 0 | 0.33 | 0.58 | -0.18 | -0.18 | -0.11 | 0 | 0 | 0 | 100 |
| FITC | 0 | 0 | 0 | 0 | 0 | 0 | 0 | 0 | 0 | 0 |
| Spark Blue 550 | 0 | 0 | 0 | 0 | 0 | 0 | 0 | 0 | 0 | 0 |
| PE | 0 | 0 | 0 | 0 | 0 | 0 | 0 | 0 | 0 | 0 |
| PE-Dazzle594 | 0 | 0 | 0 | 0 | 0 | 0 | 0 | 0 | 0 | 0 |
| PE-Alexa Fluor 610 | 0 | 0 | 0 | 0 | 0 | 0.82 | 0 | 0 | 0 | 0 |
| PE-Cy5 | 0 | 0 | 0 | 0 | 0 | 0 | 0 | 0 | 0 | 0 |
| PerCP | 0 | 0 | 0 | 0 | 0 | 0 | 0 | 0 | 0 | 0 |
| PerCP-Cy5.5 | 0 | 0 | 0 | 0 | 0 | 0 | 0 | 0 | 0 | 0 |
| PerCP-eFluor 710 | 0 | 0 | 0 | 0 | 0 | 0 | 0 | 0 | 0 | 0 |
| PE-Alexa Fluor 700 | 0 | 0 | 0 | 0 | 0 | 0 | 0 | 0 | 0 | 0 |
| PE-Cy7 | 0 | 0 | 0 | 0 | 0 | 0 | 0 | 0 | 0 | 0 |
| cFluor YG584 | 0 | 0 | 0 | 0 | 0 | 0 | 0 | 0 | 0 | 0 |
| PE-Fire 810 | 0 | 0 | 0 | 0 | 0 | 0 | 0 | 0 | 0 | 0 |
| APC | 0 | 0 | 0 | 0 | 0 | 0 | 0 | 0 | 0 | 0 |
| Alexa Fluor 647 | 0 | 0 | 0 | 0 | 0 | 0 | 0 | 0 | 0 | 0 |
| Spark NIR 685 | 0 | 0 | 0 | 0 | 0 | 0 | 0 | 0 | 0 | 0 |
| APC-R700 | 0 | 0 | 0 | 0 | 0 | 0 | 0 | 0 | 0 | 0 |
| APC-H7 | 0 | 0 | 0 | 0 | 0 | 0 | 0 | 0 | 0 | 0 |
| APC-Fire810 | 0 | 0 | 0 | 0 | 0 | 0 | 0 | 0 | 0 | 0 |
| AF | 0 | 0 | 0 | 0 | 0 | 0 | 0 | 0 | 0 | 0 |

| | FITC | Spark Blue 550 | PE | PE-Dazzle594 | PE-Alexa Fluor 610 | PE-Cy5 | PerCP | PerCP-Cy5.5 | PerCP-eFluor 710 | PE-Alexa Fluor 700 |
|---|---|---|---|---|---|---|---|---|---|---|
| BUV395 | 0 | 0 | 0 | 0 | 0 | 0 | 0 | 0 | 0 | 0 |
| LIVE DEAD Blue | 0 | 0 | 0 | 0 | 0 | 0 | 0 | 0 | 0 | 0 |
| BUV496 | 0 | 0 | 0 | 0 | 0 | 0 | 0 | 0 | 0 | 0 |
| BUV563 | 0 | 0 | 0 | 0 | 0 | 0 | 0 | 0 | 0 | 0 |
| BUV615 | 0 | 0 | 0 | 0 | 0 | 0 | 0 | 0 | 0 | 0 |
| BUV661 | 0 | 0 | 0 | 0 | 0 | 0 | 0 | 0 | 0 | 0 |
| BUV737 | 0 | 0 | 0 | 0 | 0 | 0 | 0 | 0 | 0 | 0 |
| BUV805 | 0 | 0 | 0 | 0 | 0 | 0 | 0 | 0 | 0 | 0 |
| BV421 | 0 | 0 | 0 | 0 | 0 | 0 | 0 | 0 | 0 | 0 |
| eFluor 450 | 0 | 0 | 0 | 0 | 0 | 0 | 0 | 0 | 0 | 0 |
| BV480 | 0 | 0 | 0 | 0 | 0 | 0 | 0 | 0 | 0 | 0 |
| BV510 | 0 | 0 | 0 | 0 | 0 | 0 | 0 | 0 | 0 | 0 |
| Pacific Orange | 0 | 0 | 0 | 0 | 0 | 0 | 0 | 0 | 0 | 0 |
| BV570 | 0 | 0 | 0 | 0 | 0 | 0 | 0 | 0 | 0 | 0 |
| BV605 | 0 | 0 | 0 | 0 | 0 | 0 | 0 | 0 | 0 | 0 |
| BV650 | 0 | 0 | 0 | 0 | 0 | 0 | 0 | 0 | 0 | 0 |
| BV711 | 0 | 0 | 0 | 0 | 0 | 0 | 0 | 0 | 0 | 0 |
| BV750 | 0 | 0 | 0 | 0 | 0 | 0 | 0 | 0 | 0 | 0 |
| BV785 | 0 | 0 | 0 | 0 | 0 | 0 | 0 | 0 | 0 | 0 |
| BB515 | 0 | 0 | 0 | -0.33 | 0 | 0 | 0 | 0 | 0.24 | 0 |
| FITC | 100 | 0 | 0 | 0 | 0 | 0 | 0 | 0 | 0 | 0 |
| Spark Blue 550 | 0 | 100 | 0 | 0 | 0 | 0 | 0 | 0 | 0 | 0 |
| PE | 0 | 0 | 100 | 0 | 0 | 0 | 0 | 0 | 0 | 0 |
| PE-Dazzle594 | 0 | 0 | 0 | 100 | 0 | 0 | 0 | 0 | 0 | 0 |
| PE-Alexa Fluor 610 | 0 | 0 | 0 | 0 | 100 | 0 | 0 | 0 | 0 | 0 |
| PE-Cy5 | 0 | 0 | 0 | 0 | 0 | 100 | 0 | 0 | 0 | 0 |
| PerCP | 0 | 0 | 0 | 0 | 0 | 0 | 100 | 0 | 0 | 0 |
| PerCP-Cy5.5 | 0 | 0 | 0 | 0 | 0 | 0 | 0 | 100 | 0 | 0 |
| PerCP-eFluor 710 | 0 | 0 | 0 | 0 | 0 | 0 | 0 | 0 | 100 | 0 |
| PE-Alexa Fluor 700 | 0 | 0 | 0 | 0 | 0 | 0 | 0 | 0 | 0 | 100 |
| PE-Cy7 | 0 | 0 | 0 | 0 | 0 | 0 | 0 | 0 | 0 | 0 |
| cFluor YG584 | 0 | 0 | 0 | 0 | 0 | 0 | 0 | 0 | 0 | 0 |
| PE-Fire 810 | 0 | 0 | -1.12 | -0.58 | 0 | -0.31 | 0 | 0 | 0 | 0 |
| APC | 0 | 0 | 0 | 0 | 0 | 0 | 0 | 0 | 0 | 0 |
| Alexa Fluor 647 | 0 | 0 | 0 | 0 | 0 | 0 | 0 | 0 | 0 | 0 |
| Spark NIR 685 | 0 | 0 | 0 | 0 | 0 | 0 | 0 | 0 | 0 | 0 |
| APC-R700 | 0 | 0 | 0 | 0 | 0 | 0 | 0 | 0 | 0 | 0 |
| APC-H7 | 0 | 0 | 0 | 0 | 0 | 0 | 0 | 0 | 0 | 0 |
| APC-Fire810 | 0 | 0 | 0 | 0 | 0 | 0 | 0 | 0 | 0 | 0 |
| AF | 0 | 0 | 0 | 0 | 0 | 0 | 0 | 0 | 0 | 0 |

| | PE-Cy7 | cFluor YG584 | PE-Fire 810 | APC | Alexa Fluor 647 | Spark NIR 685 | APC-R700 | APC-H7 | APC-Fire810 | AF |
|---|---|---|---|---|---|---|---|---|---|---|
| BUV395 | 0 | 0 | 0 | 0 | 0 | 0 | 0 | 0 | 0 | 0 |
| LIVE DEAD Blue | 0 | 0 | 0 | 0 | 0 | 0 | 0 | 0 | 0 | 0 |
| BUV496 | 0 | 0 | 0 | 0 | 0 | 0 | 0 | 0 | 0 | 0 |
| BUV563 | 0 | 0 | 0 | 0 | 0 | 0 | 0 | 0 | 0 | 0 |
| BUV615 | 0 | 0 | 0 | 0 | 0 | 0 | 0 | 0 | 0 | 0 |
| BUV661 | 0 | 0 | 0 | 0 | 0 | 0 | 0 | 0 | 0 | 0 |
| BUV737 | 0 | 0 | 0 | 0 | 0 | 0 | 0 | 0 | 0 | 0 |
| BUV805 | 0 | 0 | 0 | 0 | 0 | 0 | 0 | 0 | 0 | 0 |
| BV421 | 0 | 0 | 0 | 0 | 0 | 0 | 0 | 0 | 0 | 0 |
| eFluor 450 | 0 | 0 | 0 | 0 | 0 | 0 | 0 | 0 | 0 | 0 |
| BV480 | 0 | 0 | 0 | 0 | 0 | 0 | 0 | 0 | 0 | 0 |
| BV510 | 0 | 0 | 0 | 0 | 0 | 0 | 0 | 0 | 0 | 0 |
| Pacific Orange | 0 | 0 | 0 | 0 | 0 | 0 | 0 | 0 | 0 | 0 |
| BV570 | 0 | 0 | 0 | 0 | 0 | 0 | 0 | 0 | 0 | 0 |
| BV605 | 0 | 0 | 0 | 0 | 0 | 0 | 0 | 0 | 0 | 0 |
| BV650 | 0 | 0 | 0 | 0 | 0 | 0 | 0 | 0 | 0 | 0 |
| BV711 | 0 | 0 | 0 | 0 | 0 | 0 | 0 | 0 | 0 | 0 |
| BV750 | 0 | 0 | 0 | 0 | 0 | 0 | 0 | 0 | 0 | 0 |
| BV785 | 0 | 0 | 0 | 0 | 0 | 0 | 0 | 0 | 0 | 0 |
| BB515 | 0 | 0 | 0 | 0 | 0 | 0 | -0.18 | 0 | 0 | 0 |
| FITC | 0 | 0 | 0 | 0 | 0 | 0 | 0 | 0 | 0 | 0 |
| Spark Blue 550 | 0 | 0 | 0 | 0 | 0 | 0 | 0 | 0 | 0 | 0 |
| PE | 0 | 0 | 0 | 0 | 0 | 0 | 0 | 0 | 0 | 0 |
| PE-Dazzle594 | 0 | 0 | 0 | 0 | 0 | 0 | 0 | 0 | 0 | 0 |
| PE-Alexa Fluor 610 | 0 | 0 | 0 | 0 | 0 | 0 | 0 | 0 | 0 | 0 |
| PE-Cy5 | 0 | 0 | 0 | 0 | 0 | 0 | 0 | 0 | 0 | 0 |
| PerCP | 0 | 0 | 0 | 0 | 0 | 0 | 0 | 0 | 0 | 0 |
| PerCP-Cy5.5 | 0 | 0 | 0 | 0 | 0 | 0 | 0 | 0 | 0 | 0 |
| PerCP-eFluor 710 | 0 | 0 | 0 | 0 | 0 | 0 | 0 | 0 | 0 | 0 |
| PE-Alexa Fluor 700 | 0 | 0 | 0 | 0 | 0 | 0 | 0 | 0 | 0 | 0 |
| PE-Cy7 | 100 | 0 | 0 | 0 | 0 | 0 | 0 | 0 | 0 | 0 |
| cFluor YG584 | 0 | 100 | 0 | 0 | 0 | 0 | 0 | 0 | 0 | 0 |
| PE-Fire 810 | 0 | 0.26 | 100 | 0 | 0 | 0 | 0 | -0.16 | 0 | 0 |
| APC | 0 | 0 | 0 | 100 | 0 | 0 | 0 | 0 | 0 | 0 |
| Alexa Fluor 647 | 0 | 0 | 0 | 0 | 100 | 0 | 0 | 0 | 0 | 0 |
| Spark NIR 685 | 0 | 0 | 0 | 0 | 0 | 100 | 0 | 0 | 0 | 0 |
| APC-R700 | 0 | 0 | 0 | 0 | 0 | 0 | 100 | 0 | 0 | 0 |
| APC-H7 | 0 | 0 | 0 | 0 | 0 | 0 | 0 | 100 | 0 | 0 |
| APC-Fire810 | 0 | 0 | 0 | 0 | 0 | 0 | 0 | 0 | 100 | 0 |
| AF | 0 | 0 | 0 | 0 | 0 | 0 | 0 | 0 | 0 | 100 |

**Original**

|Channel|UV1|UV2|UV3|UV4|UV5|UV6|UV7|UV8|UV9|UV10|UV11|UV12|UV13|UV14|UV15|
|---|---|---|---|---|---|---|---|---|---|---|---|---|---|---|---|
|BUV395|1.0|0.4|0.1|0.1|0.1|0.0|0.0|0.0|0.0|0.0|0.0|0.0|0.0|0.0|0.0|
|LiveDeadBlue|0.1|1.0|0.7|0.4|0.4|0.3|0.2|0.1|0.0|0.0|0.0|0.0|0.0|0.0|0.0|
|BUV496|0.1|0.1|0.1|0.9|1.0|0.9|0.7|0.4|0.1|0.0|0.1|0.1|0.1|0.0|0.0|
|BUV563|0.1|0.1|0.1|0.1|0.1|0.1|0.2|0.6|0.2|0.2|0.7|0.5|0.3|0.2|0.1|
|BUV615|0.1|0.1|0.0|0.1|0.1|0.1|0.0|0.0|0.0|0.0|0.1|0.2|0.4|0.5|0.2|
|BUV661|0.1|0.1|0.0|0.0|0.0|0.0|0.0|0.0|0.0|0.0|0.0|0.0|0.0|0.0|0.0|
|BUV737|0.2|0.1|0.1|0.0|0.0|0.0|0.0|0.0|0.0|0.0|0.0|0.0|0.0|0.0|0.0|
|BUV805|0.7|0.6|0.2|0.1|0.1|0.1|0.1|0.0|0.0|0.0|0.0|0.0|0.0|0.0|0.0|
|BV421|0.0|0.0|0.0|0.0|0.0|0.0|0.0|0.0|0.0|0.0|0.0|0.0|0.0|0.0|0.0|
|eFluor450|0.0|0.0|0.0|0.0|0.0|0.0|0.0|0.0|0.0|0.0|0.0|0.0|0.0|0.0|0.0|
|BV480|0.0|0.0|0.0|0.0|0.0|0.0|0.0|0.0|0.0|0.0|0.0|0.0|0.0|0.0|0.0|
|BV510|0.0|0.0|0.0|0.1|0.1|0.1|0.1|0.0|0.0|0.0|0.0|0.0|0.0|0.0|0.0|
|PacOrange|0.0|0.0|0.0|0.0|0.0|0.0|0.0|0.0|0.0|0.0|0.0|0.0|0.0|0.0|0.0|
|BV570|0.0|0.0|0.0|0.0|0.0|0.0|0.0|0.0|0.0|0.0|0.1|0.0|0.0|0.0|0.0|
|BV605 Original|0.0|0.0|0.0|0.0|0.0|0.0|0.0|0.0|0.0|0.0|0.0|0.1|0.1|0.0|0.0|
|BV650|0.0|0.0|0.0|0.0|0.0|0.0|0.0|0.0|0.0|0.0|0.0|0.0|0.0|0.0|0.0|
|BV711|0.0|0.0|0.0|0.0|0.0|0.0|0.0|0.0|0.0|0.0|0.0|0.0|0.0|0.0|0.0|
|BV750|0.0|0.0|0.0|0.0|0.0|0.0|0.0|0.0|0.0|0.0|0.0|0.0|0.0|0.0|0.0|
|BV785|0.0|0.0|0.0|0.0|0.0|0.0|0.0|0.0|0.0|0.0|0.0|0.0|0.0|0.0|0.0|
|BB515|0.0|0.0|0.0|0.1|0.1|0.1|0.1|0.1|0.0|0.0|0.0|0.0|0.0|0.0|0.0|
|FITC|0.0|0.0|0.0|0.0|0.0|0.0|0.0|0.0|0.0|0.0|0.0|0.0|0.0|0.0|0.0|
|SparkBlue-550|0.0|0.0|0.0|0.1|0.1|0.1|0.1|0.1|0.0|0.0|0.0|0.0|0.0|0.0|0.0|
|PE|0.0|0.0|0.0|0.0|0.0|0.0|0.0|0.0|0.0|0.0|0.0|0.0|0.0|0.0|0.0|
|PE-Dazzle594|0.0|0.0|0.0|0.0|0.0|0.0|0.0|0.0|0.0|0.0|0.0|0.0|0.0|0.0|0.0|
|PE-Alexa Fluor 610|0.0|0.0|0.0|0.0|0.0|0.0|0.0|0.0|0.0|0.0|0.0|0.0|0.0|0.0|0.0|
|PE-Cy5|0.0|0.0|0.0|0.0|0.0|0.0|0.0|0.0|0.0|0.0|0.0|0.0|0.0|0.0|0.0|
|PerCP|0.0|0.0|0.0|0.0|0.0|0.0|0.0|0.0|0.0|0.0|0.0|0.0|0.0|0.0|0.0|
|PerCP-Cy5.5|0.0|0.0|0.0|0.0|0.0|0.0|0.0|0.0|0.0|0.0|0.0|0.0|0.0|0.0|0.0|
|PerCP-eFluor 710|0.0|0.0|0.0|0.0|0.0|0.0|0.0|0.0|0.0|0.0|0.0|0.0|0.0|0.0|0.0|
|PE-Alexa Fluor 700|0.0|0.0|0.0|0.0|0.0|0.0|0.0|0.0|0.0|0.0|0.0|0.0|0.0|0.0|0.0|
|PE-Cy7|0.0|0.0|0.0|0.0|0.0|0.0|0.0|0.0|0.0|0.0|0.0|0.0|0.0|0.0|0.0|
|cFluor YG584|0.0|0.0|0.0|0.0|0.0|0.0|0.0|0.0|0.0|0.0|0.0|0.0|0.0|0.0|0.0|
|PE-Fire 810|0.0|0.0|0.0|0.0|0.0|0.0|0.0|0.0|0.0|0.0|0.0|0.0|0.0|0.0|0.0|
|APC|0.0|0.0|0.0|0.0|0.0|0.0|0.0|0.0|0.0|0.0|0.0|0.0|0.0|0.0|0.0|
|Alexa Fluor 647|0.0|0.0|0.0|0.0|0.0|0.0|0.0|0.0|0.0|0.0|0.0|0.0|0.0|0.0|0.0|
|Spark NIR 685|0.0|0.0|0.0|0.0|0.0|0.0|0.0|0.0|0.0|0.0|0.0|0.0|0.0|0.0|0.0|
|APC-R700|0.0|0.0|0.0|0.0|0.0|0.0|0.0|0.0|0.0|0.0|0.0|0.0|0.0|0.0|0.0|
|APC-H7|0.0|0.0|0.0|0.0|0.0|0.0|0.0|0.0|0.0|0.0|0.0|0.0|0.0|0.0|0.0|
|APC-Fire 810|0.0|0.0|0.0|0.0|0.0|0.0|0.0|0.0|0.0|0.0|0.0|0.0|0.0|0.0|0.0|
|AF|0.1|0.1|0.1|0.3|0.3|0.3|0.3|0.2|0.0|0.0|0.1|0.1|0.1|0.1|0.0|

|Channel|UV16|UV17|UV18|UV19|UV20|UV21|UV22|UV23|UV24|UV25|UV26|UV27|UV28|UV29|UV30|UV31|UV32|UV33|UV34|UV35|
|---|---|---|---|---|---|---|---|---|---|---|---|---|---|---|---|---|---|---|---|---|
|BUV395|0.0|0.0|0.0|0.0|0.0|0.0|0.0|0.0|0.0|0.0|0.0|0.0|0.0|0.0|0.0|0.0|0.0|0.0|0.0|0.0|
|LiveDeadBlue|0.0|0.0|0.0|0.0|0.0|0.0|0.0|0.0|0.0|0.0|0.0|0.0|0.0|0.0|0.0|0.0|0.0|0.0|0.0|0.0|
|BUV496|0.0|0.0|0.0|0.0|0.0|0.0|0.0|0.0|0.0|0.0|0.0|0.0|0.0|0.0|0.0|0.0|0.0|0.0|0.0|0.0|
|BUV563|0.0|0.1|0.1|0.0|0.0|0.0|0.0|0.0|0.0|0.0|0.0|0.0|0.0|0.0|0.0|0.0|0.0|0.0|0.0|0.0|
|BUV615|0.0|0.1|0.1|0.1|0.1|0.1|0.1|0.0|0.0|0.0|0.0|0.0|0.0|0.0|0.0|0.0|0.0|0.0|0.0|0.0|
|BUV661|0.1|0.5|0.6|0.5|0.4|0.3|0.2|0.2|0.1|0.1|0.1|0.1|0.0|0.0|0.0|0.0|0.0|0.0|0.0|0.0|
|BUV737|0.0|0.0|0.0|0.0|0.0|0.1|0.2|0.5|0.9|1.0|0.8|0.6|0.4|0.3|0.3|0.2|0.2|0.1|0.1|0.1|
|BUV805|0.0|0.0|0.0|0.0|0.0|0.0|0.0|0.0|0.0|0.0|0.0|0.1|0.2|0.4|0.8|1.0|0.8|0.6|0.3|0.2|
|BV421|0.0|0.0|0.0|0.0|0.0|0.0|0.0|0.0|0.0|0.0|0.0|0.0|0.0|0.0|0.0|0.0|0.0|0.0|0.0|0.0|
|eFluor450|0.0|0.0|0.0|0.0|0.0|0.0|0.0|0.0|0.0|0.0|0.0|0.0|0.0|0.0|0.0|0.0|0.0|0.0|0.0|0.0|
|BV480|0.0|0.0|0.0|0.0|0.0|0.0|0.0|0.0|0.0|0.0|0.0|0.0|0.0|0.0|0.0|0.0|0.0|0.0|0.0|0.0|
|BV510|0.0|0.0|0.0|0.0|0.0|0.0|0.0|0.0|0.0|0.0|0.0|0.0|0.0|0.0|0.0|0.0|0.0|0.0|0.0|0.0|
|PacOrange|0.0|0.0|0.0|0.0|0.0|0.0|0.0|0.0|0.0|0.0|0.0|0.0|0.0|0.0|0.0|0.0|0.0|0.0|0.0|0.0|
|BV570|0.0|0.0|0.0|0.0|0.0|0.0|0.0|0.0|0.0|0.0|0.0|0.0|0.0|0.0|0.0|0.0|0.0|0.0|0.0|0.0|
|BV605 Original|0.0|0.0|0.0|0.0|0.0|0.0|0.0|0.0|0.0|0.0|0.0|0.0|0.0|0.0|0.0|0.0|0.0|0.0|0.0|0.0|
|BV650|0.0|0.0|0.0|0.0|0.0|0.0|0.0|0.0|0.0|0.0|0.0|0.0|0.0|0.0|0.0|0.0|0.0|0.0|0.0|0.0|
|BV711|0.0|0.0|0.0|0.0|0.0|0.0|0.1|0.1|0.1|0.0|0.0|0.0|0.0|0.0|0.0|0.0|0.0|0.0|0.0|0.0|
|BV750|0.0|0.0|0.0|0.0|0.0|0.0|0.0|0.0|0.0|0.0|0.1|0.1|0.0|0.0|0.0|0.0|0.0|0.0|0.0|0.0|
|BV785|0.0|0.0|0.0|0.0|0.0|0.0|0.0|0.0|0.0|0.0|0.0|0.0|0.1|0.1|0.1|0.1|0.0|0.0|0.0|0.0|
|BB515|0.0|0.0|0.0|0.0|0.0|0.0|0.0|0.0|0.0|0.0|0.0|0.0|0.0|0.0|0.0|0.0|0.0|0.0|0.0|0.0|
|FITC|0.0|0.0|0.0|0.0|0.0|0.0|0.0|0.0|0.0|0.0|0.0|0.0|0.0|0.0|0.0|0.0|0.0|0.0|0.0|0.0|
|SparkBlue-550|0.0|0.0|0.0|0.0|0.0|0.0|0.0|0.0|0.0|0.0|0.0|0.0|0.0|0.0|0.0|0.0|0.0|0.0|0.0|0.0|
|PE|0.0|0.0|0.0|0.0|0.0|0.0|0.0|0.0|0.0|0.0|0.0|0.0|0.0|0.0|0.0|0.0|0.0|0.0|0.0|0.0|
|PE-Dazzle594|0.0|0.0|0.0|0.0|0.0|0.0|0.0|0.0|0.0|0.0|0.0|0.0|0.0|0.0|0.0|0.0|0.0|0.0|0.0|0.0|
|PE-Alexa Fluor 610|0.0|0.0|0.0|0.0|0.0|0.0|0.0|0.0|0.0|0.0|0.0|0.0|0.0|0.0|0.0|0.0|0.0|0.0|0.0|0.0|
|PE-Cy5|0.0|0.0|0.0|0.0|0.0|0.0|0.0|0.0|0.0|0.0|0.0|0.0|0.0|0.0|0.0|0.0|0.0|0.0|0.0|0.0|
|PerCP|0.0|0.0|0.0|0.1|0.1|0.0|0.0|0.0|0.0|0.0|0.0|0.0|0.0|0.0|0.0|0.0|0.0|0.0|0.0|0.0|
|PerCP-Cy5.5|0.0|0.0|0.0|0.1|0.1|0.1|0.1|0.0|0.0|0.0|0.0|0.0|0.0|0.0|0.0|0.0|0.0|0.0|0.0|0.0|
|PerCP-eFluor 710|0.0|0.0|0.0|0.0|0.0|0.0|0.0|0.1|0.0|0.0|0.0|0.0|0.0|0.0|0.0|0.0|0.0|0.0|0.0|0.0|
|PE-Alexa Fluor 700|0.0|0.0|0.0|0.0|0.0|0.0|0.0|0.0|0.0|0.0|0.0|0.0|0.0|0.0|0.0|0.0|0.0|0.0|0.0|0.0|
|PE-Cy7|0.0|0.0|0.0|0.0|0.0|0.0|0.0|0.0|0.0|0.0|0.0|0.0|0.0|0.0|0.0|0.0|0.0|0.0|0.0|0.0|
|cFluor YG584|0.0|0.0|0.0|0.0|0.0|0.0|0.0|0.0|0.0|0.0|0.0|0.0|0.0|0.0|0.0|0.0|0.0|0.0|0.0|0.0|
|PE-Fire 810|0.0|0.0|0.0|0.0|0.0|0.0|0.0|0.0|0.0|0.0|0.0|0.0|0.0|0.0|0.0|0.0|0.0|0.0|0.0|0.0|
|APC|0.0|0.0|0.0|0.0|0.0|0.0|0.0|0.0|0.0|0.0|0.0|0.0|0.0|0.0|0.0|0.0|0.0|0.0|0.0|0.0|
|Alexa Fluor 647|0.0|0.0|0.0|0.0|0.0|0.0|0.0|0.0|0.0|0.0|0.0|0.0|0.0|0.0|0.0|0.0|0.0|0.0|0.0|0.0|
|Spark NIR 685|0.0|0.0|0.0|0.0|0.0|0.0|0.0|0.0|0.0|0.0|0.0|0.0|0.0|0.0|0.0|0.0|0.0|0.0|0.0|0.0|
|APC-R700|0.0|0.0|0.0|0.0|0.0|0.0|0.0|0.0|0.0|0.0|0.0|0.0|0.0|0.0|0.0|0.0|0.0|0.0|0.0|0.0|
|APC-H7|0.0|0.0|0.0|0.0|0.0|0.0|0.0|0.0|0.0|0.0|0.0|0.0|0.0|0.0|0.1|0.0|0.0|0.0|0.0|0.0|
|APC-Fire 810|0.0|0.0|0.0|0.0|0.0|0.0|0.0|0.0|0.0|0.0|0.0|0.0|0.0|0.0|0.0|0.0|0.0|0.0|0.0|0.0|
|AF|0.0|0.0|0.0|0.0|0.0|0.0|0.0|0.0|0.0|0.0|0.0|0.0|0.0|0.0|0.0|0.0|0.0|0.0|0.0|0.0|

|Channel|V1|V2|V3|V4|V5|V6|V7|V8|V9|V10|V11|V12|V13|V14|V15|
|---|---|---|---|---|---|---|---|---|---|---|---|---|---|---|---|
|BUV395|0.0|0.0|0.0|0.0|0.0|0.0|0.0|0.0|0.0|0.0|0.0|0.0|0.0|0.0|0.0|
|LiveDeadBlue|0.3|0.3|0.2|0.2|0.1|0.1|0.1|0.1|0.0|0.0|0.0|0.0|0.0|0.0|0.0|
|BUV496|0.0|0.0|0.1|1.0|0.8|0.7|0.6|0.3|0.1|0.0|0.1|0.1|0.1|0.0|0.0|
|BUV563|0.0|0.1|0.1|0.2|0.2|0.2|0.2|0.2|0.0|0.1|0.1|0.1|0.1|0.1|0.0|
|BUV615|0.0|0.0|0.0|0.1|0.1|0.1|0.1|0.1|0.0|0.0|0.1|0.1|0.2|0.2|0.1|
|BUV661|0.0|0.0|0.0|0.0|0.0|0.0|0.0|0.0|0.0|0.0|0.0|0.0|0.0|0.0|0.0|
|BUV737|0.0|0.0|0.0|0.0|0.0|0.0|0.0|0.0|0.0|0.0|0.0|0.0|0.0|0.0|0.0|
|BUV805|0.0|0.0|0.0|0.0|0.0|0.0|0.0|0.0|0.0|0.0|0.0|0.0|0.0|0.0|0.0|
|BV421|1.0|0.5|0.2|0.1|0.1|0.1|0.0|0.0|0.0|0.0|0.0|0.0|0.0|0.0|0.0|
|eFluor450|0.5|1.0|0.5|0.4|0.3|0.2|0.2|0.1|0.0|0.0|0.0|0.0|0.0|0.0|0.0|
|BV480|0.0|0.1|0.4|1.0|0.9|0.8|0.6|0.3|0.1|0.0|0.1|0.1|0.1|0.0|0.0|
|BV510|0.0|0.1|0.2|1.0|1.0|1.0|1.0|0.7|0.1|0.1|0.3|0.3|0.2|0.2|0.1|
|PacOrange|0.0|0.0|0.0|0.5|0.6|0.8|1.0|0.8|0.2|0.2|0.5|0.5|0.4|0.4|0.1|
|BV570|0.3|0.2|0.1|0.0|0.0|0.0|0.0|0.1|0.0|0.5|1.0|0.7|0.6|0.6|0.2|
|BV605 Original|0.1|0.0|0.0|0.0|0.0|0.0|0.0|0.0|0.0|0.0|0.3|0.8|1.0|0.8|0.2|
|BV650|0.1|0.1|0.0|0.0|0.0|0.0|0.0|0.0|0.0|0.0|0.0|0.0|0.1|0.3|0.2|
|BV711|0.2|0.1|0.0|0.1|0.1|0.1|0.1|0.0|0.0|0.0|0.0|0.0|0.0|0.0|0.0|
|BV750|0.2|0.1|0.0|0.1|0.0|0.0|0.0|0.0|0.0|0.0|0.0|0.0|0.0|0.0|0.0|
|BV785|0.3|0.2|0.1|0.1|0.1|0.1|0.1|0.0|0.0|0.0|0.0|0.0|0.0|0.0|0.0|
|BB515|0.1|0.2|0.1|0.5|0.4|0.4|0.4|0.3|0.0|0.1|0.2|0.1|0.1|0.1|0.0|
|FITC|0.0|0.0|0.0|0.1|0.1|0.1|0.1|0.1|0.0|0.0|0.0|0.0|0.0|0.0|0.0|
|SparkBlue-550|0.1|0.1|0.1|0.4|0.4|0.5|0.8|0.6|0.1|0.1|0.3|0.2|0.2|0.2|0.1|
|PE|0.0|0.0|0.0|0.0|0.0|0.0|0.0|0.0|0.0|0.0|0.1|0.0|0.0|0.0|0.0|
|PE-Dazzle594|0.0|0.0|0.0|0.0|0.0|0.0|0.0|0.0|0.0|0.0|0.0|0.1|0.1|0.1|0.0|
|PE-Alexa Fluor 610|0.0|0.0|0.0|0.0|0.0|0.0|0.0|0.0|0.0|0.0|0.0|0.0|0.0|0.1|0.1|
|PE-Cy5|0.0|0.0|0.0|0.0|0.0|0.0|0.0|0.0|0.0|0.0|0.0|0.0|0.0|0.0|0.0|
|PerCP|0.0|0.0|0.0|0.0|0.0|0.0|0.0|0.0|0.0|0.0|0.0|0.0|0.0|0.0|0.0|
|PerCP-Cy5.5|0.0|0.0|0.0|0.0|0.0|0.0|0.0|0.0|0.0|0.0|0.0|0.0|0.0|0.0|0.0|
|PerCP-eFluor 710|0.0|0.0|0.0|0.1|0.1|0.1|0.1|0.0|0.0|0.0|0.0|0.0|0.0|0.0|0.0|
|PE-Alexa Fluor 700|0.0|0.0|0.0|0.0|0.0|0.0|0.0|0.0|0.0|0.0|0.1|0.0|0.0|0.0|0.0|
|PE-Cy7|0.0|0.0|0.0|0.0|0.0|0.0|0.0|0.0|0.0|0.0|0.0|0.0|0.0|0.0|0.0|
|cFluor YG584|0.0|0.0|0.0|0.0|0.0|0.0|0.0|0.0|0.0|0.0|0.0|0.0|0.0|0.0|0.0|
|PE-Fire 810|0.0|0.0|0.0|0.0|0.0|0.0|0.0|0.0|0.0|0.0|0.1|0.0|0.0|0.0|0.0|
|APC|0.0|0.0|0.0|0.0|0.0|0.0|0.0|0.0|0.0|0.0|0.0|0.0|0.0|0.0|0.0|
|Alexa Fluor 647|0.0|0.0|0.0|0.0|0.0|0.0|0.0|0.0|0.0|0.0|0.0|0.0|0.0|0.0|0.0|
|Spark NIR 685|0.0|0.0|0.0|0.2|0.1|0.1|0.1|0.0|0.0|0.0|0.0|0.0|0.0|0.0|0.0|
|APC-R700|0.0|0.0|0.0|0.0|0.0|0.0|0.0|0.0|0.0|0.0|0.0|0.0|0.0|0.0|0.0|
|APC-H7|0.0|0.0|0.0|-0.1|-0.1|-0.1|0.0|0.0|0.0|0.0|0.0|0.0|0.0|0.0|0.0|
|APC-Fire 810|0.0|0.0|0.0|0.0|0.0|0.0|0.0|0.0|0.0|0.0|0.0|0.0|0.0|0.0|0.0|
|AF|0.2|0.3|0.3|1.0|0.9|0.9|1.0|0.7|0.1|0.2|0.4|0.3|0.3|0.3|0.1|

|Channel|V16|V17|V18|V19|V20|V21|V22|V23|V24|V25|V26|V27|V28|V29|V30|V31|V32|V33|V34|V35|
|---|---|---|---|---|---|---|---|---|---|---|---|---|---|---|---|---|---|---|---|---|
|BUV395|0.0|0.0|0.0|0.0|0.0|0.0|0.0|0.0|0.0|0.0|0.0|0.0|0.0|0.0|0.0|0.0|0.0|0.0|0.0|0.0|
|LiveDeadBlue|0.0|0.0|0.0|0.0|0.0|0.0|0.0|0.0|0.0|0.0|0.0|0.0|0.0|0.0|0.0|0.0|0.0|0.0|0.0|0.0|
|BUV496|0.0|0.0|0.0|0.0|0.0|0.0|0.0|0.0|0.0|0.0|0.0|0.0|0.0|0.0|0.0|0.0|0.0|0.0|0.0|0.0|
|BUV563|0.0|0.0|0.0|0.0|0.0|0.0|0.0|0.0|0.0|0.0|0.0|0.0|0.0|0.0|0.0|0.0|0.0|0.0|0.0|0.0|
|BUV615|0.0|0.1|0.1|0.1|0.1|0.1|0.0|0.0|0.0|0.0|0.0|0.0|0.0|0.0|0.0|0.0|0.0|0.0|0.0|0.0|
|BUV661|0.0|0.2|0.2|0.1|0.1|0.1|0.1|0.0|0.0|0.0|0.0|0.0|0.0|0.0|0.0|0.0|0.0|0.0|0.0|0.0|
|BUV737|0.0|0.0|0.0|0.0|0.0|0.0|0.1|0.1|0.2|0.2|0.2|0.1|0.1|0.1|0.1|0.0|0.0|0.0|0.0|0.0|
|BUV805|0.0|0.0|0.0|0.0|0.0|0.0|0.0|0.0|0.0|0.0|0.0|0.0|0.0|0.1|0.1|0.1|0.1|0.1|0.0|0.0|
|BV421|0.0|0.0|0.0|0.0|0.0|0.0|0.0|0.0|0.0|0.0|0.0|0.0|0.0|0.0|0.0|0.0|0.0|0.0|0.0|0.0|
|eFluor450|0.0|0.0|0.0|0.0|0.0|0.0|0.0|0.0|0.0|0.0|0.0|0.0|0.0|0.0|0.0|0.0|0.0|0.0|0.0|0.0|
|BV480|0.0|0.0|0.0|0.0|0.0|0.0|0.0|0.0|0.0|0.0|0.0|0.0|0.0|0.0|0.0|0.0|0.0|0.0|0.0|0.0|
|BV510|0.0|0.1|0.1|0.0|0.0|0.0|0.0|0.0|0.0|0.0|0.0|0.0|0.0|0.0|0.0|0.0|0.0|0.0|0.0|0.0|
|PacOrange|0.0|0.1|0.1|0.1|0.1|0.1|0.0|0.0|0.0|0.0|0.0|0.0|0.0|0.0|0.0|0.0|0.0|0.0|0.0|0.0|
|BV570|0.0|0.2|0.2|0.1|0.1|0.1|0.0|0.0|0.0|0.0|0.0|0.0|0.0|0.0|0.0|0.0|0.0|0.0|0.0|0.0|
|BV605 Original|0.1|0.4|0.4|0.3|0.2|0.1|0.1|0.1|0.1|0.1|0.0|0.0|0.0|0.0|0.0|0.0|0.0|0.0|0.0|0.0|
|BV650|0.2|1.0|1.0|0.7|0.5|0.4|0.3|0.2|0.2|0.1|0.1|0.1|0.0|0.0|0.0|0.0|0.0|0.0|0.0|0.0|
|BV711|0.0|0.0|0.0|0.1|0.3|0.6|0.9|1.0|0.8|0.5|0.4|0.3|0.2|0.2|0.1|0.1|0.1|0.1|0.0|0.0|
|BV750|0.0|0.0|0.0|0.0|0.0|0.0|0.1|0.2|0.4|0.8|1.0|0.9|0.6|0.4|0.3|0.2|0.2|0.1|0.1|0.1|
|BV785|0.0|0.0|0.0|0.0|0.0|0.0|0.0|0.0|0.1|0.1|0.4|0.6|0.8|1.0|0.9|0.7|0.5|0.3|0.1|0.1|
|BB515|0.0|0.1|0.0|0.0|0.0|0.0|0.0|0.0|0.0|0.0|0.0|0.0|0.0|0.0|0.0|0.0|0.0|0.0|0.0|0.0|
|FITC|0.0|0.0|0.0|0.0|0.0|0.0|0.0|0.0|0.0|0.0|0.0|0.0|0.0|0.0|0.0|0.0|0.0|0.0|0.0|0.0|
|SparkBlue-550|0.0|0.1|0.1|0.1|0.1|0.0|0.0|0.0|0.0|0.0|0.0|0.0|0.0|0.0|0.0|0.0|0.0|0.0|0.0|0.0|
|PE|0.0|0.0|0.0|0.0|0.0|0.0|0.0|0.0|0.0|0.0|0.0|0.0|0.0|0.0|0.0|0.0|0.0|0.0|0.0|0.0|
|PE-Dazzle594|0.0|0.0|0.0|0.0|0.0|0.0|0.0|0.0|0.0|0.0|0.0|0.0|0.0|0.0|0.0|0.0|0.0|0.0|0.0|0.0|
|PE-Alexa Fluor 610|0.0|0.1|0.1|0.0|0.0|0.0|0.0|0.0|0.0|0.0|0.0|0.0|0.0|0.0|0.0|0.0|0.0|0.0|0.0|0.0|
|PE-Cy5|0.0|0.0|0.1|0.1|0.1|0.0|0.0|0.0|0.0|0.0|0.0|0.0|0.0|0.0|0.0|0.0|0.0|0.0|0.0|0.0|
|PerCP|0.0|0.0|0.3|1.0|0.8|0.3|0.1|0.1|0.1|0.1|0.1|0.1|0.0|0.0|0.0|0.0|0.0|0.0|0.0|0.0|
|PerCP-Cy5.5|0.0|0.0|0.3|0.9|1.0|0.9|0.7|0.6|0.4|0.3|0.3|0.2|0.2|0.1|0.1|0.1|0.0|0.0|0.0|0.0|
|PerCP-eFluor 710|0.0|0.0|0.1|0.2|0.4|0.7|1.0|1.0|0.7|0.5|0.3|0.2|0.2|0.2|0.2|0.1|0.1|0.1|0.0|0.0|
|PE-Alexa Fluor 700|0.0|0.0|0.0|0.0|0.0|0.0|0.1|0.1|0.1|0.1|0.1|0.0|0.0|0.0|0.0|0.0|0.0|0.0|0.0|0.0|
|PE-Cy7|0.0|0.0|0.0|0.0|0.0|0.0|0.0|0.0|0.0|0.0|0.0|0.0|0.1|0.1|0.1|0.0|0.0|0.0|0.0|0.0|
|cFluor YG584|0.0|0.0|0.0|0.0|0.0|0.0|0.0|0.0|0.0|0.0|0.0|0.0|0.0|0.0|0.0|0.0|0.0|0.0|0.0|0.0|
|PE-Fire 810|0.0|0.0|0.0|0.0|0.0|0.0|0.0|0.0|0.0|0.0|0.0|0.0|0.0|0.0|0.0|0.1|0.1|0.0|0.0|0.0|
|APC|0.0|0.1|0.2|0.1|0.1|0.0|0.0|0.0|0.0|0.0|0.0|0.0|0.0|0.0|0.0|0.0|0.0|0.0|0.0|0.0|
|Alexa Fluor 647|0.0|0.0|0.0|0.0|0.0|0.0|0.0|0.0|0.0|0.0|0.0|0.0|0.0|0.0|0.0|0.0|0.0|0.0|0.0|0.0|
|Spark NIR 685|0.0|0.0|0.0|0.0|0.1|0.1|0.0|0.0|0.0|0.0|0.0|0.0|0.0|0.0|0.0|0.0|0.0|0.0|0.0|0.0|
|APC-R700|0.0|0.0|0.0|0.0|0.1|0.1|0.2|0.2|0.1|0.1|0.1|0.0|0.0|0.0|0.0|0.0|0.0|0.0|0.0|0.0|
|APC-H7|0.0|0.0|0.0|0.0|0.0|0.0|0.0|0.0|0.0|0.0|0.0|0.1|0.1|0.2|0.2|0.1|0.1|0.1|0.0|0.0|
|APC-Fire 810|0.0|0.0|0.0|0.0|0.0|0.0|0.0|0.0|0.0|0.0|0.0|0.0|0.0|0.1|0.1|0.2|0.2|0.2|0.1|0.1|
|AF|0.0|0.1|0.1|0.1|0.1|0.1|0.1|0.1|0.1|0.1|0.1|0.1|0.1|0.1|0.0|0.0|0.0|0.0|0.0|0.0|

|Channel|B4|B5|B6|B7|B8|B9|B10|B11|B12|B13|B14|B15|B16|
|---|---|---|---|---|---|---|---|---|---|---|---|---|---|
|BUV395|0.0|0.0|0.0|0.0|0.0|0.0|0.0|0.0|0.0|0.0|0.0|0.0|0.0|
|LiveDeadBlue|0.0|0.0|0.0|0.0|0.0|0.0|0.0|0.0|0.0|0.0|0.0|0.0|0.0|
|BUV496|0.1|0.1|0.1|0.0|0.0|0.0|0.0|0.0|0.0|0.0|0.0|0.0|0.0|
|BUV563|0.0|0.0|0.0|0.1|0.2|0.1|0.1|0.3|0.2|0.1|0.1|0.0|0.0|
|BUV615|0.0|0.0|0.1|0.1|0.0|0.0|0.0|0.0|0.0|0.1|0.0|0.0|0.0|
|BUV661|0.0|0.0|0.0|0.0|0.0|0.0|0.0|0.0|0.0|0.0|0.0|0.0|0.0|
|BUV737|0.0|0.0|0.0|0.0|0.0|0.0|0.0|0.0|0.0|0.0|0.0|0.0|0.0|
|BUV805|0.0|0.0|0.0|0.0|0.0|0.0|0.0|0.0|0.0|0.0|0.0|0.0|0.0|
|BV421|0.0|0.0|0.0|0.0|0.0|0.0|0.0|0.0|0.0|0.0|0.0|0.0|0.0|
|eFluor450|0.0|0.0|0.0|0.0|0.0|0.0|0.0|0.0|0.0|0.0|0.0|0.0|0.0|
|BV480|0.0|0.0|0.0|0.0|0.0|0.0|0.0|0.0|0.0|0.0|0.0|0.0|0.0|
|BV510|0.0|0.0|0.0|0.0|0.0|0.0|0.0|0.0|0.0|0.0|0.0|0.0|0.0|
|PacOrange|0.0|0.0|0.0|0.0|0.0|0.0|0.0|0.0|0.0|0.0|0.0|0.0|0.0|
|BV570|0.0|0.0|0.0|0.0|0.0|0.0|0.0|0.1|0.0|0.0|0.0|0.0|0.0|
|BV605 Original|0.0|0.0|0.0|0.0|0.0|0.0|0.0|0.0|0.0|0.0|0.0|0.0|0.0|
|BV650|0.0|0.0|0.0|0.0|0.0|0.0|0.0|0.0|0.0|0.0|0.0|0.0|0.0|
|BV711|0.0|0.0|0.0|0.0|0.0|0.0|0.0|0.0|0.0|0.0|0.0|0.0|0.0|
|BV750|0.0|0.0|0.0|0.0|0.0|0.0|0.0|0.0|0.0|0.0|0.0|0.0|0.0|
|BV785|0.0|0.0|0.0|0.0|0.0|0.0|0.0|0.0|0.0|0.0|0.0|0.0|0.0|
|BB515|0.8|1.0|1.0|0.7|0.4|0.1|0.1|0.2|0.1|0.1|0.1|0.0|0.0|
|FITC|0.5|0.8|1.0|0.8|0.5|0.1|0.1|0.2|0.1|0.1|0.0|0.0|0.0|
|SparkBlue-550|0.1|0.1|0.5|1.0|0.9|0.2|0.1|0.4|0.4|0.3|0.2|0.1|0.0|
|PE|0.0|0.0|0.0|0.0|0.0|0.0|0.2|0.4|0.2|0.1|0.1|0.0|0.0|
|PE-Dazzle594|0.0|0.0|0.0|0.0|0.0|0.0|0.0|0.1|0.2|0.4|0.4|0.2|0.0|
|PE-Alexa Fluor 610|0.0|0.0|0.0|0.0|0.0|0.0|0.0|0.0|0.0|0.2|0.4|0.2|0.0|
|PE-Cy5|0.0|0.0|0.0|0.0|0.0|0.0|0.0|0.0|0.0|0.0|0.0|0.0|0.0|
|PerCP|0.0|0.0|0.0|0.0|0.0|0.0|0.0|0.0|0.0|0.0|0.0|0.0|0.0|
|PerCP-Cy5.5|0.0|0.0|0.0|0.0|0.0|0.0|0.0|0.0|0.0|0.0|0.0|0.0|0.0|
|PerCP-eFluor 710|0.0|0.0|0.0|0.0|0.0|0.0|0.0|0.0|0.0|0.0|0.0|0.0|0.0|
|PE-Alexa Fluor 700|0.0|0.0|0.0|0.0|0.0|0.0|0.1|0.3|0.2|0.1|0.1|0.0|0.0|
|PE-Cy7|0.0|0.0|0.0|0.0|0.0|0.0|0.0|0.0|0.0|0.0|0.0|0.0|0.0|
|cFluor YG584|0.0|0.0|0.0|0.0|0.0|0.0|0.0|0.0|0.0|0.0|0.0|0.0|0.0|
|PE-Fire 810|0.0|0.0|0.0|0.0|0.0|0.0|0.1|0.3|0.2|0.1|0.1|0.0|0.0|
|APC|0.0|0.0|0.0|0.0|0.0|0.0|0.0|0.0|0.0|0.0|0.0|0.0|0.0|
|Alexa Fluor 647|0.0|0.0|0.0|0.0|0.0|0.0|0.0|0.0|0.0|0.0|0.0|0.0|0.0|
|Spark NIR 685|0.0|0.0|0.0|0.0|0.0|0.0|0.0|0.0|0.0|0.0|0.0|0.0|0.0|
|APC-R700|0.0|0.0|0.0|0.0|0.0|0.0|0.0|0.0|0.0|0.0|0.0|0.0|0.0|
|APC-H7|0.0|0.0|0.0|0.0|0.0|0.0|0.0|0.0|0.0|0.0|0.0|0.0|0.0|
|APC-Fire 810|0.0|0.0|0.0|0.0|0.0|0.0|0.0|0.0|0.0|0.0|0.0|0.0|0.0|
|AF|0.1|0.2|0.2|0.2|0.2|0.0|0.1|0.2|0.2|0.1|0.1|0.0|0.0|

|Channel|B17|B18|B19|B20|B21|B22|B23|B24|B25|B26|B27|B28|B29|B30|B31|B32|B33|B34|B35|
|---|---|---|---|---|---|---|---|---|---|---|---|---|---|---|---|---|---|---|---|
|BUV395|0.0|0.0|0.0|0.0|0.0|0.0|0.0|0.0|0.0|0.0|0.0|0.0|0.0|0.0|0.0|0.0|0.0|0.0|0.0|
|LiveDeadBlue|0.0|0.0|0.0|0.0|0.0|0.0|0.0|0.0|0.0|0.0|0.0|0.0|0.0|0.0|0.0|0.0|0.0|0.0|0.0|
|BUV496|0.0|0.0|0.0|0.0|0.0|0.0|0.0|0.0|0.0|0.0|0.0|0.0|0.0|0.0|0.0|0.0|0.0|0.0|0.0|
|BUV563|0.0|0.0|0.0|0.0|0.0|0.0|0.0|0.0|0.0|0.0|0.0|0.0|0.0|0.0|0.0|0.0|0.0|0.0|0.0|
|BUV615|0.0|0.0|0.0|0.0|0.0|0.0|0.0|0.0|0.0|0.0|0.0|0.0|0.0|0.0|0.0|0.0|0.0|0.0|0.0|
|BUV661|0.0|0.0|0.0|0.0|0.0|0.0|0.0|0.0|0.0|0.0|0.0|0.0|0.0|0.0|0.0|0.0|0.0|0.0|0.0|
|BUV737|0.0|0.0|0.0|0.0|0.0|0.1|0.1|0.3|0.3|0.2|0.1|0.1|0.1|0.1|0.1|0.0|0.0|0.0|0.0|
|BUV805|0.0|0.0|0.0|0.0|0.0|0.0|0.0|0.0|0.0|0.0|0.0|0.0|0.0|0.0|0.0|0.0|0.0|0.0|0.0|
|BV421|0.0|0.0|0.0|0.0|0.0|0.0|0.0|0.0|0.0|0.0|0.0|0.0|0.0|0.0|0.0|0.0|0.0|0.0|0.0|
|eFluor450|0.0|0.0|0.0|0.0|0.0|0.0|0.0|0.0|0.0|0.0|0.0|0.0|0.0|0.0|0.0|0.0|0.0|0.0|0.0|
|BV480|0.0|0.0|0.0|0.0|0.0|0.0|0.0|0.0|0.0|0.0|0.0|0.0|0.0|0.0|0.0|0.0|0.0|0.0|0.0|
|BV510|0.0|0.0|0.0|0.0|0.0|0.0|0.0|0.0|0.0|0.0|0.0|0.0|0.0|0.0|0.0|0.0|0.0|0.0|0.0|
|PacOrange|0.0|0.0|0.0|0.0|0.0|0.0|0.0|0.0|0.0|0.0|0.0|0.0|0.0|0.0|0.0|0.0|0.0|0.0|0.0|
|BV570|0.0|0.0|0.0|0.0|0.0|0.0|0.0|0.0|0.0|0.0|0.0|0.0|0.0|0.0|0.0|0.0|0.0|0.0|0.0|
|BV605 Original|0.0|0.0|0.0|0.0|0.0|0.0|0.0|0.0|0.0|0.0|0.0|0.0|0.0|0.0|0.0|0.0|0.0|0.0|0.0|
|BV650|0.0|0.0|0.0|0.0|0.0|0.0|0.0|0.0|0.0|0.0|0.0|0.0|0.0|0.0|0.0|0.0|0.0|0.0|0.0|
|BV711|0.0|0.0|0.0|0.0|0.0|0.0|0.0|0.0|0.0|0.0|0.0|0.0|0.0|0.0|0.0|0.0|0.0|0.0|0.0|
|BV750|0.0|0.0|0.0|0.0|0.0|0.0|0.0|0.0|0.0|0.0|0.0|0.0|0.0|0.0|0.0|0.0|0.0|0.0|0.0|
|BV785|0.0|0.0|0.0|0.0|0.0|0.0|0.0|0.0|0.0|0.0|0.0|0.0|0.0|0.0|0.0|0.0|0.0|0.0|0.0|
|BB515|0.0|0.0|0.0|0.0|0.0|0.0|0.0|0.0|0.0|0.0|0.0|0.0|0.0|0.0|0.0|0.0|0.0|0.0|0.0|
|FITC|0.0|0.0|0.0|0.0|0.0|0.0|0.0|0.0|0.0|0.0|0.0|0.0|0.0|0.0|0.0|0.0|0.0|0.0|0.0|
|SparkBlue-550|0.1|0.1|0.1|0.0|0.0|0.0|0.0|0.0|0.0|0.0|0.0|0.0|0.0|0.0|0.0|0.0|0.0|0.0|0.0|
|PE|0.0|0.0|0.0|0.0|0.0|0.0|0.0|0.0|0.0|0.0|0.0|0.0|0.0|0.0|0.0|0.0|0.0|0.0|0.0|
|PE-Dazzle594|0.1|0.1|0.1|0.1|0.0|0.0|0.0|0.0|0.0|0.0|0.0|0.0|0.0|0.0|0.0|0.0|0.0|0.0|0.0|
|PE-Alexa Fluor 610|0.2|0.2|0.2|0.1|0.1|0.1|0.1|0.0|0.0|0.0|0.0|0.0|0.0|0.0|0.0|0.0|0.0|0.0|0.0|
|PE-Cy5|0.2|0.4|0.4|0.3|0.2|0.1|0.1|0.1|0.1|0.1|0.0|0.0|0.0|0.0|0.0|0.0|0.0|0.0|0.0|
|PerCP|0.0|0.0|0.2|0.2|0.1|0.0|0.0|0.0|0.0|0.0|0.0|0.0|0.0|0.0|0.0|0.0|0.0|0.0|0.0|
|PerCP-Cy5.5|0.0|0.1|0.3|0.3|0.3|0.3|0.2|0.1|0.1|0.1|0.1|0.1|0.1|0.0|0.0|0.0|0.0|0.0|0.0|
|PerCP-eFluor 710|0.0|0.0|0.1|0.2|0.4|0.5|0.5|0.4|0.3|0.2|0.1|0.1|0.1|0.1|0.1|0.1|0.0|0.0|0.0|
|PE-Alexa Fluor 700|0.0|0.0|0.0|0.1|0.1|0.3|0.4|0.3|0.3|0.2|0.1|0.1|0.1|0.1|0.0|0.0|0.0|0.0|0.0|
|PE-Cy7|0.0|0.0|0.0|0.0|0.0|0.0|0.0|0.0|0.0|0.1|0.2|0.3|0.4|0.3|0.2|0.1|0.1|0.1|0.0|
|cFluor YG584|0.0|0.0|0.0|0.0|0.0|0.0|0.0|0.0|0.0|0.0|0.0|0.0|0.0|0.0|0.0|0.0|0.0|0.0|0.0|
|PE-Fire 810|0.0|0.0|0.0|0.0|0.0|0.0|0.0|0.0|0.0|0.0|0.0|0.0|0.1|0.2|0.2|0.3|0.2|0.2|0.1|
|APC|0.0|0.0|0.0|0.0|0.0|0.0|0.0|0.0|0.0|0.0|0.0|0.0|0.0|0.0|0.0|0.0|0.0|0.0|0.0|
|Alexa Fluor 647|0.0|0.0|0.0|0.0|0.0|0.0|0.0|0.0|0.0|0.0|0.0|0.0|0.0|0.0|0.0|0.0|0.0|0.0|0.0|
|Spark NIR 685|0.0|0.0|0.0|0.0|0.0|0.0|0.0|0.0|0.0|0.0|0.0|0.0|0.0|0.0|0.0|0.0|0.0|0.0|0.0|
|APC-R700|0.0|0.0|0.0|0.0|0.0|0.0|0.0|0.0|0.0|0.0|0.0|0.0|0.0|0.0|0.0|0.0|0.0|0.0|0.0|
|APC-H7|0.0|0.0|0.0|0.0|0.0|0.0|0.0|0.0|0.0|0.0|0.0|0.0|0.0|0.0|0.0|0.0|0.0|0.0|0.0|
|APC-Fire 810|0.0|0.0|0.0|0.0|0.0|0.0|0.0|0.0|0.0|0.0|0.0|0.0|0.0|0.0|0.0|0.0|0.0|0.0|0.0|
|AF|0.0|0.0|0.0|0.0|0.0|0.0|0.0|0.0|0.0|0.0|0.0|0.0|0.0|0.0|0.0|0.0|0.0|0.0|0.0|

|Channel|YG10|YG11|YG12|YG13|YG14|YG15|YG16|YG17|YG18|YG19|YG20|YG21|YG22|
|---|---|---|---|---|---|---|---|---|---|---|---|---|---|
|BUV395|0.0|0.0|0.0|0.0|0.0|0.0|0.0|0.0|0.0|0.0|0.0|0.0|0.0|
|LiveDeadBlue|0.0|0.0|0.0|0.0|0.0|0.0|0.0|0.0|0.0|0.0|0.0|0.0|0.0|
|BUV496|0.0|0.0|0.0|0.0|0.0|0.0|0.0|0.0|0.0|0.0|0.0|0.0|0.0|
|BUV563|1.0|1.0|0.6|0.4|0.3|0.1|0.0|0.1|0.1|0.1|0.0|0.0|0.0|
|BUV615|0.1|0.2|0.5|0.9|1.0|0.4|0.0|0.2|0.3|0.2|0.2|0.1|0.1|
|BUV661|0.0|0.0|0.0|0.0|0.0|0.0|0.0|0.3|0.5|0.4|0.3|0.2|0.2|
|BUV737|0.0|0.0|0.0|0.0|0.0|0.0|0.0|0.0|0.0|0.0|0.0|0.0|0.0|
|BUV805|0.0|0.0|0.0|0.0|0.0|0.0|0.0|0.0|0.0|0.0|0.0|0.0|0.0|
|BV421|0.0|0.0|0.0|0.0|0.0|0.0|0.0|0.0|0.0|0.0|0.0|0.0|0.0|
|eFluor450|0.0|0.0|0.0|0.0|0.0|0.0|0.0|0.0|0.0|0.0|0.0|0.0|0.0|
|BV480|0.0|0.0|0.0|0.0|0.0|0.0|0.0|0.0|0.0|0.0|0.0|0.0|0.0|
|BV510|0.0|0.0|0.0|0.0|0.0|0.0|0.0|0.0|0.0|0.0|0.0|0.0|0.0|
|PacOrange|0.0|0.0|0.0|0.0|0.0|0.0|0.0|0.0|0.0|0.0|0.0|0.0|0.0|
|BV570|0.5|0.5|0.3|0.2|0.2|0.1|0.0|0.0|0.0|0.0|0.0|0.0|0.0|
|BV605 Original|0.0|0.1|0.2|0.3|0.2|0.1|0.0|0.1|0.1|0.1|0.1|0.0|0.0|
|BV650|0.0|0.0|0.0|0.0|0.0|0.0|0.0|0.1|0.1|0.1|0.0|0.0|0.0|
|BV711|0.0|0.0|0.0|0.0|0.0|0.0|0.0|0.0|0.0|0.0|0.0|0.0|0.0|
|BV750|0.0|0.0|0.0|0.0|0.0|0.0|0.0|0.0|0.0|0.0|0.0|0.0|0.0|
|BV785|0.0|0.0|0.0|0.0|0.0|0.0|0.0|0.0|0.0|0.0|0.0|0.0|0.0|
|BB515|0.0|0.0|0.0|0.0|0.0|0.0|0.0|0.0|0.0|0.0|0.0|0.0|0.0|
|FITC|0.0|0.0|0.0|0.0|0.0|0.0|0.0|0.0|0.0|0.0|0.0|0.0|0.0|
|SparkBlue-550|0.0|0.1|0.0|0.0|0.0|0.0|0.0|0.0|0.0|0.0|0.0|0.0|0.0|
|PE|1.0|1.0|0.5|0.3|0.2|0.1|0.0|0.0|0.0|0.0|0.0|0.0|0.0|
|PE-Dazzle594|0.1|0.2|0.4|0.8|1.0|0.4|0.0|0.2|0.2|0.2|0.2|0.1|0.1|
|PE-Alexa Fluor 610|0.1|0.1|0.1|0.3|1.0|0.6|0.1|0.5|0.5|0.4|0.3|0.3|0.2|
|PE-Cy5|0.0|0.0|0.0|0.0|0.0|0.0|0.0|0.4|0.9|1.0|0.8|0.5|0.3|
|PerCP|0.0|0.0|0.0|0.0|0.0|0.0|0.0|0.0|0.1|0.3|0.3|0.1|0.1|
|PerCP-Cy5.5|0.0|0.0|0.0|0.0|0.0|0.0|0.0|0.0|0.1|0.3|0.4|0.4|0.3|
|PerCP-eFluor 710|0.0|0.0|0.0|0.0|0.0|0.0|0.0|0.0|0.0|0.1|0.2|0.3|0.4|
|PE-Alexa Fluor 700|0.9|0.9|0.4|0.3|0.2|0.1|0.0|0.0|0.1|0.1|0.2|0.4|0.7|
|PE-Cy7|0.1|0.1|0.0|0.0|0.0|0.0|0.0|0.0|0.0|0.0|0.0|0.0|0.0|
|cFluor YG584|0.7|1.0|0.7|0.4|0.3|0.1|0.0|0.1|0.1|0.1|0.0|0.0|0.0|
|PE-Fire 810|1.0|1.0|0.5|0.3|0.2|0.1|0.0|0.1|0.1|0.0|0.1|0.1|0.1|
|APC|0.0|0.0|0.0|0.0|0.0|0.0|0.0|0.3|0.6|0.5|0.3|0.2|0.1|
|Alexa Fluor 647|0.0|0.0|0.0|0.0|0.0|0.0|0.0|0.1|0.2|0.2|0.2|0.1|0.1|
|Spark NIR 685|0.0|0.0|0.0|0.0|0.0|0.0|0.0|0.0|0.1|0.2|0.4|0.3|0.2|
|APC-R700|0.0|0.0|0.0|0.0|0.0|0.0|0.0|0.0|0.0|0.1|0.2|0.4|0.6|
|APC-H7|0.0|0.0|0.0|0.0|0.0|0.0|0.0|0.0|0.0|0.0|0.0|0.0|0.0|
|APC-Fire 810|0.0|0.0|0.0|0.0|0.0|0.0|0.0|0.1|0.1|0.1|0.1|0.0|0.0|
|AF|0.1|0.1|0.1|0.1|0.1|0.0|0.0|0.0|0.1|0.1|0.0|0.0|0.1|

|Channel|YG23|YG24|YG25|YG26|YG27|YG28|YG29|YG30|YG31|YG32|YG33|YG34|YG35|
|---|---|---|---|---|---|---|---|---|---|---|---|---|---|
|BUV395|0.0|0.0|0.0|0.0|0.0|0.0|0.0|0.0|0.0|0.0|0.0|0.0|0.0|
|LiveDeadBlue|0.0|0.0|0.0|0.0|0.0|0.0|0.0|0.0|0.0|0.0|0.0|0.0|0.0|
|BUV496|0.0|0.0|0.0|0.0|0.0|0.0|0.0|0.0|0.0|0.0|0.0|0.0|0.0|
|BUV563|0.0|0.0|0.0|0.0|0.0|0.0|0.0|0.0|0.0|0.0|0.0|0.0|0.0|
|BUV615|0.1|0.1|0.0|0.0|0.0|0.0|0.0|0.0|0.0|0.0|0.0|0.0|0.0|
|BUV661|0.1|0.1|0.1|0.1|0.0|0.0|0.0|0.0|0.0|0.0|0.0|0.0|0.0|
|BUV737|0.1|0.1|0.1|0.1|0.1|0.0|0.0|0.0|0.0|0.0|0.0|0.0|0.0|
|BUV805|0.0|0.0|0.0|0.0|0.0|0.0|0.0|0.0|0.0|0.0|0.0|0.0|0.0|
|BV421|0.0|0.0|0.0|0.0|0.0|0.0|0.0|0.0|0.0|0.0|0.0|0.0|0.0|
|eFluor450|0.0|0.0|0.0|0.0|0.0|0.0|0.0|0.0|0.0|0.0|0.0|0.0|0.0|
|BV480|0.0|0.0|0.0|0.0|0.0|0.0|0.0|0.0|0.0|0.0|0.0|0.0|0.0|
|BV510|0.0|0.0|0.0|0.0|0.0|0.0|0.0|0.0|0.0|0.0|0.0|0.0|0.0|
|PacOrange|0.0|0.0|0.0|0.0|0.0|0.0|0.0|0.0|0.0|0.0|0.0|0.0|0.0|
|BV570|0.0|0.0|0.0|0.0|0.0|0.0|0.0|0.0|0.0|0.0|0.0|0.0|0.0|
|BV605 Original|0.0|0.0|0.0|0.0|0.0|0.0|0.0|0.0|0.0|0.0|0.0|0.0|0.0|
|BV650|0.0|0.0|0.0|0.0|0.0|0.0|0.0|0.0|0.0|0.0|0.0|0.0|0.0|
|BV711|0.0|0.0|0.0|0.0|0.0|0.0|0.0|0.0|0.0|0.0|0.0|0.0|0.0|
|BV750|0.0|0.0|0.0|0.0|0.0|0.0|0.0|0.0|0.0|0.0|0.0|0.0|0.0|
|BV785|0.0|0.0|0.0|0.0|0.0|0.0|0.0|0.0|0.0|0.0|0.0|0.0|0.0|
|BB515|0.0|0.0|0.0|0.0|0.0|0.0|0.0|0.0|0.0|0.0|0.0|0.0|0.0|
|FITC|0.0|0.0|0.0|0.0|0.0|0.0|0.0|0.0|0.0|0.0|0.0|0.0|0.0|
|SparkBlue-550|0.0|0.0|0.0|0.0|0.0|0.0|0.0|0.0|0.0|0.0|0.0|0.0|0.0|
|PE|0.0|0.0|0.0|0.0|0.0|0.0|0.0|0.0|0.0|0.0|0.0|0.0|0.0|
|PE-Dazzle594|0.1|0.0|0.0|0.0|0.0|0.0|0.0|0.0|0.0|0.0|0.0|0.0|0.0|
|PE-Alexa Fluor 610|0.2|0.1|0.1|0.1|0.0|0.0|0.0|0.0|0.0|0.0|0.0|0.0|0.0|
|PE-Cy5|0.3|0.2|0.2|0.2|0.1|0.1|0.1|0.0|0.0|0.0|0.0|0.0|0.0|
|PerCP|0.0|0.1|0.1|0.1|0.0|0.0|0.0|0.0|0.0|0.0|0.0|0.0|0.0|
|PerCP-Cy5.5|0.2|0.2|0.1|0.1|0.1|0.1|0.1|0.0|0.0|0.0|0.0|0.0|0.0|
|PerCP-eFluor 710|0.4|0.3|0.2|0.2|0.1|0.1|0.1|0.1|0.1|0.0|0.0|0.0|0.0|
|PE-Alexa Fluor 700|1.0|1.0|0.8|0.5|0.3|0.2|0.2|0.2|0.1|0.1|0.1|0.1|0.0|
|PE-Cy7|0.0|0.0|0.1|0.3|0.5|0.9|1.0|0.9|0.6|0.4|0.3|0.2|0.1|
|cFluor YG584|0.0|0.0|0.0|0.0|0.0|0.0|0.0|0.0|0.0|0.0|0.0|0.0|0.0|
|PE-Fire 810|0.0|0.0|0.0|0.0|0.1|0.1|0.3|0.5|0.6|0.7|0.6|0.4|0.3|
|APC|0.1|0.1|0.1|0.1|0.0|0.0|0.0|0.0|0.0|0.0|0.0|0.0|0.0|
|Alexa Fluor 647|0.1|0.1|0.1|0.0|0.0|0.0|0.0|0.0|0.0|0.0|0.0|0.0|0.0|
|Spark NIR 685|0.2|0.1|0.1|0.1|0.1|0.1|0.0|0.0|0.0|0.0|0.0|0.0|0.0|
|APC-R700|0.6|0.5|0.3|0.2|0.2|0.1|0.1|0.1|0.1|0.0|0.0|0.0|0.0|
|APC-H7|0.0|0.0|0.0|0.1|0.2|0.4|0.5|0.5|0.4|0.3|0.2|0.1|0.1|
|APC-Fire 810|0.0|0.0|0.0|0.0|0.0|0.1|0.1|0.3|0.4|0.4|0.4|0.3|0.2|
|AF|0.0|0.0|0.0|0.0|0.0|0.0|0.0|0.0|0.0|0.0|0.0|0.0|0.0|

|Channel|R17|R18|R19|R20|R21|R22|R23|R24|R25|R26|R27|R28|R29|R30|R31|R32|R33|R34|R35|
|---|---|---|---|---|---|---|---|---|---|---|---|---|---|---|---|---|---|---|---|
|BUV395|0.0|0.0|0.0|0.0|0.0|0.0|0.0|0.0|0.0|0.0|0.0|0.0|0.0|0.0|0.0|0.0|0.0|0.0|0.0|
|LiveDeadBlue|0.0|0.0|0.0|0.0|0.0|0.0|0.0|0.0|0.0|0.0|0.0|0.0|0.0|0.0|0.0|0.0|0.0|0.0|0.0|
|BUV496|0.0|0.0|0.0|0.0|0.0|0.0|0.0|0.0|0.0|0.0|0.0|0.0|0.0|0.0|0.0|0.0|0.0|0.0|0.0|
|BUV563|0.0|0.0|0.0|0.0|0.0|0.0|0.0|0.0|0.0|0.0|0.0|0.0|0.0|0.0|0.0|0.0|0.0|0.0|0.0|
|BUV615|0.0|0.0|0.0|0.0|0.0|0.0|0.0|0.0|0.0|0.0|0.0|0.0|0.0|0.0|0.0|0.0|0.0|0.0|0.0|
|BUV661|0.9|1.0|0.8|0.5|0.4|0.3|0.3|0.2|0.2|0.1|0.1|0.1|0.0|0.0|0.0|0.0|0.0|0.0|0.0|
|BUV737|0.0|0.0|0.0|0.0|0.0|0.1|0.3|0.5|0.6|0.5|0.3|0.2|0.2|0.1|0.1|0.1|0.1|0.1|0.0|
|BUV805|0.0|0.0|0.0|0.0|0.0|0.0|0.0|0.0|0.0|0.0|0.0|0.0|0.1|0.2|0.2|0.2|0.2|0.1|0.1|
|BV421|0.0|0.0|0.0|0.0|0.0|0.0|0.0|0.0|0.0|0.0|0.0|0.0|0.0|0.0|0.0|0.0|0.0|0.0|0.0|
|eFluor450|0.0|0.0|0.0|0.0|0.0|0.0|0.0|0.0|0.0|0.0|0.0|0.0|0.0|0.0|0.0|0.0|0.0|0.0|0.0|
|BV480|0.0|0.0|0.0|0.0|0.0|0.0|0.0|0.0|0.0|0.0|0.0|0.0|0.0|0.0|0.0|0.0|0.0|0.0|0.0|
|BV510|0.0|0.0|0.0|0.0|0.0|0.0|0.0|0.0|0.0|0.0|0.0|0.0|0.0|0.0|0.0|0.0|0.0|0.0|0.0|
|PacOrange|0.0|0.0|0.0|0.0|0.0|0.0|0.0|0.0|0.0|0.0|0.0|0.0|0.0|0.0|0.0|0.0|0.0|0.0|0.0|
|BV570|0.0|0.0|0.0|0.0|0.0|0.0|0.0|0.0|0.0|0.0|0.0|0.0|0.0|0.0|0.0|0.0|0.0|0.0|0.0|
|BV605 Original|0.0|0.0|0.0|0.0|0.0|0.0|0.0|0.0|0.0|0.0|0.0|0.0|0.0|0.0|0.0|0.0|0.0|0.0|0.0|
|BV650|0.1|0.1|0.0|0.0|0.0|0.0|0.0|0.0|0.0|0.0|0.0|0.0|0.0|0.0|0.0|0.0|0.0|0.0|0.0|
|BV711|0.0|0.0|0.0|0.0|0.1|0.1|0.1|0.1|0.1|0.1|0.1|0.0|0.0|0.0|0.0|0.0|0.0|0.0|0.0|
|BV750|0.0|0.0|0.0|0.0|0.0|0.0|0.0|0.0|0.0|0.0|0.0|0.0|0.0|0.0|0.0|0.0|0.0|0.0|0.0|
|BV785|0.0|0.0|0.0|0.0|0.0|0.0|0.0|0.0|0.0|0.0|0.0|0.0|0.0|0.0|0.0|0.0|0.0|0.0|0.0|
|BB515|0.0|0.0|0.0|0.0|0.0|0.0|0.0|0.0|0.0|0.0|0.0|0.0|0.0|0.0|0.0|0.0|0.0|0.0|0.0|
|FITC|0.0|0.0|0.0|0.0|0.0|0.0|0.0|0.0|0.0|0.0|0.0|0.0|0.0|0.0|0.0|0.0|0.0|0.0|0.0|
|SparkBlue-550|0.0|0.0|0.0|0.0|0.0|0.0|0.0|0.0|0.0|0.0|0.0|0.0|0.0|0.0|0.0|0.0|0.0|0.0|0.0|
|PE|0.0|0.0|0.0|0.0|0.0|0.0|0.0|0.0|0.0|0.0|0.0|0.0|0.0|0.0|0.0|0.0|0.0|0.0|0.0|
|PE-Dazzle594|0.0|0.0|0.0|0.0|0.0|0.0|0.0|0.0|0.0|0.0|0.0|0.0|0.0|0.0|0.0|0.0|0.0|0.0|0.0|
|PE-Alexa Fluor 610|0.0|0.0|0.0|0.0|0.0|0.0|0.0|0.0|0.0|0.0|0.0|0.0|0.0|0.0|0.0|0.0|0.0|0.0|0.0|
|PE-Cy5|0.1|0.1|0.2|0.1|0.1|0.0|0.0|0.0|0.0|0.0|0.0|0.0|0.0|0.0|0.0|0.0|0.0|0.0|0.0|
|PerCP|0.0|0.0|0.1|0.1|0.0|0.0|0.0|0.0|0.0|0.0|0.0|0.0|0.0|0.0|0.0|0.0|0.0|0.0|0.0|
|PerCP-Cy5.5|0.0|0.0|0.1|0.2|0.2|0.2|0.1|0.1|0.1|0.1|0.0|0.0|0.0|0.0|0.0|0.0|0.0|0.0|0.0|
|PerCP-eFluor 710|0.0|0.0|0.0|0.1|0.1|0.2|0.2|0.2|0.1|0.1|0.1|0.0|0.0|0.0|0.0|0.0|0.0|0.0|0.0|
|PE-Alexa Fluor 700|0.0|0.0|0.0|0.0|0.0|0.0|0.1|0.1|0.0|0.0|0.0|0.0|0.0|0.0|0.0|0.0|0.0|0.0|0.0|
|PE-Cy7|0.0|0.0|0.0|0.0|0.0|0.0|0.0|0.0|0.0|0.0|0.0|0.0|0.0|0.0|0.0|0.0|0.0|0.0|0.0|
|cFluor YG584|0.0|0.0|0.0|0.0|0.0|0.0|0.0|0.0|0.0|0.0|0.0|0.0|0.0|0.0|0.0|0.0|0.0|0.0|0.0|
|PE-Fire 810|0.0|0.0|0.0|0.0|0.0|0.0|0.0|0.0|0.0|0.0|0.0|0.0|0.0|0.0|0.0|0.0|0.0|0.0|0.0|
|APC|0.8|1.0|0.7|0.4|0.2|0.2|0.2|0.2|0.2|0.1|0.1|0.1|0.0|0.0|0.0|0.0|0.0|0.0|0.0|
|Alexa Fluor 647|0.5|0.8|1.0|0.8|0.4|0.3|0.2|0.2|0.2|0.2|0.1|0.1|0.1|0.0|0.0|0.0|0.0|0.0|0.0|
|Spark NIR 685|0.1|0.3|0.6|1.0|0.9|0.6|0.4|0.3|0.3|0.2|0.2|0.2|0.1|0.1|0.1|0.1|0.1|0.0|0.0|
|APC-R700|0.0|0.1|0.1|0.3|0.5|0.9|1.0|0.7|0.5|0.4|0.3|0.2|0.2|0.1|0.1|0.1|0.1|0.0|0.0|
|APC-H7|0.0|0.0|0.0|0.0|0.0|0.0|0.0|0.0|0.1|0.1|0.4|0.7|0.9|1.0|0.8|0.6|0.4|0.3|0.2|
|APC-Fire 810|0.2|0.2|0.1|0.1|0.1|0.0|0.0|0.0|0.0|0.0|0.1|0.1|0.3|0.5|0.8|1.0|0.9|0.6|0.4|
|AF|0.0|0.0|0.0|0.0|0.0|0.0|0.0|0.0|0.0|0.0|0.0|0.0|0.0|0.0|0.0|0.0|0.0|0.0|0.0|

**Adjusted**

|Channel|UV1|UV2|UV3|UV4|UV5|UV6|UV7|UV8|UV9|UV10|UV11|UV12|UV13|UV14|UV15|
|---|---|---|---|---|---|---|---|---|---|---|---|---|---|---|---|
|BUV395|1.0|0.4|0.1|0.1|0.1|0.0|0.0|0.0|0.0|0.0|0.0|0.0|0.0|0.0|0.0|
|LiveDeadBlue|0.1|1.0|0.7|0.4|0.4|0.3|0.2|0.1|0.0|0.0|0.0|0.0|0.0|0.0|0.0|
|BUV496|0.1|0.1|0.1|0.9|1.0|0.9|0.7|0.4|0.1|0.0|0.1|0.1|0.1|0.0|0.0|
|BUV563|0.1|0.1|0.1|0.1|0.1|0.1|0.2|0.6|0.2|0.2|0.7|0.5|0.3|0.2|0.1|
|BUV615|0.1|0.1|0.0|0.1|0.1|0.1|0.0|0.0|0.0|0.0|0.1|0.2|0.4|0.5|0.2|
|BUV661|0.1|0.1|0.0|0.0|0.0|0.0|0.0|0.0|0.0|0.0|0.0|0.0|0.0|0.0|0.0|
|BUV737|0.2|0.1|0.1|0.0|0.0|0.0|0.0|0.0|0.0|0.0|0.0|0.0|0.0|0.0|0.0|
|BUV805|0.7|0.6|0.2|0.1|0.1|0.1|0.1|0.0|0.0|0.0|0.0|0.0|0.0|0.0|0.0|
|BV421|0.0|0.0|0.0|0.0|0.0|0.0|0.0|0.0|0.0|0.0|0.0|0.0|0.0|0.0|0.0|
|eFluor450|0.0|0.0|0.0|0.0|0.0|0.0|0.0|0.0|0.0|0.0|0.0|0.0|0.0|0.0|0.0|
|BV480|0.0|0.0|0.0|0.0|0.0|0.0|0.0|0.0|0.0|0.0|0.0|0.0|0.0|0.0|0.0|
|BV510|0.0|0.0|0.0|0.1|0.1|0.1|0.1|0.0|0.0|0.0|0.0|0.0|0.0|0.0|0.0|
|PacOrange|0.0|0.0|0.0|0.0|0.0|0.0|0.0|0.0|0.0|0.0|0.0|0.0|0.0|0.0|0.0|
|BV570|0.0|0.0|0.0|0.0|0.0|0.0|0.0|0.0|0.0|0.0|0.1|0.0|0.0|0.0|0.0|
|BV605 Adjusted|0.0|0.0|0.0|0.0|0.0|0.0|0.0|0.0|0.0|0.0|0.0|0.1|0.1|0.0|0.0|
|BV650|0.0|0.0|0.0|0.0|0.0|0.0|0.0|0.0|0.0|0.0|0.0|0.0|0.0|0.0|0.0|
|BV711|0.0|0.0|0.0|0.0|0.0|0.0|0.0|0.0|0.0|0.0|0.0|0.0|0.0|0.0|0.0|
|BV750|0.0|0.0|0.0|0.0|0.0|0.0|0.0|0.0|0.0|0.0|0.0|0.0|0.0|0.0|0.0|
|BV785|0.0|0.0|0.0|0.0|0.0|0.0|0.0|0.0|0.0|0.0|0.0|0.0|0.0|0.0|0.0|
|BB515|0.0|0.0|0.0|0.1|0.1|0.1|0.1|0.1|0.0|0.0|0.0|0.0|0.0|0.0|0.0|
|FITC|0.0|0.0|0.0|0.0|0.0|0.0|0.0|0.0|0.0|0.0|0.0|0.0|0.0|0.0|0.0|
|SparkBlue-550|0.0|0.0|0.0|0.1|0.1|0.1|0.1|0.1|0.0|0.0|0.0|0.0|0.0|0.0|0.0|
|PE|0.0|0.0|0.0|0.0|0.0|0.0|0.0|0.0|0.0|0.0|0.0|0.0|0.0|0.0|0.0|
|PE-Dazzle594|0.0|0.0|0.0|0.0|0.0|0.0|0.0|0.0|0.0|0.0|0.0|0.0|0.0|0.0|0.0|
|PE-Alexa Fluor 610|0.0|0.0|0.0|0.0|0.0|0.0|0.0|0.0|0.0|0.0|0.0|0.0|0.0|0.0|0.0|
|PE-Cy5|0.0|0.0|0.0|0.0|0.0|0.0|0.0|0.0|0.0|0.0|0.0|0.0|0.0|0.0|0.0|
|PerCP|0.0|0.0|0.0|0.0|0.0|0.0|0.0|0.0|0.0|0.0|0.0|0.0|0.0|0.0|0.0|
|PerCP-Cy5.5|0.0|0.0|0.0|0.0|0.0|0.0|0.0|0.0|0.0|0.0|0.0|0.0|0.0|0.0|0.0|
|PerCP-eFluor 710|0.0|0.0|0.0|0.0|0.0|0.0|0.0|0.0|0.0|0.0|0.0|0.0|0.0|0.0|0.0|
|PE-Alexa Fluor 700|0.0|0.0|0.0|0.0|0.0|0.0|0.0|0.0|0.0|0.0|0.0|0.0|0.0|0.0|0.0|
|PE-Cy7|0.0|0.0|0.0|0.0|0.0|0.0|0.0|0.0|0.0|0.0|0.0|0.0|0.0|0.0|0.0|
|cFluorYG584|0.0|0.0|0.0|0.0|0.0|0.0|0.0|0.0|0.0|0.0|0.0|0.0|0.0|0.0|0.0|
|PE-Fire 810|0.0|0.0|0.0|0.0|0.0|0.0|0.0|0.0|0.0|0.0|0.0|0.0|0.0|0.0|0.0|
|APC|0.0|0.0|0.0|0.0|0.0|0.0|0.0|0.0|0.0|0.0|0.0|0.0|0.0|0.0|0.0|
|Alexa Fluor 647|0.0|0.0|0.0|0.0|0.0|0.0|0.0|0.0|0.0|0.0|0.0|0.0|0.0|0.0|0.0|
|Spark NIR 685|0.0|0.0|0.0|0.0|0.0|0.0|0.0|0.0|0.0|0.0|0.0|0.0|0.0|0.0|0.0|
|APC-R700|0.0|0.0|0.0|0.0|0.0|0.0|0.0|0.0|0.0|0.0|0.0|0.0|0.0|0.0|0.0|
|APC-H7|0.0|0.0|0.0|0.0|0.0|0.0|0.0|0.0|0.0|0.0|0.0|0.0|0.0|0.0|0.0|
|APC-Fire810|0.0|0.0|0.0|0.0|0.0|0.0|0.0|0.0|0.0|0.0|0.0|0.0|0.0|0.0|0.0|
|AF|0.1|0.1|0.1|0.3|0.3|0.3|0.3|0.2|0.0|0.0|0.1|0.1|0.1|0.1|0.0|

|Channel|UV16|UV17|UV18|UV19|UV20|UV21|UV22|UV23|UV24|UV25|UV26|UV27|UV28|UV29|UV30|UV31|UV32|UV33|UV34|UV35|
|---|---|---|---|---|---|---|---|---|---|---|---|---|---|---|---|---|---|---|---|---|
|BUV395|0.0|0.0|0.0|0.0|0.0|0.0|0.0|0.0|0.0|0.0|0.0|0.0|0.0|0.0|0.0|0.0|0.0|0.0|0.0|0.0|
|LiveDeadBlue|0.0|0.0|0.0|0.0|0.0|0.0|0.0|0.0|0.0|0.0|0.0|0.0|0.0|0.0|0.0|0.0|0.0|0.0|0.0|0.0|
|BUV496|0.0|0.0|0.0|0.0|0.0|0.0|0.0|0.0|0.0|0.0|0.0|0.0|0.0|0.0|0.0|0.0|0.0|0.0|0.0|0.0|
|BUV563|0.0|0.1|0.1|0.0|0.0|0.0|0.0|0.0|0.0|0.0|0.0|0.0|0.0|0.0|0.0|0.0|0.0|0.0|0.0|0.0|
|BUV615|0.0|0.1|0.1|0.1|0.1|0.1|0.1|0.0|0.0|0.0|0.0|0.0|0.0|0.0|0.0|0.0|0.0|0.0|0.0|0.0|
|BUV661|0.1|0.5|0.6|0.5|0.4|0.3|0.2|0.2|0.1|0.1|0.1|0.1|0.0|0.0|0.0|0.0|0.0|0.0|0.0|0.0|
|BUV737|0.0|0.0|0.0|0.0|0.0|0.1|0.2|0.5|0.9|1.0|0.8|0.6|0.4|0.3|0.3|0.2|0.2|0.1|0.1|0.1|
|BUV805|0.0|0.0|0.0|0.0|0.0|0.0|0.0|0.0|0.0|0.0|0.0|0.1|0.2|0.4|0.8|1.0|0.8|0.6|0.3|0.2|
|BV421|0.0|0.0|0.0|0.0|0.0|0.0|0.0|0.0|0.0|0.0|0.0|0.0|0.0|0.0|0.0|0.0|0.0|0.0|0.0|0.0|
|eFluor450|0.0|0.0|0.0|0.0|0.0|0.0|0.0|0.0|0.0|0.0|0.0|0.0|0.0|0.0|0.0|0.0|0.0|0.0|0.0|0.0|
|BV480|0.0|0.0|0.0|0.0|0.0|0.0|0.0|0.0|0.0|0.0|0.0|0.0|0.0|0.0|0.0|0.0|0.0|0.0|0.0|0.0|
|BV510|0.0|0.0|0.0|0.0|0.0|0.0|0.0|0.0|0.0|0.0|0.0|0.0|0.0|0.0|0.0|0.0|0.0|0.0|0.0|0.0|
|PacOrange|0.0|0.0|0.0|0.0|0.0|0.0|0.0|0.0|0.0|0.0|0.0|0.0|0.0|0.0|0.0|0.0|0.0|0.0|0.0|0.0|
|BV570|0.0|0.0|0.0|0.0|0.0|0.0|0.0|0.0|0.0|0.0|0.0|0.0|0.0|0.0|0.0|0.0|0.0|0.0|0.0|0.0|
|BV605 Adjusted|0.0|0.0|0.0|0.0|0.0|0.0|0.0|0.0|0.0|0.0|0.0|0.0|0.0|0.0|0.0|0.0|0.0|0.0|0.0|0.0|
|BV650|0.0|0.0|0.0|0.0|0.0|0.0|0.0|0.0|0.0|0.0|0.0|0.0|0.0|0.0|0.0|0.0|0.0|0.0|0.0|0.0|
|BV711|0.0|0.0|0.0|0.0|0.0|0.0|0.1|0.1|0.1|0.0|0.0|0.0|0.0|0.0|0.0|0.0|0.0|0.0|0.0|0.0|
|BV750|0.0|0.0|0.0|0.0|0.0|0.0|0.0|0.0|0.0|0.0|0.1|0.1|0.0|0.0|0.0|0.0|0.0|0.0|0.0|0.0|
|BV785|0.0|0.0|0.0|0.0|0.0|0.0|0.0|0.0|0.0|0.0|0.0|0.0|0.1|0.1|0.1|0.1|0.0|0.0|0.0|0.0|
|BB515|0.0|0.0|0.0|0.0|0.0|0.0|0.0|0.0|0.0|0.0|0.0|0.0|0.0|0.0|0.0|0.0|0.0|0.0|0.0|0.0|
|FITC|0.0|0.0|0.0|0.0|0.0|0.0|0.0|0.0|0.0|0.0|0.0|0.0|0.0|0.0|0.0|0.0|0.0|0.0|0.0|0.0|
|SparkBlue-550|0.0|0.0|0.0|0.0|0.0|0.0|0.0|0.0|0.0|0.0|0.0|0.0|0.0|0.0|0.0|0.0|0.0|0.0|0.0|0.0|
|PE|0.0|0.0|0.0|0.0|0.0|0.0|0.0|0.0|0.0|0.0|0.0|0.0|0.0|0.0|0.0|0.0|0.0|0.0|0.0|0.0|
|PE-Dazzle594|0.0|0.0|0.0|0.0|0.0|0.0|0.0|0.0|0.0|0.0|0.0|0.0|0.0|0.0|0.0|0.0|0.0|0.0|0.0|0.0|
|PE-Alexa Fluor 610|0.0|0.0|0.0|0.0|0.0|0.0|0.0|0.0|0.0|0.0|0.0|0.0|0.0|0.0|0.0|0.0|0.0|0.0|0.0|0.0|
|PE-Cy5|0.0|0.0|0.0|0.0|0.0|0.0|0.0|0.0|0.0|0.0|0.0|0.0|0.0|0.0|0.0|0.0|0.0|0.0|0.0|0.0|
|PerCP|0.0|0.0|0.0|0.1|0.1|0.0|0.0|0.0|0.0|0.0|0.0|0.0|0.0|0.0|0.0|0.0|0.0|0.0|0.0|0.0|
|PerCP-Cy5.5|0.0|0.0|0.0|0.1|0.1|0.1|0.1|0.0|0.0|0.0|0.0|0.0|0.0|0.0|0.0|0.0|0.0|0.0|0.0|0.0|
|PerCP-eFluor 710|0.0|0.0|0.0|0.0|0.0|0.0|0.0|0.1|0.0|0.0|0.0|0.0|0.0|0.0|0.0|0.0|0.0|0.0|0.0|0.0|
|PE-Alexa Fluor 700|0.0|0.0|0.0|0.0|0.0|0.0|0.0|0.0|0.0|0.0|0.0|0.0|0.0|0.0|0.0|0.0|0.0|0.0|0.0|0.0|
|PE-Cy7|0.0|0.0|0.0|0.0|0.0|0.0|0.0|0.0|0.0|0.0|0.0|0.0|0.0|0.0|0.0|0.0|0.0|0.0|0.0|0.0|
|cFluorYG584|0.0|0.0|0.0|0.0|0.0|0.0|0.0|0.0|0.0|0.0|0.0|0.0|0.0|0.0|0.0|0.0|0.0|0.0|0.0|0.0|
|PE-Fire 810|0.0|0.0|0.0|0.0|0.0|0.0|0.0|0.0|0.0|0.0|0.0|0.0|0.0|0.0|0.0|0.0|0.0|0.0|0.0|0.0|
|APC|0.0|0.0|0.0|0.0|0.0|0.0|0.0|0.0|0.0|0.0|0.0|0.0|0.0|0.0|0.0|0.0|0.0|0.0|0.0|0.0|
|Alexa Fluor 647|0.0|0.0|0.0|0.0|0.0|0.0|0.0|0.0|0.0|0.0|0.0|0.0|0.0|0.0|0.0|0.0|0.0|0.0|0.0|0.0|
|Spark NIR 685|0.0|0.0|0.0|0.0|0.0|0.0|0.0|0.0|0.0|0.0|0.0|0.0|0.0|0.0|0.0|0.0|0.0|0.0|0.0|0.0|
|APC-R700|0.0|0.0|0.0|0.0|0.0|0.0|0.0|0.0|0.0|0.0|0.0|0.0|0.0|0.0|0.0|0.0|0.0|0.0|0.0|0.0|
|APC-H7|0.0|0.0|0.0|0.0|0.0|0.0|0.0|0.0|0.0|0.0|0.0|0.0|0.0|0.0|0.1|0.0|0.0|0.0|0.0|0.0|
|APC-Fire810|0.0|0.0|0.0|0.0|0.0|0.0|0.0|0.0|0.0|0.0|0.0|0.0|0.0|0.0|0.0|0.0|0.0|0.0|0.0|0.0|
|AF|0.0|0.0|0.0|0.0|0.0|0.0|0.0|0.0|0.0|0.0|0.0|0.0|0.0|0.0|0.0|0.0|0.0|0.0|0.0|0.0|

|Channel|V1|V2|V3|V4|V5|V6|V7|V8|V9|V10|V11|V12|V13|V14|V15|
|---|---|---|---|---|---|---|---|---|---|---|---|---|---|---|---|
|BUV395|0.0|0.0|0.0|0.0|0.0|0.0|0.0|0.0|0.0|0.0|0.0|0.0|0.0|0.0|0.0|
|LiveDeadBlue|0.3|0.3|0.2|0.2|0.1|0.1|0.1|0.1|0.0|0.0|0.0|0.0|0.0|0.0|0.0|
|BUV496|0.0|0.0|0.1|1.0|0.8|0.7|0.6|0.3|0.1|0.0|0.1|0.1|0.1|0.0|0.0|
|BUV563|0.0|0.1|0.1|0.2|0.2|0.2|0.2|0.2|0.0|0.1|0.1|0.1|0.1|0.1|0.0|
|BUV615|0.0|0.0|0.0|0.1|0.1|0.1|0.1|0.1|0.0|0.0|0.1|0.1|0.2|0.2|0.1|
|BUV661|0.0|0.0|0.0|0.0|0.0|0.0|0.0|0.0|0.0|0.0|0.0|0.0|0.0|0.0|0.0|
|BUV737|0.0|0.0|0.0|0.0|0.0|0.0|0.0|0.0|0.0|0.0|0.0|0.0|0.0|0.0|0.0|
|BUV805|0.0|0.0|0.0|0.0|0.0|0.0|0.0|0.0|0.0|0.0|0.0|0.0|0.0|0.0|0.0|
|BV421|1.0|0.5|0.2|0.1|0.1|0.1|0.0|0.0|0.0|0.0|0.0|0.0|0.0|0.0|0.0|
|eFluor450|0.5|1.0|0.5|0.4|0.3|0.2|0.2|0.1|0.0|0.0|0.0|0.0|0.0|0.0|0.0|
|BV480|0.0|0.1|0.4|1.0|0.9|0.8|0.6|0.3|0.1|0.0|0.1|0.1|0.1|0.0|0.0|
|BV510|0.0|0.1|0.2|1.0|1.0|1.0|1.0|0.7|0.1|0.1|0.3|0.3|0.2|0.2|0.1|
|PacOrange|0.0|0.0|0.0|0.5|0.6|0.8|1.0|0.8|0.2|0.2|0.5|0.5|0.4|0.4|0.1|
|BV570|0.3|0.2|0.1|0.0|0.0|0.0|0.0|0.1|0.0|0.5|1.0|0.7|0.6|0.6|0.2|
|BV605 Adjusted|0.2|0.1|0.0|0.0|0.0|0.0|0.0|0.0|0.0|0.0|0.3|0.8|1.0|0.8|0.2|
|BV650|0.1|0.1|0.0|0.0|0.0|0.0|0.0|0.0|0.0|0.0|0.0|0.0|0.1|0.3|0.2|
|BV711|0.2|0.1|0.0|0.1|0.1|0.1|0.1|0.0|0.0|0.0|0.0|0.0|0.0|0.0|0.0|
|BV750|0.2|0.1|0.0|0.1|0.0|0.0|0.0|0.0|0.0|0.0|0.0|0.0|0.0|0.0|0.0|
|BV785|0.3|0.2|0.1|0.1|0.1|0.1|0.1|0.0|0.0|0.0|0.0|0.0|0.0|0.0|0.0|
|BB515|0.1|0.2|0.1|0.5|0.4|0.4|0.4|0.3|0.0|0.1|0.2|0.1|0.1|0.1|0.0|
|FITC|0.0|0.0|0.0|0.1|0.1|0.1|0.1|0.1|0.0|0.0|0.0|0.0|0.0|0.0|0.0|
|SparkBlue-550|0.1|0.1|0.1|0.4|0.4|0.5|0.8|0.6|0.1|0.1|0.3|0.2|0.2|0.2|0.1|
|PE|0.0|0.0|0.0|0.0|0.0|0.0|0.0|0.0|0.0|0.0|0.1|0.0|0.0|0.0|0.0|
|PE-Dazzle594|0.0|0.0|0.0|0.0|0.0|0.0|0.0|0.0|0.0|0.0|0.0|0.1|0.1|0.1|0.0|
|PE-Alexa Fluor 610|0.0|0.0|0.0|0.0|0.0|0.0|0.0|0.0|0.0|0.0|0.0|0.0|0.0|0.1|0.1|
|PE-Cy5|0.0|0.0|0.0|0.0|0.0|0.0|0.0|0.0|0.0|0.0|0.0|0.0|0.0|0.0|0.0|
|PerCP|0.0|0.0|0.0|0.0|0.0|0.0|0.0|0.0|0.0|0.0|0.0|0.0|0.0|0.0|0.0|
|PerCP-Cy5.5|0.0|0.0|0.0|0.0|0.0|0.0|0.0|0.0|0.0|0.0|0.0|0.0|0.0|0.0|0.0|
|PerCP-eFluor 710|0.0|0.0|0.0|0.1|0.1|0.1|0.1|0.0|0.0|0.0|0.0|0.0|0.0|0.0|0.0|
|PE-Alexa Fluor 700|0.0|0.0|0.0|0.0|0.0|0.0|0.0|0.0|0.0|0.0|0.1|0.0|0.0|0.0|0.0|
|PE-Cy7|0.0|0.0|0.0|0.0|0.0|0.0|0.0|0.0|0.0|0.0|0.0|0.0|0.0|0.0|0.0|
|cFluorYG584|0.0|0.0|0.0|0.0|0.0|0.0|0.0|0.0|0.0|0.0|0.0|0.0|0.0|0.0|0.0|
|PE-Fire 810|0.0|0.0|0.0|0.0|0.0|0.0|0.0|0.0|0.0|0.0|0.1|0.0|0.0|0.0|0.0|
|APC|0.0|0.0|0.0|0.0|0.0|0.0|0.0|0.0|0.0|0.0|0.0|0.0|0.0|0.0|0.0|
|Alexa Fluor 647|0.0|0.0|0.0|0.0|0.0|0.0|0.0|0.0|0.0|0.0|0.0|0.0|0.0|0.0|0.0|
|Spark NIR 685|0.0|0.0|0.0|0.2|0.1|0.1|0.1|0.0|0.0|0.0|0.0|0.0|0.0|0.0|0.0|
|APC-R700|0.0|0.0|0.0|0.0|0.0|0.0|0.0|0.0|0.0|0.0|0.0|0.0|0.0|0.0|0.0|
|APC-H7|0.0|0.0|0.0|-0.1|-0.1|-0.1|0.0|0.0|0.0|0.0|0.0|0.0|0.0|0.0|0.0|
|APC-Fire810|0.0|0.0|0.0|0.0|0.0|0.0|0.0|0.0|0.0|0.0|0.0|0.0|0.0|0.0|0.0|
|AF|0.2|0.3|0.3|1.0|0.9|0.9|1.0|0.7|0.1|0.2|0.4|0.3|0.3|0.3|0.1|

|Channel|V16|V17|V18|V19|V20|V21|V22|V23|V24|V25|V26|V27|V28|V29|V30|V31|V32|V33|V34|V35|
|---|---|---|---|---|---|---|---|---|---|---|---|---|---|---|---|---|---|---|---|---|
|BUV395|0.0|0.0|0.0|0.0|0.0|0.0|0.0|0.0|0.0|0.0|0.0|0.0|0.0|0.0|0.0|0.0|0.0|0.0|0.0|0.0|
|LiveDeadBlue|0.0|0.0|0.0|0.0|0.0|0.0|0.0|0.0|0.0|0.0|0.0|0.0|0.0|0.0|0.0|0.0|0.0|0.0|0.0|0.0|
|BUV496|0.0|0.0|0.0|0.0|0.0|0.0|0.0|0.0|0.0|0.0|0.0|0.0|0.0|0.0|0.0|0.0|0.0|0.0|0.0|0.0|
|BUV563|0.0|0.0|0.0|0.0|0.0|0.0|0.0|0.0|0.0|0.0|0.0|0.0|0.0|0.0|0.0|0.0|0.0|0.0|0.0|0.0|
|BUV615|0.0|0.1|0.1|0.1|0.1|0.1|0.0|0.0|0.0|0.0|0.0|0.0|0.0|0.0|0.0|0.0|0.0|0.0|0.0|0.0|
|BUV661|0.0|0.2|0.2|0.1|0.1|0.1|0.1|0.0|0.0|0.0|0.0|0.0|0.0|0.0|0.0|0.0|0.0|0.0|0.0|0.0|
|BUV737|0.0|0.0|0.0|0.0|0.0|0.0|0.1|0.1|0.2|0.2|0.2|0.1|0.1|0.1|0.1|0.0|0.0|0.0|0.0|0.0|
|BUV805|0.0|0.0|0.0|0.0|0.0|0.0|0.0|0.0|0.0|0.0|0.0|0.0|0.0|0.1|0.1|0.1|0.1|0.1|0.0|0.0|
|BV421|0.0|0.0|0.0|0.0|0.0|0.0|0.0|0.0|0.0|0.0|0.0|0.0|0.0|0.0|0.0|0.0|0.0|0.0|0.0|0.0|
|eFluor450|0.0|0.0|0.0|0.0|0.0|0.0|0.0|0.0|0.0|0.0|0.0|0.0|0.0|0.0|0.0|0.0|0.0|0.0|0.0|0.0|
|BV480|0.0|0.0|0.0|0.0|0.0|0.0|0.0|0.0|0.0|0.0|0.0|0.0|0.0|0.0|0.0|0.0|0.0|0.0|0.0|0.0|
|BV510|0.0|0.1|0.1|0.0|0.0|0.0|0.0|0.0|0.0|0.0|0.0|0.0|0.0|0.0|0.0|0.0|0.0|0.0|0.0|0.0|
|PacOrange|0.0|0.1|0.1|0.1|0.1|0.1|0.0|0.0|0.0|0.0|0.0|0.0|0.0|0.0|0.0|0.0|0.0|0.0|0.0|0.0|
|BV570|0.0|0.2|0.2|0.1|0.1|0.1|0.0|0.0|0.0|0.0|0.0|0.0|0.0|0.0|0.0|0.0|0.0|0.0|0.0|0.0|
|BV605 Adjusted|0.1|0.4|0.4|0.3|0.2|0.1|0.1|0.1|0.1|0.1|0.0|0.0|0.0|0.0|0.0|0.0|0.0|0.0|0.0|0.0|
|BV650|0.2|1.0|1.0|0.7|0.5|0.4|0.3|0.2|0.2|0.1|0.1|0.1|0.0|0.0|0.0|0.0|0.0|0.0|0.0|0.0|
|BV711|0.0|0.0|0.0|0.1|0.3|0.6|0.9|1.0|0.8|0.5|0.4|0.3|0.2|0.2|0.1|0.1|0.1|0.1|0.0|0.0|
|BV750|0.0|0.0|0.0|0.0|0.0|0.0|0.1|0.2|0.4|0.8|1.0|0.9|0.6|0.4|0.3|0.2|0.2|0.1|0.1|0.1|
|BV785|0.0|0.0|0.0|0.0|0.0|0.0|0.0|0.0|0.1|0.1|0.4|0.6|0.8|1.0|0.9|0.7|0.5|0.3|0.1|0.1|
|BB515|0.0|0.1|0.0|0.0|0.0|0.0|0.0|0.0|0.0|0.0|0.0|0.0|0.0|0.0|0.0|0.0|0.0|0.0|0.0|0.0|
|FITC|0.0|0.0|0.0|0.0|0.0|0.0|0.0|0.0|0.0|0.0|0.0|0.0|0.0|0.0|0.0|0.0|0.0|0.0|0.0|0.0|
|SparkBlue-550|0.0|0.1|0.1|0.1|0.1|0.0|0.0|0.0|0.0|0.0|0.0|0.0|0.0|0.0|0.0|0.0|0.0|0.0|0.0|0.0|
|PE|0.0|0.0|0.0|0.0|0.0|0.0|0.0|0.0|0.0|0.0|0.0|0.0|0.0|0.0|0.0|0.0|0.0|0.0|0.0|0.0|
|PE-Dazzle594|0.0|0.0|0.0|0.0|0.0|0.0|0.0|0.0|0.0|0.0|0.0|0.0|0.0|0.0|0.0|0.0|0.0|0.0|0.0|0.0|
|PE-Alexa Fluor 610|0.0|0.1|0.1|0.0|0.0|0.0|0.0|0.0|0.0|0.0|0.0|0.0|0.0|0.0|0.0|0.0|0.0|0.0|0.0|0.0|
|PE-Cy5|0.0|0.0|0.1|0.1|0.1|0.0|0.0|0.0|0.0|0.0|0.0|0.0|0.0|0.0|0.0|0.0|0.0|0.0|0.0|0.0|
|PerCP|0.0|0.0|0.3|1.0|0.8|0.3|0.1|0.1|0.1|0.1|0.1|0.1|0.0|0.0|0.0|0.0|0.0|0.0|0.0|0.0|
|PerCP-Cy5.5|0.0|0.0|0.3|0.9|1.0|0.9|0.7|0.6|0.4|0.3|0.3|0.2|0.2|0.1|0.1|0.1|0.0|0.0|0.0|0.0|
|PerCP-eFluor 710|0.0|0.0|0.1|0.2|0.4|0.7|1.0|1.0|0.7|0.5|0.3|0.2|0.2|0.2|0.2|0.1|0.1|0.1|0.0|0.0|
|PE-Alexa Fluor 700|0.0|0.0|0.0|0.0|0.0|0.0|0.1|0.1|0.1|0.1|0.1|0.0|0.0|0.0|0.0|0.0|0.0|0.0|0.0|0.0|
|PE-Cy7|0.0|0.0|0.0|0.0|0.0|0.0|0.0|0.0|0.0|0.0|0.0|0.0|0.1|0.1|0.1|0.0|0.0|0.0|0.0|0.0|
|cFluorYG584|0.0|0.0|0.0|0.0|0.0|0.0|0.0|0.0|0.0|0.0|0.0|0.0|0.0|0.0|0.0|0.0|0.0|0.0|0.0|0.0|
|PE-Fire 810|0.0|0.0|0.0|0.0|0.0|0.0|0.0|0.0|0.0|0.0|0.0|0.0|0.0|0.0|0.0|0.1|0.1|0.0|0.0|0.0|
|APC|0.0|0.1|0.2|0.1|0.1|0.0|0.0|0.0|0.0|0.0|0.0|0.0|0.0|0.0|0.0|0.0|0.0|0.0|0.0|0.0|
|Alexa Fluor 647|0.0|0.0|0.0|0.0|0.0|0.0|0.0|0.0|0.0|0.0|0.0|0.0|0.0|0.0|0.0|0.0|0.0|0.0|0.0|0.0|
|Spark NIR 685|0.0|0.0|0.0|0.0|0.1|0.1|0.0|0.0|0.0|0.0|0.0|0.0|0.0|0.0|0.0|0.0|0.0|0.0|0.0|0.0|
|APC-R700|0.0|0.0|0.0|0.0|0.1|0.1|0.2|0.2|0.1|0.1|0.1|0.0|0.0|0.0|0.0|0.0|0.0|0.0|0.0|0.0|
|APC-H7|0.0|0.0|0.0|0.0|0.0|0.0|0.0|0.0|0.0|0.0|0.0|0.1|0.1|0.2|0.2|0.1|0.1|0.1|0.0|0.0|
|APC-Fire810|0.0|0.0|0.0|0.0|0.0|0.0|0.0|0.0|0.0|0.0|0.0|0.0|0.0|0.1|0.1|0.2|0.2|0.2|0.1|0.1|
|AF|0.0|0.1|0.1|0.1|0.1|0.1|0.1|0.1|0.1|0.1|0.1|0.1|0.1|0.1|0.0|0.0|0.0|0.0|0.0|0.0|

|Channel|B4|B5|B6|B7|B8|B9|B10|B11|B12|B13|B14|B15|B16|
|---|---|---|---|---|---|---|---|---|---|---|---|---|---|
|BUV395|0.0|0.0|0.0|0.0|0.0|0.0|0.0|0.0|0.0|0.0|0.0|0.0|0.0|
|LiveDeadBlue|0.0|0.0|0.0|0.0|0.0|0.0|0.0|0.0|0.0|0.0|0.0|0.0|0.0|
|BUV496|0.1|0.1|0.1|0.0|0.0|0.0|0.0|0.0|0.0|0.0|0.0|0.0|0.0|
|BUV563|0.0|0.0|0.0|0.1|0.2|0.1|0.1|0.3|0.2|0.1|0.1|0.0|0.0|
|BUV615|0.0|0.0|0.1|0.1|0.0|0.0|0.0|0.0|0.0|0.1|0.0|0.0|0.0|
|BUV661|0.0|0.0|0.0|0.0|0.0|0.0|0.0|0.0|0.0|0.0|0.0|0.0|0.0|
|BUV737|0.0|0.0|0.0|0.0|0.0|0.0|0.0|0.0|0.0|0.0|0.0|0.0|0.0|
|BUV805|0.0|0.0|0.0|0.0|0.0|0.0|0.0|0.0|0.0|0.0|0.0|0.0|0.0|
|BV421|0.0|0.0|0.0|0.0|0.0|0.0|0.0|0.0|0.0|0.0|0.0|0.0|0.0|
|eFluor450|0.0|0.0|0.0|0.0|0.0|0.0|0.0|0.0|0.0|0.0|0.0|0.0|0.0|
|BV480|0.0|0.0|0.0|0.0|0.0|0.0|0.0|0.0|0.0|0.0|0.0|0.0|0.0|
|BV510|0.0|0.0|0.0|0.0|0.0|0.0|0.0|0.0|0.0|0.0|0.0|0.0|0.0|
|PacOrange|0.0|0.0|0.0|0.0|0.0|0.0|0.0|0.0|0.0|0.0|0.0|0.0|0.0|
|BV570|0.0|0.0|0.0|0.0|0.0|0.0|0.0|0.1|0.0|0.0|0.0|0.0|0.0|
|BV605 Adjusted|0.0|0.0|0.0|0.0|0.0|0.0|0.0|0.0|0.0|0.0|0.0|0.0|0.0|
|BV650|0.0|0.0|0.0|0.0|0.0|0.0|0.0|0.0|0.0|0.0|0.0|0.0|0.0|
|BV711|0.0|0.0|0.0|0.0|0.0|0.0|0.0|0.0|0.0|0.0|0.0|0.0|0.0|
|BV750|0.0|0.0|0.0|0.0|0.0|0.0|0.0|0.0|0.0|0.0|0.0|0.0|0.0|
|BV785|0.0|0.0|0.0|0.0|0.0|0.0|0.0|0.0|0.0|0.0|0.0|0.0|0.0|
|BB515|0.8|1.0|1.0|0.7|0.4|0.1|0.1|0.2|0.1|0.1|0.1|0.0|0.0|
|FITC|0.5|0.8|1.0|0.8|0.5|0.1|0.1|0.2|0.1|0.1|0.0|0.0|0.0|
|SparkBlue-550|0.1|0.1|0.5|1.0|0.9|0.2|0.1|0.4|0.4|0.3|0.2|0.1|0.0|
|PE|0.0|0.0|0.0|0.0|0.0|0.0|0.2|0.4|0.2|0.1|0.1|0.0|0.0|
|PE-Dazzle594|0.0|0.0|0.0|0.0|0.0|0.0|0.0|0.1|0.2|0.4|0.4|0.2|0.0|
|PE-Alexa Fluor 610|0.0|0.0|0.0|0.0|0.0|0.0|0.0|0.0|0.0|0.2|0.4|0.2|0.0|
|PE-Cy5|0.0|0.0|0.0|0.0|0.0|0.0|0.0|0.0|0.0|0.0|0.0|0.0|0.0|
|PerCP|0.0|0.0|0.0|0.0|0.0|0.0|0.0|0.0|0.0|0.0|0.0|0.0|0.0|
|PerCP-Cy5.5|0.0|0.0|0.0|0.0|0.0|0.0|0.0|0.0|0.0|0.0|0.0|0.0|0.0|
|PerCP-eFluor 710|0.0|0.0|0.0|0.0|0.0|0.0|0.0|0.0|0.0|0.0|0.0|0.0|0.0|
|PE-Alexa Fluor 700|0.0|0.0|0.0|0.0|0.0|0.0|0.1|0.3|0.2|0.1|0.1|0.0|0.0|
|PE-Cy7|0.0|0.0|0.0|0.0|0.0|0.0|0.0|0.0|0.0|0.0|0.0|0.0|0.0|
|cFluorYG584|0.0|0.0|0.0|0.0|0.0|0.0|0.0|0.0|0.0|0.0|0.0|0.0|0.0|
|PE-Fire 810|0.0|0.0|0.0|0.0|0.0|0.0|0.1|0.3|0.2|0.1|0.1|0.0|0.0|
|APC|0.0|0.0|0.0|0.0|0.0|0.0|0.0|0.0|0.0|0.0|0.0|0.0|0.0|
|Alexa Fluor 647|0.0|0.0|0.0|0.0|0.0|0.0|0.0|0.0|0.0|0.0|0.0|0.0|0.0|
|Spark NIR 685|0.0|0.0|0.0|0.0|0.0|0.0|0.0|0.0|0.0|0.0|0.0|0.0|0.0|
|APC-R700|0.0|0.0|0.0|0.0|0.0|0.0|0.0|0.0|0.0|0.0|0.0|0.0|0.0|
|APC-H7|0.0|0.0|0.0|0.0|0.0|0.0|0.0|0.0|0.0|0.0|0.0|0.0|0.0|
|APC-Fire810|0.0|0.0|0.0|0.0|0.0|0.0|0.0|0.0|0.0|0.0|0.0|0.0|0.0|
|AF|0.1|0.2|0.2|0.2|0.2|0.0|0.1|0.2|0.2|0.1|0.1|0.0|0.0|

|Channel|B17|B18|B19|B20|B21|B22|B23|B24|B25|B26|B27|B28|B29|B30|B31|B32|B33|B34|B35|
|---|---|---|---|---|---|---|---|---|---|---|---|---|---|---|---|---|---|---|---|
|BUV395|0.0|0.0|0.0|0.0|0.0|0.0|0.0|0.0|0.0|0.0|0.0|0.0|0.0|0.0|0.0|0.0|0.0|0.0|0.0|
|LiveDeadBlue|0.0|0.0|0.0|0.0|0.0|0.0|0.0|0.0|0.0|0.0|0.0|0.0|0.0|0.0|0.0|0.0|0.0|0.0|0.0|
|BUV496|0.0|0.0|0.0|0.0|0.0|0.0|0.0|0.0|0.0|0.0|0.0|0.0|0.0|0.0|0.0|0.0|0.0|0.0|0.0|
|BUV563|0.0|0.0|0.0|0.0|0.0|0.0|0.0|0.0|0.0|0.0|0.0|0.0|0.0|0.0|0.0|0.0|0.0|0.0|0.0|
|BUV615|0.0|0.0|0.0|0.0|0.0|0.0|0.0|0.0|0.0|0.0|0.0|0.0|0.0|0.0|0.0|0.0|0.0|0.0|0.0|
|BUV661|0.0|0.0|0.0|0.0|0.0|0.0|0.0|0.0|0.0|0.0|0.0|0.0|0.0|0.0|0.0|0.0|0.0|0.0|0.0|
|BUV737|0.0|0.0|0.0|0.0|0.0|0.1|0.1|0.3|0.3|0.2|0.1|0.1|0.1|0.1|0.1|0.0|0.0|0.0|0.0|
|BUV805|0.0|0.0|0.0|0.0|0.0|0.0|0.0|0.0|0.0|0.0|0.0|0.0|0.0|0.0|0.0|0.0|0.0|0.0|0.0|
|BV421|0.0|0.0|0.0|0.0|0.0|0.0|0.0|0.0|0.0|0.0|0.0|0.0|0.0|0.0|0.0|0.0|0.0|0.0|0.0|
|eFluor450|0.0|0.0|0.0|0.0|0.0|0.0|0.0|0.0|0.0|0.0|0.0|0.0|0.0|0.0|0.0|0.0|0.0|0.0|0.0|
|BV480|0.0|0.0|0.0|0.0|0.0|0.0|0.0|0.0|0.0|0.0|0.0|0.0|0.0|0.0|0.0|0.0|0.0|0.0|0.0|
|BV510|0.0|0.0|0.0|0.0|0.0|0.0|0.0|0.0|0.0|0.0|0.0|0.0|0.0|0.0|0.0|0.0|0.0|0.0|0.0|
|PacOrange|0.0|0.0|0.0|0.0|0.0|0.0|0.0|0.0|0.0|0.0|0.0|0.0|0.0|0.0|0.0|0.0|0.0|0.0|0.0|
|BV570|0.0|0.0|0.0|0.0|0.0|0.0|0.0|0.0|0.0|0.0|0.0|0.0|0.0|0.0|0.0|0.0|0.0|0.0|0.0|
|BV605 Adjusted|0.0|0.0|0.0|0.0|0.0|0.0|0.0|0.0|0.0|0.0|0.0|0.0|0.0|0.0|0.0|0.0|0.0|0.0|0.0|
|BV650|0.0|0.0|0.0|0.0|0.0|0.0|0.0|0.0|0.0|0.0|0.0|0.0|0.0|0.0|0.0|0.0|0.0|0.0|0.0|
|BV711|0.0|0.0|0.0|0.0|0.0|0.0|0.0|0.0|0.0|0.0|0.0|0.0|0.0|0.0|0.0|0.0|0.0|0.0|0.0|
|BV750|0.0|0.0|0.0|0.0|0.0|0.0|0.0|0.0|0.0|0.0|0.0|0.0|0.0|0.0|0.0|0.0|0.0|0.0|0.0|
|BV785|0.0|0.0|0.0|0.0|0.0|0.0|0.0|0.0|0.0|0.0|0.0|0.0|0.0|0.0|0.0|0.0|0.0|0.0|0.0|
|BB515|0.0|0.0|0.0|0.0|0.0|0.0|0.0|0.0|0.0|0.0|0.0|0.0|0.0|0.0|0.0|0.0|0.0|0.0|0.0|
|FITC|0.0|0.0|0.0|0.0|0.0|0.0|0.0|0.0|0.0|0.0|0.0|0.0|0.0|0.0|0.0|0.0|0.0|0.0|0.0|
|SparkBlue-550|0.1|0.1|0.1|0.0|0.0|0.0|0.0|0.0|0.0|0.0|0.0|0.0|0.0|0.0|0.0|0.0|0.0|0.0|0.0|
|PE|0.0|0.0|0.0|0.0|0.0|0.0|0.0|0.0|0.0|0.0|0.0|0.0|0.0|0.0|0.0|0.0|0.0|0.0|0.0|
|PE-Dazzle594|0.1|0.1|0.1|0.1|0.0|0.0|0.0|0.0|0.0|0.0|0.0|0.0|0.0|0.0|0.0|0.0|0.0|0.0|0.0|
|PE-Alexa Fluor 610|0.2|0.2|0.2|0.1|0.1|0.1|0.1|0.0|0.0|0.0|0.0|0.0|0.0|0.0|0.0|0.0|0.0|0.0|0.0|
|PE-Cy5|0.2|0.4|0.4|0.3|0.2|0.1|0.1|0.1|0.1|0.1|0.0|0.0|0.0|0.0|0.0|0.0|0.0|0.0|0.0|
|PerCP|0.0|0.0|0.2|0.2|0.1|0.0|0.0|0.0|0.0|0.0|0.0|0.0|0.0|0.0|0.0|0.0|0.0|0.0|0.0|
|PerCP-Cy5.5|0.0|0.1|0.3|0.3|0.3|0.3|0.2|0.1|0.1|0.1|0.1|0.1|0.1|0.0|0.0|0.0|0.0|0.0|0.0|
|PerCP-eFluor 710|0.0|0.0|0.1|0.2|0.4|0.5|0.5|0.4|0.3|0.2|0.1|0.1|0.1|0.1|0.1|0.1|0.0|0.0|0.0|
|PE-Alexa Fluor 700|0.0|0.0|0.0|0.1|0.1|0.3|0.4|0.3|0.3|0.2|0.1|0.1|0.1|0.1|0.0|0.0|0.0|0.0|0.0|
|PE-Cy7|0.0|0.0|0.0|0.0|0.0|0.0|0.0|0.0|0.0|0.1|0.2|0.3|0.4|0.3|0.2|0.1|0.1|0.1|0.0|
|cFluorYG584|0.0|0.0|0.0|0.0|0.0|0.0|0.0|0.0|0.0|0.0|0.0|0.0|0.0|0.0|0.0|0.0|0.0|0.0|0.0|
|PE-Fire 810|0.0|0.0|0.0|0.0|0.0|0.0|0.0|0.0|0.0|0.0|0.0|0.0|0.1|0.2|0.2|0.3|0.2|0.2|0.1|
|APC|0.0|0.0|0.0|0.0|0.0|0.0|0.0|0.0|0.0|0.0|0.0|0.0|0.0|0.0|0.0|0.0|0.0|0.0|0.0|
|Alexa Fluor 647|0.0|0.0|0.0|0.0|0.0|0.0|0.0|0.0|0.0|0.0|0.0|0.0|0.0|0.0|0.0|0.0|0.0|0.0|0.0|
|Spark NIR 685|0.0|0.0|0.0|0.0|0.0|0.0|0.0|0.0|0.0|0.0|0.0|0.0|0.0|0.0|0.0|0.0|0.0|0.0|0.0|
|APC-R700|0.0|0.0|0.0|0.0|0.0|0.0|0.0|0.0|0.0|0.0|0.0|0.0|0.0|0.0|0.0|0.0|0.0|0.0|0.0|
|APC-H7|0.0|0.0|0.0|0.0|0.0|0.0|0.0|0.0|0.0|0.0|0.0|0.0|0.0|0.0|0.0|0.0|0.0|0.0|0.0|
|APC-Fire810|0.0|0.0|0.0|0.0|0.0|0.0|0.0|0.0|0.0|0.0|0.0|0.0|0.0|0.0|0.0|0.0|0.0|0.0|0.0|
|AF|0.0|0.0|0.0|0.0|0.0|0.0|0.0|0.0|0.0|0.0|0.0|0.0|0.0|0.0|0.0|0.0|0.0|0.0|0.0|

|Channel|YG10|YG11|YG12|YG13|YG14|YG15|YG16|YG17|YG18|YG19|YG20|YG21|YG22|
|---|---|---|---|---|---|---|---|---|---|---|---|---|---|
|BUV395|0.0|0.0|0.0|0.0|0.0|0.0|0.0|0.0|0.0|0.0|0.0|0.0|0.0|
|LiveDeadBlue|0.0|0.0|0.0|0.0|0.0|0.0|0.0|0.0|0.0|0.0|0.0|0.0|0.0|
|BUV496|0.0|0.0|0.0|0.0|0.0|0.0|0.0|0.0|0.0|0.0|0.0|0.0|0.0|
|BUV563|1.0|1.0|0.6|0.4|0.3|0.1|0.0|0.1|0.1|0.1|0.0|0.0|0.0|
|BUV615|0.1|0.2|0.5|0.9|1.0|0.4|0.0|0.2|0.3|0.2|0.2|0.1|0.1|
|BUV661|0.0|0.0|0.0|0.0|0.0|0.0|0.0|0.3|0.5|0.4|0.3|0.2|0.2|
|BUV737|0.0|0.0|0.0|0.0|0.0|0.0|0.0|0.0|0.0|0.0|0.0|0.0|0.0|
|BUV805|0.0|0.0|0.0|0.0|0.0|0.0|0.0|0.0|0.0|0.0|0.0|0.0|0.0|
|BV421|0.0|0.0|0.0|0.0|0.0|0.0|0.0|0.0|0.0|0.0|0.0|0.0|0.0|
|eFluor450|0.0|0.0|0.0|0.0|0.0|0.0|0.0|0.0|0.0|0.0|0.0|0.0|0.0|
|BV480|0.0|0.0|0.0|0.0|0.0|0.0|0.0|0.0|0.0|0.0|0.0|0.0|0.0|
|BV510|0.0|0.0|0.0|0.0|0.0|0.0|0.0|0.0|0.0|0.0|0.0|0.0|0.0|
|PacOrange|0.0|0.0|0.0|0.0|0.0|0.0|0.0|0.0|0.0|0.0|0.0|0.0|0.0|
|BV570|0.5|0.5|0.3|0.2|0.2|0.1|0.0|0.0|0.0|0.0|0.0|0.0|0.0|
|BV605 Adjusted|0.1|0.1|0.3|0.3|0.2|0.1|0.0|0.1|0.1|0.1|0.1|0.0|0.0|
|BV650|0.0|0.0|0.0|0.0|0.0|0.0|0.0|0.1|0.1|0.1|0.0|0.0|0.0|
|BV711|0.0|0.0|0.0|0.0|0.0|0.0|0.0|0.0|0.0|0.0|0.0|0.0|0.0|
|BV750|0.0|0.0|0.0|0.0|0.0|0.0|0.0|0.0|0.0|0.0|0.0|0.0|0.0|
|BV785|0.0|0.0|0.0|0.0|0.0|0.0|0.0|0.0|0.0|0.0|0.0|0.0|0.0|
|BB515|0.0|0.0|0.0|0.0|0.0|0.0|0.0|0.0|0.0|0.0|0.0|0.0|0.0|
|FITC|0.0|0.0|0.0|0.0|0.0|0.0|0.0|0.0|0.0|0.0|0.0|0.0|0.0|
|SparkBlue-550|0.0|0.1|0.0|0.0|0.0|0.0|0.0|0.0|0.0|0.0|0.0|0.0|0.0|
|PE|1.0|1.0|0.5|0.3|0.2|0.1|0.0|0.0|0.0|0.0|0.0|0.0|0.0|
|PE-Dazzle594|0.1|0.2|0.4|0.8|1.0|0.4|0.0|0.2|0.2|0.2|0.2|0.1|0.1|
|PE-Alexa Fluor 610|0.1|0.1|0.1|0.3|1.0|0.6|0.1|0.5|0.5|0.4|0.3|0.3|0.2|
|PE-Cy5|0.0|0.0|0.0|0.0|0.0|0.0|0.0|0.4|0.9|1.0|0.8|0.5|0.3|
|PerCP|0.0|0.0|0.0|0.0|0.0|0.0|0.0|0.0|0.1|0.3|0.3|0.1|0.1|
|PerCP-Cy5.5|0.0|0.0|0.0|0.0|0.0|0.0|0.0|0.0|0.1|0.3|0.4|0.4|0.3|
|PerCP-eFluor 710|0.0|0.0|0.0|0.0|0.0|0.0|0.0|0.0|0.0|0.1|0.2|0.3|0.4|
|PE-Alexa Fluor 700|0.9|0.9|0.4|0.3|0.2|0.1|0.0|0.0|0.1|0.1|0.2|0.4|0.7|
|PE-Cy7|0.1|0.1|0.0|0.0|0.0|0.0|0.0|0.0|0.0|0.0|0.0|0.0|0.0|
|cFluorYG584|0.7|1.0|0.7|0.4|0.3|0.1|0.0|0.1|0.1|0.1|0.0|0.0|0.0|
|PE-Fire 810|1.0|1.0|0.5|0.3|0.2|0.1|0.0|0.1|0.1|0.0|0.1|0.1|0.1|
|APC|0.0|0.0|0.0|0.0|0.0|0.0|0.0|0.3|0.6|0.5|0.3|0.2|0.1|
|Alexa Fluor 647|0.0|0.0|0.0|0.0|0.0|0.0|0.0|0.1|0.2|0.2|0.2|0.1|0.1|
|Spark NIR 685|0.0|0.0|0.0|0.0|0.0|0.0|0.0|0.0|0.1|0.2|0.4|0.3|0.2|
|APC-R700|0.0|0.0|0.0|0.0|0.0|0.0|0.0|0.0|0.0|0.1|0.2|0.4|0.6|
|APC-H7|0.0|0.0|0.0|0.0|0.0|0.0|0.0|0.0|0.0|0.0|0.0|0.0|0.0|
|APC-Fire810|0.0|0.0|0.0|0.0|0.0|0.0|0.0|0.1|0.1|0.1|0.1|0.0|0.0|
|AF|0.1|0.1|0.1|0.1|0.1|0.0|0.0|0.0|0.1|0.1|0.0|0.0|0.1|

|Channel|YG23|YG24|YG25|YG26|YG27|YG28|YG29|YG30|YG31|YG32|YG33|YG34|YG35|
|---|---|---|---|---|---|---|---|---|---|---|---|---|---|
|BUV395|0.0|0.0|0.0|0.0|0.0|0.0|0.0|0.0|0.0|0.0|0.0|0.0|0.0|
|LiveDeadBlue|0.0|0.0|0.0|0.0|0.0|0.0|0.0|0.0|0.0|0.0|0.0|0.0|0.0|
|BUV496|0.0|0.0|0.0|0.0|0.0|0.0|0.0|0.0|0.0|0.0|0.0|0.0|0.0|
|BUV563|0.0|0.0|0.0|0.0|0.0|0.0|0.0|0.0|0.0|0.0|0.0|0.0|0.0|
|BUV615|0.1|0.1|0.0|0.0|0.0|0.0|0.0|0.0|0.0|0.0|0.0|0.0|0.0|
|BUV661|0.1|0.1|0.1|0.1|0.0|0.0|0.0|0.0|0.0|0.0|0.0|0.0|0.0|
|BUV737|0.1|0.1|0.1|0.1|0.1|0.0|0.0|0.0|0.0|0.0|0.0|0.0|0.0|
|BUV805|0.0|0.0|0.0|0.0|0.0|0.0|0.0|0.0|0.0|0.0|0.0|0.0|0.0|
|BV421|0.0|0.0|0.0|0.0|0.0|0.0|0.0|0.0|0.0|0.0|0.0|0.0|0.0|
|eFluor450|0.0|0.0|0.0|0.0|0.0|0.0|0.0|0.0|0.0|0.0|0.0|0.0|0.0|
|BV480|0.0|0.0|0.0|0.0|0.0|0.0|0.0|0.0|0.0|0.0|0.0|0.0|0.0|
|BV510|0.0|0.0|0.0|0.0|0.0|0.0|0.0|0.0|0.0|0.0|0.0|0.0|0.0|
|PacOrange|0.0|0.0|0.0|0.0|0.0|0.0|0.0|0.0|0.0|0.0|0.0|0.0|0.0|
|BV570|0.0|0.0|0.0|0.0|0.0|0.0|0.0|0.0|0.0|0.0|0.0|0.0|0.0|
|BV605 Adjusted|0.0|0.0|0.0|0.0|0.0|0.0|0.0|0.0|0.0|0.0|0.0|0.0|0.0|
|BV650|0.0|0.0|0.0|0.0|0.0|0.0|0.0|0.0|0.0|0.0|0.0|0.0|0.0|
|BV711|0.0|0.0|0.0|0.0|0.0|0.0|0.0|0.0|0.0|0.0|0.0|0.0|0.0|
|BV750|0.0|0.0|0.0|0.0|0.0|0.0|0.0|0.0|0.0|0.0|0.0|0.0|0.0|
|BV785|0.0|0.0|0.0|0.0|0.0|0.0|0.0|0.0|0.0|0.0|0.0|0.0|0.0|
|BB515|0.0|0.0|0.0|0.0|0.0|0.0|0.0|0.0|0.0|0.0|0.0|0.0|0.0|
|FITC|0.0|0.0|0.0|0.0|0.0|0.0|0.0|0.0|0.0|0.0|0.0|0.0|0.0|
|SparkBlue-550|0.0|0.0|0.0|0.0|0.0|0.0|0.0|0.0|0.0|0.0|0.0|0.0|0.0|
|PE|0.0|0.0|0.0|0.0|0.0|0.0|0.0|0.0|0.0|0.0|0.0|0.0|0.0|
|PE-Dazzle594|0.1|0.0|0.0|0.0|0.0|0.0|0.0|0.0|0.0|0.0|0.0|0.0|0.0|
|PE-Alexa Fluor 610|0.2|0.1|0.1|0.1|0.0|0.0|0.0|0.0|0.0|0.0|0.0|0.0|0.0|
|PE-Cy5|0.3|0.2|0.2|0.2|0.1|0.1|0.1|0.0|0.0|0.0|0.0|0.0|0.0|
|PerCP|0.0|0.1|0.1|0.1|0.0|0.0|0.0|0.0|0.0|0.0|0.0|0.0|0.0|
|PerCP-Cy5.5|0.2|0.2|0.1|0.1|0.1|0.1|0.1|0.0|0.0|0.0|0.0|0.0|0.0|
|PerCP-eFluor 710|0.4|0.3|0.2|0.2|0.1|0.1|0.1|0.1|0.1|0.0|0.0|0.0|0.0|
|PE-Alexa Fluor 700|1.0|1.0|0.8|0.5|0.3|0.2|0.2|0.2|0.1|0.1|0.1|0.1|0.0|
|PE-Cy7|0.0|0.0|0.1|0.3|0.5|0.9|1.0|0.9|0.6|0.4|0.3|0.2|0.1|
|cFluorYG584|0.0|0.0|0.0|0.0|0.0|0.0|0.0|0.0|0.0|0.0|0.0|0.0|0.0|
|PE-Fire 810|0.0|0.0|0.0|0.0|0.1|0.1|0.3|0.5|0.6|0.7|0.6|0.4|0.3|
|APC|0.1|0.1|0.1|0.1|0.0|0.0|0.0|0.0|0.0|0.0|0.0|0.0|0.0|
|Alexa Fluor 647|0.1|0.1|0.1|0.0|0.0|0.0|0.0|0.0|0.0|0.0|0.0|0.0|0.0|
|Spark NIR 685|0.2|0.1|0.1|0.1|0.1|0.1|0.0|0.0|0.0|0.0|0.0|0.0|0.0|
|APC-R700|0.6|0.5|0.3|0.2|0.2|0.1|0.1|0.1|0.1|0.0|0.0|0.0|0.0|
|APC-H7|0.0|0.0|0.0|0.1|0.2|0.4|0.5|0.5|0.4|0.3|0.2|0.1|0.1|
|APC-Fire810|0.0|0.0|0.0|0.0|0.0|0.1|0.1|0.3|0.4|0.4|0.4|0.3|0.2|
|AF|0.0|0.0|0.0|0.0|0.0|0.0|0.0|0.0|0.0|0.0|0.0|0.0|0.0|

|Channel|R17|R18|R19|R20|R21|R22|R23|R24|R25|R26|R27|R28|R29|R30|R31|R32|R33|R34|R35|
|---|---|---|---|---|---|---|---|---|---|---|---|---|---|---|---|---|---|---|---|
|BUV395|0.0|0.0|0.0|0.0|0.0|0.0|0.0|0.0|0.0|0.0|0.0|0.0|0.0|0.0|0.0|0.0|0.0|0.0|0.0|
|LiveDeadBlue|0.0|0.0|0.0|0.0|0.0|0.0|0.0|0.0|0.0|0.0|0.0|0.0|0.0|0.0|0.0|0.0|0.0|0.0|0.0|
|BUV496|0.0|0.0|0.0|0.0|0.0|0.0|0.0|0.0|0.0|0.0|0.0|0.0|0.0|0.0|0.0|0.0|0.0|0.0|0.0|
|BUV563|0.0|0.0|0.0|0.0|0.0|0.0|0.0|0.0|0.0|0.0|0.0|0.0|0.0|0.0|0.0|0.0|0.0|0.0|0.0|
|BUV615|0.0|0.0|0.0|0.0|0.0|0.0|0.0|0.0|0.0|0.0|0.0|0.0|0.0|0.0|0.0|0.0|0.0|0.0|0.0|
|BUV661|0.9|1.0|0.8|0.5|0.4|0.3|0.3|0.2|0.2|0.1|0.1|0.1|0.0|0.0|0.0|0.0|0.0|0.0|0.0|
|BUV737|0.0|0.0|0.0|0.0|0.0|0.1|0.3|0.5|0.6|0.5|0.3|0.2|0.2|0.1|0.1|0.1|0.1|0.1|0.0|
|BUV805|0.0|0.0|0.0|0.0|0.0|0.0|0.0|0.0|0.0|0.0|0.0|0.0|0.1|0.2|0.2|0.2|0.2|0.1|0.1|
|BV421|0.0|0.0|0.0|0.0|0.0|0.0|0.0|0.0|0.0|0.0|0.0|0.0|0.0|0.0|0.0|0.0|0.0|0.0|0.0|
|eFluor450|0.0|0.0|0.0|0.0|0.0|0.0|0.0|0.0|0.0|0.0|0.0|0.0|0.0|0.0|0.0|0.0|0.0|0.0|0.0|
|BV480|0.0|0.0|0.0|0.0|0.0|0.0|0.0|0.0|0.0|0.0|0.0|0.0|0.0|0.0|0.0|0.0|0.0|0.0|0.0|
|BV510|0.0|0.0|0.0|0.0|0.0|0.0|0.0|0.0|0.0|0.0|0.0|0.0|0.0|0.0|0.0|0.0|0.0|0.0|0.0|
|PacOrange|0.0|0.0|0.0|0.0|0.0|0.0|0.0|0.0|0.0|0.0|0.0|0.0|0.0|0.0|0.0|0.0|0.0|0.0|0.0|
|BV570|0.0|0.0|0.0|0.0|0.0|0.0|0.0|0.0|0.0|0.0|0.0|0.0|0.0|0.0|0.0|0.0|0.0|0.0|0.0|
|BV605 Adjusted|0.0|0.0|0.0|0.0|0.0|0.0|0.0|0.0|0.0|0.0|0.0|0.0|0.0|0.0|0.0|0.0|0.0|0.0|0.0|
|BV650|0.1|0.1|0.0|0.0|0.0|0.0|0.0|0.0|0.0|0.0|0.0|0.0|0.0|0.0|0.0|0.0|0.0|0.0|0.0|
|BV711|0.0|0.0|0.0|0.0|0.1|0.1|0.1|0.1|0.1|0.1|0.1|0.0|0.0|0.0|0.0|0.0|0.0|0.0|0.0|
|BV750|0.0|0.0|0.0|0.0|0.0|0.0|0.0|0.0|0.0|0.0|0.0|0.0|0.0|0.0|0.0|0.0|0.0|0.0|0.0|
|BV785|0.0|0.0|0.0|0.0|0.0|0.0|0.0|0.0|0.0|0.0|0.0|0.0|0.0|0.0|0.0|0.0|0.0|0.0|0.0|
|BB515|0.0|0.0|0.0|0.0|0.0|0.0|0.0|0.0|0.0|0.0|0.0|0.0|0.0|0.0|0.0|0.0|0.0|0.0|0.0|
|FITC|0.0|0.0|0.0|0.0|0.0|0.0|0.0|0.0|0.0|0.0|0.0|0.0|0.0|0.0|0.0|0.0|0.0|0.0|0.0|
|SparkBlue-550|0.0|0.0|0.0|0.0|0.0|0.0|0.0|0.0|0.0|0.0|0.0|0.0|0.0|0.0|0.0|0.0|0.0|0.0|0.0|
|PE|0.0|0.0|0.0|0.0|0.0|0.0|0.0|0.0|0.0|0.0|0.0|0.0|0.0|0.0|0.0|0.0|0.0|0.0|0.0|
|PE-Dazzle594|0.0|0.0|0.0|0.0|0.0|0.0|0.0|0.0|0.0|0.0|0.0|0.0|0.0|0.0|0.0|0.0|0.0|0.0|0.0|
|PE-Alexa Fluor 610|0.0|0.0|0.0|0.0|0.0|0.0|0.0|0.0|0.0|0.0|0.0|0.0|0.0|0.0|0.0|0.0|0.0|0.0|0.0|
|PE-Cy5|0.1|0.1|0.2|0.1|0.1|0.0|0.0|0.0|0.0|0.0|0.0|0.0|0.0|0.0|0.0|0.0|0.0|0.0|0.0|
|PerCP|0.0|0.0|0.1|0.1|0.0|0.0|0.0|0.0|0.0|0.0|0.0|0.0|0.0|0.0|0.0|0.0|0.0|0.0|0.0|
|PerCP-Cy5.5|0.0|0.0|0.1|0.2|0.2|0.2|0.1|0.1|0.1|0.1|0.0|0.0|0.0|0.0|0.0|0.0|0.0|0.0|0.0|
|PerCP-eFluor 710|0.0|0.0|0.0|0.1|0.1|0.2|0.2|0.2|0.1|0.1|0.1|0.0|0.0|0.0|0.0|0.0|0.0|0.0|0.0|
|PE-Alexa Fluor 700|0.0|0.0|0.0|0.0|0.0|0.0|0.1|0.1|0.0|0.0|0.0|0.0|0.0|0.0|0.0|0.0|0.0|0.0|0.0|
|PE-Cy7|0.0|0.0|0.0|0.0|0.0|0.0|0.0|0.0|0.0|0.0|0.0|0.0|0.0|0.0|0.0|0.0|0.0|0.0|0.0|
|cFluorYG584|0.0|0.0|0.0|0.0|0.0|0.0|0.0|0.0|0.0|0.0|0.0|0.0|0.0|0.0|0.0|0.0|0.0|0.0|0.0|
|PE-Fire 810|0.0|0.0|0.0|0.0|0.0|0.0|0.0|0.0|0.0|0.0|0.0|0.0|0.0|0.0|0.0|0.0|0.0|0.0|0.0|
|APC|0.8|1.0|0.7|0.4|0.2|0.2|0.2|0.2|0.2|0.1|0.1|0.1|0.0|0.0|0.0|0.0|0.0|0.0|0.0|
|Alexa Fluor 647|0.5|0.8|1.0|0.8|0.4|0.3|0.2|0.2|0.2|0.2|0.1|0.1|0.1|0.0|0.0|0.0|0.0|0.0|0.0|
|Spark NIR 685|0.1|0.3|0.6|1.0|0.9|0.6|0.4|0.3|0.3|0.2|0.2|0.2|0.1|0.1|0.1|0.1|0.1|0.0|0.0|
|APC-R700|0.0|0.1|0.1|0.3|0.5|0.9|1.0|0.7|0.5|0.4|0.3|0.2|0.2|0.1|0.1|0.1|0.1|0.0|0.0|
|APC-H7|0.0|0.0|0.0|0.0|0.0|0.0|0.0|0.0|0.1|0.1|0.4|0.7|0.9|1.0|0.8|0.6|0.4|0.3|0.2|
|APC-Fire810|0.2|0.2|0.1|0.1|0.1|0.0|0.0|0.0|0.0|0.0|0.1|0.1|0.3|0.5|0.8|1.0|0.9|0.6|0.4|
|AF|0.0|0.0|0.0|0.0|0.0|0.0|0.0|0.0|0.0|0.0|0.0|0.0|0.0|0.0|0.0|0.0|0.0|0.0|0.0|

| Instrument A | | | | | |
|---|---|---|---|---|---|
| **Feature Name (Primary)** | **Feature Name (Secondary)** | **Scaling Type** | **Cofactor** | **Min** | **Max** |
| Time | | None (linear) | | 0 | 1000000 |
| SSC-H | | None (linear) | | 0 | 4194304 |
| SSC-A | | None (linear) | | 0 | 4194304 |
| FSC-H | | None (linear) | | 0 | 4194304 |
| FSC-A | | None (linear) | | 0 | 4194304 |
| SSC-B-H | | None (linear) | | 0 | 4194304 |
| SSC-B-A | | None (linear) | | 0 | 4194304 |
| BUV395-A | CD45RA | Arcsinh | 6000 | -5000 | 1000000 |
| LIVE DEAD Blue-A | Viable | Arcsinh | 1500 | -10000 | 1000000 |
| BUV496-A | CD16 | Arcsinh | 20000 | -30000 | 1000000 |
| BUV563-A | CCR5 | Arcsinh | 10000 | -50000 | 1000000 |
| BUV615-A | CD314 | Arcsinh | 6000 | -20000 | 1000000 |
| BUV661-A | CD39 | Arcsinh | 4000 | -10000 | 1000000 |
| BUV737-A | CD56 | Arcsinh | 3000 | -5000 | 1000000 |
| BUV805-A | CD8 | Arcsinh | 6000 | -5000 | 1000000 |
| BV421-A | CCR7 | Arcsinh | 1000 | -5000 | 1000000 |
| eFluor 450-A | CD11c | Arcsinh | 3000 | -5000 | 1000000 |
| BV480-A | IgD | Arcsinh | 5000 | -5000 | 1000000 |
| BV510-A | CD3 | Arcsinh | 10000 | -20000 | 1000000 |
| Pacific Orange-A | CD20 | Arcsinh | 10000 | -20000 | 1000000 |
| BV570-A | IgM | Arcsinh | 6000 | -10000 | 1000000 |
| BV605-A | IgG | Arcsinh | 5000 | -5000 | 1000000 |
| BV650-A | CD28 | Arcsinh | 3000 | -5000 | 1000000 |
| BV711-A | CCR6 | Arcsinh | 5000 | -20000 | 1000000 |
| BV750-A | CXCR5 | Arcsinh | 3000 | -5000 | 1000000 |
| BV785-A | PD-1 | Arcsinh | 5000 | -10000 | 1000000 |
| BB515-A | CD141 | Arcsinh | 10000 | -10000 | 1000000 |
| FITC-A | CD57 | Arcsinh | 20000 | -50000 | 1000000 |
| Spark Blue 550-A | CD14 | Arcsinh | 6000 | -20000 | 1000000 |
| PE-A | NKG2C | Arcsinh | 10000 | -20000 | 1000000 |
| PE-Dazzle594-A | CD337 | Arcsinh | 10000 | -20000 | 1000000 |
| PE-Alexa Fluor 610-A | CD24 | Arcsinh | 10000 | -20000 | 1000000 |
| PE-Cy5-A | CD95 | Arcsinh | 10000 | -10000 | 1000000 |
| PerCP-A | CD45 | Arcsinh | 6000 | -5000 | 1000000 |
| PerCP-Cy5.5-A | CD2 | Arcsinh | 6000 | -10000 | 1000000 |
| PerCP-eFluor 710-A | ydTCR | Arcsinh | 10000 | -50000 | 1000000 |
| PE-Alexa Fluor 700-A | CD25 | Arcsinh | 6000 | -10000 | 1000000 |
| PE-Cy7-A | CXCR3 | Arcsinh | 6000 | -5000 | 1000000 |
| cFluor YG584-A | CD4 | Arcsinh | 6000 | -10000 | 1000000 |
| PE-Fire 810-A | HLA-DR | Arcsinh | 6000 | -5000 | 1000000 |
| APC-A | NKG2A | Arcsinh | 8000 | -20000 | 1000000 |
| Alexa Fluor 647-A | CD1c | Arcsinh | 20000 | -30000 | 1000000 |
| Spark NIR 685-A | CD19 | Arcsinh | 10000 | -30000 | 1000000 |
| APC-R700-A | CD127 | Arcsinh | 3000 | -5000 | 1000000 |
| APC-H7-A | CD27 | Arcsinh | 4000 | -5000 | 1000000 |
| APC-Fire810-A | CD38 | Arcsinh | 5000 | -10000 | 1000000 |
| AF-A | | Arcsinh | 6000 | -10000 | 4194304 |

| Instrument B | | | | | |
|---|---|---|---|---|---|
| **Feature Name (Primary)** | **Feature Name (Secondary)** | **Scaling Type** | **Cofactor** | **Min** | **Max** |
| TIME | Time | None (linear) | | 0 | 320 |
| SSC-H | | None (linear) | | 0 | 500000 |
| SSC-A | | None (linear) | | 0 | 1048576 |
| SSC-W | | None (linear) | | 0 | 500000 |
| FSC-H | | None (linear) | | 0 | 500000 |
| FSC-A | | None (linear) | | 0 | 1048576 |
| FSC-W | | None (linear) | | 0 | 500000 |
| BUV395-A | CD45RA | Arcsinh | 2000 | -5000 | 1000000 |
| LIVE DEAD Blue-A | Viable | Arcsinh | 1000 | -10000 | 1000000 |
| BUV496-A | CD16 | Arcsinh | 6000 | -10000 | 1000000 |
| BUV563-A | CCR5 | Arcsinh | 2000 | -30000 | 1000000 |
| BUV615-A | CD314 | Arcsinh | 2000 | -10000 | 1000000 |
| BUV661-A | CD39 | Arcsinh | 1000 | -5000 | 1000000 |
| BUV737-A | CD56 | Arcsinh | 400 | -5000 | 1000000 |
| BUV805-A | CD8 | Arcsinh | 500 | -5000 | 1000000 |
| BV421-A | CCR7 | Arcsinh | 3000 | -15000 | 1000000 |
| eFluor 450-A | CD11c | Arcsinh | 10000 | -20000 | 1000000 |
| BV480-A | IgD | Arcsinh | 25000 | -20000 | 1000000 |
| BV510-A | CD3 | Arcsinh | 40000 | -100000 | 1000000 |
| Pacific Orange-A | CD20 | Arcsinh | 60000 | -50000 | 1000000 |
| BV570-A | IgM | Arcsinh | 15000 | -15000 | 1000000 |
| BV605-A | IgG | Arcsinh | 15000 | -10000 | 1000000 |
| BV650-A | CD28 | Arcsinh | 2000 | -10000 | 1000000 |
| BV711-A | CCR6 | Arcsinh | 10000 | -20000 | 1000000 |
| BV750-A | CXCR5 | Arcsinh | 6000 | -20000 | 1000000 |
| BV785-A | PD-1 | Arcsinh | 8000 | -20000 | 1000000 |
| BB515-A | CD141 | Arcsinh | 10000 | -10000 | 1000000 |
| FITC-A | CD57 | Arcsinh | 8000 | -50000 | 1000000 |
| Spark Blue 550-A | CD14 | Arcsinh | 10000 | -10000 | 1000000 |
| PE-A | NKG2C | Arcsinh | 8000 | -70000 | 1000000 |
| PE-Dazzle594-A | CD337 | Arcsinh | 5000 | -20000 | 1000000 |
| PE-Alexa Fluor 610-A | CD24 | Arcsinh | 4000 | -15000 | 1000000 |
| PE-Cy5-A | CD95 | Arcsinh | 5000 | -10000 | 1000000 |
| PerCP-A | CD45 | Arcsinh | 2000 | -5000 | 1000000 |
| PerCP-Cy5.5-A | CD2 | Arcsinh | 5000 | -50000 | 1000000 |
| PerCP-eFluor 710-A | ydTCR | Arcsinh | 8000 | -30000 | 1000000 |
| PE-Alexa Fluor 700-A | CD25 | Arcsinh | 4000 | -10000 | 1000000 |
| PE-Cy7-A | CXCR3 | Arcsinh | 2000 | -10000 | 1000000 |
| cFluor YG584-A | CD4 | Arcsinh | 5000 | -25000 | 1000000 |
| PE-Fire 810-A | HLA-DR | Arcsinh | 4000 | -5000 | 1000000 |
| APC-A | NKG2A | Arcsinh | 8000 | -20000 | 1000000 |
| Alexa Fluor 647-A | CD1c | Arcsinh | 10000 | -20000 | 1000000 |
| Spark NIR 685-A | CD19 | Arcsinh | 5000 | -10000 | 1000000 |
| APC-R700-A | CD127 | Arcsinh | 1000 | -5000 | 1000000 |
| APC-H7-A | CD27 | Arcsinh | 500 | -2000 | 1000000 |
| APC-Fire810-A | CD38 | Arcsinh | 3000 | -10000 | 1000000 |
| AF-A | | Arcsinh | 40000 | -500000 | 1000000 |

| Reference/Spillover | CD45RA BUV395 | Dead LIVE DEAD Blue | CD16 BUV496 | CCR5 BUV563 | CD314 BUV615 | CD39 BUV661 | CD56 BUV737 | CD8 BUV805 | CCR7 BV421 | CD11c eFluor 450 | IgD BV480 | CD3 BV510 |
|---|---|---|---|---|---|---|---|---|---|---|---|---|
| CD45RA BUV395 | 0.00 | 3.76 | 2.29 | 0.63 | 0.33 | 0.00 | 0.14 | 0.00 | 0.42 | 0.50 | 0.92 | 2.63 |
| Dead LIVE DEAD Blue | 2.39 | 0.00 | 5.32 | 2.05 | 0.52 | 0.00 | 0.00 | 0.37 | 1.57 | 4.13 | 2.52 | 7.71 |
| CD16 BUV496 | 0.64 | 0.61 | 0.00 | 2.81 | 0.99 | 0.45 | 0.44 | 0.33 | 0.42 | 0.72 | 1.98 | 11.90 |
| CCR5 BUV563 | 0.28 | 0.00 | 6.03 | 0.00 | 2.07 | 1.12 | 0.57 | 0.00 | 0.00 | 0.61 | 0.00 | 5.56 |
| CD314 BUV615 | 0.91 | 7.02 | 11.88 | 1.05 | 0.00 | 2.12 | 2.59 | 2.47 | 1.23 | 0.61 | 2.04 | 9.38 |
| CD39 BUV661 | 1.57 | 0.00 | 5.41 | 2.58 | 0.26 | 0.00 | 2.92 | 2.22 | 0.71 | 1.59 | 0.32 | 8.19 |
| CD56 BUV737 | 0.00 | 0.00 | 0.00 | 1.30 | 0.00 | 1.11 | 0.00 | 5.08 | 0.58 | 0.41 | 0.61 | 1.03 |
| CD8 BUV805 | 1.18 | 1.26 | 1.15 | 0.54 | 0.21 | 0.35 | 1.72 | 0.00 | 0.00 | 0.19 | 0.39 | 0.00 |
| CCR7 BV421 | 0.00 | 2.38 | 0.00 | 0.00 | 0.00 | 0.49 | 0.00 | 0.00 | 0.00 | 2.57 | 2.03 | 4.15 |
| CD11c eFluor 450 | 0.54 | 1.63 | 6.63 | 3.98 | 1.10 | 1.06 | 0.00 | 0.65 | 1.73 | 0.00 | 5.17 | 20.71 |
| IgD BV480 | 1.14 | 2.31 | 15.83 | 3.14 | 0.89 | 0.31 | 0.24 | 0.28 | 0.59 | 1.34 | 0.00 | 10.38 |
| CD3 BV510 | 0.58 | 1.43 | 15.89 | 6.82 | 1.25 | 0.78 | 0.81 | 0.64 | 0.53 | 0.94 | 2.68 | 0.00 |
| CD20 Pacific Orange | 0.60 | 0.00 | 2.61 | 3.24 | 1.14 | 0.00 | 0.17 | 0.00 | 0.49 | 0.95 | 1.82 | 6.64 |
| IgM BV570 | 0.74 | 0.00 | 1.39 | 8.71 | 1.96 | 0.94 | 0.93 | 0.96 | 1.84 | 0.92 | 2.22 | 4.79 |
| IgG BV605 | 0.88 | 0.00 | 6.23 | 4.49 | 3.45 | 1.21 | 1.28 | 0.95 | 1.96 | 3.44 | 3.64 | 2.21 |
| CD28 BV650 | 0.10 | 1.93 | 0.00 | 0.00 | 0.72 | 2.68 | 1.32 | 1.14 | 0.94 | 0.70 | 0.00 | 0.00 |
| CCR6 BV711 | 1.03 | 2.54 | 5.45 | 1.02 | 1.60 | 0.83 | 3.07 | 2.16 | 1.65 | 2.26 | 0.00 | 8.07 |
| CXCR5 BV750 | 0.14 | 0.00 | 0.00 | 1.27 | 0.00 | 0.40 | 3.96 | 2.25 | 0.00 | 1.50 | 1.80 | 5.59 |
| PD-1 BV785 | 1.06 | 2.15 | 5.31 | 0.00 | 1.02 | 0.22 | 1.53 | 2.95 | 1.21 | 1.05 | 0.00 | 4.48 |
| CD141 BB515 | 0.97 | 1.73 | 12.94 | 4.82 | 1.65 | 0.98 | 0.80 | 1.18 | 0.00 | 3.47 | 3.05 | 14.97 |
| CD57 FITC | 0.34 | 0.00 | 4.97 | 1.90 | 0.81 | 0.29 | 0.00 | 0.00 | 0.00 | 0.18 | 0.59 | 2.96 |
| CD14 Spark Blue 550 | 0.43 | 1.19 | 7.02 | 3.34 | 1.75 | 0.75 | 0.49 | 0.57 | 0.79 | 2.07 | 2.02 | 7.29 |
| CD45 PerCP | 0.00 | 0.78 | 2.32 | 1.25 | 0.43 | 2.49 | 2.25 | 1.63 | 0.35 | 0.00 | 0.76 | 1.54 |
| CD2 PerCP-Cy5.5 | 0.35 | 2.36 | 0.00 | 0.00 | 0.00 | 1.88 | 2.56 | 1.83 | 0.54 | 0.00 | 1.51 | 0.00 |
| TCRgd PerCP-eFluor 710 | 0.00 | 0.82 | 5.06 | 2.34 | 0.69 | 1.40 | 1.95 | 1.30 | 0.38 | 2.06 | 0.00 | 6.05 |
| NKG2C PE | 1.03 | 0.00 | 9.59 | 4.39 | 2.99 | 0.00 | 0.00 | 0.00 | 0.00 | 0.95 | 3.15 | 7.20 |
| CD4 cFluor YG584 | 0.22 | 0.30 | 0.00 | 0.76 | 0.49 | 0.56 | 0.11 | 0.26 | 0.22 | 0.34 | 0.28 | 0.41 |
| CD337 PE-Dazzle594 | 0.00 | 0.00 | 3.18 | 1.18 | 2.00 | 0.75 | 0.00 | 0.89 | 0.51 | 0.86 | 1.03 | 2.57 |
| CD24 PE-Alexa Fluor 610 | 0.00 | 0.00 | 3.76 | 0.71 | 3.02 | 1.25 | 0.89 | 0.61 | 0.68 | 0.95 | 0.00 | 1.37 |
| CD95 PE-Cy5 | 0.00 | 1.49 | 3.86 | 1.17 | 1.41 | 1.45 | 0.91 | 0.74 | 0.19 | 0.54 | 0.70 | 1.34 |
| CD25 PE-Alexa Fluor 700 | 0.27 | 2.03 | 4.55 | 3.38 | 0.00 | 0.39 | 0.93 | 0.32 | 0.00 | 1.79 | 0.00 | 4.24 |
| CXCR3 PE-Cy7 | 0.62 | 2.15 | 1.68 | 0.00 | 0.00 | 0.29 | 0.83 | 1.50 | 0.34 | 0.00 | 0.81 | 0.00 |
| HLA-DR PE-Fire 810 | 0.29 | 0.00 | 0.94 | 1.70 | 0.18 | 0.46 | 1.19 | 3.08 | 0.33 | 0.30 | 0.61 | 1.35 |
| NKG2A APC | 0.00 | 0.00 | 0.00 | 1.46 | 0.66 | 1.59 | 1.25 | 1.04 | 0.42 | 0.00 | 0.00 | 0.00 |
| CD1c AF647 | 0.00 | 0.00 | 0.00 | 0.00 | 0.00 | 0.38 | 0.32 | 0.31 | 0.00 | 1.67 | 0.00 | 6.41 |
| CD19 Spark NIR 685 | 0.78 | 0.00 | 3.59 | 2.99 | 0.62 | 1.01 | 0.00 | 0.00 | 0.00 | 2.63 | 2.79 | 4.15 |
| CD127 APC-R700 | 0.42 | 3.77 | 0.00 | 0.00 | 0.63 | 0.00 | 1.19 | 1.24 | 0.00 | 0.00 | 0.69 | 5.07 |
| CD27 APC-H7 | 0.00 | 1.73 | 0.00 | 0.00 | 0.00 | 0.00 | 0.68 | 1.54 | 0.00 | 0.00 | 0.00 | 0.00 |
| CD38 APC-Fire 810 | 0.00 | 0.00 | 0.82 | 0.00 | 0.25 | 0.32 | 0.31 | 2.30 | 0.00 | 0.00 | 0.31 | 2.28 |
| Sum | 19.50 | 45.37 | 155.69 | 75.01 | 35.09 | 30.29 | 38.36 | 42.80 | 20.61 | 42.24 | 46.43 | 182.60 |

| Reference/Spillover | CD20 Pacific Orange | IgM BV570 | IgG BV605 | CD28 BV650 | CCR6 BV711 | CXCR5 BV750 | PD-1 BV785 | CD141 BB515 | CD57 FITC | CD14 Spark Blue 550 | CD45 PerCP | CD2 PerCP-Cy5.5 | TCRgd PerCP-eFluor 710 | NKG2C PE |
|---|---|---|---|---|---|---|---|---|---|---|---|---|---|---|
| CD45RA BUV395 | 2.83 | 0.34 | 0.00 | 0.81 | 0.14 | 0.00 | 0.51 | 1.58 | 0.98 | 0.00 | 0.27 | 0.44 | 0.40 | 0.36 |
| Dead LIVE DEAD Blue | 5.67 | 1.92 | 0.70 | 0.00 | 0.09 | 0.00 | 0.00 | 0.00 | 0.00 | 0.97 | 0.00 | 1.56 | 0.27 | 1.57 |
| CD16 BUV496 | 9.17 | 2.39 | 1.31 | 0.57 | 0.21 | 0.52 | 0.26 | 5.59 | 4.78 | 1.48 | 0.46 | 0.68 | 0.34 | 1.58 |
| CCR5 BUV563 | 0.00 | 3.43 | 1.36 | 0.00 | 0.95 | 0.00 | 0.00 | 8.35 | 5.19 | 2.89 | 2.03 | 3.11 | 0.00 | 4.55 |
| CD314 BUV615 | 0.00 | 0.00 | 3.65 | 4.68 | 1.05 | 1.01 | 2.23 | 6.69 | 3.92 | 3.62 | 2.23 | 0.00 | 2.26 | 3.05 |
| CD39 BUV661 | 4.01 | 2.49 | 0.00 | 3.00 | 1.84 | 0.00 | 0.00 | 2.04 | 0.00 | 1.63 | 2.67 | 2.23 | 2.21 | 3.59 |
| CD56 BUV737 | 0.00 | 0.23 | 0.69 | 0.00 | 1.70 | 3.49 | 1.88 | 1.58 | 0.00 | 0.00 | 3.37 | 5.30 | 5.60 | 0.00 |
| CD8 BUV805 | 1.51 | 0.00 | 0.28 | 0.54 | 0.48 | 1.31 | 3.58 | 0.00 | 1.03 | 0.00 | 1.55 | 1.62 | 1.50 | 0.00 |
| CCR7 BV421 | 3.07 | 1.31 | 0.19 | 1.25 | 0.00 | 0.00 | 0.00 | 0.00 | 2.39 | 1.30 | 0.00 | 0.00 | 0.00 | 0.68 |
| CD11c eFluor 450 | 10.55 | 5.82 | 3.52 | 2.20 | 1.35 | 1.40 | 0.00 | 7.14 | 5.64 | 4.18 | 2.49 | 1.70 | 1.83 | 3.31 |
| IgD BV480 | 12.18 | 4.34 | 2.56 | 0.71 | 0.43 | 0.32 | 0.37 | 6.26 | 5.96 | 2.11 | 0.32 | 0.26 | 0.00 | 1.78 |
| CD3 BV510 | 9.65 | 4.77 | 2.79 | 1.86 | 1.00 | 0.73 | 0.79 | 2.02 | 1.63 | 0.99 | 1.02 | 0.83 | 0.41 | 2.69 |
| CD20 Pacific Orange | 0.00 | 4.65 | 2.89 | 2.31 | 0.62 | 0.59 | 0.41 | 0.85 | 0.00 | 1.62 | 0.37 | 0.36 | 0.88 | 2.43 |
| IgM BV570 | 6.39 | 0.00 | 2.74 | 2.19 | 1.34 | 0.94 | 1.30 | 0.54 | 4.29 | 1.40 | 2.86 | 1.36 | 1.31 | 3.70 |
| IgG BV605 | 6.28 | 4.45 | 0.00 | 3.53 | 2.40 | 1.78 | 1.98 | 4.88 | 9.94 | 3.53 | 5.09 | 3.95 | 1.39 | 6.15 |
| CD28 BV650 | 0.00 | 1.46 | 1.06 | 0.00 | 2.09 | 1.87 | 2.22 | 0.00 | 0.00 | 0.45 | 1.83 | 0.92 | 1.98 | 0.00 |
| CCR6 BV711 | 0.00 | 0.00 | 1.99 | 2.99 | 0.00 | 3.10 | 3.20 | 5.08 | 4.95 | 3.70 | 1.11 | 3.16 | 3.46 | 2.61 |
| CXCR5 BV750 | 3.48 | 1.24 | 0.00 | 1.40 | 0.83 | 0.00 | 3.60 | 0.00 | 0.00 | 0.00 | 1.00 | 0.94 | 1.61 | 0.32 |
| PD-1 BV785 | 5.37 | 1.39 | 1.50 | 0.00 | 0.00 | 2.98 | 0.00 | 0.00 | 2.91 | 0.00 | 0.52 | 2.12 | 1.89 | 1.59 |
| CD141 BB515 | 7.57 | 3.20 | 2.21 | 2.47 | 1.41 | 0.00 | 1.45 | 0.00 | 26.34 | 8.20 | 3.55 | 2.20 | 0.00 | 5.79 |
| CD57 FITC | 5.53 | 2.45 | 0.68 | 0.66 | 0.47 | 0.56 | 0.12 | 21.52 | 0.00 | 7.71 | 1.28 | 0.80 | 1.01 | 4.37 |
| CD14 Spark Blue 550 | 10.85 | 4.18 | 2.40 | 2.23 | 0.99 | 0.80 | 0.77 | 10.34 | 13.27 | 0.00 | 2.35 | 2.62 | 1.42 | 6.66 |
| CD45 PerCP | 2.42 | 1.26 | 0.92 | 2.49 | 1.80 | 1.63 | 1.61 | 3.01 | 4.02 | 2.10 | 0.00 | 6.04 | 4.02 | 1.98 |
| CD2 PerCP-Cy5.5 | 4.21 | 2.13 | 1.61 | 2.42 | 3.50 | 2.66 | 2.52 | 0.00 | 5.04 | 0.13 | 6.99 | 0.00 | 7.36 | 0.00 |
| TCRgd PerCP-eFluor 710 | 1.58 | 2.60 | 1.04 | 0.00 | 3.53 | 3.16 | 2.72 | 0.00 | 3.57 | 2.35 | 5.86 | 8.99 | 0.00 | 1.05 |
| NKG2C PE | 11.47 | 0.00 | 0.00 | 0.84 | 0.00 | 0.00 | 2.34 | 0.00 | 0.00 | 0.71 | 2.28 | 3.18 | 2.76 | 0.00 |
| CD4 cFluor YG584 | 0.00 | 2.12 | 0.89 | 0.93 | 0.06 | 0.45 | 0.00 | 1.63 | 1.77 | 1.01 | 2.56 | 2.01 | 1.34 | 4.01 |
| CD337 PE-Dazzle594 | 2.89 | 0.00 | 2.14 | 1.63 | 0.77 | 0.00 | 0.25 | 0.57 | 3.37 | 0.00 | 3.20 | 4.05 | 2.30 | 4.01 |
| CD24 PE-Alexa Fluor 610 | 3.98 | 0.00 | 2.61 | 3.30 | 2.16 | 0.69 | 0.00 | 6.07 | 5.71 | 2.26 | 5.51 | 6.33 | 3.86 | 4.39 |
| CD95 PE-Cy5 | 3.57 | 0.27 | 0.98 | 2.34 | 2.21 | 0.71 | 1.01 | 5.15 | 7.28 | 2.61 | 5.57 | 6.42 | 4.54 | 1.83 |
| CD25 PE-Alexa Fluor 700 | 0.00 | 2.44 | 1.23 | 1.53 | 2.30 | 0.50 | 0.42 | 3.17 | 0.00 | 4.02 | 3.85 | 7.55 | 7.98 | 5.25 |
| CXCR3 PE-Cy7 | 0.00 | 1.22 | 1.16 | 1.11 | 2.19 | 0.94 | 2.49 | 1.82 | 1.80 | 1.12 | 1.24 | 2.40 | 4.07 | 1.81 |
| HLA-DR PE-Fire 810 | 1.18 | 2.08 | 0.62 | 0.90 | 4.09 | 1.47 | 5.90 | 2.16 | 2.12 | 1.47 | 2.26 | 5.97 | 10.87 | 6.47 |
| NKG2A APC | 3.64 | 0.00 | 0.00 | 4.22 | 1.13 | 1.20 | 1.30 | 0.00 | 0.00 | 0.00 | 2.11 | 2.93 | 3.00 | 0.00 |
| CD1c AF647 | 0.00 | 2.17 | 0.00 | 1.01 | 0.18 | 0.00 | 0.00 | 0.00 | 7.57 | 4.18 | 0.00 | 0.00 | 2.29 | 2.44 |
| CD19 Spark NIR 685 | 6.95 | 3.47 | 2.67 | 1.21 | 0.00 | 0.00 | 0.00 | 4.37 | 0.00 | 0.45 | 2.20 | 2.17 | 3.51 | 3.12 |
| CD127 APC-R700 | 0.00 | 2.81 | 1.19 | 2.67 | 1.91 | 1.98 | 1.92 | 0.00 | 0.42 | 1.85 | 1.62 | 3.15 | 2.58 | 2.83 |
| CD27 APC-H7 | 0.00 | 0.11 | 0.78 | 0.36 | 0.98 | 0.67 | 2.85 | 3.52 | 0.00 | 1.58 | 1.05 | 0.00 | 0.89 | 0.00 |
| CD38 APC-Fire 810 | 0.00 | 0.00 | 0.00 | 0.78 | 0.00 | 1.59 | 3.87 | 0.00 | 2.65 | 0.51 | 0.90 | 0.82 | 0.40 | 0.85 |
| Sum | 145.99 | 72.76 | 50.39 | 61.13 | 46.19 | 39.05 | 53.85 | 115.94 | 138.54 | 72.13 | 83.58 | 98.18 | 91.53 | 96.85 |

| Reference/Spillover | CD4 cFluor YG584 | CD337 PE-Dazzle594 | CD24 PE-Alexa Fluor 610 | CD95 PE-Cy5 | CD25 PE-Alexa Fluor 700 | CXCR3 PE-Cy7 | HLA-DR PE-Fire 810 | NKG2A APC | CD1c AF647 | CD19 Spark NIR 685 | CD127 APC-R700 | CD27 APC-H7 | CD38 APC-Fire 810 |
|---|---|---|---|---|---|---|---|---|---|---|---|---|---|
| CD45RA BUV395 | 0.00 | 0.84 | 0.00 | 0.60 | 0.44 | 0.35 | 0.00 | 0.40 | 0.94 | 0.00 | 0.50 | 0.00 | 0.18 |
| Dead LIVE DEAD Blue | 1.07 | 0.85 | 1.31 | 0.85 | 0.70 | 0.00 | 0.00 | 0.92 | 1.44 | 1.36 | 0.79 | 0.00 | 0.00 |
| CD16 BUV496 | 0.90 | 0.92 | 0.90 | 0.34 | 0.28 | 0.13 | 0.00 | 0.56 | 1.41 | 0.65 | 0.29 | 0.26 | 0.00 |
| CCR5 BUV563 | 2.41 | 3.29 | 2.32 | 1.89 | 0.55 | 0.65 | 0.83 | 2.69 | 3.35 | 3.95 | 0.62 | 0.00 | 0.00 |
| CD314 BUV615 | 4.83 | 0.00 | 7.26 | 6.48 | 2.17 | 1.99 | 1.28 | 4.44 | 8.94 | 0.00 | 2.67 | 0.78 | 2.06 |
| CD39 BUV661 | 3.10 | 4.18 | 4.77 | 4.63 | 2.61 | 0.62 | 0.91 | 6.70 | 10.54 | 6.02 | 2.24 | 2.49 | 1.30 |
| CD56 BUV737 | 1.04 | 2.41 | 1.42 | 2.69 | 2.35 | 1.16 | 0.84 | 3.22 | 4.44 | 6.17 | 2.84 | 2.44 | 1.88 |
| CD8 BUV805 | 0.31 | 0.80 | 1.09 | 0.81 | 0.59 | 0.47 | 0.83 | 1.09 | 1.52 | 0.76 | 0.55 | 1.68 | 1.95 |
| CCR7 BV421 | 0.00 | 0.00 | 0.00 | 0.00 | 0.00 | 0.19 | 0.48 | 0.93 | 0.99 | 0.64 | 0.77 | 0.39 | 0.00 |
| CD11c eFluor 450 | 3.92 | 4.56 | 2.20 | 3.21 | 1.18 | 0.00 | 0.00 | 3.84 | 3.93 | 3.07 | 0.00 | 0.00 | 0.00 |
| IgD BV480 | 1.01 | 1.11 | 1.00 | 0.00 | 0.00 | 0.00 | 0.23 | 1.24 | 1.46 | 0.53 | 0.61 | 0.22 | 0.00 |
| CD3 BV510 | 1.57 | 1.79 | 1.61 | 1.41 | 0.00 | 0.37 | 0.19 | 0.94 | 0.00 | 0.96 | 0.26 | 0.00 | 0.36 |
| CD20 Pacific Orange | 1.53 | 2.36 | 2.02 | 2.01 | 0.49 | 0.00 | 0.56 | 2.38 | 3.29 | 1.34 | 0.89 | 0.00 | 0.00 |
| IgM BV570 | 6.29 | 2.96 | 6.89 | 2.84 | 1.30 | 0.71 | 0.00 | 2.08 | 0.11 | 1.94 | 0.00 | 0.00 | 0.00 |
| IgG BV605 | 10.08 | 7.22 | 7.13 | 6.59 | 2.39 | 1.60 | 0.70 | 6.60 | 10.44 | 5.13 | 0.76 | 1.70 | 0.84 |
| CD28 BV650 | 2.09 | 3.12 | 2.56 | 3.06 | 1.68 | 0.87 | 0.90 | 3.70 | 4.35 | 3.60 | 1.35 | 0.82 | 0.72 |
| CCR6 BV711 | 1.76 | 3.81 | 0.00 | 4.44 | 3.06 | 1.48 | 1.24 | 4.10 | 1.66 | 4.38 | 2.48 | 1.42 | 0.97 |
| CXCR5 BV750 | 1.10 | 3.28 | 0.00 | 2.98 | 1.13 | 0.44 | 0.00 | 1.59 | 3.84 | 0.00 | 1.79 | 1.63 | 0.87 |
| PD-1 BV785 | 2.60 | 3.05 | 2.32 | 4.44 | 1.84 | 1.07 | 0.00 | 4.27 | 3.82 | 0.00 | 1.32 | 2.15 | 1.43 |
| CD141 BB515 | 11.04 | 7.39 | 7.74 | 3.98 | 0.00 | 0.13 | 1.07 | 6.29 | 5.34 | 5.23 | 1.25 | 0.71 | 0.00 |
| CD57 FITC | 2.69 | 4.64 | 1.13 | 3.14 | 0.74 | 0.49 | 0.45 | 1.66 | 3.18 | 1.58 | 0.00 | 0.00 | 0.00 |
| CD14 Spark Blue 550 | 5.08 | 5.51 | 4.76 | 3.92 | 0.79 | 0.57 | 0.54 | 3.32 | 4.33 | 2.64 | 0.72 | 0.47 | 0.30 |
| CD45 PerCP | 1.84 | 4.99 | 4.95 | 5.80 | 2.82 | 1.15 | 1.10 | 4.91 | 7.61 | 5.44 | 1.27 | 1.01 | 0.70 |
| CD2 PerCP-Cy5.5 | 1.46 | 2.58 | 4.75 | 4.91 | 5.09 | 2.56 | 2.03 | 4.99 | 8.35 | 7.36 | 2.46 | 2.01 | 1.80 |
| TCRgd PerCP-eFluor 710 | 2.69 | 1.70 | 0.00 | 1.63 | 5.39 | 2.46 | 2.30 | 3.14 | 6.67 | 5.99 | 4.38 | 1.30 | 2.32 |
| NKG2C PE | 5.45 | 7.00 | 3.08 | 1.54 | 1.30 | 0.90 | 2.29 | 0.00 | 8.88 | 0.00 | 2.22 | 0.00 | 0.00 |
| CD4 cFluor YG584 | 0.00 | 6.37 | 5.88 | 4.49 | 1.29 | 0.50 | 0.39 | 1.98 | 2.83 | 1.85 | 0.51 | 0.16 | 0.00 |
| CD337 PE-Dazzle594 | 4.60 | 0.00 | 6.12 | 5.62 | 1.75 | 0.95 | 0.44 | 4.29 | 7.11 | 3.07 | 1.61 | 0.87 | 0.67 |
| CD24 PE-Alexa Fluor 610 | 3.88 | 7.34 | 0.00 | 6.33 | 3.79 | 1.31 | 1.24 | 9.70 | 12.45 | 12.00 | 1.76 | 1.16 | 0.00 |
| CD95 PE-Cy5 | 2.38 | 6.62 | 7.35 | 0.00 | 4.22 | 1.61 | 1.29 | 6.54 | 9.69 | 7.42 | 1.83 | 1.05 | 0.80 |
| CD25 PE-Alexa Fluor 700 | 3.43 | 4.87 | 2.26 | 3.69 | 0.00 | 2.24 | 2.05 | 3.26 | 3.70 | 2.97 | 2.55 | 1.22 | 1.13 |
| CXCR3 PE-Cy7 | 1.08 | 0.00 | 0.00 | 1.44 | 2.67 | 0.00 | 3.79 | 1.03 | 1.19 | 0.88 | 0.83 | 2.13 | 1.37 |
| HLA-DR PE-Fire 810 | 7.33 | 6.16 | 5.39 | 3.11 | 5.41 | 3.94 | 0.00 | 2.17 | 3.99 | 2.90 | 1.25 | 0.80 | 2.89 |
| NKG2A APC | 0.00 | 3.52 | 1.41 | 4.04 | 2.77 | 0.86 | 0.19 | 0.00 | 10.75 | 8.64 | 2.07 | 1.68 | 1.23 |
| CD1c AF647 | 1.87 | 3.63 | 2.86 | 1.45 | 2.88 | 0.63 | 0.72 | 5.38 | 0.00 | 7.83 | 2.19 | 2.40 | 0.00 |
| CD19 Spark NIR 685 | 0.00 | 7.14 | 0.00 | 0.00 | 2.05 | 1.16 | 0.00 | 0.00 | 12.30 | 0.00 | 2.26 | 1.98 | 2.46 |
| CD127 APC-R700 | 1.75 | 2.53 | 1.51 | 2.62 | 3.98 | 1.49 | 1.04 | 3.65 | 8.01 | 6.77 | 0.00 | 2.93 | 1.59 |
| CD27 APC-H7 | 0.00 | 0.00 | 1.48 | 0.00 | 0.31 | 1.71 | 1.46 | 0.18 | 1.71 | 0.00 | 0.49 | 0.00 | 3.34 |
| CD38 APC-Fire 810 | 0.00 | 0.00 | 0.00 | 1.05 | 0.85 | 1.26 | 1.74 | 2.45 | 3.60 | 2.29 | 0.63 | 2.80 | 0.00 |
| Sum | 102.18 | 128.54 | 105.45 | 108.00 | 70.85 | 38.04 | 33.13 | 116.60 | 188.14 | 125.38 | 51.00 | 40.64 | 33.15 |

| Sum |
| --- |
| 24.53 |
| 48.61 |
| 57.29 |
| 70.63 |
| 118.58 |
| 101.62 |
| 66.86 |
| 32.83 |
| 26.19 |
| 120.25 |
| 81.45 |
| 72.95 |
| 52.50 |
| 80.89 |
| 146.26 |
| 52.23 |
| 95.84 |
| 49.98 |
| 69.55 |
| 161.12 |
| 78.87 |
| 119.54 |
| 90.69 |
| 99.97 |
| 98.47 |
| 85.53 |
| 48.97 |
| 75.22 |
| 121.06 |
| 109.08 |
| 91.50 |
| 48.00 |
| 103.31 |
| 63.14 |
| 60.76 |
| 78.04 |
| 75.82 |
| 27.41 |
| 35.63 |
| 3041.17 |

| Reference/Spillover | CD45RA BUV395 | Viability Live Dead Blue | CD16 BUV496 | CCR5 BUV563 | CD314 BUV615 | CD39 BUV661 | CD56 BUV737 | CD8 BUV805 | CCR7 BV421 | CD11c eFluor 450 | IgD BV480 | CD20 Pacific Orange | CD3 BV510 |
|---|---|---|---|---|---|---|---|---|---|---|---|---|---|
| CD45RA BUV395 | 0.00 | 1.42 | 0.90 | 0.45 | 0.42 | 0.15 | 0.13 | 0.15 | 0.93 | 0.28 | 1.51 | 0.00 | 9.08 |
| Viability Live Dead Blue | 3.64 | 0.00 | 5.42 | 2.24 | 0.90 | 0.61 | 0.39 | 0.26 | 6.21 | 9.05 | 16.36 | 21.22 | 23.73 |
| CD16 BUV496 | 0.97 | 0.69 | 0.00 | 2.52 | 1.81 | 0.59 | 0.56 | 0.61 | 4.28 | 2.28 | 24.56 | 50.58 | 60.59 |
| CCR5 BUV563 | 0.96 | 0.00 | 3.17 | 0.00 | 3.95 | 1.67 | 0.58 | 1.06 | 4.57 | 2.49 | 14.11 | 38.57 | 32.98 |
| CD314 BUV615 | 1.17 | 4.40 | 2.90 | 2.19 | 0.00 | 2.36 | 0.67 | 0.86 | 3.04 | 0.00 | 17.88 | 31.01 | 31.11 |
| CD39 BUV661 | 1.36 | 0.00 | 1.01 | 1.56 | 1.79 | 0.00 | 1.65 | 1.17 | 1.73 | 3.02 | 0.00 | 0.00 | 14.90 |
| CD56 BUV737 | 1.72 | 0.00 | 3.24 | 2.57 | 2.99 | 1.60 | 0.00 | 3.92 | 6.58 | 4.50 | 14.00 | 47.98 | 56.10 |
| CD8 BUV805 | 5.32 | 2.54 | 1.37 | 0.89 | 0.97 | 0.53 | 1.01 | 0.00 | 2.06 | 0.00 | 0.00 | 9.24 | 9.08 |
| CCR7 BV421 | 0.18 | 0.56 | 1.01 | 0.27 | 0.33 | 0.09 | 0.09 | 0.10 | 0.00 | 5.95 | 13.99 | 17.63 | 25.07 |
| CD11c eFluor 450 | 0.77 | 0.69 | 2.69 | 1.17 | 0.89 | 0.40 | 0.18 | 0.21 | 6.83 | 0.00 | 23.66 | 32.52 | 44.90 |
| IgD BV480 | 0.40 | 0.02 | 3.13 | 1.06 | 0.86 | 0.26 | 0.19 | 0.18 | 4.41 | 3.24 | 0.00 | 49.84 | 58.05 |
| CD20 Pacific Orange | 0.58 | 0.00 | 2.35 | 1.46 | 1.61 | 0.75 | 0.35 | 0.31 | 4.57 | 2.38 | 24.08 | 0.00 | 53.60 |
| CD3 BV510 | 0.48 | 0.45 | 3.25 | 1.57 | 1.46 | 0.59 | 0.27 | 0.31 | 4.64 | 2.93 | 28.85 | 50.37 | 0.00 |
| IgM BV570 | 0.88 | 0.00 | 0.97 | 1.91 | 2.79 | 0.96 | 0.36 | 0.46 | 6.85 | 3.95 | 12.77 | 18.75 | 26.42 |
| IgG BV605 | 0.38 | 0.00 | 0.71 | 1.11 | 4.74 | 1.35 | 0.43 | 0.37 | 3.34 | 1.62 | 5.84 | 7.06 | 8.34 |
| CD28 BV650 | 0.08 | 0.95 | 0.76 | 0.66 | 1.03 | 1.87 | 0.69 | 0.52 | 4.24 | 2.59 | 6.06 | 7.97 | 15.44 |
| CCR6 BV711 | 0.99 | 0.75 | 0.95 | 1.14 | 1.20 | 1.08 | 1.26 | 1.01 | 4.79 | 3.60 | 12.00 | 15.10 | 23.03 |
| CXCR5 BV750 | 1.33 | 0.76 | 2.19 | 1.16 | 0.92 | 0.58 | 1.17 | 1.37 | 5.12 | 3.25 | 12.33 | 19.08 | 29.07 |
| PD-1 BV785 | 1.26 | 3.26 | 0.00 | 1.65 | 2.44 | 0.84 | 0.85 | 2.83 | 7.47 | 3.60 | 24.69 | 27.82 | 49.65 |
| CD141 BB515 | 1.75 | 1.55 | 5.10 | 2.32 | 1.85 | 0.75 | 0.28 | 0.36 | 2.49 | 5.02 | 13.16 | 23.22 | 32.44 |
| CD57 FITC | 0.00 | 0.00 | 1.73 | 1.10 | 1.72 | 0.44 | 0.21 | 0.37 | 2.30 | 1.78 | 13.39 | 20.30 | 29.83 |
| CD14 Spark Blue 550 | 0.49 | 0.20 | 1.73 | 1.44 | 2.56 | 0.67 | 0.24 | 0.28 | 2.46 | 2.49 | 13.55 | 24.58 | 26.73 |
| CD45 PerCP | 0.60 | 0.85 | 1.65 | 0.84 | 1.09 | 1.74 | 0.77 | 0.49 | 1.65 | 0.79 | 6.56 | 10.34 | 12.93 |
| CD2 PerCP-CY5.5 | 0.61 | 2.35 | 2.64 | 1.14 | 1.75 | 1.89 | 1.21 | 0.96 | 3.03 | 0.00 | 11.90 | 22.79 | 24.97 |
| gdTCR PerCP-eFluor 710 | 0.18 | 0.00 | 1.82 | 0.84 | 1.30 | 1.44 | 1.40 | 0.99 | 3.74 | 1.17 | 11.60 | 15.58 | 28.13 |
| CD159c PE | 0.39 | 0.00 | 0.00 | 1.76 | 3.12 | 1.05 | 0.24 | 0.25 | 2.51 | 2.55 | 12.53 | 15.98 | 31.22 |
| CD4 cFluor YG584 | 0.20 | 0.23 | 0.00 | 1.18 | 2.46 | 0.67 | 0.15 | 0.11 | 0.75 | 0.31 | 1.88 | 4.44 | 5.76 |
| CD337 PE-Dazzle 594 | 0.00 | 0.00 | 1.29 | 1.60 | 4.72 | 1.44 | 0.31 | 0.26 | 1.22 | 1.45 | 7.29 | 14.19 | 13.71 |
| CD24 PE-Alexa Fluor 610 | 0.50 | 0.00 | 1.32 | 1.75 | 5.33 | 1.73 | 0.47 | 0.24 | 1.31 | 1.03 | 5.03 | 4.64 | 6.79 |
| CD25 PE-Alexa Fluor 700 | 1.18 | 3.45 | 4.66 | 2.11 | 3.52 | 1.19 | 0.99 | 0.49 | 5.20 | 4.82 | 23.16 | 14.96 | 34.84 |
| CD95 PE-Cy5 | 0.60 | 1.02 | 1.74 | 0.88 | 1.96 | 1.94 | 0.66 | 0.36 | 1.82 | 0.89 | 7.77 | 9.53 | 11.15 |
| CXCR3 PE-Cy7 | 0.61 | 2.27 | 1.10 | 0.60 | 1.04 | 0.65 | 0.65 | 1.04 | 0.00 | 1.58 | 5.92 | 11.50 | 10.72 |
| HLA-DR PE-Fire 810 | 0.90 | 0.53 | 2.60 | 2.04 | 3.12 | 0.87 | 0.47 | 1.04 | 1.75 | 2.37 | 4.66 | 7.90 | 11.99 |
| CD159a APC | 0.36 | 0.00 | 0.77 | 1.45 | 1.91 | 1.78 | 1.04 | 0.51 | 1.60 | 0.00 | 9.16 | 16.35 | 28.81 |
| CD1c Slexa Fluor 647 | 1.65 | 0.23 | 5.51 | 2.41 | 1.96 | 1.45 | 0.94 | 0.49 | 2.62 | 5.62 | 11.92 | 22.44 | 29.12 |
| CD19 Spark NIR 685 | 1.98 | 0.00 | 0.00 | 1.39 | 1.96 | 0.78 | 1.18 | 0.00 | 5.45 | 0.00 | 16.58 | 41.26 | 0.00 |
| CD127 APC-R700 | 1.71 | 3.52 | 0.00 | 0.00 | 1.38 | 1.11 | 1.51 | 0.68 | 0.00 | 2.63 | 22.26 | 0.00 | 0.00 |
| CD27 APC-H7 | 0.38 | 2.80 | 0.00 | 0.00 | 1.31 | 0.84 | 1.13 | 1.90 | 2.03 | 0.00 | 14.36 | 19.54 | 18.48 |
| CD38 APC-Fire 810 | 0.44 | 0.00 | 0.31 | 1.32 | 1.27 | 0.99 | 0.88 | 2.09 | 1.95 | 1.65 | 10.54 | 23.11 | 30.05 |
| Sum | 37.01 | 35.50 | 69.97 | 51.74 | 76.42 | 39.70 | 25.58 | 28.64 | 125.55 | 90.88 | 475.91 | 767.40 | 958.81 |

| Reference/Spillover | IgM BV570 | IgG BV606 | CD28 BV650 | CCR6 BV711 | CXCR5 BV750 | PD-1 BV785 | CD141 BB515 | CD57 FITC | CD14 Spark Blue 550 | CD45 PerCP | CD2 PerCP-CY5.5 | gdTCR PerCP-eFluor 710 | CD159c PE | CD4 cFluor YG584 |
|---|---|---|---|---|---|---|---|---|---|---|---|---|---|---|
| CD45RA BUV395 | 1.40 | 0.76 | 0.34 | 0.55 | 0.53 | 0.87 | 1.16 | 2.28 | 0.00 | 1.26 | 1.30 | 0.49 | 0.61 | 0.60 |
| Viability Live Dead Blue | 5.57 | 2.99 | 1.20 | 1.38 | 1.28 | 1.37 | 6.45 | 7.31 | 4.20 | 2.25 | 1.41 | 0.75 | 2.99 | 2.51 |
| CD16 BUV496 | 11.09 | 5.23 | 1.81 | 1.87 | 2.26 | 2.60 | 13.56 | 16.94 | 4.92 | 3.25 | 3.20 | 2.06 | 3.87 | 3.60 |
| CCR5 BUV563 | 8.29 | 5.20 | 3.31 | 2.63 | 1.96 | 2.62 | 11.22 | 16.58 | 6.13 | 6.06 | 4.61 | 4.09 | 12.51 | 12.79 |
| CD314 BUV615 | 8.07 | 7.45 | 3.39 | 5.16 | 3.19 | 5.77 | 9.96 | 13.41 | 2.76 | 11.34 | 13.21 | 4.56 | 7.62 | 8.87 |
| CD39 BUV661 | 5.22 | 2.76 | 5.98 | 5.13 | 1.70 | 2.68 | 5.56 | 2.72 | 3.04 | 11.29 | 10.51 | 5.16 | 4.20 | 3.84 |
| CD56 BUV737 | 2.06 | 6.14 | 4.53 | 7.31 | 7.55 | 8.25 | 10.34 | 22.93 | 4.50 | 11.31 | 13.48 | 7.93 | 6.43 | 5.60 |
| CD8 BUV805 | 2.93 | 0.91 | 1.30 | 1.67 | 2.82 | 9.34 | 3.52 | 4.95 | 1.02 | 3.05 | 4.42 | 2.00 | 3.83 | 2.13 |
| CCR7 BV421 | 3.72 | 1.47 | 0.52 | 0.71 | 0.88 | 1.00 | 3.57 | 5.08 | 1.49 | 1.08 | 0.89 | 0.79 | 1.17 | 1.30 |
| CD11c eFluor 450 | 6.88 | 3.32 | 1.29 | 1.50 | 1.68 | 1.89 | 7.79 | 10.04 | 3.22 | 2.76 | 2.90 | 1.69 | 3.02 | 2.96 |
| IgD BV480 | 9.85 | 4.83 | 1.58 | 1.77 | 2.34 | 2.53 | 10.74 | 15.82 | 4.31 | 3.03 | 3.01 | 2.01 | 3.39 | 3.41 |
| CD20 Pacific Orange | 13.43 | 10.69 | 5.01 | 3.02 | 3.37 | 3.67 | 10.25 | 12.93 | 4.29 | 8.00 | 7.75 | 3.73 | 3.91 | 4.08 |
| CD3 BV510 | 12.72 | 7.49 | 3.55 | 2.63 | 2.99 | 3.36 | 13.46 | 15.76 | 5.11 | 5.75 | 5.85 | 2.87 | 3.47 | 3.97 |
| IgM BV570 | 0.00 | 11.71 | 6.33 | 3.13 | 1.97 | 4.20 | 5.64 | 8.81 | 3.27 | 9.46 | 9.44 | 3.94 | 8.32 | 9.13 |
| IgG BV605 | 7.95 | 0.00 | 8.70 | 4.50 | 2.96 | 2.90 | 2.14 | 4.01 | 1.21 | 12.17 | 10.87 | 6.58 | 5.26 | 7.32 |
| CD28 BV650 | 3.47 | 4.48 | 0.00 | 7.62 | 4.94 | 5.39 | 2.93 | 4.83 | 0.93 | 22.62 | 20.79 | 9.62 | 1.80 | 1.96 |
| CCR6 BV711 | 5.11 | 2.70 | 2.00 | 0.00 | 9.41 | 9.96 | 5.85 | 7.22 | 2.98 | 23.26 | 27.09 | 11.80 | 3.02 | 2.64 |
| CXCR5 BV750 | 6.65 | 2.95 | 1.99 | 7.73 | 0.00 | 16.08 | 4.82 | 7.95 | 1.10 | 12.91 | 13.80 | 6.07 | 2.87 | 3.15 |
| PD-1 BV785 | 12.67 | 6.88 | 3.59 | 6.64 | 20.57 | 0.00 | 5.11 | 11.65 | 1.70 | 6.07 | 11.88 | 5.79 | 3.52 | 5.28 |
| CD141 BB515 | 6.46 | 3.82 | 2.23 | 1.70 | 1.73 | 2.39 | 0.00 | 32.52 | 8.11 | 3.95 | 4.12 | 2.27 | 6.05 | 6.91 |
| CD57 FITC | 5.45 | 2.73 | 1.22 | 1.45 | 1.22 | 2.10 | 23.69 | 0.00 | 7.51 | 3.12 | 2.94 | 1.96 | 4.87 | 5.54 |
| CD14 Spark Blue 550 | 7.44 | 5.19 | 2.43 | 2.12 | 1.83 | 2.76 | 12.66 | 17.70 | 0.00 | 4.43 | 4.25 | 2.45 | 7.36 | 6.87 |
| CD45 PerCP | 2.50 | 1.89 | 4.20 | 6.14 | 5.11 | 4.16 | 3.70 | 4.37 | 1.53 | 0.00 | 19.87 | 9.37 | 2.87 | 1.73 |
| CD2 PerCP-CY5.5 | 4.59 | 3.60 | 4.54 | 10.84 | 7.43 | 9.26 | 7.09 | 9.36 | 1.84 | 27.49 | 0.00 | 14.81 | 5.68 | 2.51 |
| gdTCR PerCP-eFluor 710 | 6.72 | 0.00 | 1.41 | 14.62 | 9.29 | 12.23 | 5.98 | 7.60 | 2.61 | 26.00 | 28.17 | 0.00 | 6.29 | 1.83 |
| CD159c PE | 5.46 | 3.95 | 2.62 | 2.63 | 1.28 | 1.57 | 7.25 | 16.04 | 4.65 | 4.62 | 3.86 | 2.17 | 0.00 | 14.87 |
| CD4 cFluor YG584 | 2.44 | 2.21 | 1.02 | 1.31 | 0.49 | 0.60 | 5.25 | 7.40 | 3.54 | 2.56 | 2.50 | 1.27 | 9.83 | 0.00 |
| CD337 PE-Dazzle 594 | 3.73 | 4.15 | 2.27 | 2.99 | 1.42 | 2.12 | 3.88 | 7.26 | 2.12 | 6.19 | 6.54 | 3.25 | 6.74 | 7.52 |
| CD24 PE-Alexa Fluor 610 | 2.38 | 3.56 | 3.65 | 4.27 | 1.62 | 1.84 | 4.04 | 4.44 | 2.14 | 8.69 | 8.42 | 4.92 | 5.45 | 4.85 |
| CD25 PE-Alexa Fluor 700 | 9.74 | 2.58 | 3.06 | 8.80 | 4.44 | 6.44 | 9.17 | 17.59 | 4.01 | 13.49 | 14.71 | 12.50 | 15.87 | 10.76 |
| CD95 PE-Cy5 | 2.98 | 2.00 | 3.62 | 5.89 | 2.22 | 2.25 | 3.78 | 4.45 | 1.48 | 11.24 | 10.99 | 7.09 | 5.84 | 3.42 |
| CXCR3 PE-Cy7 | 3.65 | 1.42 | 1.64 | 3.57 | 3.25 | 7.55 | 5.40 | 6.21 | 2.59 | 4.29 | 4.26 | 4.98 | 8.10 | 3.53 |
| HLA-DR PE-Fire 810 | 4.06 | 3.16 | 1.40 | 4.20 | 2.13 | 5.38 | 6.53 | 10.17 | 4.31 | 4.05 | 4.65 | 4.78 | 20.01 | 16.56 |
| CD159a APC | 3.32 | 3.00 | 5.78 | 5.14 | 2.91 | 3.93 | 0.00 | 3.53 | 0.00 | 12.87 | 11.51 | 6.47 | 4.86 | 3.09 |
| CD1c Slexa Fluor 647 | 5.31 | 4.22 | 3.54 | 3.74 | 1.86 | 1.96 | 8.36 | 10.88 | 6.32 | 6.82 | 6.70 | 4.77 | 7.67 | 4.65 |
| CD19 Spark NIR 685 | 13.38 | 0.00 | 0.00 | 2.32 | 0.00 | 3.73 | 0.00 | 11.38 | 0.00 | 14.34 | 12.77 | 7.35 | 6.19 | 5.87 |
| CD127 APC-R700 | 0.00 | 5.93 | 4.78 | 9.95 | 5.01 | 7.05 | 7.83 | 6.98 | 6.23 | 15.92 | 12.12 | 7.90 | 8.53 | 5.77 |
| CD27 APC-H7 | 3.19 | 4.13 | 2.12 | 4.04 | 5.14 | 12.47 | 5.79 | 12.70 | 0.00 | 5.28 | 6.67 | 4.26 | 6.85 | 4.20 |
| CD38 APC-Fire 810 | 4.56 | 3.34 | 3.33 | 3.35 | 3.47 | 10.81 | 5.89 | 8.28 | 2.33 | 4.82 | 6.64 | 3.35 | 8.39 | 3.67 |
| Sum | 224.44 | 148.84 | 111.27 | 164.01 | 134.24 | 185.06 | 260.37 | 390.11 | 117.50 | 337.11 | 338.09 | 187.87 | 229.26 | 199.31 |

| Reference/Spillover | CD337 PE-Dazzle 594 | CD24 PE-Alexa Fluor 610 | CD25 PE-Alexa Fluor 700 | CD95 PE-Cy5 | CXCR3 PE-Cy7 | HLA-DR PE-Fire 810 | CD159a APC | CD1c Alexa Fluor 647 | CD19 Spark NIR 685 | CD127 APC-R700 | CD27 APC-H7 | CD38 APC-Fire 810 | Sum |
|---|---|---|---|---|---|---|---|---|---|---|---|---|---|
| CD45RA BUV395 | 0.00 | 0.28 | 0.22 | 0.31 | 0.13 | 0.21 | 0.53 | 0.62 | 0.46 | 0.11 | 0.13 | 0.28 | 30.86 |
| Viability Live Dead Blue | 2.37 | 1.11 | 0.85 | 1.36 | 0.45 | 0.43 | 1.53 | 1.55 | 0.76 | 0.61 | 0.00 | 0.27 | 142.97 |
| CD16 BUV496 | 2.17 | 1.08 | 1.22 | 0.75 | 0.35 | 0.23 | 1.30 | 1.57 | 1.23 | 0.84 | 0.36 | 0.41 | 237.79 |
| CCR5 BUV563 | 8.03 | 7.06 | 1.82 | 3.78 | 0.94 | 1.78 | 3.93 | 4.93 | 2.69 | 1.10 | 0.79 | 0.87 | 239.82 |
| CD314 BUV615 | 9.46 | 10.71 | 2.71 | 4.90 | 1.94 | 1.81 | 7.91 | 7.13 | 3.46 | 1.34 | 0.82 | 1.03 | 255.59 |
| CD39 BUV661 | 3.81 | 4.80 | 4.10 | 6.75 | 2.48 | 2.19 | 15.62 | 16.87 | 9.16 | 4.61 | 2.65 | 2.16 | 173.16 |
| CD56 BUV737 | 3.22 | 2.62 | 4.57 | 2.60 | 3.39 | 3.58 | 5.81 | 9.56 | 6.68 | 5.10 | 4.81 | 4.51 | 320.07 |
| CD8 BUV805 | 1.03 | 1.42 | 0.81 | 1.08 | 2.35 | 3.88 | 2.47 | 3.26 | 2.45 | 1.24 | 4.12 | 5.68 | 106.69 |
| CCR7 BV421 | 0.60 | 0.39 | 0.49 | 0.32 | 0.17 | 0.17 | 0.47 | 0.52 | 0.43 | 0.28 | 0.17 | 0.29 | 93.20 |
| CD11c eFluor 450 | 2.11 | 1.19 | 0.90 | 0.91 | 0.44 | 0.38 | 1.42 | 1.57 | 0.93 | 0.56 | 0.31 | 0.23 | 176.80 |
| IgD BV480 | 1.77 | 0.93 | 1.21 | 0.66 | 0.30 | 0.18 | 1.41 | 1.39 | 0.89 | 0.75 | 0.34 | 0.39 | 200.52 |
| CD20 Pacific Orange | 2.76 | 2.15 | 1.11 | 1.86 | 0.32 | 0.30 | 3.39 | 3.41 | 1.88 | 0.84 | 0.46 | 0.85 | 205.50 |
| CD3 BV510 | 2.18 | 1.48 | 1.36 | 1.39 | 0.31 | 0.22 | 2.57 | 2.54 | 1.50 | 0.87 | 0.50 | 0.55 | 199.65 |
| IgM BV570 | 6.24 | 6.37 | 1.22 | 3.14 | 1.06 | 1.44 | 4.71 | 6.50 | 2.65 | 0.96 | 0.64 | 0.92 | 198.27 |
| IgG BV605 | 7.43 | 6.31 | 1.60 | 3.73 | 0.98 | 1.01 | 6.69 | 8.16 | 3.51 | 0.97 | 0.44 | 0.65 | 153.36 |
| CD28 BV650 | 2.71 | 3.33 | 1.79 | 5.20 | 0.99 | 0.84 | 9.12 | 9.03 | 4.74 | 1.74 | 0.88 | 1.14 | 175.78 |
| CCR6 BV711 | 1.67 | 1.95 | 2.59 | 2.63 | 1.65 | 1.46 | 4.26 | 4.42 | 4.53 | 3.35 | 2.35 | 2.50 | 213.29 |
| CXCR5 BV750 | 1.27 | 1.62 | 1.59 | 1.04 | 1.07 | 1.35 | 2.32 | 2.08 | 2.45 | 1.30 | 2.16 | 2.51 | 187.20 |
| PD-1 BV785 | 2.62 | 2.15 | 2.70 | 0.00 | 1.51 | 1.77 | 3.46 | 5.10 | 3.25 | 1.14 | 2.15 | 2.35 | 255.92 |
| CD141 BB515 | 4.59 | 2.22 | 1.11 | 1.94 | 0.68 | 0.72 | 2.30 | 2.45 | 1.56 | 0.63 | 0.41 | 0.68 | 191.85 |
| CD57 FITC | 2.75 | 1.93 | 0.72 | 1.22 | 0.45 | 0.56 | 2.20 | 2.03 | 1.24 | 0.53 | 0.27 | 0.34 | 151.22 |
| CD14 Spark Blue 550 | 4.29 | 2.74 | 0.88 | 1.58 | 0.57 | 0.50 | 2.69 | 2.96 | 1.67 | 0.69 | 0.41 | 0.48 | 174.35 |
| CD45 PerCP | 2.36 | 2.62 | 3.04 | 6.27 | 1.51 | 1.39 | 8.14 | 8.58 | 5.45 | 1.96 | 0.82 | 0.94 | 150.84 |
| CD2 PerCP-CY5.5 | 2.05 | 3.35 | 5.25 | 6.86 | 3.23 | 3.14 | 9.30 | 10.58 | 7.33 | 3.32 | 2.20 | 2.19 | 243.06 |
| gdTCR PerCP-eFluor 710 | 1.97 | 1.98 | 6.12 | 4.27 | 4.17 | 3.69 | 5.51 | 7.15 | 5.77 | 3.90 | 2.67 | 2.65 | 240.75 |
| CD159c PE | 7.16 | 7.27 | 1.56 | 2.84 | 1.10 | 1.94 | 4.88 | 5.61 | 2.78 | 1.06 | 0.65 | 1.30 | 180.75 |
| CD4 cFluor YG584 | 6.63 | 6.81 | 1.32 | 2.42 | 0.92 | 1.45 | 3.54 | 3.59 | 2.04 | 0.59 | 0.27 | 0.32 | 88.43 |
| CD337 PE-Dazzle 594 | 0.00 | 10.30 | 2.47 | 4.82 | 1.52 | 1.64 | 6.78 | 7.17 | 3.65 | 1.16 | 0.34 | 0.58 | 148.09 |
| CD24 PE-Alexa Fluor 610 | 8.77 | 0.00 | 3.89 | 5.75 | 2.39 | 2.19 | 10.71 | 11.00 | 5.88 | 1.83 | 0.49 | 0.41 | 143.72 |
| CD25 PE-Alexa Fluor 700 | 6.97 | 6.08 | 0.00 | 3.30 | 5.02 | 8.43 | 6.98 | 7.12 | 6.71 | 2.80 | 2.94 | 2.44 | 292.50 |
| CD95 PE-Cy5 | 4.13 | 5.10 | 5.54 | 0.00 | 3.08 | 2.94 | 13.96 | 15.95 | 8.98 | 2.98 | 1.20 | 1.14 | 172.60 |
| CXCR3 PE-Cy7 | 2.45 | 2.25 | 3.77 | 1.42 | 0.00 | 10.08 | 2.38 | 3.11 | 1.77 | 0.91 | 2.45 | 2.26 | 130.99 |
| HLA-DR PE-Fire 810 | 7.54 | 7.27 | 3.07 | 2.43 | 5.93 | 0.00 | 4.17 | 4.26 | 2.55 | 1.02 | 1.71 | 2.10 | 173.69 |
| CD159a APC | 4.28 | 5.29 | 4.44 | 6.67 | 2.68 | 2.77 | 0.00 | 18.27 | 8.13 | 4.12 | 2.50 | 2.97 | 192.27 |
| CD1c Slexa Fluor 647 | 6.06 | 2.88 | 3.52 | 5.01 | 2.17 | 2.43 | 13.35 | 0.00 | 9.92 | 4.47 | 3.05 | 2.37 | 218.39 |
| CD19 Spark NIR 685 | 5.22 | 3.55 | 4.82 | 4.81 | 3.84 | 2.58 | 11.66 | 16.11 | 0.00 | 6.26 | 4.98 | 4.01 | 215.78 |
| CD127 APC-R700 | 2.10 | 2.68 | 7.75 | 4.05 | 4.47 | 4.58 | 7.45 | 9.94 | 10.31 | 0.00 | 4.08 | 3.76 | 199.96 |
| CD27 APC-H7 | 1.66 | 2.24 | 2.48 | 1.74 | 8.10 | 8.17 | 6.08 | 6.51 | 5.44 | 2.15 | 0.00 | 9.42 | 193.63 |
| CD38 APC-Fire 810 | 2.41 | 2.66 | 2.47 | 3.58 | 4.87 | 10.40 | 7.59 | 9.74 | 5.37 | 2.72 | 7.20 | 0.00 | 205.85 |
| Sum | 144.87 | 136.17 | 97.11 | 113.43 | 77.54 | 92.83 | 208.61 | 242.31 | 150.16 | 70.83 | 62.73 | 67.97 | 7275.14 |

| Fluorochrome | Metric | CosineSimilarity |
|---|---|---|
| **BUV496** | Interpolated_UV | 0.96 |
| **BUV496** | Interpolated_V | 0.92 |
| **BUV496** | Interpolated_B | 0.82 |
| **BUV496** | Interpolated_YG | 1.00 |
| **BUV496** | Interpolated_R | 1.00 |
| **BUV496** | FULL_SPECTRUM | 0.83 |
| **BUV563** | Interpolated_UV | 0.91 |
| **BUV563** | Interpolated_V | 0.91 |
| **BUV563** | Interpolated_B | 0.92 |
| **BUV563** | Interpolated_YG | 0.88 |
| **BUV563** | Interpolated_R | 1.00 |
| **BUV563** | FULL_SPECTRUM | 0.72 |
| **BUV615** | Interpolated_UV | 0.92 |
| **BUV615** | Interpolated_V | 0.90 |
| **BUV615** | Interpolated_B | 0.73 |
| **BUV615** | Interpolated_YG | 0.89 |
| **BUV615** | Interpolated_R | 1.00 |
| **BUV615** | FULL_SPECTRUM | 0.82 |
| **BUV661** | Interpolated_UV | 0.93 |
| **BUV661** | Interpolated_V | 0.96 |
| **BUV661** | Interpolated_B | 0.84 |
| **BUV661** | Interpolated_YG | 0.95 |
| **BUV661** | Interpolated_R | 0.84 |
| **BUV661** | FULL_SPECTRUM | 0.85 |
| **BUV737** | Interpolated_UV | 0.91 |
| **BUV737** | Interpolated_V | 0.93 |
| **BUV737** | Interpolated_B | 0.96 |
| **BUV737** | Interpolated_YG | 0.97 |
| **BUV737** | Interpolated_R | 0.97 |
| **BUV737** | FULL_SPECTRUM | 0.92 |
| **BUV805** | Interpolated_UV | 0.58 |
| **BUV805** | Interpolated_V | 0.81 |
| **BUV805** | Interpolated_B | 0.77 |
| **BUV805** | Interpolated_YG | 0.82 |
| **BUV805** | Interpolated_R | 0.84 |
| **BUV805** | FULL_SPECTRUM | 0.59 |
| **BV421** | Interpolated_UV | 0.82 |
| **BV421** | Interpolated_V | 0.91 |
| **BV421** | Interpolated_B | 1.00 |
| **BV421** | Interpolated_YG | 1.00 |
| **BV421** | Interpolated_R | 1.00 |
| **BV421** | FULL_SPECTRUM | 0.91 |
| **Pacific Blue** | Interpolated_UV | 0.87 |
| **Pacific Blue** | Interpolated_V | 0.96 |
| **Pacific Blue** | Interpolated_B | 1.00 |
| **Pacific Blue** | Interpolated_YG | 1.00 |
| **Pacific Blue** | Interpolated_R | 1.00 |
| **Pacific Blue** | FULL_SPECTRUM | 0.96 |
| **BV480** | Interpolated_UV | 0.94 |
| **BV480** | Interpolated_V | 0.94 |
| **BV480** | Interpolated_B | 0.51 |
| **BV480** | Interpolated_YG | 1.00 |
| **BV480** | Interpolated_R | 1.00 |
| **BV480** | FULL_SPECTRUM | 0.93 |
| **BV510** | Interpolated_UV | 0.90 |
| **BV510** | Interpolated_V | 0.84 |
| **BV510** | Interpolated_B | 1.00 |
| **BV510** | Interpolated_YG | 1.00 |
| **BV510** | Interpolated_R | 1.00 |
| **BV510** | FULL_SPECTRUM | 0.79 |
| **BV570** | Interpolated_UV | 0.88 |
| **BV570** | Interpolated_V | 0.92 |
| **BV570** | Interpolated_B | 0.86 |
| **BV570** | Interpolated_YG | 0.88 |
| **BV570** | Interpolated_R | 1.00 |
| **BV570** | FULL_SPECTRUM | 0.90 |
| **BV605** | Interpolated_UV | 0.84 |
| **BV605** | Interpolated_V | 0.89 |
| **BV605** | Interpolated_B | 0.69 |
| **BV605** | Interpolated_YG | 0.88 |
| **BV605** | Interpolated_R | 1.00 |
| **BV605** | FULL_SPECTRUM | 0.88 |
| **BV650** | Interpolated_UV | 0.89 |
| **BV650** | Interpolated_V | 0.96 |
| **BV650** | Interpolated_B | 1.00 |
| **BV650** | Interpolated_YG | 0.95 |
| **BV650** | Interpolated_R | 0.81 |
| **BV650** | FULL_SPECTRUM | 0.94 |
| **BV711** | Interpolated_UV | 0.92 |
| **BV711** | Interpolated_V | 0.94 |
| **BV711** | Interpolated_B | 0.91 |
| **BV711** | Interpolated_YG | 0.92 |
| **BV711** | Interpolated_R | 0.98 |
| **BV711** | FULL_SPECTRUM | 0.92 |
| **BV750** | Interpolated_UV | 0.97 |
| **BV750** | Interpolated_V | 0.95 |
| **BV750** | Interpolated_B | 0.89 |
| **BV750** | Interpolated_YG | 0.55 |
| **BV750** | Interpolated_R | 0.96 |
| **BV750** | FULL_SPECTRUM | 0.94 |
| **BV785** | Interpolated_UV | 0.96 |
| **BV785** | Interpolated_V | 0.95 |
| **BV785** | Interpolated_B | 0.89 |
| **BV785** | Interpolated_YG | 0.90 |
| **BV785** | Interpolated_R | 0.95 |
| **BV785** | FULL_SPECTRUM | 0.94 |
| **AF488** | Interpolated_UV | 1.00 |
| **AF488** | Interpolated_V | 0.76 |
| **AF488** | Interpolated_B | 0.92 |
| **AF488** | Interpolated_YG | 1.00 |
| **AF488** | Interpolated_R | 1.00 |
| **AF488** | FULL_SPECTRUM | 0.92 |

| Fluorochrome | Metric | CosineSimilarity |
|---|---|---|
| **Spark Blue 550** | Interpolated_UV | 0.69 |
| **Spark Blue 550** | Interpolated_V | 0.85 |
| **Spark Blue 550** | Interpolated_B | 0.92 |
| **Spark Blue 550** | Interpolated_YG | 1.00 |
| **Spark Blue 550** | Interpolated_R | 1.00 |
| **Spark Blue 550** | FULL_SPECTRUM | 0.91 |
| **PerCP** | Interpolated_UV | 0.78 |
| **PerCP** | Interpolated_V | 0.83 |
| **PerCP** | Interpolated_B | 0.97 |
| **PerCP** | Interpolated_YG | 0.96 |
| **PerCP** | Interpolated_R | 0.97 |
| **PerCP** | FULL_SPECTRUM | 0.66 |
| **BB700** | Interpolated_UV | 0.86 |
| **BB700** | Interpolated_V | 0.94 |
| **BB700** | Interpolated_B | 0.98 |
| **BB700** | Interpolated_YG | 0.94 |
| **BB700** | Interpolated_R | 0.98 |
| **BB700** | FULL_SPECTRUM | 0.96 |
| **PerCP-eFluor710** | Interpolated_UV | 0.90 |
| **PerCP-eFluor710** | Interpolated_V | 0.94 |
| **PerCP-eFluor710** | Interpolated_B | 0.98 |
| **PerCP-eFluor710** | Interpolated_YG | 0.97 |
| **PerCP-eFluor710** | Interpolated_R | 0.98 |
| **PerCP-eFluor710** | FULL_SPECTRUM | 0.90 |
| **cFluor YG584** | Interpolated_UV | 0.00 |
| **cFluor YG584** | Interpolated_V | 0.83 |
| **cFluor YG584** | Interpolated_B | 0.83 |
| **cFluor YG584** | Interpolated_YG | 0.91 |
| **cFluor YG584** | Interpolated_R | 1.00 |
| **cFluor YG584** | FULL_SPECTRUM | 0.90 |
| **PE** | Interpolated_UV | 0.78 |
| **PE** | Interpolated_V | 0.90 |
| **PE** | Interpolated_B | 0.91 |
| **PE** | Interpolated_YG | 0.87 |
| **PE** | Interpolated_R | 1.00 |
| **PE** | FULL_SPECTRUM | 0.86 |
| **PE-Dazzle594** | Interpolated_UV | 0.76 |
| **PE-Dazzle594** | Interpolated_V | 0.89 |
| **PE-Dazzle594** | Interpolated_B | 0.89 |
| **PE-Dazzle594** | Interpolated_YG | 0.90 |
| **PE-Dazzle594** | Interpolated_R | 1.00 |
| **PE-Dazzle594** | FULL_SPECTRUM | 0.89 |
| **PE-Cy5** | Interpolated_UV | 0.69 |
| **PE-Cy5** | Interpolated_V | 0.92 |
| **PE-Cy5** | Interpolated_B | 0.95 |
| **PE-Cy5** | Interpolated_YG | 0.95 |
| **PE-Cy5** | Interpolated_R | 0.89 |
| **PE-Cy5** | FULL_SPECTRUM | 0.94 |
| **PE-Cy5.5** | Interpolated_UV | 0.62 |
| **PE-Cy5.5** | Interpolated_V | 0.92 |
| **PE-Cy5.5** | Interpolated_B | 0.98 |
| **PE-Cy5.5** | Interpolated_YG | 0.93 |
| **PE-Cy5.5** | Interpolated_R | 0.95 |
| **PE-Cy5.5** | FULL_SPECTRUM | 0.93 |
| **PE-Cy7** | Interpolated_UV | 0.92 |
| **PE-Cy7** | Interpolated_V | 0.98 |
| **PE-Cy7** | Interpolated_B | 0.94 |
| **PE-Cy7** | Interpolated_YG | 0.97 |
| **PE-Cy7** | Interpolated_R | 0.97 |
| **PE-Cy7** | FULL_SPECTRUM | 0.95 |
| **AF647** | Interpolated_UV | 1.00 |
| **AF647** | Interpolated_V | 1.00 |
| **AF647** | Interpolated_B | 1.00 |
| **AF647** | Interpolated_YG | 0.95 |
| **AF647** | Interpolated_R | 0.91 |
| **AF647** | FULL_SPECTRUM | 0.91 |
| **APC** | Interpolated_UV | 0.84 |
| **APC** | Interpolated_V | 0.94 |
| **APC** | Interpolated_B | 0.78 |
| **APC** | Interpolated_YG | 0.93 |
| **APC** | Interpolated_R | 0.82 |
| **APC** | FULL_SPECTRUM | 0.85 |
| **Spark NIR685** | Interpolated_UV | 0.72 |
| **Spark NIR685** | Interpolated_V | 0.94 |
| **Spark NIR685** | Interpolated_B | 1.00 |
| **Spark NIR685** | Interpolated_YG | 0.94 |
| **Spark NIR685** | Interpolated_R | 0.97 |
| **Spark NIR685** | FULL_SPECTRUM | 0.95 |
| **AF700** | Interpolated_UV | 0.88 |
| **AF700** | Interpolated_V | 0.95 |
| **AF700** | Interpolated_B | 0.93 |
| **AF700** | Interpolated_YG | 0.99 |
| **AF700** | Interpolated_R | 0.98 |
| **AF700** | FULL_SPECTRUM | 0.96 |
| **APC-Fire750** | Interpolated_UV | 0.95 |
| **APC-Fire750** | Interpolated_V | 0.97 |
| **APC-Fire750** | Interpolated_B | 0.93 |
| **APC-Fire750** | Interpolated_YG | 0.95 |
| **APC-Fire750** | Interpolated_R | 0.95 |
| **APC-Fire750** | FULL_SPECTRUM | 0.91 |
| **APC-Fire810** | Interpolated_UV | 0.72 |
| **APC-Fire810** | Interpolated_V | 0.74 |
| **APC-Fire810** | Interpolated_B | 0.68 |
| **APC-Fire810** | Interpolated_YG | 0.71 |
| **APC-Fire810** | Interpolated_R | 0.69 |
| **APC-Fire810** | FULL_SPECTRUM | 0.68 |

| Reference/Spillover | BUV496-A | BUV563-A | BUV615-A | BUV661-A | BUV737-A | BUV805-A | BV421-A | Pacific Blue-A | BV480-A | BV510-A |
|---|---|---|---|---|---|---|---|---|---|---|
| BUV496-A | 0 | 1.78 | 0.39 | 0.32 | 0.3 | 0.32 | 0.21 | 0.4 | 1.44 | 2.31 |
| BUV563-A | 0 | 0 | 1.28 | 0.86 | 0.67 | 0.5 | 0 | 0 | 0.41 | 0 |
| BUV615-A | 0 | 1.8 | 0 | 2.38 | 2.16 | 1.62 | 0.27 | 0 | 0 | 0 |
| BUV661-A | 0 | 0 | 0.69 | 0 | 3.73 | 2.64 | 0.48 | 0 | 0 | 0 |
| BUV737-A | 0 | 0 | 0 | 1.06 | 0 | 4.88 | 0 | 0 | 0 | 0 |
| BUV805-A | 0 | 0 | 0 | 0 | 1.6 | 0 | 0.36 | 0 | 0 | 0 |
| BV421-A | 0 | 0 | 0 | 0 | 0 | 0 | 0 | 2.88 | 1.8 | 1.63 |
| Pacific Blue-A | 0 | 0 | 0 | 0.36 | 0.47 | 0.51 | 0.88 | 0 | 1.98 | 1.13 |
| BV480-A | 9.9 | 0.94 | 0 | 0 | 0.3 | 0 | 0.19 | 1.1 | 0 | 3.21 |
| BV510-A | 10.06 | 4.67 | 0.49 | 0.64 | 0.81 | 0.5 | 0.27 | 0.36 | 2.13 | 0 |
| BV570-A | 0 | 4.38 | 0.93 | 0.69 | 0.45 | 0.4 | 0.63 | 0.52 | 0.43 | 0 |
| BV605-A | 0 | 1.3 | 4.46 | 1.12 | 1.03 | 0.87 | 0.33 | 0.25 | 0.3 | 0 |
| BV650-A | 0 | 0 | 0.82 | 3.59 | 1.3 | 0.94 | 0.59 | 0.7 | 0.07 | 0 |
| BV711-A | 0 | 0 | 0 | 1.06 | 3.82 | 2.04 | 0.69 | 0.68 | 0.42 | 0.38 |
| BV750-A | 0 | 0 | 0 | 0.39 | 4.48 | 2.61 | 0.02 | 0.29 | 0 | 0 |
| BV785-A | 0 | 0 | 0 | 0.17 | 1.9 | 3.89 | 0.61 | 0.41 | 0.28 | 0 |
| Alexa Fluor 488-A | 0 | 0 | 0 | 0.17 | 0.16 | 0 | 0 | 0.31 | 0.68 | 1.42 |
| Spark Blue 550-A | 0 | 1.05 | 0 | 0 | 0.28 | 0 | 0 | 0 | 1.14 | 2.49 |
| PerCP-A | 0 | 0 | 0 | 1.61 | 2.64 | 1.42 | 0 | 0 | 0 | 0 |
| BB700-A | 0 | 0 | 0 | 1.35 | 1.56 | 1.15 | 0.31 | 0 | 0.21 | 0 |
| PerCP-eFluor 710-A | 0 | 0 | 0 | 1.09 | 2.18 | 1.71 | 0.37 | 0 | 0 | 0 |
| PE-A | 0 | 2.35 | 0.42 | 0.35 | 0.11 | 0.2 | 0.38 | 0 | 0 | 0.31 |
| cFluor YG584-A | 0 | 0.71 | 0.48 | 0.36 | 0.25 | 0 | 0.31 | 0.29 | 0 | 0 |
| PE-Dazzle594-A | 0 | 0 | 3.81 | 1.26 | 0.51 | 0.34 | 0.13 | 0 | 0 | 0 |
| PE-Cy5-A | 0 | 0.18 | 1.34 | 1.51 | 0.84 | 0.54 | 0.22 | 0 | 0 | 0 |
| PE-Cy5.5-A | 0 | 0.31 | 0 | 0.83 | 1.09 | 0.79 | 0.32 | 0 | 0 | 0 |
| PE-Cy7-A | 0 | 0 | 0 | 0.34 | 0.75 | 1.73 | 0 | 0 | 0 | 0 |
| APC-A | 0 | 0 | 0 | 1.59 | 1.04 | 0.72 | 0.22 | 0 | 0 | 0 |
| Alexa Fluor 647-A | 0 | 0 | 0 | 0.53 | 0.35 | 0 | 0.02 | 0 | 0 | 0 |
| Spark NIR 685-A | 0 | 0 | 0 | 0.52 | 0.61 | 0.7 | 0 | 0 | 0.09 | 0 |
| Alexa Fluor 700-A | 0 | 0 | 0 | 0 | 1.38 | 1.04 | 0 | 0.99 | 0.14 | 1.39 |
| APC-Fire 750-A | 0 | 0 | 0 | 0.35 | 0.84 | 1.63 | 0 | 0 | 0 | 0 |
| APC-Fire 810-A | 0 | 0 | 0 | 0.43 | 0.47 | 1.98 | 0.34 | 0 | 0 | 0 |

| Reference/Spillover | BV570-A | BV605-A | BV650-A | BV711-A | BV750-A | BV785-A | Alexa Fluor 488-A | Spark Blue 550-A | PerCP-A | BB700-A | PerCP-eFluor 710-A |
|---|---|---|---|---|---|---|---|---|---|---|---|
| BUV496-A | 0.97 | 0 | 0 | 0.28 | 0 | 0 | 1.33 | 1 | 0 | 0 | 0 |
| BUV563-A | 1.12 | 0.49 | 0.28 | 0 | 0.34 | 0 | 0 | 2.2 | 0.59 | 0.55 | 0.5 |
| BUV615-A | 0.47 | 4.97 | 0.83 | 0.93 | 0.76 | 0.59 | 0 | 0.47 | 1.85 | 2 | 1.2 |
| BUV661-A | 0 | 0.77 | 5 | 1.48 | 1.4 | 0.94 | 0 | 0 | 2.23 | 1.73 | 1.32 |
| BUV737-A | 0 | 0 | 0 | 1.74 | 3.68 | 1.88 | 0 | 0.35 | 0.66 | 1.32 | 4.02 |
| BUV805-A | 0 | 0 | 0 | 0 | 0.9 | 2.25 | 0 | 0 | 0 | 0 | 0.58 |
| BV421-A | 0.09 | 0 | 0 | 0.26 | 0 | 0.28 | 0 | 0 | 0 | 0 | 0 |
| Pacific Blue-A | 0.63 | 0.53 | 0 | 0 | 0 | 0 | 0 | 0.72 | 0.43 | 0 | 0.6 |
| BV480-A | 2.13 | 1.39 | 0.57 | 0.42 | 0.42 | 0 | 0.99 | 1.04 | 0.22 | 0 | 0 |
| BV510-A | 2.81 | 2 | 1.49 | 0.94 | 0.86 | 0 | 0 | 0.39 | 0 | 0 | 0 |
| BV570-A | 0 | 2.45 | 1.2 | 0.62 | 0.06 | 0.65 | 0 | 0 | 0.75 | 0.47 | 0.47 |
| BV605-A | 1.17 | 0 | 2.37 | 1.35 | 1.16 | 1 | 0 | 0.39 | 1.43 | 1.11 | 0.88 |
| BV650-A | 0 | 0.92 | 0 | 2.03 | 1.64 | 1.51 | 0 | 0 | 1.43 | 1.2 | 0.97 |
| BV711-A | 0 | 0 | 0.7 | 0 | 3.26 | 2.9 | 0 | 0.46 | 0.66 | 1.3 | 1.32 |
| BV750-A | 0 | 0 | 0 | 0.98 | 0 | 3.96 | 0 | 0 | 0 | 0.59 | 0.86 |
| BV785-A | 0 | 0.06 | 0 | 0.46 | 1.95 | 0 | 0 | 0 | 0.42 | 0 | 0.43 |
| Alexa Fluor 488-A | 0.3 | 0.36 | 0 | 0.44 | 0 | 0.22 | 0 | 3.72 | 0.2 | 0.46 | 0.36 |
| Spark Blue 550-A | 1.49 | 1.07 | 0 | 0 | 0.06 | 0 | 1.1 | 0 | 0.94 | 1.28 | 1.07 |
| PerCP-A | 0 | 0 | 0 | 1.77 | 1.02 | 0 | 0 | 0 | 0 | 2.77 | 2.94 |
| BB700-A | 0.55 | 0.56 | 1.82 | 2.84 | 2 | 1.91 | 0 | 0.59 | 2.33 | 0 | 4.28 |
| PerCP-eFluor 710-A | 0 | 0 | 0.66 | 3.76 | 2.68 | 2.48 | 0 | 0.07 | 1.93 | 5.27 | 0 |
| PE-A | 3.62 | 1.29 | 0.78 | 0.35 | 0.2 | 0.15 | 0 | 1.15 | 0.89 | 0.91 | 0.67 |
| cFluor YG584-A | 1.37 | 0.82 | 0.53 | 0.29 | 0 | 0 | 0 | 0.65 | 1.05 | 0.93 | 0.56 |
| PE-Dazzle594-A | 0.85 | 3.38 | 0.97 | 0.86 | 0.4 | 0.49 | 0 | 0.66 | 2.2 | 2.67 | 1.74 |
| PE-Cy5-A | 0.04 | 0.84 | 4.22 | 4 | 1.11 | 0.83 | 0.13 | 0.27 | 4.22 | 10.01 | 3.07 |
| PE-Cy5.5-A | 0.6 | 0.4 | 1.25 | 3.76 | 1.2 | 1.05 | 0 | 0.37 | 2.52 | 10.49 | 5.69 |
| PE-Cy7-A | 0 | 0 | 0.24 | 3.46 | 0.85 | 3.78 | 0 | 0.32 | 0.32 | 0.6 | 4.31 |
| APC-A | 0 | 0.77 | 4.71 | 1.2 | 1.17 | 0.68 | 0 | 0 | 2.18 | 1.67 | 1.14 |
| Alexa Fluor 647-A | 0 | 0 | 1.54 | 0 | 0 | 0 | 0 | 0.07 | 1.22 | 0.88 | 0.64 |
| Spark NIR 685-A | 0 | 0 | 0.69 | 0.89 | 0.57 | 0.49 | 0 | 0 | 0.63 | 1.09 | 1 |
| Alexa Fluor 700-A | 0.17 | 0 | 0 | 2.25 | 1.21 | 1.38 | 0 | 0.91 | 0.63 | 1.61 | 1.23 |
| APC-Fire 750-A | 0 | 0 | 0 | 0.43 | 0.69 | 3.32 | 0 | 0 | 0.29 | 0.29 | 0.5 |
| APC-Fire 810-A | 0 | 0 | 0 | 0.7 | 1.64 | 3.59 | 0 | 0 | 0.29 | 0.3 | 0.52 |

| Reference/Spillover | PE-A | cFluor YG584-A | PE-Dazzle594-A | PE-Cy5-A | PE-Cy5.5-A | PE-Cy7-A | APC-A | Alexa Fluor 647-A | Spark NIR 685-A | Alexa Fluor 700-A | APC-Fire 750-A | APC-Fire 810-A |
|---|---|---|---|---|---|---|---|---|---|---|---|---|
| BUV496-A | 0.75 | 0 | 0.42 | 0 | 0 | 0 | 0.39 | 0 | 0 | 0.32 | 0 | 0 |
| BUV563-A | 6.98 | 2.9 | 1.29 | 0.94 | 0.45 | 0.23 | 1.21 | 1.01 | 0.77 | 0 | 0 | 0.21 |
| BUV615-A | 3.57 | 2.9 | 5.01 | 2.29 | 1.86 | 0.66 | 1.96 | 2.85 | 1.78 | 0.89 | 0.44 | 0.37 |
| BUV661-A | 0.91 | 0.13 | 0.57 | 3.02 | 1.84 | 0.61 | 6.69 | 7.89 | 5.63 | 1.94 | 1.68 | 1.05 |
| BUV737-A | 0.74 | 0 | 0 | 0.45 | 2.31 | 0.96 | 1.24 | 1.98 | 1.93 | 2.62 | 1.92 | 1.41 |
| BUV805-A | 0.03 | 0 | 0 | 0 | 0.39 | 0.48 | 0.87 | 0 | 0.51 | 0.39 | 1.46 | 1.54 |
| BV421-A | 0 | 0 | 0 | 0 | 0 | 0.18 | 0 | 0 | 0 | 0 | 0 | 0 |
| Pacific Blue-A | 1.37 | 0 | 0 | 0 | 0 | 0.32 | 1.11 | 0 | 0.62 | 0.53 | 0 | 0 |
| BV480-A | 1.08 | 0 | 0.36 | 0.01 | 0.2 | 0.17 | 0.59 | 0 | 0.63 | 0.33 | 0 | 0 |
| BV510-A | 1.96 | 0 | 0.52 | 0 | 0.41 | 0 | 0.48 | 0 | 0 | 0 | 0 | 0 |
| BV570-A | 2.95 | 3.09 | 1.1 | 1.08 | 0.61 | 0.43 | 1.24 | 0 | 0.93 | 0.4 | 0 | 0 |
| BV605-A | 3.49 | 4.02 | 1.32 | 1.81 | 1.26 | 0.43 | 1.47 | 2.57 | 1.12 | 0.58 | 0.31 | 0.22 |
| BV650-A | 0.78 | 0.45 | 0.63 | 1.96 | 1.18 | 0.38 | 2.48 | 3.53 | 1.96 | 0.86 | 0.66 | 0.31 |
| BV711-A | 0 | 0 | 0 | 0.71 | 1.14 | 0.57 | 1.81 | 3.47 | 3.66 | 2.9 | 1.63 | 1.08 |
| BV750-A | 0.52 | 0 | 0 | 0 | 0.64 | 0.35 | 0 | 0 | 0.65 | 0.89 | 1.68 | 1.24 |
| BV785-A | 0 | 0 | 0 | 0.23 | 0.33 | 0.44 | 0 | 0 | 0.3 | 0.51 | 2.15 | 1.18 |
| Alexa Fluor 488-A | 3.02 | 2.42 | 0.69 | 0.22 | 0.02 | 0.15 | 0 | 0 | 0 | 0.25 | 0.39 | 0 |
| Spark Blue 550-A | 3.81 | 2.56 | 0.86 | 1.06 | 0.63 | 0.26 | 1.4 | 1.05 | 0.98 | 0 | 0.32 | 0 |
| PerCP-A | 1.9 | 0 | 0 | 0 | 2.17 | 1.42 | 3.78 | 0 | 0 | 1.45 | 0 | 0 |
| BB700-A | 1.3 | 0.78 | 0.44 | 1.56 | 2.68 | 1.25 | 3 | 5.63 | 10.54 | 1.78 | 1.5 | 0.89 |
| PerCP-eFluor 710-A | 1.29 | 0 | 0 | 1.19 | 4.5 | 2.06 | 2.08 | 4.15 | 4.13 | 3.27 | 1.84 | 1.28 |
| PE-A | 0 | 9.31 | 2.19 | 1.19 | 0.7 | 0.17 | 1.33 | 1.69 | 0.95 | 0.12 | 0 | 0 |
| cFluor YG584-A | 4.01 | 0 | 1.46 | 1.54 | 0.92 | 0.33 | 1.01 | 1.78 | 0.66 | 0.23 | 0 | 0.25 |
| PE-Dazzle594-A | 6.19 | 9.27 | 0 | 3.15 | 1.83 | 0.62 | 3.77 | 4.19 | 3.02 | 0.66 | 0.15 | 0.22 |
| PE-Cy5-A | 1.27 | 1.22 | 1.28 | 0 | 3.59 | 1.49 | 8.8 | 10.54 | 9.4 | 2.64 | 0.94 | 0.69 |
| PE-Cy5.5-A | 2.84 | 1.99 | 0.62 | 1.62 | 0 | 2.56 | 2.16 | 3.67 | 6.17 | 1.14 | 0.97 | 0.78 |
| PE-Cy7-A | 0.77 | 0.34 | 0.18 | 0.48 | 3.84 | 0 | 0.56 | 0.83 | 0.7 | 0.69 | 3.63 | 1.64 |
| APC-A | 0 | 0.38 | 0.24 | 3.38 | 1.77 | 0.56 | 0 | 8.38 | 4.91 | 1.8 | 1.53 | 1.16 |
| Alexa Fluor 647-A | 0.36 | 0 | 0 | 1.95 | 1.07 | 0.33 | 4.71 | 0 | 5.45 | 1.67 | 1.62 | 1.07 |
| Spark NIR 685-A | 0 | 0 | 0 | 0.96 | 1.15 | 0.53 | 3.68 | 7.43 | 0 | 1.73 | 2.28 | 1.31 |
| Alexa Fluor 700-A | 0 | 0 | 0 | 0 | 1.01 | 0.77 | 1.8 | 4.17 | 3.3 | 0 | 2.82 | 1.83 |
| APC-Fire 750-A | 0 | 0 | 0 | 0.53 | 0.37 | 1.62 | 0.62 | 1.48 | 0 | 0.44 | 0 | 2.78 |
| APC-Fire 810-A | 0.82 | 0 | 0 | 0.9 | 0.46 | 1.12 | 1.67 | 2.26 | 1.8 | 0.58 | 2.96 | 0 |

| Reference/Spillover | BUV496-A | BUV563-A | BUV615-A | BUV661-A | BUV737-A | BUV805-A | BV421-A | PacBlue-A | BV480-A | BV510-A | BV570-A | BV605-A | BV650-A | BV711-A | BV750-A | BV785-A |
|---|---|---|---|---|---|---|---|---|---|---|---|---|---|---|---|---|
| BUV496-A | 0 | 2.22 | 1.36 | 0.55 | 0.5 | 0.56 | 1.55 | 0 | 5.48 | 10.36 | 3.79 | 3.26 | 1.22 | 0.81 | 2.88 | 1.33 |
| BUV563-A | 0 | 0 | 4.05 | 1.31 | 0.32 | 0.77 | 0.47 | 0 | 0 | 0 | 3.44 | 3.18 | 1.35 | 0.95 | 0.59 | 0.34 |
| BUV615-A | 0 | 0.9 | 0 | 2.12 | 0.53 | 0.51 | 0 | 0 | 0.11 | 0 | 1.75 | 3.97 | 2.36 | 1.6 | 1.29 | 0.65 |
| BUV661-A | 0 | 0.41 | 1.16 | 0 | 1.4 | 0.99 | 0.02 | 0 | 0 | 0.24 | 0 | 0 | 4.86 | 3.31 | 2.56 | 1.46 |
| BUV737-A | 0 | 0 | 0.52 | 0.66 | 0 | 2.54 | 1.33 | 0 | 0 | 0 | 1.35 | 0 | 0 | 5.33 | 7.37 | 4.61 |
| BUV805-A | 1.66 | 0.02 | 1.11 | 0.54 | 0.41 | 0 | 1.58 | 1.31 | 11.26 | 6.01 | 0 | 0 | 0 | 0 | 1.77 | 4.11 |
| BV421-A | 0.37 | 0.17 | 0.11 | 0 | 0.04 | 0 | 0 | 5.89 | 9.79 | 6.02 | 1.13 | 0.62 | 0.25 | 0.24 | 0.76 | 0.41 |
| PacBlue-A | 0 | 0.34 | 0.49 | 0.25 | 0 | 0.18 | 4.47 | 0 | 23.45 | 14.66 | 2.89 | 1.78 | 0.87 | 0.61 | 1.66 | 0.83 |
| BV480-A | 1.38 | 0.45 | 0.45 | 0.15 | 0.13 | 0.1 | 1.64 | 2.22 | 0 | 12.8 | 3.07 | 2.26 | 1.3 | 0.88 | 2.39 | 1.67 |
| BV510-A | 1.8 | 1.15 | 0.85 | 0.42 | 0.2 | 0.14 | 1.62 | 1.6 | 11.05 | 0 | 4.49 | 3.59 | 2.76 | 1.81 | 3.18 | 2.47 |
| BV570-A | 0 | 1.15 | 1.95 | 0.72 | 0.15 | 0.16 | 4.55 | 3.97 | 10.54 | 8.19 | 0 | 10.14 | 4.96 | 2.61 | 2.34 | 1.93 |
| BV605-A | 0 | 0.54 | 4.11 | 0.97 | 0.29 | 0.17 | 2.44 | 2.37 | 5.28 | 4.15 | 4.77 | 0 | 6.48 | 3.53 | 3.42 | 2.62 |
| BV650-A | 0 | 0.24 | 0.92 | 2 | 0.47 | 0.26 | 3.12 | 2.9 | 7.37 | 4.77 | 1.38 | 2.48 | 0 | 5.77 | 5.38 | 3.35 |
| BV711-A | 0 | 0 | 0 | 0.39 | 1.17 | 0.47 | 4.35 | 3.89 | 9.48 | 6.16 | 0.94 | 0.37 | 1.2 | 0 | 9.91 | 7.55 |
| BV750-A | 0 | 0 | 0.3 | 0 | 0.97 | 0.61 | 4.45 | 3.58 | 9.18 | 7.31 | 0.77 | 0.9 | 0.43 | 3.03 | 0 | 10.79 |
| BV785-A | 0 | 0 | 0 | 0.23 | 0.44 | 0.85 | 6.23 | 4.95 | 13.54 | 8.69 | 1.91 | 0 | 0.66 | 1.84 | 8.7 | 0 |
| AF488-A | 0 | 0 | 0.36 | 0 | 0 | 0 | 0.41 | 0 | 0 | 0 | 0.84 | 0.36 | 0 | 0.5 | 0.26 | 0 |
| SparkBlue-550-A | 0 | 0.41 | 0.59 | 0.29 | 0 | 0 | 1.02 | 0 | 0 | 0 | 4.37 | 4.15 | 2.25 | 1.73 | 1.46 | 1.25 |
| PerCP-A | 0 | 0 | 0 | 1.18 | 0.48 | 0 | 0.89 | 0 | 3.57 | 0 | 0 | 0 | 2.3 | 5.79 | 6 | 2.4 |
| BB700-A | 0 | 0 | 0.59 | 0.97 | 0.84 | 0.37 | 2.56 | 0 | 0 | 0 | 2.37 | 2.78 | 3.29 | 10.92 | 8.7 | 5.79 |
| PerCP-eFluor710-A | 0 | 0 | 0.43 | 0.64 | 0.86 | 0.4 | 2.82 | 0 | 0 | 0 | 0 | 0 | 1.46 | 12.95 | 10.1 | 7.78 |
| PE-A | 0 | 0.52 | 0.63 | 0.21 | 0 | 0.06 | 0.72 | 0 | 0 | 0 | 3.8 | 2.68 | 1.18 | 0.96 | 0.42 | 0.41 |
| cFluorYG584-A | 0 | 0.26 | 0.37 | 0.1 | 0.07 | 0 | 0.43 | 0 | 0.86 | 0 | 2.02 | 1.77 | 0.87 | 0.54 | 0.33 | 0.22 |
| PE-Dazzle594-A | 0 | 0.28 | 1.57 | 0.5 | 0.14 | 0 | 0.46 | 0 | 0 | 0 | 1.73 | 3.29 | 1.86 | 2.11 | 0.85 | 0.41 |
| PE-Cy5-A | 0 | 0 | 0.21 | 0.81 | 0.26 | 0.12 | 0.95 | 0 | 0 | 0 | 0.54 | 0.49 | 2.32 | 4.72 | 1.89 | 1.07 |
| PE-Cy5.5-A | 0 | 0.27 | 0.35 | 0.37 | 0.36 | 0.19 | 1.29 | 0 | 0 | 0 | 1.62 | 1.23 | 0.88 | 5.7 | 2.77 | 1.82 |
| PE-Cy7-A | 0 | 0 | 0.22 | 0.16 | 0.22 | 0.44 | 1.12 | 0.37 | 0 | 0 | 0.93 | 0.4 | 0 | 0.99 | 2.54 | 4.07 |
| APC-A | 0 | 0 | 0.31 | 1.23 | 0.37 | 0 | 0.76 | 0.73 | 2.44 | 0 | 0 | 0 | 4 | 2.65 | 2.56 | 1.27 |
| AF647-A | 0 | 0 | 0 | 0.45 | 0 | 0 | 0 | 0 | 0 | 0 | 1.12 | 0 | 1.18 | 1.11 | 0.47 | 0.37 |
| SparkNIR-685-A | 0 | 0 | 0.55 | 0.57 | 0.44 | 0 | 0 | 0 | 0 | 0 | 1.01 | 0 | 1.42 | 3.01 | 2.21 | 1.04 |
| AF700-A | 0 | 0 | 0 | 0.61 | 0.68 | 0.5 | 0 | 0 | 0 | 0 | 0 | 1.57 | 1.25 | 6.38 | 6.08 | 3.44 |
| APC-Fire750-A | 0 | 0 | 0 | 0.55 | 0.41 | 0.86 | 1.6 | 0 | 0 | 0 | 0 | 0 | 1.6 | 0 | 4.09 | 6.46 |
| APC-Fire810-A | 0 | 0 | 1.11 | 0.78 | 0.41 | 0.96 | 0 | 0 | 0 | 0 | 0 | 1.39 | 2.26 | 2 | 2.97 | 5.29 |

| Reference/Spillover | AF488-A | SparkBlue-550-A | PerCP-A | BB700-A | PerCP-eFluor710-A | PE-A | cFluorYG584-A | PE-Dazzle594-A | PE-Cy5-A | PE-Cy5.5-A | PE-Cy7-A | APC-A | AF647-A | SparkNIR-685-A | AF700-A | APC-Fire750-A | APC-Fire810-A |
|---|---|---|---|---|---|---|---|---|---|---|---|---|---|---|---|---|---|
| BUV496-A | 1.41 | 1.1 | 1.14 | 0 | 0.71 | 1.74 | 1.52 | 1.04 | 0.54 | 0.01 | 0 | 0.66 | 0.47 | 0 | 0.22 | 0 | 0 |
| BUV563-A | 0 | 1.98 | 1.02 | 0.73 | 1.17 | 7.05 | 8.77 | 3.14 | 1.72 | 1.58 | 0.45 | 1.76 | 0.96 | 0.61 | 0.2 | 0 | 0.25 |
| BUV615-A | 0 | 0 | 2.44 | 1.1 | 0.87 | 1.7 | 4.3 | 2.26 | 1.86 | 2.55 | 0.75 | 2.97 | 1.74 | 0.94 | 0.42 | 0.19 | 0.18 |
| BUV661-A | 0 | 0 | 4.61 | 1.71 | 1.63 | 0.96 | 0.65 | 0.61 | 2.78 | 3.65 | 1.05 | 13.08 | 16.15 | 8.53 | 3.74 | 2.14 | 1.62 |
| BUV737-A | 0 | 0 | 0 | 1.29 | 5.21 | 0 | 0.79 | 0 | 1.24 | 2.83 | 2.18 | 2.79 | 3.34 | 2.86 | 4.14 | 4.07 | 3.34 |
| BUV805-A | 0 | 0 | 0 | 0 | 0.84 | 0.07 | 1.19 | 1.11 | 0 | 0.94 | 1.36 | 0 | 0.98 | 0 | 0.68 | 2.73 | 3.39 |
| BV421-A | 0 | 0 | 0.18 | 0.06 | 0 | 0.21 | 0.29 | 0 | 0 | 0 | 0.05 | 0 | 0 | 0.07 | 0 | 0 | 0 |
| PacBlue-A | 0 | 0 | 0.47 | 0 | 0.53 | 0.56 | 1.07 | 0 | 0 | 0 | 0 | 0 | 0.43 | 0.31 | 0 | 0 | 0.27 |
| BV480-A | 0.56 | 0.42 | 0.96 | 0.08 | 0.19 | 0.97 | 1.16 | 0.32 | 0.31 | 0 | 0 | 0.4 | 0.39 | 0.16 | 0.11 | 0.06 | 0 |
| BV510-A | 0 | 0 | 1.9 | 0 | 0.27 | 1.25 | 1.43 | 0.52 | 0.67 | 0.21 | 0 | 0.9 | 0.86 | 0.36 | 0.19 | 0.1 | 0 |
| BV570-A | 0 | 0 | 3.84 | 0.66 | 0.94 | 3.9 | 8.15 | 1.97 | 1.75 | 1.57 | 0.43 | 1.58 | 1.29 | 0.74 | 0.24 | 0.16 | 0.21 |
| BV605-A | 0 | 0 | 4.46 | 0.78 | 0.9 | 1.64 | 3.76 | 1.72 | 2.02 | 1.61 | 0.52 | 1.84 | 1.47 | 0.67 | 0.4 | 0.13 | 0.13 |
| BV650-A | 0 | 0 | 4.46 | 0.79 | 0.69 | 0.55 | 0.65 | 0.51 | 1.87 | 1.62 | 0.44 | 5.1 | 5.47 | 2.72 | 1.09 | 0.59 | 0.41 |
| BV711-A | 0 | 0 | 2.74 | 1.01 | 2.23 | 0 | 0.45 | 0 | 1.12 | 1.61 | 0.96 | 2.15 | 3.04 | 2.6 | 2.6 | 1.87 | 1.34 |
| BV750-A | 0 | 0 | 1.08 | 0.41 | 1.07 | 0 | 0.46 | 0.01 | 0.31 | 0.65 | 0.73 | 0.53 | 0.86 | 0.74 | 0.8 | 1.63 | 1.13 |
| BV785-A | 0 | 0 | 0.9 | 0.26 | 0.63 | 0.52 | 0 | 0 | 0 | 0.4 | 1.12 | 0.72 | 0.6 | 0.52 | 0.3 | 2.03 | 1.64 |
| AF488-A | 0 | 5.73 | 0 | 0.33 | 0.61 | 2.33 | 1.9 | 0.66 | 0.38 | 0.62 | 0.13 | 0.36 | 0 | 0.18 | 0 | 0 | 0.15 |
| SparkBlue-550-A | 1.47 | 0 | 1.83 | 1 | 1.78 | 5.41 | 3.91 | 1.34 | 1.09 | 1.15 | 0.26 | 0.93 | 1.07 | 0.53 | 0 | 0.23 | 0 |
| PerCP-A | 0 | 0 | 0 | 2.26 | 3.84 | 0 | 0 | 0 | 3.3 | 3.66 | 0.72 | 4.97 | 6.27 | 3.15 | 1.05 | 0.52 | 0.68 |
| BB700-A | 0.55 | 1.35 | 6.93 | 0 | 9.29 | 3.05 | 1.85 | 0.82 | 3.88 | 5.33 | 1.66 | 6.95 | 9.24 | 7.36 | 3.3 | 2.55 | 1.73 |
| PerCP-eFluor710-A | 0 | 0 | 4.95 | 3.68 | 0 | 1.83 | 0.67 | 0 | 2.25 | 6.11 | 2.66 | 3.74 | 4.93 | 3.58 | 3.21 | 2.5 | 1.87 |
| PE-A | 0.23 | 0.61 | 0.95 | 0.79 | 1.24 | 0 | 16.55 | 3.47 | 1.59 | 1.52 | 0.49 | 0.43 | 0.41 | 0.31 | 0.07 | 0.06 | 0.12 |
| cFluorYG584-A | 0 | 0 | 0.7 | 0.51 | 0.52 | 2.76 | 0 | 1.5 | 1.02 | 1.42 | 0.48 | 0.38 | 0.47 | 0.27 | 0 | 0.08 | 0.12 |
| PE-Dazzle594-A | 0 | 0.29 | 1.8 | 1.79 | 2.73 | 5.24 | 7.54 | 0 | 3.25 | 3.27 | 0.85 | 1.05 | 1.07 | 0.86 | 0.16 | 0 | 0.16 |
| PE-Cy5-A | 0 | 0.28 | 3.8 | 4.48 | 5.44 | 2.32 | 1.61 | 0.76 | 0 | 7.63 | 1.76 | 9.63 | 10.44 | 5.54 | 1.67 | 1.05 | 0.82 |
| PE-Cy5.5-A | 0 | 0.36 | 2.57 | 5.2 | 6.89 | 4.9 | 4.33 | 1.7 | 2.6 | 0 | 2.59 | 2.74 | 3.27 | 3.08 | 1.11 | 0.93 | 0.66 |
| PE-Cy7-A | 0 | 0.37 | 0 | 0.46 | 1.12 | 1.95 | 1.98 | 0.64 | 0.47 | 0.84 | 0 | 0.57 | 0.64 | 0.36 | 0.26 | 1.83 | 1.46 |
| APC-A | 0 | 0 | 4.21 | 1.52 | 1.16 | 0.7 | 0.67 | 0 | 2.5 | 3.35 | 1.12 | 0 | 16.2 | 7.88 | 3.09 | 1.94 | 1.64 |
| AF647-A | 0 | 0.41 | 1.52 | 1.32 | 0.69 | 0.81 | 0 | 0 | 1.92 | 2.64 | 0.99 | 8.27 | 0 | 7.76 | 3.25 | 2.21 | 1.67 |
| SparkNIR-685-A | 0 | 0 | 3.26 | 1.8 | 1.09 | 0 | 0 | 0 | 2.57 | 4.01 | 1.56 | 7.92 | 11.15 | 0 | 4.21 | 3.24 | 2.28 |
| AF700-A | 0 | 0 | 1.68 | 2.11 | 2.9 | 2.43 | 0.05 | 0 | 2.31 | 4.4 | 2.29 | 5.16 | 7.47 | 5.79 | 0 | 4.4 | 3.75 |
| APC-Fire750-A | 0 | 0 | 1.05 | 0.88 | 1.51 | 0 | 0 | 0 | 2.09 | 1.38 | 4.08 | 5.03 | 5.43 | 2.49 | 1.51 | 0 | 7.2 |
| APC-Fire810-A | 0 | 0.91 | 2.82 | 1.24 | 1.22 | 1.24 | 0 | 0 | 2.93 | 2.63 | 2.88 | 8.35 | 9.74 | 4.61 | 1.89 | 4.78 | 0 |

| Fluorochrome/Detector | BUV496-A | BUV563-A | BUV615-A | BUV661-A | BUV737-A | BUV805-A | BV421-A | Pacific-Blue-A | BV480-A | BV510-A | BV570-A | BV605-A | BV650-A | BV711-A | BV750-A | BV785-A |
|---|---|---|---|---|---|---|---|---|---|---|---|---|---|---|---|---|
| BUV496-A | | 142 | 74 | 56 | 47 | 75 | 65 | 285 | 112 | 391 | 239 | 91 | 118 | 89 | 115 | 89 |
| BUV563-A | 299 | | 106 | 81 | 60 | 87 | 65 | 296 | 88 | 308 | 248 | 100 | 113 | 86 | 120 | 86 |
| BUV615-A | 284 | 149 | | 165 | 132 | 142 | 67 | 270 | 78 | 281 | 205 | 281 | 124 | 105 | 130 | 94 |
| BUV661-A | 297 | 99 | 79 | | 214 | 231 | 71 | 275 | 84 | 297 | 182 | 102 | 287 | 117 | 159 | 102 |
| BUV737-A | 303 | 100 | 62 | 90 | | 431 | 65 | 278 | 80 | 277 | 180 | 85 | 108 | 146 | 319 | 143 |
| BUV805-A | 319 | 103 | 65 | 54 | 96 | | 64 | 280 | 83 | 293 | 183 | 86 | 105 | 86 | 127 | 128 |
| BV421-A | 347 | 104 | 63 | 53 | 43 | 74 | | 702 | 136 | 358 | 202 | 90 | 111 | 89 | 110 | 85 |
| Pacific-Blue-A | 318 | 104 | 70 | 53 | 45 | 69 | 69 | | 113 | 304 | 196 | 87 | 110 | 87 | 115 | 84 |
| BV480-A | 765 | 122 | 70 | 54 | 45 | 74 | 67 | 373 | | 529 | 339 | 126 | 114 | 88 | 120 | 86 |
| BV510-A | 599 | 206 | 80 | 61 | 52 | 79 | 64 | 296 | 120 | | 302 | 127 | 114 | 94 | 121 | 92 |
| BV570-A | 268 | 211 | 82 | 62 | 46 | 77 | 71 | 314 | 82 | 276 | | 148 | 124 | 94 | 123 | 88 |
| BV605-A | 292 | 134 | 235 | 93 | 72 | 103 | 71 | 297 | 82 | 304 | 236 | | 183 | 122 | 147 | 102 |
| BV650-A | 315 | 98 | 86 | 219 | 86 | 108 | 78 | 309 | 83 | 294 | 190 | 105 | | 156 | 170 | 115 |
| BV711-A | 302 | 99 | 60 | 93 | 217 | 179 | 92 | 330 | 86 | 314 | 181 | 83 | 121 | | 303 | 186 |
| BV750-A | 283 | 95 | 62 | 55 | 223 | 198 | 69 | 298 | 86 | 300 | 179 | 84 | 114 | 107 | | 212 |
| BV785-A | 289 | 96 | 62 | 56 | 118 | 337 | 87 | 324 | 85 | 284 | 185 | 83 | 101 | 95 | 213 | |
| Alexa-Fluor-488-A | 339 | 104 | 73 | 59 | 43 | 70 | 65 | 315 | 95 | 379 | 208 | 89 | 109 | 86 | 115 | 86 |
| Spark-Blue-550-A | 337 | 116 | 66 | 54 | 44 | 70 | 64 | 295 | 95 | 357 | 229 | 100 | 112 | 89 | 116 | 84 |
| PerCP-A | 297 | 97 | 61 | 58 | 59 | 81 | 62 | 288 | 80 | 283 | 186 | 84 | 112 | 92 | 123 | 83 |
| BB700-A | 309 | 101 | 63 | 131 | 134 | 150 | 70 | 282 | 81 | 298 | 208 | 100 | 184 | 257 | 260 | 171 |
| PerCP-eFluor-710-A | 291 | 100 | 59 | 77 | 114 | 142 | 63 | 273 | 81 | 277 | 180 | 86 | 116 | 224 | 219 | 152 |
| PE-A | 301 | 244 | 83 | 66 | 47 | 75 | 84 | 291 | 87 | 291 | 734 | 165 | 135 | 93 | 122 | 80 |
| cFluor-YG584-A | 341 | 124 | 82 | 57 | 46 | 76 | 64 | 296 | 83 | 322 | 286 | 114 | 119 | 93 | 120 | 88 |
| PE-Dazzle594-A | 318 | 106 | 302 | 116 | 58 | 81 | 68 | 280 | 80 | 309 | 238 | 288 | 141 | 118 | 127 | 90 |
| PE-Cy5-A | 301 | 111 | 167 | 195 | 103 | 116 | 70 | 274 | 77 | 291 | 198 | 137 | 442 | 449 | 217 | 129 |
| PE-Cy5.5-A | 286 | 106 | 68 | 100 | 110 | 129 | 76 | 270 | 82 | 281 | 224 | 99 | 169 | 355 | 196 | 127 |
| PE-Cy7-A | 304 | 107 | 60 | 66 | 84 | 239 | 61 | 277 | 77 | 281 | 200 | 86 | 110 | 359 | 167 | 308 |
| APC-A | 292 | 101 | 62 | 102 | 67 | 84 | 66 | 285 | 77 | 296 | 188 | 101 | 247 | 111 | 133 | 98 |
| Alexa-Fluor-647-A | 311 | 99 | 66 | 62 | 46 | 77 | 63 | 297 | 79 | 300 | 191 | 85 | 138 | 88 | 112 | 85 |
| Spark-NIR-685-A | 296 | 101 | 63 | 58 | 54 | 80 | 62 | 265 | 81 | 286 | 176 | 85 | 119 | 99 | 124 | 93 |
| Alexa-Fluor-700-A | 360 | 112 | 75 | 56 | 62 | 82 | 67 | 321 | 84 | 303 | 185 | 91 | 118 | 102 | 132 | 92 |
| APC-Fire-750-A | 288 | 96 | 62 | 55 | 57 | 141 | 63 | 260 | 79 | 280 | 178 | 81 | 111 | 87 | 124 | 163 |
| APC-Fire-810-A | 289 | 102 | 60 | 56 | 48 | 155 | 64 | 288 | 79 | 289 | 191 | 89 | 115 | 89 | 152 | 154 |

| Fluorochrome/Detector | Alexa-Fluor-488-A | Spark-Blue-550-A | PerCP-A | BB700-A | PerCP-eFluor-710-A | PE-A | cFluor-YG584-A | PE-Dazzle594-A | PE-Cy5-A | PE-Cy5.5-A | PE-Cy7-A | APC-A | Alexa-Fluor-647-A | Spark-NIR-685-A | Alexa-Fluor-700-A | APC-Fire-750-A | APC-Fire-810-A |
|---|---|---|---|---|---|---|---|---|---|---|---|---|---|---|---|---|---|
| BUV496-A | 98 | 257 | 1144 | 38 | 104 | 54 | 83 | 34 | 20 | 24 | 16 | 228 | 273 | 242 | 223 | 111 | 118 |
| BUV563-A | 79 | 360 | 1428 | 46 | 114 | 152 | 167 | 54 | 26 | 27 | 16 | 243 | 299 | 265 | 228 | 112 | 116 |
| BUV615-A | 75 | 245 | 2448 | 78 | 149 | 91 | 158 | 163 | 43 | 52 | 21 | 288 | 361 | 303 | 310 | 115 | 126 |
| BUV661-A | 75 | 235 | 2772 | 71 | 156 | 52 | 88 | 35 | 53 | 52 | 22 | 653 | 672 | 675 | 522 | 202 | 175 |
| BUV737-A | 73 | 225 | 1532 | 63 | 343 | 53 | 80 | 31 | 22 | 66 | 27 | 258 | 319 | 348 | 737 | 242 | 212 |
| BUV805-A | 76 | 218 | 1251 | 38 | 111 | 51 | 82 | 31 | 21 | 25 | 18 | 225 | 274 | 256 | 256 | 165 | 181 |
| BV421-A | 76 | 237 | 1205 | 41 | 104 | 55 | 81 | 31 | 21 | 23 | 16 | 216 | 279 | 238 | 230 | 112 | 118 |
| Pacific-Blue-A | 73 | 233 | 1252 | 39 | 107 | 52 | 82 | 33 | 23 | 23 | 16 | 223 | 276 | 246 | 227 | 112 | 121 |
| BV480-A | 94 | 270 | 1218 | 40 | 104 | 58 | 87 | 34 | 22 | 24 | 16 | 230 | 284 | 259 | 227 | 109 | 116 |
| BV510-A | 77 | 231 | 1239 | 38 | 99 | 60 | 91 | 34 | 21 | 23 | 16 | 220 | 286 | 253 | 219 | 108 | 120 |
| BV570-A | 73 | 231 | 1365 | 42 | 113 | 74 | 131 | 41 | 24 | 27 | 17 | 238 | 288 | 268 | 225 | 108 | 119 |
| BV605-A | 75 | 245 | 2046 | 54 | 132 | 83 | 190 | 54 | 38 | 40 | 18 | 276 | 352 | 289 | 266 | 111 | 128 |
| BV650-A | 75 | 223 | 1995 | 56 | 133 | 55 | 84 | 37 | 39 | 39 | 18 | 324 | 393 | 350 | 303 | 132 | 126 |
| BV711-A | 81 | 218 | 1418 | 59 | 164 | 53 | 82 | 31 | 25 | 36 | 21 | 265 | 388 | 478 | 704 | 184 | 158 |
| BV750-A | 81 | 214 | 1195 | 41 | 124 | 53 | 82 | 31 | 22 | 28 | 17 | 237 | 289 | 262 | 292 | 184 | 162 |
| BV785-A | 75 | 210 | 1218 | 41 | 114 | 55 | 83 | 30 | 22 | 26 | 20 | 219 | 281 | 246 | 267 | 232 | 182 |
| Alexa-Fluor-488-A | | 660 | 1207 | 41 | 99 | 91 | 140 | 40 | 22 | 24 | 17 | 238 | 282 | 262 | 227 | 114 | 122 |
| Spark-Blue-550-A | 85 | | 1380 | 47 | 113 | 77 | 117 | 38 | 23 | 26 | 16 | 230 | 297 | 254 | 212 | 106 | 114 |
| PerCP-A | 76 | 237 | | 51 | 124 | 51 | 82 | 32 | 22 | 28 | 17 | 229 | 291 | 257 | 225 | 111 | 122 |
| BB700-A | 81 | 244 | 3913 | | 551 | 66 | 102 | 37 | 41 | 94 | 45 | 426 | 641 | 1558 | 669 | 236 | 181 |
| PerCP-eFluor-710-A | 71 | 230 | 2176 | 154 | | 54 | 85 | 30 | 28 | 93 | 45 | 266 | 403 | 481 | 709 | 193 | 172 |
| PE-A | 84 | 352 | 2276 | 64 | 141 | | 648 | 115 | 41 | 38 | 18 | 295 | 366 | 309 | 238 | 109 | 120 |
| cFluor-YG584-A | 78 | 247 | 1991 | 53 | 131 | 122 | | 67 | 36 | 37 | 18 | 244 | 336 | 279 | 235 | 106 | 126 |
| PE-Dazzle594-A | 82 | 265 | 3954 | 130 | 250 | 185 | 509 | | 74 | 67 | 25 | 556 | 548 | 573 | 332 | 117 | 125 |
| PE-Cy5-A | 81 | 232 | 9449 | 554 | 544 | 79 | 128 | 73 | | 173 | 66 | 1433 | 1537 | 1883 | 1085 | 220 | 188 |
| PE-Cy5.5-A | 74 | 248 | 4564 | 509 | 779 | 149 | 164 | 48 | 48 | | 93 | 375 | 534 | 1068 | 500 | 184 | 180 |
| PE-Cy7-A | 76 | 244 | 1415 | 52 | 530 | 68 | 92 | 32 | 26 | 148 | | 246 | 304 | 288 | 364 | 591 | 324 |
| APC-A | 77 | 237 | 2392 | 62 | 131 | 53 | 85 | 31 | 54 | 42 | 20 | | 652 | 512 | 418 | 175 | 156 |
| Alexa-Fluor-647-A | 77 | 236 | 1797 | 50 | 120 | 53 | 83 | 31 | 36 | 35 | 18 | 474 | | 604 | 429 | 186 | 164 |
| Spark-NIR-685-A | 75 | 217 | 1413 | 46 | 120 | 53 | 81 | 30 | 27 | 32 | 18 | 346 | 525 | | 420 | 208 | 151 |
| Alexa-Fluor-700-A | 76 | 231 | 1246 | 50 | 117 | 57 | 85 | 33 | 24 | 27 | 20 | 240 | 353 | 337 | | 197 | 153 |
| APC-Fire-750-A | 79 | 225 | 1275 | 40 | 109 | 52 | 81 | 29 | 23 | 25 | 34 | 240 | 287 | 265 | 243 | | 260 |
| APC-Fire-810-A | 75 | 232 | 1285 | 42 | 112 | 52 | 81 | 31 | 24 | 25 | 25 | 281 | 315 | 306 | 251 | 250 | |

| Fluorochrome/Detector | BUV395-A | LiveDeadBlue-A | BUV496-A | BUV563-A | BUV615-A | BUV661-A | BUV737-A | BUV805-A | BV421-A | eFluor450-A | BV480-A | BV510-A |
|---|---|---|---|---|---|---|---|---|---|---|---|---|
| BUV395-A | | 1665.05 | 162.54 | 1823.46 | 2231.54 | 595.37 | 428.79 | 21.06 | 249.00 | 1211.30 | 193.72 | 474.66 |
| LIVE-DEAD-Blue-A | 148.60 | | 203.35 | 2007.39 | 2541.71 | 619.25 | 441.99 | 21.40 | 444.45 | 3458.34 | 220.93 | 636.96 |
| BUV496-A | 80.33 | 736.50 | | 3614.43 | 3035.93 | 767.55 | 496.11 | 22.98 | 257.20 | 1544.85 | 266.05 | 1419.35 |
| BUV563-A | 65.19 | 663.55 | 199.10 | | 2536.62 | 645.06 | 459.36 | 21.79 | 235.07 | 1289.65 | 180.15 | 499.65 |
| BUV615-A | 57.43 | 630.32 | 154.36 | 1680.80 | | 686.30 | 469.19 | 23.10 | 240.60 | 1108.41 | 175.85 | 444.53 |
| BUV661-A | 68.00 | 585.84 | 204.73 | 1934.56 | 2505.89 | | 891.34 | 34.51 | 232.26 | 2265.79 | 204.34 | 647.75 |
| BUV737-A | 57.25 | 472.22 | 145.36 | 1690.78 | 2179.04 | 702.09 | | 58.29 | 228.80 | 1232.95 | 188.03 | 460.97 |
| BUV805-A | 142.48 | 1174.66 | 175.03 | 1759.51 | 2141.77 | 626.09 | 1661.65 | | 256.65 | 1046.33 | 180.14 | 421.65 |
| BV421-A | 60.10 | 710.17 | 158.36 | 1737.94 | 2026.45 | 576.89 | 392.66 | 21.69 | | 1547.28 | 210.78 | 479.84 |
| eFluor-450-A | 75.29 | 728.83 | 173.71 | 1974.90 | 2182.76 | 630.44 | 441.79 | 23.22 | 269.11 | | 238.77 | 630.14 |
| BV480-A | 91.17 | 1619.40 | 784.11 | 4223.36 | 2797.15 | 643.45 | 430.83 | 22.53 | 250.44 | 2517.04 | | 1060.65 |
| BV510-A | 65.93 | 687.81 | 596.36 | 5626.54 | 3341.52 | 785.97 | 592.50 | 26.06 | 260.52 | 1405.21 | 274.05 | |
| Pacific-Orange-A | 63.62 | 463.19 | 177.11 | 2720.13 | 3672.05 | 700.21 | 441.07 | 20.09 | 268.62 | 1549.86 | 206.68 | 564.18 |
| BV570-A | 61.22 | 458.58 | 356.58 | 12523.07 | 3728.76 | 690.62 | 487.17 | 23.00 | 408.79 | 1416.26 | 253.49 | 440.10 |
| BV605-A | 127.52 | 1882.74 | 229.69 | 2329.36 | 20655.19 | 893.81 | 541.90 | 28.77 | 763.84 | 3346.59 | 357.73 | 824.94 |
| BV650-A | 56.27 | 579.59 | 144.95 | 1675.78 | 2153.95 | 981.49 | 523.55 | 23.70 | 237.57 | 1085.26 | 174.84 | 420.98 |
| BV711-A | 58.07 | 602.68 | 166.20 | 1876.29 | 2238.15 | 639.82 | 630.69 | 26.30 | 230.13 | 1302.81 | 182.16 | 454.16 |
| BV750-A | 59.47 | 679.28 | 176.54 | 1968.41 | 2221.50 | 622.57 | 860.75 | 32.17 | 232.08 | 1819.03 | 195.12 | 486.98 |
| BV785-A | 55.19 | 601.32 | 157.66 | 1776.10 | 2085.91 | 575.81 | 452.05 | 29.40 | 238.51 | 1116.84 | 179.96 | 456.16 |
| BB515-A | 89.98 | 1041.18 | 215.32 | 2488.96 | 5192.10 | 703.12 | 483.06 | 26.75 | 294.98 | 3031.65 | 227.99 | 664.13 |
| FITC-A | 61.77 | 508.26 | 178.71 | 1952.83 | 2420.45 | 646.27 | 420.91 | 21.90 | 273.79 | 1075.74 | 202.41 | 676.17 |
| Spark-Blue-550-A | 83.86 | 1003.41 | 211.22 | 2361.84 | 6221.71 | 713.37 | 426.05 | 21.91 | 509.54 | 3278.28 | 208.37 | 730.78 |
| PE-A | 70.13 | 564.74 | 191.42 | 1837.03 | 2422.43 | 846.73 | 419.44 | 20.79 | 249.90 | 2269.78 | 186.29 | 605.33 |
| PE-Dazzle594-A | 58.61 | 471.14 | 180.50 | 1864.22 | 3092.37 | 665.03 | 421.43 | 20.66 | 221.08 | 1236.93 | 177.32 | 463.69 |
| PE-Alexa-Fluor-610-A | 91.89 | 1546.45 | 665.39 | 4571.58 | 12686.32 | 872.97 | 662.96 | 23.00 | 375.75 | 3969.05 | 417.34 | 652.87 |
| PE-Cy5-A | 61.35 | 919.00 | 402.04 | 2963.90 | 5742.53 | 1067.08 | 566.16 | 24.37 | 272.35 | 1796.90 | 255.01 | 486.93 |
| PerCP-A | 55.67 | 622.11 | 193.97 | 1920.78 | 2578.43 | 1414.06 | 1027.08 | 34.87 | 226.48 | 1186.16 | 184.33 | 438.44 |
| PerCP-Cy5.5-A | 56.49 | 607.15 | 151.57 | 1673.71 | 2150.32 | 696.90 | 613.47 | 27.11 | 224.30 | 1057.91 | 174.56 | 433.75 |
| PerCP-eFluor-710-A | 58.67 | 615.94 | 158.73 | 1835.79 | 2124.01 | 656.31 | 586.29 | 26.92 | 212.27 | 1402.33 | 184.50 | 465.35 |
| PE-Alexa-Fluor-700-A | 56.15 | 641.31 | 162.22 | 1900.72 | 2099.38 | 648.02 | 462.56 | 22.68 | 220.50 | 1326.41 | 180.42 | 490.73 |
| PE-Cy7-A | 57.95 | 684.26 | 168.88 | 1835.28 | 2134.61 | 612.91 | 486.32 | 29.54 | 233.24 | 1176.27 | 181.06 | 458.81 |
| cFluor-YG584-A | 55.81 | 611.23 | 193.59 | 2216.45 | 2953.13 | 729.39 | 419.44 | 21.05 | 258.66 | 1307.03 | 190.65 | 466.79 |
| PE-Fire-810-A | 423.84 | 4298.89 | 2527.35 | 7689.85 | 36262.65 | 9412.64 | 1335.01 | 153.66 | 1744.25 | 12243.81 | 1539.40 | 1535.93 |
| APC-A | 49.30 | 425.58 | 144.62 | 1802.60 | 1896.26 | 903.61 | 499.98 | 23.40 | 191.13 | 1243.70 | 181.81 | 462.98 |
| Alexa-Fluor-647-A | 67.99 | 818.97 | 197.07 | 2171.16 | 2560.64 | 648.86 | 426.28 | 22.91 | 235.94 | 2023.97 | 194.09 | 532.63 |
| Spark-NIR-685-A | 57.84 | 543.65 | 167.66 | 2107.08 | 2596.44 | 585.81 | 427.20 | 27.13 | 307.44 | 2105.56 | 208.55 | 436.20 |
| APC-R700-A | 55.30 | 579.42 | 148.55 | 1673.34 | 2006.80 | 581.95 | 472.35 | 23.62 | 218.40 | 1037.79 | 175.87 | 433.90 |
| APC-H7-A | 56.87 | 613.82 | 144.55 | 1680.90 | 2012.26 | 594.45 | 459.37 | 32.74 | 230.90 | 1031.40 | 172.19 | 428.39 |
| APC-Fire810-A | 56.59 | 627.44 | 151.93 | 1698.21 | 2020.99 | 584.20 | 419.63 | 33.26 | 218.53 | 1098.24 | 169.83 | 447.56 |

| Fluorochrome/Detector | PacOrange-A | BV570-A | BV605-A | BV650-A | BV711-A | BV750-A | BV785-A | BB515-A | FITC-A | SparkBlue-550-A | PerCP-A | PerCP-Cy5.5-A | PerCP-eFluor710-A | PE-A |
|---|---|---|---|---|---|---|---|---|---|---|---|---|---|---|
| BUV395-A | 833.04 | 680.93 | 766.68 | 678.65 | 1471.55 | 1191.73 | 1881.97 | 1934.25 | 1233.85 | 2416.06 | 1774.87 | 1547.99 | 659.55 | 370.91 |
| LIVE-DEAD-Blue-A | 882.80 | 788.99 | 897.67 | 622.51 | 1411.02 | 1214.98 | 1919.87 | 2232.06 | 1234.87 | 2952.22 | 2092.92 | 1910.30 | 678.49 | 396.80 |
| BUV496-A | 2075.20 | 1257.14 | 1173.94 | 711.14 | 1301.30 | 1215.73 | 1720.76 | 4028.56 | 1922.07 | 4056.43 | 2327.14 | 1704.50 | 684.48 | 424.48 |
| BUV563-A | 840.63 | 784.92 | 865.34 | 655.92 | 1422.57 | 1272.04 | 1699.21 | 2118.65 | 1317.73 | 2771.39 | 2860.48 | 2481.06 | 799.57 | 449.32 |
| BUV615-A | 824.17 | 672.98 | 817.97 | 649.79 | 1417.14 | 1160.21 | 1959.82 | 2006.84 | 1159.66 | 2369.28 | 1848.80 | 1601.79 | 758.35 | 381.08 |
| BUV661-A | 950.00 | 757.49 | 1064.28 | 933.01 | 1758.67 | 1338.62 | 2081.31 | 2340.77 | 1297.30 | 3036.02 | 2365.71 | 2649.97 | 853.57 | 517.20 |
| BUV737-A | 832.21 | 688.27 | 791.27 | 624.11 | 1551.77 | 1533.12 | 1972.21 | 1990.80 | 1225.48 | 2407.21 | 1875.41 | 1679.25 | 720.94 | 396.54 |
| BUV805-A | 904.03 | 679.02 | 782.60 | 734.78 | 1636.96 | 2388.63 | 7064.56 | 1852.83 | 1112.11 | 2221.02 | 1837.01 | 1829.27 | 854.80 | 465.87 |
| BV421-A | 884.74 | 702.56 | 815.04 | 666.73 | 1483.10 | 1187.81 | 1840.68 | 1922.85 | 1167.55 | 2234.14 | 1883.70 | 1565.10 | 674.06 | 372.56 |
| eFluor-450-A | 924.21 | 799.23 | 948.70 | 650.92 | 1417.51 | 1247.86 | 1811.89 | 2296.68 | 1206.05 | 2916.04 | 2424.94 | 2213.59 | 707.46 | 436.86 |
| BV480-A | 2220.47 | 1545.38 | 1579.42 | 708.27 | 1457.22 | 1290.76 | 1745.64 | 3034.97 | 1927.45 | 3185.24 | 2245.77 | 2309.34 | 733.86 | 409.00 |
| BV510-A | 1600.52 | 1647.53 | 1594.67 | 860.56 | 1646.29 | 1365.99 | 2068.17 | 2133.11 | 1250.63 | 2643.87 | 2172.23 | 1703.03 | 724.02 | 422.53 |
| Pacific-Orange-A | | 1235.73 | 1359.44 | 931.43 | 1475.59 | 1358.69 | 1837.91 | 2020.34 | 1298.90 | 2465.88 | 1930.66 | 1744.56 | 636.02 | 401.14 |
| BV570-A | 1567.75 | | 2151.91 | 789.38 | 2121.20 | 1184.33 | 2275.84 | 2431.95 | 1742.39 | 2389.79 | 3687.36 | 2774.02 | 1221.46 | 462.93 |
| BV605-A | 2815.59 | 901.23 | | 1027.50 | 1972.65 | 1611.39 | 2512.49 | 2451.29 | 3746.99 | 3233.20 | 4639.68 | 3640.37 | 2207.09 | 494.53 |
| BV650-A | 803.65 | 664.18 | 813.91 | | 1714.77 | 1336.05 | 2159.70 | 1925.53 | 1190.79 | 2262.14 | 1755.58 | 1572.19 | 743.29 | 421.45 |
| BV711-A | 815.29 | 710.31 | 856.45 | 700.42 | | 1600.08 | 2187.04 | 1996.21 | 1195.74 | 2349.74 | 1874.28 | 1643.46 | 738.60 | 375.83 |
| BV750-A | 868.41 | 717.49 | 815.49 | 633.09 | 1615.52 | | 2735.69 | 2116.84 | 1224.17 | 2470.61 | 1955.76 | 1695.06 | 716.58 | 367.58 |
| BV785-A | 852.31 | 700.81 | 803.21 | 633.81 | 1389.90 | 1361.28 | | 2097.15 | 1222.73 | 2408.05 | 1874.12 | 1524.46 | 708.63 | 379.18 |
| BB515-A | 2097.07 | 888.56 | 1214.94 | 785.67 | 1657.13 | 1458.27 | 2107.14 | | 6988.79 | 4341.61 | 4464.30 | 2811.01 | 1386.79 | 513.76 |
| FITC-A | 1286.81 | 906.08 | 928.77 | 662.30 | 1352.48 | 1199.94 | 1747.47 | 14545.34 | | 11322.61 | 3313.59 | 2658.61 | 876.37 | 515.45 |
| Spark-Blue-550-A | 3281.35 | 970.46 | 1086.28 | 725.71 | 1596.05 | 1386.54 | 2268.21 | 2381.54 | 6816.38 | | 3814.55 | 3404.04 | 1904.80 | 483.36 |
| PE-A | 913.13 | 905.80 | 1513.24 | 648.61 | 1419.08 | 1204.29 | 2777.86 | 2227.18 | 1346.46 | 3655.48 | | 6145.88 | 1242.81 | 675.86 |
| PE-Dazzle594-A | 862.48 | 697.10 | 954.42 | 667.01 | 1482.94 | 1203.98 | 1755.42 | 1986.24 | 1240.15 | 2589.49 | 2488.33 | | 985.91 | 481.75 |
| PE-Alexa-Fluor-610-A | 1822.10 | 741.41 | 1445.24 | 1778.84 | 4344.42 | 1370.10 | 2305.74 | 2557.82 | 1313.61 | 5942.75 | 3973.64 | 3426.92 | | 1190.99 |
| PE-Cy5-A | 1209.14 | 688.61 | 892.32 | 1104.65 | 3241.44 | 1332.69 | 2139.33 | 2052.27 | 1295.89 | 3045.97 | 3903.63 | 4129.82 | 1982.20 | |
| PerCP-A | 869.18 | 685.47 | 847.96 | 1036.52 | 1986.69 | 1558.27 | 2157.48 | 2015.11 | 1170.06 | 2422.74 | 2384.73 | 2579.93 | 1228.20 | 807.76 |
| PerCP-Cy5.5-A | 798.38 | 693.23 | 800.55 | 726.24 | 1863.68 | 1330.27 | 2092.24 | 1992.68 | 1167.17 | 2300.58 | 1834.79 | 1805.95 | 763.56 | 468.30 |
| PerCP-eFluor-710-A | 820.74 | 701.74 | 797.25 | 697.51 | 1977.64 | 1805.39 | 3004.84 | 2026.18 | 1186.37 | 2466.57 | 2015.34 | 1727.53 | 987.01 | 461.48 |
| PE-Alexa-Fluor-700-A | 862.64 | 712.04 | 813.36 | 618.79 | 1638.24 | 1216.98 | 1876.15 | 2001.73 | 1268.76 | 2488.41 | 2592.09 | 1884.98 | 725.60 | 409.72 |
| PE-Cy7-A | 809.62 | 702.12 | 804.53 | 676.25 | 1837.28 | 1277.10 | 2450.61 | 2003.74 | 1232.33 | 2453.11 | 19368.38 | 1961.17 | 708.22 | 486.98 |
| cFluor-YG584-A | 886.32 | 1047.69 | 976.82 | 718.44 | 1543.45 | 1197.74 | 1940.14 | 2066.47 | 1178.75 | 2475.62 | 5086.76 | 4326.68 | 2175.76 | 833.35 |
| PE-Fire-810-A | 6115.82 | 1388.67 | 1300.94 | 15257.80 | 13893.28 | 7784.98 | 15433.75 | 4823.55 | 1832.73 | 21234.97 | 951502.19 | 73376.21 | 2860.54 | 20220.98 |
| APC-A | 829.46 | 673.96 | 776.52 | 1170.60 | 1612.37 | 1339.80 | 1899.46 | 1914.27 | 1242.65 | 2358.33 | 1878.01 | 2125.95 | 755.05 | 623.80 |
| Alexa-Fluor-647-A | 866.22 | 768.82 | 781.62 | 790.25 | 1361.24 | 1268.51 | 2110.17 | 2487.72 | 1347.65 | 2739.69 | 2146.15 | 1207.09 | 660.95 | 576.53 |
| Spark-NIR-685-A | 786.26 | 778.11 | 680.07 | 759.02 | 1407.32 | 1181.83 | 2036.96 | 2202.43 | 1198.77 | 2269.37 | 2197.13 | 1847.73 | 744.29 | 430.75 |
| APC-R700-A | 782.71 | 691.70 | 758.03 | 667.91 | 1601.92 | 1209.84 | 1884.22 | 1926.78 | 1143.40 | 2346.59 | 1765.35 | 1529.80 | 681.85 | 376.75 |
| APC-H7-A | 763.21 | 661.40 | 792.60 | 646.26 | 1470.80 | 1257.61 | 2845.70 | 1950.83 | 1141.73 | 2278.84 | 1795.52 | 1487.68 | 704.35 | 367.42 |
| APC-Fire810-A | 796.90 | 680.55 | 780.12 | 629.31 | 1470.22 | 1294.00 | 2548.56 | 1968.85 | 1182.69 | 2316.55 | 1853.15 | 1569.60 | 705.71 | 378.91 |

| Fluorochrome/Detector | cFluorYG584-A | PE-Dazzle594-A | PE-AF610-A | PE-Cy5-A | PE-AF700-A | PE-Cy7-A | PE-Fire810-A | APC-A | AF647-A | SparkNIR-685-A | APC-R700-A | APC-Fire810-A | APC-H7-A |
|---|---|---|---|---|---|---|---|---|---|---|---|---|---|
| BUV395-A | 301.74 | 1264.44 | 1237.41 | 1018.69 | 296.22 | 95.01 | 136.86 | 1187.95 | 2983.61 | 2707.17 | 890.28 | 210.67 | 777.80 |
| LIVE-DEAD-Blue-A | 318.96 | 1446.66 | 1183.50 | 1043.52 | 312.14 | 91.64 | 139.97 | 1222.21 | 2887.37 | 2636.03 | 845.36 | 218.71 | 806.81 |
| BUV496-A | 327.85 | 1308.48 | 1214.34 | 1028.64 | 294.96 | 117.24 | 139.88 | 1388.24 | 3363.61 | 2785.63 | 849.63 | 206.41 | 806.44 |
| BUV563-A | 352.53 | 1508.03 | 1279.57 | 1126.97 | 315.51 | 105.81 | 144.38 | 1212.39 | 3044.69 | 2659.94 | 843.68 | 214.67 | 798.84 |
| BUV615-A | 320.55 | 1319.28 | 1245.56 | 1099.27 | 299.52 | 96.35 | 131.90 | 1274.61 | 2928.49 | 2695.15 | 893.66 | 211.53 | 794.38 |
| BUV661-A | 357.41 | 1526.24 | 1450.95 | 1407.37 | 349.49 | 99.88 | 139.54 | 1501.13 | 3641.38 | 3352.27 | 1058.18 | 232.63 | 892.46 |
| BUV737-A | 339.28 | 1688.04 | 1664.46 | 1314.15 | 327.35 | 93.56 | 150.76 | 1292.15 | 3122.98 | 3067.89 | 1220.66 | 263.77 | 921.50 |
| BUV805-A | 532.13 | 2248.28 | 2126.35 | 1286.54 | 406.02 | 95.42 | 263.48 | 1507.32 | 3466.73 | 2989.68 | 1062.45 | 610.40 | 2320.28 |
| BV421-A | 304.08 | 1321.44 | 1164.49 | 1020.23 | 317.10 | 91.98 | 140.24 | 1159.04 | 2872.90 | 2583.61 | 870.69 | 199.15 | 755.85 |
| eFluor-450-A | 320.63 | 1354.43 | 1233.55 | 1066.89 | 294.42 | 102.61 | 148.15 | 1275.88 | 2941.56 | 2740.62 | 857.37 | 205.60 | 776.80 |
| BV480-A | 338.67 | 1410.95 | 1206.89 | 1103.27 | 297.14 | 104.89 | 136.85 | 1224.01 | 2835.55 | 2888.21 | 933.28 | 208.49 | 790.61 |
| BV510-A | 329.67 | 1388.21 | 1248.91 | 1072.20 | 301.44 | 117.27 | 141.54 | 1334.88 | 3108.01 | 2774.08 | 889.06 | 214.72 | 804.66 |
| Pacific-Orange-A | 289.38 | 1413.42 | 1182.59 | 1079.04 | 309.37 | 102.55 | 128.71 | 1399.53 | 2686.09 | 2623.51 | 948.54 | 185.67 | 824.12 |
| BV570-A | 608.45 | 1470.58 | 1806.58 | 1166.09 | 350.12 | 249.75 | 133.62 | 1909.94 | 2814.21 | 3831.30 | 882.48 | 198.22 | 822.88 |
| BV605-A | 712.77 | 1597.56 | 2305.32 | 1350.82 | 391.84 | 427.63 | 165.71 | 1472.55 | 3443.61 | 3002.94 | 917.07 | 218.01 | 868.62 |
| BV650-A | 329.76 | 1396.79 | 1294.87 | 1256.87 | 313.68 | 91.26 | 141.64 | 1373.82 | 3189.48 | 3106.61 | 947.28 | 210.96 | 776.50 |
| BV711-A | 345.47 | 1425.12 | 1419.80 | 1184.25 | 322.33 | 93.61 | 142.14 | 1289.70 | 3063.64 | 2661.93 | 1288.31 | 225.62 | 749.38 |
| BV750-A | 338.59 | 1409.25 | 1294.86 | 1114.40 | 326.13 | 100.05 | 145.74 | 1322.93 | 2941.75 | 2737.20 | 912.92 | 233.92 | 824.78 |
| BV785-A | 311.53 | 1370.19 | 1237.74 | 1024.78 | 301.75 | 86.72 | 142.09 | 1223.26 | 2942.20 | 2689.06 | 885.48 | 212.86 | 799.77 |
| BB515-A | 402.78 | 1528.04 | 1353.63 | 1248.46 | 337.16 | 215.57 | 152.34 | 1261.92 | 3176.71 | 2712.41 | 850.28 | 212.93 | 802.34 |
| FITC-A | 380.29 | 1528.35 | 1213.43 | 1206.19 | 313.73 | 122.90 | 146.01 | 1264.27 | 2711.87 | 3192.22 | 906.12 | 202.30 | 801.39 |
| Spark-Blue-550-A | 476.16 | 1608.84 | 1474.16 | 1172.48 | 353.36 | 406.49 | 153.66 | 1462.15 | 3219.85 | 2713.36 | 943.55 | 224.79 | 829.14 |
| PE-A | 439.99 | 1904.60 | 1239.53 | 1107.35 | 369.76 | 238.53 | 143.01 | 1103.23 | 3043.56 | 2421.92 | 933.56 | 205.80 | 706.31 |
| PE-Dazzle594-A | 400.76 | 1703.35 | 1433.66 | 1253.10 | 330.97 | 119.75 | 146.87 | 1321.67 | 3122.64 | 2850.52 | 914.87 | 202.37 | 786.11 |
| PE-Alexa-Fluor-610-A | 741.92 | 3314.32 | 3165.59 | 2814.64 | 454.29 | 163.05 | 201.34 | 3210.97 | 5336.97 | 6304.92 | 1043.61 | 221.21 | 846.84 |
| PE-Cy5-A | 973.00 | 3050.08 | 2992.32 | 2526.95 | 544.55 | 220.28 | 213.19 | 2159.50 | 5230.16 | 4756.23 | 1304.32 | 243.97 | 908.72 |
| PerCP-A | | 2877.60 | 2270.16 | 1869.53 | 430.05 | 125.77 | 177.32 | 2197.06 | 4809.45 | 4091.61 | 1140.27 | 238.47 | 814.80 |
| PerCP-Cy5.5-A | 478.37 | | 2103.61 | 1662.59 | 401.38 | 95.43 | 170.22 | 1413.06 | 3529.19 | 3487.28 | 1075.94 | 249.07 | 831.92 |
| PerCP-eFluor-710-A | 671.99 | 3091.60 | | 1974.34 | 462.96 | 137.15 | 388.14 | 1536.80 | 4057.75 | 3716.40 | 2240.23 | 238.03 | 863.85 |
| PE-Alexa-Fluor-700-A | 389.63 | 1832.17 | 2235.00 | | 426.56 | 97.61 | 180.07 | 1303.11 | 3186.09 | 3109.96 | 1108.86 | 218.73 | 799.77 |
| PE-Cy7-A | 338.42 | 1668.60 | 2024.21 | 3319.02 | | 90.92 | 427.82 | 1243.04 | 3055.06 | 2816.77 | 921.13 | 274.91 | 857.30 |
| cFluor-YG584-A | 627.62 | 1926.69 | 1769.05 | 1899.52 | 374.29 | | 153.65 | 1534.25 | 3528.33 | 3289.84 | 986.81 | 208.07 | 772.13 |
| PE-Fire-810-A | 1702.67 | 126935.56 | 20991.18 | 133295.46 | 12304.26 | 503.54 | | 4480.06 | 83211.19 | 13890.37 | 3761.70 | 406.98 | 5822.62 |
| APC-A | 363.80 | 1544.23 | 1508.46 | 1446.72 | 331.35 | 91.89 | 144.19 | | 5176.52 | 4088.08 | 1129.59 | 271.20 | 872.98 |
| Alexa-Fluor-647-A | 455.68 | 2421.39 | 2577.51 | 2703.06 | 500.00 | 37.80 | 138.34 | 2814.03 | | 10175.35 | 1085.86 | 229.88 | 967.95 |
| Spark-NIR-685-A | 378.04 | 1489.05 | 1307.09 | 1315.59 | 344.87 | 86.03 | 165.26 | 1670.07 | 3701.69 | | 1187.73 | 215.96 | 837.10 |
| APC-R700-A | 309.39 | 1405.10 | 1253.10 | 1428.20 | 323.68 | 91.57 | 146.70 | 1308.85 | 3153.01 | 3250.66 | | 257.66 | 855.25 |
| APC-H7-A | 323.10 | 1347.25 | 1203.76 | 1050.33 | 476.52 | 86.66 | 188.28 | 1254.44 | 2902.29 | 2730.03 | 895.63 | | 1512.98 |
| APC-Fire810-A | 311.71 | 1366.98 | 1217.72 | 1062.81 | 326.04 | 87.11 | 194.54 | 1293.28 | 2993.60 | 2754.54 | 899.62 | 333.40 | |

| Fluorochrome/Detector | BUV496-A | BUV563-A | BUV615-A | BUV661-A | BUV737-A | BUV805-A | BV421-A | Pacific-Blue-A | BV480-A | BV510-A | BV570-A | BV605-A | BV650-A | BV711-A | BV750-A | BV785-A | Alexa-Fluor-488-A | Spark-Blue-550-A | PerCP-A | BB700-A | PerCP-eFluor-710-A | PE-A | cFluor-YG584-A | PE-Dazzle594-A | PE-Cy5-A | PE-Cy5.5-A | PE-Cy7-A | APC-A | Alexa-Fluor-647-A | Spark-NIR-685-A | Alexa-Fluor-700-A | APC-Fire-750-A |
|---|---|---|---|---|---|---|---|---|---|---|---|---|---|---|---|---|---|---|---|---|---|---|---|---|---|---|---|---|---|---|---|---|
| BUV496-A | | 325 | 106 | 86 | 191 | 475 | 19 | 448 | 177 | 497 | 503 | 147 | 103 | 121 | 374 | 283 | 113 | 456 | 1197 | 58 | 172 | 52 | 86 | 34 | 22 | 49 | 30 | 244 | 287 | 392 | 493 | 333 |
| BUV563-A | 322 | | 271 | 159 | 161 | 699 | 18 | 526 | 155 | 316 | 539 | 161 | 99 | 114 | 249 | 227 | 101 | 578 | 1227 | 85 | 234 | 125 | 266 | 86 | 37 | 69 | 42 | 317 | 356 | 432 | 503 | 338 |
| BUV615-A | 335 | 247 | | 375 | 315 | 710 | 18 | 543 | 151 | 329 | 452 | 230 | 155 | 167 | 338 | 249 | 90 | 350 | 2187 | 151 | 246 | 61 | 199 | 86 | 54 | 126 | 78 | 598 | 500 | 722 | 784 | 388 |
| BUV661-A | 314 | 165 | 114 | | 562 | 854 | 19 | 546 | 147 | 346 | 381 | 127 | 237 | 238 | 446 | 320 | 93 | 364 | 2986 | 180 | 288 | 47 | 79 | 35 | 64 | 135 | 83 | 1880 | 2998 | 4151 | 4245 | 1899 |
| BUV737-A | 340 | 160 | 73 | 75 | | 1307 | 18 | 538 | 161 | 352 | 378 | 116 | 91 | 205 | 627 | 515 | 89 | 387 | 1089 | 98 | 421 | 46 | 72 | 28 | 25 | 74 | 98 | 297 | 435 | 800 | 2853 | 2160 |
| BUV805-A | 355 | 171 | 81 | 72 | 145 | | 19 | 539 | 151 | 363 | 387 | 125 | 94 | 104 | 285 | 359 | 96 | 381 | 1156 | 56 | 172 | 48 | 75 | 30 | 22 | 52 | 51 | 245 | 288 | 389 | 486 | 964 |
| BV421-A | 428 | 190 | 81 | 63 | 136 | 339 | | 4214 | 553 | 1067 | 599 | 148 | 101 | 125 | 454 | 344 | 102 | 339 | 1199 | 61 | 173 | 47 | 85 | 28 | 21 | 47 | 28 | 237 | 269 | 373 | 426 | 344 |
| Pacific-Blue-A | 412 | 191 | 75 | 78 | 106 | 313 | 42 | | 318 | 728 | 454 | 140 | 104 | 114 | 334 | 254 | 105 | 427 | 1158 | 60 | 178 | 51 | 75 | 32 | 25 | 51 | 30 | 223 | 276 | 368 | 409 | 322 |
| BV480-A | 791 | 267 | 117 | 85 | 188 | 375 | 46 | 1297 | | 1587 | 1039 | 282 | 182 | 203 | 1028 | 829 | 137 | 485 | 1865 | 63 | 182 | 69 | 123 | 40 | 30 | 51 | 29 | 291 | 354 | 425 | 510 | 347 |
| BV510-A | 654 | 346 | 136 | 114 | 180 | 394 | 29 | 684 | 331 | | 924 | 253 | 209 | 222 | 794 | 695 | 93 | 351 | 2213 | 56 | 176 | 60 | 115 | 39 | 32 | 52 | 29 | 316 | 389 | 442 | 545 | 364 |
| BV570-A | 329 | 255 | 174 | 107 | 130 | 328 | 47 | 1022 | 228 | 521 | | 420 | 240 | 195 | 468 | 414 | 91 | 339 | 2588 | 91 | 223 | 87 | 304 | 68 | 45 | 70 | 46 | 327 | 397 | 457 | 557 | 376 |
| BV605-A | 314 | 222 | 537 | 245 | 249 | 458 | 42 | 942 | 206 | 481 | 1060 | | 526 | 417 | 867 | 831 | 88 | 337 | 4741 | 151 | 282 | 71 | 238 | 94 | 80 | 113 | 73 | 531 | 580 | 670 | 917 | 376 |
| BV650-A | 343 | 169 | 142 | 426 | 346 | 462 | 50 | 1125 | 250 | 556 | 483 | 195 | | 634 | 1233 | 1031 | 91 | 364 | 4787 | 137 | 244 | 47 | 84 | 39 | 68 | 106 | 66 | 1313 | 1870 | 2142 | 2242 | 1018 |
| BV711-A | 335 | 155 | 75 | 94 | 650 | 698 | 53 | 1111 | 235 | 533 | 402 | 125 | 117 | | 1996 | 1726 | 87 | 333 | 2453 | 146 | 491 | 45 | 75 | 27 | 38 | 95 | 104 | 501 | 818 | 1707 | 4127 | 2324 |
| BV750-A | 331 | 155 | 72 | 68 | 402 | 608 | 40 | 870 | 199 | 475 | 404 | 119 | 91 | 233 | | 1704 | 96 | 366 | 1174 | 64 | 218 | 47 | 69 | 27 | 22 | 54 | 62 | 252 | 321 | 479 | 1063 | 1461 |
| BV785-A | 320 | 149 | 71 | 68 | 210 | 746 | 53 | 975 | 216 | 508 | 413 | 119 | 100 | 154 | 1133 | | 96 | 359 | 1203 | 58 | 184 | 46 | 74 | 28 | 22 | 51 | 81 | 244 | 305 | 413 | 601 | 1646 |
| Alexa-Fluor-488-A | 366 | 157 | 85 | 64 | 108 | 279 | 17 | 481 | 123 | 317 | 400 | 124 | 93 | 114 | 278 | 214 | | 2248 | 1133 | 72 | 213 | 76 | 124 | 41 | 24 | 55 | 34 | 246 | 306 | 390 | 409 | 337 |
| Spark-Blue-550-A | 337 | 170 | 82 | 68 | 108 | 283 | 18 | 488 | 131 | 347 | 524 | 163 | 114 | 128 | 303 | 273 | 128 | | 1320 | 92 | 237 | 85 | 119 | 39 | 26 | 54 | 32 | 260 | 303 | 402 | 455 | 307 |
| PerCP-A | 329 | 157 | 75 | 95 | 152 | 295 | 18 | 537 | 157 | 339 | 368 | 123 | 106 | 193 | 438 | 295 | 92 | 373 | | 118 | 296 | 45 | 71 | 29 | 38 | 75 | 38 | 424 | 643 | 748 | 764 | 414 |
| BB700-A | 299 | 161 | 85 | 157 | 391 | 493 | 29 | 481 | 145 | 301 | 486 | 172 | 193 | 791 | 1304 | 1100 | 100 | 547 | 4607 | | 1488 | 76 | 99 | 38 | 97 | 204 | 145 | 1165 | 1864 | 3935 | 4252 | 2708 |
| PerCP-eFluor-710-A | 305 | 148 | 73 | 101 | 364 | 500 | 28 | 529 | 146 | 330 | 384 | 123 | 107 | 787 | 1332 | 1191 | 95 | 353 | 3064 | 338 | | 50 | 76 | 29 | 47 | 201 | 191 | 573 | 832 | 1619 | 3441 | 2231 |
| PE-A | 330 | 276 | 148 | 97 | 119 | 334 | 23 | 523 | 150 | 318 | 1276 | 310 | 167 | 191 | 312 | 287 | 108 | 552 | 1875 | 209 | 482 | | 1473 | 279 | 88 | 149 | 101 | 295 | 364 | 565 | 473 | 369 |
| cFluor-YG584-A | 345 | 184 | 94 | 69 | 108 | 281 | 18 | 575 | 152 | 340 | 605 | 176 | 116 | 120 | 277 | 244 | 95 | 376 | 1400 | 119 | 227 | 109 | | 88 | 48 | 102 | 74 | 262 | 323 | 436 | 473 | 362 |
| PE-Dazzle594-A | 299 | 186 | 254 | 143 | 158 | 303 | 20 | 529 | 152 | 330 | 535 | 300 | 188 | 296 | 371 | 290 | 101 | 405 | 2611 | 365 | 833 | 199 | 501 | | 149 | 242 | 135 | 399 | 527 | 890 | 648 | 402 |
| PE-Cy5-A | 344 | 158 | 88 | 264 | 280 | 381 | 26 | 499 | 151 | 334 | 423 | 137 | 267 | 761 | 705 | 538 | 99 | 423 | 5386 | 1079 | 1928 | 111 | 147 | 59 | | 665 | 320 | 3479 | 4883 | 6659 | 4921 | 2267 |
| PE-Cy5.5-A | 304 | 186 | 85 | 116 | 309 | 457 | 29 | 572 | 153 | 338 | 534 | 167 | 119 | 740 | 780 | 637 | 90 | 438 | 3045 | 917 | 1824 | 182 | 281 | 94 | 110 | | 358 | 769 | 1194 | 2834 | 2565 | 1716 |
| PE-Cy7-A | 300 | 155 | 80 | 66 | 159 | 579 | 21 | 535 | 152 | 346 | 406 | 129 | 94 | 132 | 529 | 906 | 95 | 384 | 1081 | 84 | 262 | 64 | 113 | 39 | 26 | 61 | | 270 | 329 | 418 | 625 | 2149 |
| APC-A | 307 | 150 | 75 | 155 | 177 | 309 | 17 | 510 | 144 | 324 | 339 | 115 | 182 | 186 | 391 | 283 | 84 | 366 | 2458 | 158 | 222 | 46 | 74 | 29 | 52 | 119 | 76 | | 2698 | 3452 | 3459 | 1689 |
| Alexa-Fluor-647-A | 352 | 151 | 72 | 80 | 123 | 285 | 17 | 549 | 149 | 351 | 381 | 130 | 107 | 124 | 265 | 214 | 91 | 393 | 1319 | 122 | 193 | 48 | 73 | 27 | 38 | 93 | 69 | 1064 | | 3058 | 3173 | 1676 |
| Spark-NIR-685-A | 319 | 158 | 72 | 76 | 139 | 285 | 17 | 518 | 146 | 324 | 364 | 124 | 97 | 141 | 315 | 244 | 86 | 386 | 1475 | 109 | 196 | 45 | 75 | 26 | 36 | 86 | 69 | 606 | 1147 | | 2512 | 1507 |
| Alexa-Fluor-700-A | 363 | 161 | 71 | 71 | 154 | 314 | 18 | 566 | 157 | 335 | 386 | 124 | 97 | 171 | 388 | 299 | 89 | 404 | 1130 | 89 | 212 | 46 | 72 | 26 | 27 | 71 | 62 | 331 | 523 | 1037 | | 1403 |
| APC-Fire-750-A | 312 | 166 | 74 | 67 | 131 | 431 | 18 | 536 | 149 | 333 | 374 | 114 | 99 | 112 | 343 | 501 | 92 | 360 | 1114 | 64 | 185 | 46 | 69 | 29 | 26 | 55 | 105 | 370 | 477 | 578 | 829 | |
| APC-Fire-810-A | 326 | 160 | 74 | 71 | 128 | 466 | 17 | 532 | 159 | 362 | 370 | 126 | 97 | 109 | 310 | 399 | 97 | 392 | 1255 | 71 | 189 | 46 | 74 | 27 | 33 | 64 | 85 | 521 | 684 | 893 | 941 | 1741 |

| APC-Fire-810-A |
| --- |
| 620 |
| 610 |
| 685 |
| 1609 |
| 1801 |
| 1281 |
| 604 |
| 614 |
| 643 |
| 627 |
| 592 |
| 648 |
| 898 |
| 1744 |
| 1204 |
| 1458 |
| 582 |
| 623 |
| 643 |
| 1924 |
| 1806 |
| 651 |
| 672 |
| 687 |
| 2129 |
| 1387 |
| 1929 |
| 1554 |
| 1359 |
| 1297 |
| 1268 |
| 2601 |

| Fluorochrome/Detector | BUV395-A | LiveDeadBlue-A | BUV496-A | BUV563-A | BUV615-A | BUV661-A | BUV737-A | BUV805-A | BV421-A | eFluor450-A | BV480-A | BV510-A |
|---|---|---|---|---|---|---|---|---|---|---|---|---|
| BUV395-A | NA | 1286.15 | 342.73 | 1409.86 | 1643.91 | 414.15 | 869.38 | 107.78 | 73.66 | 1338.5 | 230.53 | 595.02 |
| LIVE-DEAD-Blue-A | 123.41 | NA | 443.02 | 1830.69 | 1859.41 | 486.85 | 970.37 | 109.95 | 138.54 | 2099.84 | 306.58 | 769.06 |
| BUV496-A | 93.06 | 728.83 | NA | 2933.7 | 3362.15 | 718.55 | 1539.66 | 230.83 | 99.95 | 1812.44 | 355.56 | 1585.88 |
| BUV563-A | 94.47 | 1100.57 | 570.24 | NA | 3296.88 | 723.23 | 1060.06 | 148.43 | 89.4 | 2130.35 | 300.92 | 719.65 |
| BUV615-A | 61.24 | 638.24 | 326.86 | 1413.93 | NA | 644.73 | 905.63 | 109.96 | 70.8 | 1327.57 | 215.05 | 538.07 |
| BUV661-A | 87.68 | 736.08 | 390.96 | 1588.38 | 1965.92 | NA | 2303.55 | 176.27 | 80.34 | 1650.67 | 240.87 | 630.91 |
| BUV737-A | 64.38 | 495.47 | 275.84 | 1272.95 | 1646.85 | 445.6 | NA | 273.47 | 73.95 | 1410.73 | 231.58 | 590.77 |
| BUV805-A | 192.46 | 965.63 | 346.81 | 1452.38 | 1792.53 | 466.72 | 1314.46 | NA | 97.99 | 1399.18 | 236.53 | 562.14 |
| BV421-A | 59.34 | 759.22 | 349.98 | 1367.47 | 1703.79 | 385.59 | 762.87 | 102.41 | NA | 6492.9 | 715.92 | 1525.89 |
| eFluor-450-A | 93.61 | 803.13 | 389.4 | 1586 | 2032.81 | 444.67 | 929.56 | 115.64 | 326.12 | NA | 583.89 | 1534.5 |
| BV480-A | 95.92 | 686.1 | 1109.74 | 2987.99 | 4296.34 | 609.16 | 1403.8 | 155.99 | 281.09 | 6321.05 | NA | 3252.88 |
| BV510-A | 85.78 | 729.03 | 759.43 | 3366.21 | 4985.92 | 957.67 | 1620.38 | 196.7 | 213.47 | 3262.26 | 739.89 | NA |
| Pacific-Orange-A | 94.26 | 794.57 | 453.21 | 2172.3 | 3124.34 | 714.62 | 1137.83 | 132.94 | 127.74 | 2204.17 | 326.74 | 1380.91 |
| BV570-A | 88.63 | 733.04 | 419.16 | 2280.33 | 4143.12 | 797.2 | 1001.17 | 139.83 | 278.22 | 2771.79 | 351.7 | 787.26 |
| BV605-A | 120.2 | 1151.52 | 565.83 | 2584.76 | 6773.07 | 1073.72 | 1479.85 | 159.91 | 199.83 | 2854.23 | 302.55 | 812.73 |
| BV650-A | 57.72 | 575.14 | 298.3 | 1245.3 | 1911.61 | 1062.3 | 1416.36 | 132.01 | 114.07 | 1544.84 | 252.52 | 582.96 |
| BV711-A | 58.92 | 601.63 | 318.29 | 1197.24 | 1696.53 | 484.45 | 1877.49 | 157.7 | 112.62 | 1521.76 | 256.59 | 620.44 |
| BV750-A | 68.13 | 673.11 | 355.11 | 1481.59 | 1702.51 | 448.44 | 1659.49 | 194.46 | 107.13 | 1734.77 | 250.46 | 631.97 |
| BV785-A | 63.69 | 576.65 | 275.75 | 1261.81 | 1533.63 | 391.94 | 924.55 | 234.76 | 128.35 | 1533.65 | 231.52 | 584.77 |
| BB515-A | 116.37 | 1113.77 | 441.84 | 1785.71 | 2136.39 | 555.91 | 988.99 | 153.59 | 241.67 | 2605.91 | 321.65 | 838.25 |
| FITC-A | 67.46 | 622.56 | 326.75 | 1327.68 | 1731.46 | 418.2 | 770.7 | 117.98 | 80.72 | 1551.49 | 233.21 | 826.51 |
| Spark-Blue-550-A | 109.28 | 1128.26 | 435.49 | 1810.76 | 2411.5 | 546.18 | 983.14 | 146.08 | 102.21 | 2400.15 | 315.68 | 887.38 |
| PE-A | 62.25 | 594.42 | 301.54 | 1303.3 | 1605.67 | 978.18 | 2458.97 | 172.54 | 78.11 | 1326.32 | 219.92 | 559.63 |
| PE-Dazzle594-A | 59.24 | 592.53 | 285.17 | 1208.57 | 1548.9 | 653.94 | 1616.53 | 150.34 | 70.78 | 1177.7 | 219.16 | 547.82 |
| PE-Alexa-Fluor-610-A | 80.2 | 634.52 | 308.89 | 1331.83 | 1601.2 | 513.56 | 1557.66 | 155.84 | 83.97 | 1958.84 | 243.2 | 789.66 |
| PE-Cy5-A | 111.68 | 1073.38 | 471.03 | 1742.86 | 1961.58 | 457.11 | 801.02 | 106.76 | 76.97 | 2810.9 | 283.07 | 671.5 |
| PerCP-A | 75.98 | 762.6 | 433.98 | 1701.11 | 2011.63 | 466.46 | 809.48 | 109.82 | 75.7 | 1721.93 | 230.65 | 584.08 |
| PerCP-Cy5.5-A | 71.97 | 671.83 | 402.17 | 1532.83 | 2186.33 | 498.35 | 796.02 | 106.8 | 69.58 | 1584.66 | 231.93 | 585.28 |
| PerCP-eFluor-710-A | 84.73 | 808.16 | 458.33 | 1794.52 | 2724.27 | 721.45 | 1117.1 | 124.78 | 82.75 | 2053.72 | 245.89 | 666.62 |
| PE-Alexa-Fluor-700-A | 65.65 | 668.86 | 362.49 | 1510.65 | 1713.27 | 738.91 | 1182.04 | 114.33 | 76.62 | 1465.14 | 227.44 | 589.98 |
| PE-Cy7-A | 71.23 | 729.89 | 391.74 | 1565.77 | 1813.06 | 463.74 | 1119.23 | 113.98 | 77 | 1775.65 | 238.91 | 659.23 |
| cFluor-YG584-A | 60.56 | 636.98 | 307.97 | 1304.87 | 1582.53 | 411.03 | 885.33 | 149.8 | 71.13 | 1347.73 | 226.91 | 572.96 |
| PE-Fire-810-A | 112.05 | 979.62 | 563.73 | 2286.1 | 2506.47 | 628.44 | 1188.28 | 472.18 | 103.56 | 2227.21 | 257.7 | 709.37 |
| APC-A | 58.61 | 507.68 | 299.92 | 1253.09 | 1675.72 | 772.42 | 1258.23 | 118.88 | 69.88 | 1273.04 | 230.74 | 561.93 |
| Alexa-Fluor-647-A | 91.54 | 784.71 | 409.07 | 1725.62 | 2118.22 | 567.44 | 1004.39 | 117.05 | 85.07 | 1812.14 | 257.92 | 712.45 |
| Spark-NIR-685-A | 126.27 | 899.03 | 422.13 | 1331.24 | 1977.98 | 513.02 | 989.03 | 129.11 | 88.01 | 2018.6 | 257.81 | 773.46 |
| APC-R700-A | 53.53 | 560.17 | 267.79 | 1167.87 | 1459.14 | 412.14 | 1049.7 | 107.78 | 66.28 | 1183.04 | 215.4 | 545.73 |
| APC-H7-A | 52.53 | 564.53 | 266.67 | 1166.08 | 1463.5 | 397.19 | 890.93 | 171.36 | 67.66 | 1143.75 | 209.94 | 534.41 |
| APC-Fire810-A | 62.71 | 533.83 | 289.77 | 1289.82 | 1660.5 | 454.69 | 921.61 | 202.18 | 71.28 | 1349.36 | 228.22 | 588.87 |

| Fluorochrome/Detector | PacOrange-A | BV570-A | BV605-A | BV650-A | BV711-A | BV750-A | BV785-A | BB515-A | FITC-A | SparkBlue-550-A | PerCP-A | PerCP-Cy5.5-A | PerCP-eFluor710-A |
|---|---|---|---|---|---|---|---|---|---|---|---|---|---|
| BUV395-A | 2465.47 | 979.06 | 666.12 | 504.68 | 1300.1 | 1938.46 | 2029.63 | 1544.52 | 1546.71 | 1458.38 | 262.32 | 1730.8 | 1769.96 |
| LIVE-DEAD-Blue-A | 3272.42 | 1090.22 | 820.58 | 558.75 | 1374.79 | 2305.76 | 2359.06 | 1741.19 | 1709.42 | 1738.52 | 300.26 | 1828.95 | 2198.65 |
| BUV496-A | 5562.25 | 2379.42 | 1310.32 | 658.06 | 1672.57 | 3949.73 | 4156.19 | 3124.06 | 2980.29 | 2529.25 | 318.9 | 2314.23 | 2170.95 |
| BUV563-A | 3312.04 | 1211.56 | 833.82 | 655.82 | 1673.42 | 2231.16 | 2321.31 | 2211.66 | 2008.75 | 2527.92 | 305.38 | 2192.34 | 2418.96 |
| BUV615-A | 2542.44 | 981.19 | 708.98 | 523.44 | 1375.71 | 1976.34 | 2006.87 | 1435.01 | 1530.19 | 1482.73 | 295.35 | 1816.13 | 1888.42 |
| BUV661-A | 2811.08 | 1113.74 | 779.98 | 859.69 | 1918.97 | 2612.73 | 2313.88 | 1747.05 | 1811.97 | 1791.49 | 456.43 | 2844.6 | 2997.54 |
| BUV737-A | 2664.14 | 991.76 | 671.7 | 504.63 | 1635.27 | 2869.71 | 2835.5 | 1451.06 | 1514.7 | 1354.41 | 311.66 | 2164.81 | 2622.99 |
| BUV805-A | 2565.78 | 982.61 | 664.28 | 540.9 | 1385.79 | 2897.94 | 6008.02 | 1499.45 | 1662.21 | 1494.1 | 273.43 | 1849.09 | 1900.64 |
| BV421-A | 4860.59 | 1445.12 | 856.54 | 520.72 | 1347.21 | 2687.6 | 2640.3 | 1370.9 | 1295.04 | 1285.04 | 275.42 | 1860.35 | 1841.67 |
| eFluor-450-A | 4579.36 | 1573.96 | 934.25 | 576.91 | 1533.13 | 2803.19 | 2642.09 | 1798.3 | 1723.75 | 1842.25 | 322.9 | 2172.53 | 2167.61 |
| BV480-A | 15279.22 | 4682.37 | 2305.73 | 1213.42 | 2690.07 | 9032.51 | 9525.71 | 2893.85 | 2814.49 | 2291.14 | 429.8 | 2520.83 | 2493.56 |
| BV510-A | 11559.34 | 4737.75 | 2660.41 | 1654.5 | 3578.79 | 8574.15 | 10696.01 | 1515.55 | 1362.84 | 1643.3 | 522.32 | 2826.44 | 2862.57 |
| Pacific-Orange-A | NA | 3233.76 | 2142.96 | 1365.44 | 2460.54 | 4964.44 | 5882.41 | 1596.61 | 1521.85 | 1765.82 | 474.5 | 2717.43 | 2808.31 |
| BV570-A | 3582.14 | NA | 2994.82 | 1714.75 | 2564.88 | 3992.6 | 4553.27 | 1487.25 | 1405.38 | 1592.02 | 577.93 | 3048.92 | 3365.49 |
| BV605-A | 3519.43 | 1938.73 | NA | 2047.62 | 3978.48 | 5332.7 | 5542.28 | 2093.53 | 2059.09 | 2558.54 | 767.12 | 3877.06 | 4359 |
| BV650-A | 2678.06 | 994.13 | 825.17 | NA | 4188.21 | 5255.34 | 5157.7 | 1396.22 | 1498.06 | 1312.31 | 671.96 | 3198.2 | 3373.93 |
| BV711-A | 2642.42 | 1073.74 | 691.42 | 519.69 | NA | 7060.91 | 7284.97 | 1438.27 | 1538.02 | 1382.07 | 460.78 | 3129.89 | 3711.31 |
| BV750-A | 2769.67 | 1075.91 | 724.92 | 523.08 | 2301.69 | NA | 10285.6 | 1642.67 | 1701.83 | 1548.23 | 347.99 | 2390.53 | 2370.61 |
| BV785-A | 2500.99 | 1000.8 | 693.43 | 485.16 | 1490.97 | 4162.07 | NA | 1319.94 | 1444.27 | 1327.93 | 277.93 | 2023.49 | 1909.58 |
| BB515-A | 6903.66 | 1418.25 | 986.6 | 685.87 | 1661.43 | 2915.59 | 2734.35 | NA | 86359.12 | 4384.44 | 365.05 | 2403.1 | 3010.51 |
| FITC-A | 3169.6 | 1344.58 | 829.75 | 504.24 | 1441.86 | 2236.87 | 2387.7 | 8510.4 | NA | 5309.4 | 276.8 | 1917.3 | 1990.75 |
| Spark-Blue-550-A | 5585.69 | 1957.05 | 1172.63 | 817.36 | 2080.83 | 3575.68 | 3701.62 | 3169.46 | 15123.88 | NA | 461.62 | 3310.31 | 3551.25 |
| PE-A | 2477.44 | 962.42 | 664.12 | 840.14 | 5575.8 | 7780.95 | 7423.12 | 1420.54 | 1507.13 | 1322.25 | NA | 8568.31 | 7570.63 |
| PE-Dazzle594-A | 2365.28 | 931.54 | 633.47 | 616.42 | 4877.52 | 5647.73 | 5747.51 | 1458.17 | 1559.35 | 1333.74 | 915.71 | NA | 6195.46 |
| PE-Alexa-Fluor-610-A | 2634.81 | 1324.75 | 808.5 | 620.17 | 4519.01 | 5307.56 | 5815.24 | 1807.68 | 1599.09 | 2686.71 | 656.23 | 5624.36 | NA |
| PE-Cy5-A | 2906.75 | 1373.42 | 1004.12 | 647.29 | 1519.65 | 2148.75 | 2449.31 | 2231.71 | 1713.9 | 3857.25 | 296.43 | 2275.1 | 2918.19 |
| PerCP-A | 2609.04 | 1460.42 | 1061.18 | 711.35 | 1830.19 | 2141.39 | 2257.42 | 1488.83 | 1555.44 | 1586.81 | 345.12 | 2406.25 | 3007.57 |
| PerCP-Cy5.5-A | 2675.43 | 989.55 | 815.86 | 607.79 | 1698.3 | 2052.53 | 2215.01 | 1531.41 | 1594.34 | 1605.62 | 343.28 | 2283.52 | 2563.33 |
| PerCP-eFluor-710-A | 2931.07 | 1141.25 | 931.99 | 1157.45 | 3739.48 | 2998.17 | 2649.1 | 1897.52 | 1829.38 | 1914.88 | 657.19 | 5101.69 | 6681.32 |
| PE-Alexa-Fluor-700-A | 2650.23 | 1009.98 | 679.88 | 743.89 | 3729.61 | 2804.88 | 2631.78 | 1571.41 | 1547.97 | 1494.96 | 623.91 | 4521.05 | 6490.96 |
| PE-Cy7-A | 2730.41 | 1105.02 | 768.19 | 535.51 | 2578.91 | 2479.45 | 2607.45 | 1728.97 | 1720.21 | 1707.96 | 385.59 | 2638.82 | 4795.1 |
| cFluor-YG584-A | 2510.25 | 980.01 | 658.28 | 512.34 | 1359.99 | 2542.67 | 3913.75 | 1486.56 | 1588.06 | 1401.99 | 273.4 | 1844.35 | 2077.98 |
| PE-Fire-810-A | 3060.17 | 1970.75 | 1295.02 | 823.09 | 3544.92 | 4411.53 | 10510.18 | 2088.69 | 2395.74 | 2444.36 | 555.27 | 4464.77 | 6282.08 |
| APC-A | 2624.7 | 957.75 | 666.83 | 837.84 | 2085.91 | 2648.27 | 2434.76 | 1467.35 | 1560.61 | 1349.35 | 455.53 | 2991.27 | 3276.59 |
| Alexa-Fluor-647-A | 3172.29 | 1136.09 | 885.59 | 635.46 | 1690.57 | 2232.5 | 2421.04 | 1689.98 | 1779.95 | 1900.82 | 354.34 | 2443.29 | 2832.9 |
| Spark-NIR-685-A | 3277.33 | 1221.78 | 907.52 | 661.74 | 2371.75 | 2993.58 | 2561.44 | 1688.71 | 1836.72 | 1952.06 | 468.35 | 2652.23 | 3233.46 |
| APC-R700-A | 2423.15 | 939.78 | 633.93 | 513.06 | 1705.96 | 2176.23 | 2229.07 | 1497.15 | 1571.27 | 1320.48 | 315.74 | 2101.53 | 2463.24 |
| APC-H7-A | 2404.17 | 909.14 | 624.38 | 491.49 | 1299.1 | 2328.49 | 4084.62 | 1433.41 | 1526.48 | 1296.23 | 257.57 | 1757.68 | 1776.36 |
| APC-Fire810-A | 2582.74 | 1032.24 | 692.81 | 530.29 | 1338.25 | 2181.4 | 4069.55 | 1513.05 | 1551.7 | 1418.4 | 294.82 | 1899.76 | 2016.33 |

| Fluorochrome/Detector | PE-A | cFluorYG584-A | PE-Dazzle594-A | PE-AF610-A | PE-Cy5-A | PE-AF700-A | PE-Cy7-A | PE-Fire810-A | APC-A | AF647-A | SparkNIR-685-A | APC-R700-A | APC-Fire810-A | APC-H7-A |
|---|---|---|---|---|---|---|---|---|---|---|---|---|---|---|
| BUV395-A | 1563.12 | 79.19 | 880.27 | 302.01 | 278.26 | 1332.82 | 351.59 | 29.37 | 1004.65 | 1174.17 | 1313.12 | 1215.14 | 603.23 | 1142.28 |
| LIVE-DEAD-Blue-A | 1797.52 | 95.73 | 1122.04 | 360.28 | 317.17 | 1611.02 | 434.81 | 32.26 | 1191.66 | 1329.96 | 1442.9 | 1291.68 | 701.15 | 1067.23 |
| BUV496-A | 1919.81 | 110.85 | 1170.95 | 347.71 | 308.34 | 1471.03 | 396 | 30.67 | 1144.12 | 1213.32 | 1378.75 | 1402.09 | 705.85 | 1206.57 |
| BUV563-A | 4784.67 | 166.03 | 2502.31 | 611.64 | 453.79 | 1788.87 | 468.46 | 39.97 | 1374.07 | 1678.53 | 1680.25 | 1505.75 | 645.44 | 1156.88 |
| BUV615-A | 1786.79 | 103.55 | 1359.07 | 547.57 | 387.14 | 1763.86 | 492.74 | 34.95 | 1121.98 | 1417.28 | 1454.57 | 1286.97 | 642.25 | 1103.63 |
| BUV661-A | 2410.16 | 93.24 | 1492.96 | 492.41 | 593.35 | 3302.02 | 696.81 | 55.37 | 4790.34 | 6440.87 | 7075.99 | 6490.54 | 2072.87 | 1751.68 |
| BUV737-A | 1519.01 | 80.19 | 898.01 | 315.73 | 282.95 | 2007.71 | 587.73 | 48.52 | 1094.33 | 1432.04 | 1798.64 | 3307.22 | 2073.85 | 1686.9 |
| BUV805-A | 1893.28 | 86.8 | 956.13 | 337.61 | 295.09 | 1506.57 | 896.89 | 125.15 | 1144.02 | 1273.18 | 1437.48 | 1536.04 | 3651.64 | 4513.41 |
| BV421-A | 1527.82 | 88.36 | 876.25 | 304.22 | 273.57 | 1251.04 | 359.4 | 28.35 | 928.53 | 1162.65 | 1222.48 | 1167.95 | 612.94 | 1130.06 |
| eFluor-450-A | 2558.38 | 98.53 | 1197.48 | 430.45 | 337 | 1585.41 | 441.23 | 32.55 | 1129.6 | 1430.99 | 1587.68 | 1425.34 | 677.81 | 1185.84 |
| BV480-A | 2986.24 | 209.55 | 1609.5 | 437.75 | 462.5 | 1502.23 | 385.11 | 28.97 | 1339.3 | 1457.77 | 1463.59 | 1669.67 | 671.71 | 1098 |
| BV510-A | 2920.17 | 187.8 | 1413.49 | 468.44 | 540.16 | 1480.38 | 362.32 | 29.17 | 1562.39 | 1691.68 | 1578.19 | 2028.16 | 726.39 | 1151.04 |
| Pacific-Orange-A | 2412.06 | 110.65 | 1266.45 | 472.12 | 475.21 | 1526.85 | 396.98 | 35.33 | 1488.17 | 1735.32 | 1700.43 | 1704.78 | 697.88 | 1262.92 |
| BV570-A | 4062.13 | 441.82 | 2648.3 | 989.07 | 764.55 | 2407.27 | 608.16 | 52.51 | 1457.54 | 1793.02 | 1820.38 | 1767.93 | 679.36 | 1235.66 |
| BV605-A | 3954.59 | 198.44 | 3202.01 | 1167.67 | 940.43 | 3536.29 | 822.2 | 62.33 | 1997.68 | 2288.22 | 2413.37 | 2558.84 | 787.92 | 1211.24 |
| BV650-A | 1619.24 | 80.11 | 1130.16 | 478.04 | 679.41 | 2518.27 | 532.01 | 38.95 | 3168.13 | 4159.83 | 3940.52 | 3810.62 | 1087.85 | 1231.58 |
| BV711-A | 1736.76 | 88.39 | 971.39 | 363.55 | 362.28 | 2311.36 | 513.51 | 46.54 | 1491.29 | 2151.77 | 2715.16 | 6461.85 | 2115.25 | 1701.42 |
| BV750-A | 1781.7 | 83.61 | 1032.74 | 359.14 | 318.84 | 1519.26 | 505.62 | 38.29 | 1106.79 | 1387.86 | 1568.25 | 1637.33 | 1452.57 | 1399.52 |
| BV785-A | 1518.43 | 75.8 | 831.79 | 290.56 | 268.13 | 1300.41 | 474.12 | 36.62 | 954.95 | 1199.68 | 1291.12 | 1256.46 | 1304.61 | 1425.53 |
| BB515-A | 3716.88 | 184.75 | 1810.44 | 467.27 | 414.38 | 1831.76 | 514.02 | 39.08 | 1367.56 | 1648.9 | 1818.47 | 2185.44 | 830.82 | 1239.38 |
| FITC-A | 1958.52 | 87.5 | 966.96 | 353.77 | 301.35 | 1472.21 | 384.82 | 32.78 | 1087.66 | 1222.29 | 1431.93 | 1330.08 | 670.29 | 1076.33 |
| Spark-Blue-550-A | 4868.85 | 144.48 | 1784.6 | 543.38 | 462.58 | 2143.86 | 507.39 | 38.4 | 1481.17 | 1769.35 | 2196.75 | 1677.26 | 774.8 | 1199.24 |
| PE-A | 2183.04 | 80.6 | 1060.71 | 386.86 | 1084.39 | 6089.66 | 1262.8 | 87.19 | 3852.07 | 6144.15 | 6589.41 | 5913.79 | 1653.01 | 1544.23 |
| PE-Dazzle594-A | 1907.92 | 77.62 | 918.19 | 336.81 | 600.58 | 4907.2 | 1205.34 | 73.08 | 2329.68 | 3465.25 | 4872.78 | 5446.57 | 1989.98 | 1626.81 |
| PE-Alexa-Fluor-610-A | 3801.54 | 83.88 | 2214.28 | 360.88 | 434.05 | 4879.95 | 1123.81 | 77.72 | 1596.24 | 2270.79 | 3143.41 | 4866.36 | 1889.97 | 1535.9 |
| PE-Cy5-A | NA | 265.72 | 3045.57 | 1234.35 | 481.98 | 2020.99 | 471.82 | 47.07 | 1226.27 | 1395.24 | 1640.16 | 1398.65 | 741.55 | 1174.72 |
| PerCP-A | 4129.98 | NA | 3077.37 | 1339.62 | 715.28 | 4620.79 | 1158.87 | 119.75 | 1260.97 | 1618.82 | 1763.34 | 1375.26 | 622.14 | 1128.45 |
| PerCP-Cy5.5-A | 2717.9 | 145.67 | NA | 1304.28 | 668.6 | 2683.01 | 660.27 | 51.54 | 1238.52 | 1568.37 | 1703.93 | 1334.89 | 632.89 | 1136.42 |
| PerCP-eFluor-710-A | 3809.87 | 166.37 | 4071.71 | NA | 1671.57 | 7675.96 | 1665.64 | 104.37 | 3962.09 | 3998.02 | 4395.31 | 2868.17 | 907.42 | 1247.03 |
| PE-Alexa-Fluor-700-A | 3121.8 | 115.81 | 1342.62 | 531.55 | NA | 8720.38 | 1681.07 | 111.42 | 5578.57 | 8411.47 | 7525.18 | 5823.65 | 1625.33 | 1488.45 |
| PE-Cy7-A | 3313.98 | 137.3 | 1419.36 | 564.68 | 390.72 | NA | 1696.91 | 91.88 | 1261.24 | 1642.62 | 2008.78 | 2519.94 | 966.15 | 1197.45 |
| cFluor-YG584-A | 2386.64 | 91.74 | 955.39 | 342.47 | 295.3 | 2140.29 | NA | 230.13 | 1018.46 | 1270.73 | 1365.62 | 1336.93 | 1767.73 | 1559.88 |
| PE-Fire-810-A | 28525.5 | 1107.67 | 6297.3 | 2239.79 | 1140.62 | 8449.85 | 6473.15 | NA | 1673.01 | 2295.74 | 2867.33 | 2701.56 | 2948.17 | 4313.48 |
| APC-A | 1841.8 | 84.26 | 1064.15 | 412.75 | 525.92 | 4414.2 | 838.57 | 75 | NA | 8534.76 | 8256.87 | 8445.7 | 2337.03 | 1980.82 |
| Alexa-Fluor-647-A | 3804.6 | 97.13 | 1784.41 | 434.95 | 520.86 | 3738.73 | 783.51 | 69.33 | 4595.53 | NA | 10388.67 | 8724.43 | 3109.98 | 2047.25 |
| Spark-NIR-685-A | 2212.8 | 95.88 | 1208.66 | 409.44 | 468.28 | 3311.98 | 727.37 | 71.3 | 2384.58 | 5126.85 | NA | 7851.25 | 2838.94 | 1912.49 |
| APC-R700-A | 1598.89 | 72.18 | 857.42 | 303.16 | 293.49 | 3349.82 | 698.09 | 49.27 | 1452.3 | 2114.15 | 3259.73 | NA | 1973.67 | 1551.17 |
| APC-H7-A | 1607.61 | 71.34 | 808.66 | 302.41 | 271.96 | 1534.55 | 1253.54 | 111.83 | 1135.66 | 1383.56 | 1455.97 | 1430.82 | NA | 3897.26 |
| APC-Fire810-A | 1936.51 | 81.75 | 1106.66 | 358.67 | 353.72 | 1722.99 | 885.19 | 149.54 | 2024.62 | 2623.35 | 2625.34 | 2429.5 | 3410.92 | NA |
